# Dense core vesicles map neuropeptide signaling across the fly brain-and-cord

**DOI:** 10.64898/2026.11.30.770294

**Authors:** Yervand Azatian, Kevin M. Delgado, Stephan Gerhard, Theresa H. McKim, Farzaan Salman, Zeyu Chang, Diego Anastassatos, Selina Chen, Joel Shin, Wayan Gauthey, Erika Yacharn, Jenna Joroff, Enxi Xue, Rosalinda Maggio, Gregory S.X.E. Jefferis, Meet Zandawala, Alexander Shakeel Bates, Wei-Chung Allen Lee

**Affiliations:** Department of Neurobiology, Harvard Medical School, Boston, MA, USA; Aware LLC, Zurich, Switzerland; Department of Biology, University of Nevada Reno, Reno, NV, USA; Institute for Neuroscience, University of Nevada Reno, Reno, NV, USA; Department of Biochemistry, Molecular Biology and Biotechnology, University of Nevada Reno, Reno, NV, USA; Princeton Neuroscience Institute, Princeton University, Princeton, NJ, USA; Department of Neurobiology and Genetics, University of Würzburg, Würzburg, Germany; Neurobiology Division, MRC Laboratory of Molecular Biology, Cambridge, UK; Department of Zoology, University of Cambridge, Cambridge, UK; Department of Biology, KU Leuven, Leuven, Belgium; F.M. Kirby Neurobiology Center, Boston Children’s Hospital, Harvard Medical School, Boston, MA, USA

**Keywords:** neural network, neural circuits, neuropeptide, connectomics, Drosophila melanogaster, paracrine signaling, neuroendocrine cells, neuromodulation, vesicles, ultrastructure

## Abstract

Neuropeptides are the largest class of neuromodulators and can transform network function, but their organization across neurons and nervous systems is poorly understood. We inferred neuropeptide use by detecting 437 million dense core vesicles (DCVs) across two *Drosophila* connectomes, spanning a whole brain and a brain and nerve cord. DCV density varies continuously over 28-fold across cell types, suggesting a continuum of neuropeptidergic capacity. A fifth of cell types are DCV-rich, most not known to be neuropeptidergic, and their DCV distribution and appearance predict cell type. DCVs are enriched near presynaptic sites, but some cell types contain more away from synapses than expected, consistent with extrasynaptic release. DCV-rich neurons preferentially synapse onto one another, linking sensory neurons to motor and neuroendocrine output, and modeling predicts that they can reallocate which senses drive downstream neurons. Our results suggest that much neuropeptide signaling is embedded in synaptic wiring, and add a structural correlate for neuromodulation to wiring diagrams.

**Highlights:**

- 225 million dense core vesicles (DCVs) mapped across a fly brain and nerve cord
- DCV density is graded, and a fifth of cell types are DCV-rich, 96% newly reported
- DCVs near and away from synapses may support multiple modes of neuropeptide release
- DCV-rich neurons form groups with shared connectivity linking senses to effectors

## Introduction

The same circuit can produce distinct outputs when neuromodulators change cellular properties and synaptic effects ^1–6^. Neuropeptides are the largest and most diverse class of neuromodulators ^7,8^. They signal mainly through G-protein-coupled receptors to act on target cells over hundreds of milliseconds to minutes, and reconfigure circuits and set behavioral states such as sleep, hunger and arousal ^9–11^. In the roundworm *C. elegans*, where both connectomes and functional signal propagation have been measured across the nervous system, signal propagation departs from what is predicted from the anatomical wiring diagram ^12^. Part of this difference has been attributed to dense core vesicle (DCV)-dependent neuropeptide signaling ^12,13^, some of which is considered “wireless”, occurring outside the constraints of conventional synaptic connections. To better interpret wiring diagrams, we need to know which neurons are neuropeptidergic, to what degree, and how their neuropeptides change circuit output.

The classical view holds that neuropeptides are released by a specialized and restricted set of neuroendocrine and dedicated modulatory neurons ^14–16^. For example, orexin is made by a population of intrinsic neuromodulatory neurons in the lateral hypothalamus that project widely through the brain ^17–19^. Vasopressin, also made in the hypothalamus, is released into the circulation as a hormone ^15,20^ and acts locally after release from dendrites ^21^. In flies, the homolog of corticotropin-releasing hormone, diuretic hormone 44 (DH44), is made by neuroendocrine cells in the brain and nerve cord ^22,23^, and specific intrinsic neurons ^24^. The breadth of neuropeptide use has been difficult to assess without systematic measurements across the nervous system. An alternative to the classical view is that neuropeptidergic capacity is diverse and broadly distributed across the nervous system ^10^. Indeed, in the worm nearly every neuron expresses a neuropeptide ^13,25^, forming a signaling network organized independent of synaptic wiring ^13,26^. Alternatively, they may be embedded within shared connectivity groups, sets of neurons with similar synaptic partners, so that neuropeptides can use the spatial and temporal specificity of synaptic release ^27–30^.

The *Drosophila* genome encodes 52 candidate neuropeptide precursor genes, which together can produce more than 80 biologically active neuropeptides ^8,31^, and new ones are still being discovered ^32^. Some act as co-transmitters, conditionally co-released with a small-molecule transmitter to adjust synaptic gain and plasticity ^33–36^. Others diffuse from extrasynaptic sites to nearby cells that the neuron does not synapse onto (paracrine signaling, or volume transmission) or back onto the neuron itself (autocrine signaling) ^37^, and still others enter the circulation to reach distant tissues with no direct innervation (neuroendocrine signaling), such as the Malpighian (renal) tubules and fat body ^38,39^.

Neuropeptides are primarily synthesized, processed and packaged into DCVs in the cell body ^8,31,40,41^ and are trafficked to and from presynaptic and other release sites ^42–45^ (**Figure 1A**). Because typical electron microscopy (EM) stains bind peptides and proteins packaged into DCVs, their core appears electron-dense. DCVs are larger than clear synaptic vesicles, in mammals about 80–200 nanometers in diameter ^46^, but DCV size has not been measured systematically across a nervous system. Detecting them is challenging because neurons contain other dark, round structures when cut in cross-section, such as lipid globules, vacuoles, lysosomes, exosomes, glycogen granules, bits of endoplasmic reticulum, Golgi vesicles, metal-containing vesicles ^47^ and obliquely cut clear-core vesicles. Moreover, not all DCVs destined for transmission contain neuropeptides. Monoamines, for example, can also be packaged in DCVs ^48,49^, as can proteins that organize synapses ^50^. Recently, automated segmentation has been shown to detect vesicles in mouse hippocampus ^51^ and whole *Hydra* neurons ^52^. DCVs have also been manually annotated in specific *Drosophila* neurons ^29,53,54^, as well as neuron by neuron in whole-larva connectomes and the *C. elegans* brain ^55–57^, and neuropeptides have been assigned to identified neurons of an annelid connectome by immunogold labeling of their DCVs ^58^. However, DCVs have not been detected automatically and analyzed across an entire central nervous system (CNS).

**Figure 1.**
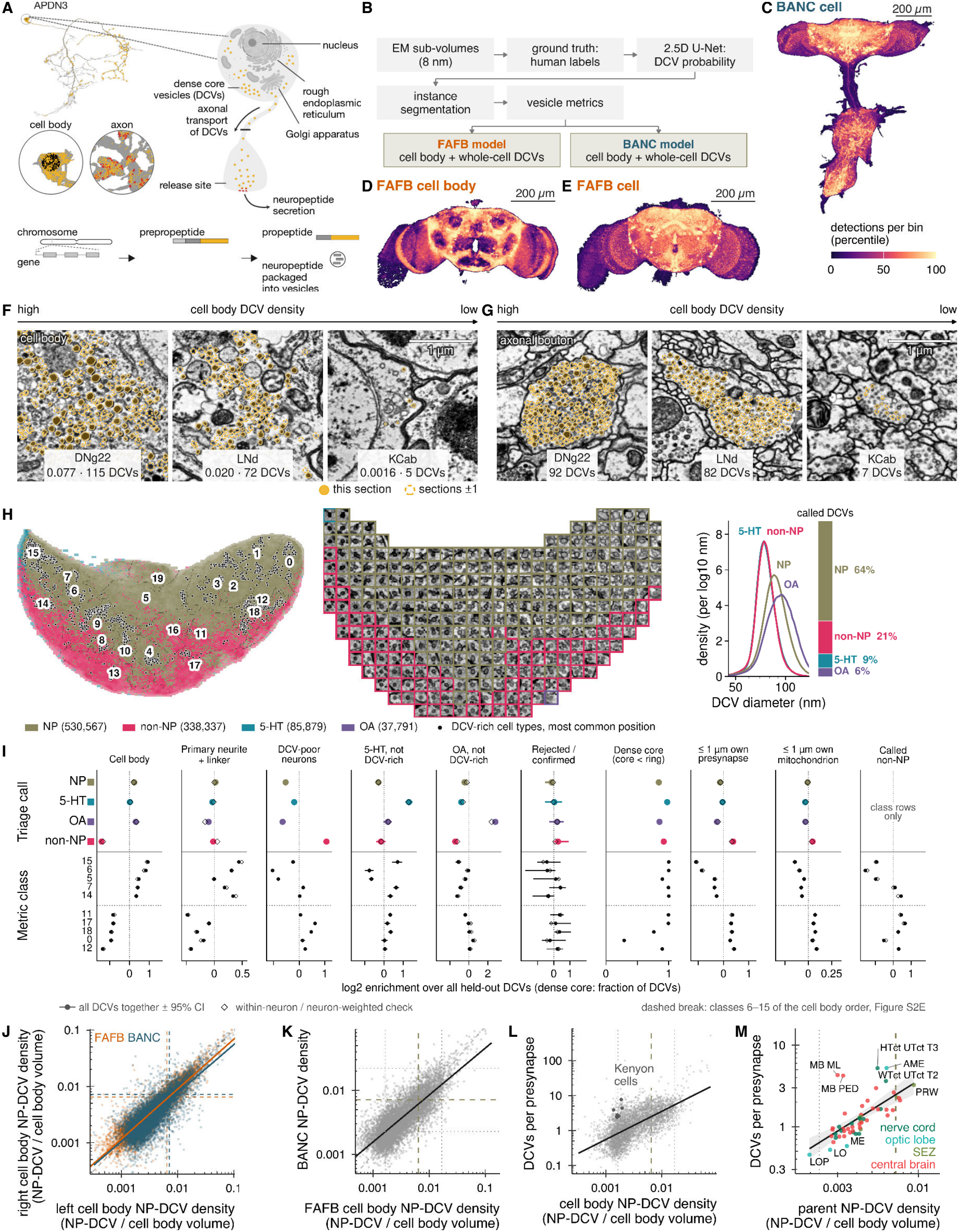
DCVs across two connectomes. (A) Schematic of neuropeptide synthesis, packaging into DCVs and transport to release sites, with FAFB neuron APDN3 and its DCV detections. Amber, DCVs and neuropeptide. Red, presynaptic sites. Black, nucleus. (B) DCV detection pipeline, with one model per connectome. (C–E) Maps of DCV detections for (C) BANC whole-cell (225,168,143), (D) FAFB cell body (46,997,035) and (E) FAFB whole-cell (211,439,033). Color, detections per bin (percentile within each map). (F, G) FAFB electron micrographs with DCV detections overlaid at (F) the cell body and (G) the presynaptic site with the most DCV detections. Labels, cell type, cell body DCV density (fraction of cell body volume, F only) and DCVs on the section shown. Filled amber, detections on that section. Dashed, on adjacent sections. (H) BANC whole-cell DCVs (992,574 from 871 neurons) in a UMAP of 19 measurements of size, shape and intensity, colored by triage class: neuropeptidergic (NP), non-NP, serotonergic (5-HT) or octopaminergic (OA). Lines and numbers, 20 metric classes (clusters of DCVs with similar measurements). Black dots, the most common UMAP position for DCVs of each of 1,703 DCV-rich cell types. Center, EM of DCVs at the same positions, each outlined (color key below) by the most common triage class of its neuron (OA, never the most common, is shown once). Right, diameter distributions of DCVs by class. Bar, share of each class among all 4,841,195 scored BANC DCVs. (I) Test of the triage network on DCVs whose cell type was held out of training (4,841,195 DCVs in 8,700 neurons). Dots, log2 enrichment of each triage class (rows) in each compartment, neuron group or location (columns), relative to all held-out DCVs. Rejected/confirmed, cell bodies that a reviewer rejected as not DCV-rich vs. those confirmed. Dense core, fraction of DCVs with a core darker than its ring. Lower rows, the five most and five least cell-body-enriched metric classes of (H) (all classes, **Figure S2E**), with their enrichment for non-NP classifications in the last column. Bars, 95% bootstrap intervals. Diamonds, the same enrichment computed per neuron. (J) Scatter plot of median cell body NP-DCV density per cell type, right vs. left hemisphere, in FAFB (7,528 types, R² = 0.84) and BANC (8,589, R² = 0.66). Gray dashed line, y = x. Solid lines, fits. Colored dashed lines, DCV-rich thresholds (Figure 2B). In (K–M), gold-brown dashed lines, the DCV-rich threshold, and dotted lines, percentiles of scored neurons. (K) As in (J), BANC vs. FAFB (7,382 types, Spearman ρ = 0.78, R² = 0.66). (L) Median DCVs per presynaptic site as a function of median cell body NP-DCV density per FAFB cell type (3,752 types, ρ = 0.67, R² = 0.44). Black line, log-log fit. Dark gray, Kenyon cells. (M) For each neuropil, whole-cell DCVs per presynaptic site as a function of mean cell body NP-DCV density of the sites’ parent neurons (54 BANC neuropils, 13 in the nerve cord), colored by region. Black line, log-log fit with 95% confidence band. See also **Figures S1 and S2**.

Multiple synaptic-resolution connectomes for the adult *Drosophila melanogaster* CNS ^59–64^ now exist, together with small-molecule neurotransmitter predictions for each neuron ^60,63–65^ and automated detections of some organelles, including microtubules in small volumes, nuclei and mitochondria ^66–69^. However, we lack other detections and measurements required to more fully describe intercellular communication, including the extracellular space, activity-gated ion channels, gap junctions, receptors and neuropeptides ^26,70^. Here, we infer neuropeptide use across two connectomes, FAFB (a full adult fly brain) ^61,62,71^ and BANC (a brain and nerve cord) ^63^, by automatically detecting 437 million DCVs directly in the EM data. We find that DCV density is graded across neurons. DCV-rich cell types are widespread, store most of their DCVs near presynaptic sites and preferentially synapse onto one another, with the highest DCV densities on pathways from internal senses to neuroendocrine and visceral motor output. We provide our detections as publicly available resources through FlyWire Codex ^72^, in Neuroglancer, via neuromaps.app, and on the Harvard Dataverse ^73^ (https://doi.org/10.7910/DVN/AJTJKJ), so that neuropeptidergic capacity can be incorporated into neuronal circuit analyses.

## Results

### Automated detection of DCVs across two connectomes

To predict dense core vesicles (DCVs) across the nervous system, we trained convolutional neural networks (U-Nets) to detect DCVs directly from EM volumes of two connectomes (**Figure 1A–G**). We manually labeled every DCV within a set of cell body cutouts spread across diverse brain and nerve cord regions in the BANC ^63^ and FAFB ^61,62^ connectomes (**Figure S1A–C**, our DCV definition is detailed in **Methods S1**), and in a smaller set of cutouts of neuronal processes. We then trained one network per connectome on this ground truth. For each DCV, the models returned a 3D segmentation mask, from which we measured the size, shape and intensity of each detection (**Figure 1B**). Across both connectomes, the models detected 437 million candidate DCVs (**Figure 1C–E**). Each detection can be inspected in the EM (**Figure 1F, G**). We packaged our model as a Python library, which can be retrained for use on other data (https://github.com/htem/dcvdetect) ^74^.

We first evaluated the accuracy of DCV predictions in cell bodies, where DCVs are synthesized and packaged ^8,31^ (**Figure 1A**). In 111,097 FAFB and 153,008 BANC cells, the models found 46,997,035 cell body DCVs in FAFB (**Figure 1D**) and 70,784,934 in BANC. The BANC model reached 72% precision and 84% recall, and the FAFB model 83% and 88% (Methods). As expected, most detections have a core darker than their surrounding cytoplasm (93% of FAFB and 77% of BANC cell body detections, **Figure S1F, G**). To compare neurons, we measured cell body DCV density as the total volume of DCVs in the cell body divided by its cell body volume, and whole-cell DCV density as the total volume of a neuron’s DCVs divided by the neuron’s volume. The two connectomes come from different animals and were stained differently for EM, and their DCVs differ slightly in appearance (**Figure S1F, G**). DCV density is therefore ranked and thresholded separately within each connectome.

### A triage network separates neuropeptidergic DCVs from other detections

Not every detection is a neuropeptide-containing DCV. Some are other organelles or artifacts, and some DCVs carry monoamines or other cargo. To separate these, we trained a triage network to classify each detected DCV from its EM image as neuropeptidergic (NP), non-NP, serotonergic (5-HT) or octopaminergic/tyraminergic (OA/TA). We assigned training labels based on cell types known to be neuropeptidergic, dark-core monoamine–expressing, or low in DCV counts. DCVs from cell types with protein-level evidence for a neuropeptide were labeled NP, those from DCV-poor cell types (below the 5th percentile of cell-type median cell body DCV density) non-NP, and those from serotonergic and octopaminergic cell types 5-HT and OA (**Figure 1H, Figure S2C, Figure S2F–H**). Dopaminergic and histaminergic ^75^ cell types were left out because their vesicles do not have notable dense cores ^65^. We define NP-DCVs as the DCVs that the network classifies as neuropeptidergic. The median NP-DCV was 79 nm across, which is just below the 80–200 nm range reported for neuropeptide-containing DCVs in mammalian neurons ^46^. We tested the network on cell types held out of training (**Figure 1I**, **Figure S2E**). As expected, non-NP classifications were rare in cell bodies, where DCVs are made, and common in DCV-poor neurons, while 5-HT and OA classifications were enriched in serotonergic and octopaminergic neurons (**Figure 1I** and **Figure S2D**). We also generated 19 measurements of each DCV, which describe its size, shape and intensity in the EM image, and grouped DCVs with similar measurements into metric classes. The classifications were consistent with these metric classes (**Figure 1H** and **Figure S2A, B, F–H**). Non-NP DCVs tend to be smaller and paler (**Figure S2G**).

Highly neuropeptidergic neurons should contain many DCVs, and weakly neuropeptidergic neurons few. Cell body NP-DCV density was consistent between the same cell types on the left and right hemispheres (**Figure 1J**) and between connectomes (**Figure 1K**). We therefore used it to estimate a cell type’s neuropeptidergic capacity. It agreed less closely with the number of DCVs per presynaptic site across cell types (**Figure 1L**) and across CNS regions (**Figure 1M**), perhaps because presynaptic sites receive their DCVs by transport from the cell body, and the rate of this transport may differ between cell types and between regions ^42–44^.

### Cell body DCV density is graded and highest in known neuropeptidergic cell types

Known neuropeptidergic cell types had among the highest cell body DCV densities. We compiled cell types with protein-level evidence of neuropeptide expression from the literature ^76^, 72 of which, excluding Kenyon cells, have a cell body score in BANC. We relied exclusively on protein evidence because, although mRNA-based methods detect neuropeptide transcripts in many more cell types ^77^, mRNA is not always translated into protein ^78^. For example, 40% of T1 visual neurons express corazonin mRNA, but the protein is undetectable ^79^, and T1s had low DCV density. Similarly, the anterior leucokinin (ALK) neurons express leucokinin mRNA, but are not leucokinin-immunoreactive ^22,80^. The compiled neuropeptidergic cell types ranked near the top (**Figure 2A, D** and **Figure S3A, D**), together with cell types not previously reported ^76^ as neuropeptidergic (**Figure 2B, E** and **Figure S3B, E**). Ranking cell types by DCV density allowed us to match connectomic cell types to light microscopy data (e.g., ^81^) (**Figure S3B, E, Figure S4**). At the other extreme, cell types below the 5th percentile of cell-type medians had few DCVs in their arbors (**Figure 2F** and **Figure S3C, F**), and so likely do not release neuropeptide. Between these extremes, DCV density varied continuously across cell types (**Figure 2B, C**).

**Figure 2.**
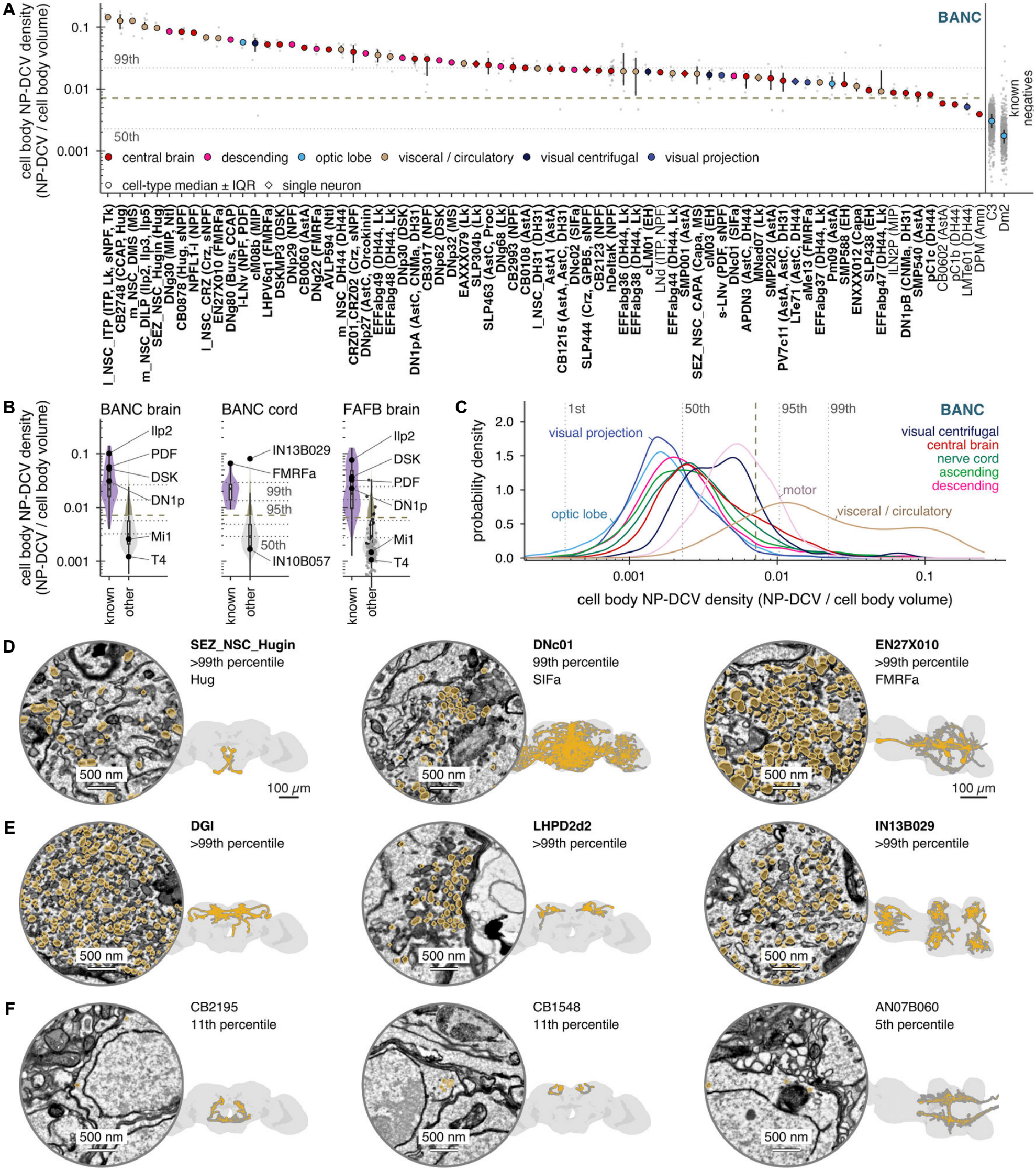
Cell body NP-DCV density identifies DCV-rich cell types. DCVs that the triage network classifies as neuropeptidergic (Figure 1H) are henceforth considered neuropeptidergic DCVs (NP-DCVs). (A) Cell body NP-DCV density of the 72 BANC cell types with protein-level neuropeptide evidence (Kenyon cells excluded). Gray dots, neurons. Discs, cell-type medians, colored by super class. Diamonds, cell types with one neuron. Bars, interquartile range. Bold, DCV-rich cell types, classified on all neurons of the type (for LNd and lLN2P the median over all neurons of the type is below the threshold). Right of the vertical line, the known negative cell types C3 and Dm2, with no neuropeptide detected by single-cell RNA sequencing. In (A–C), dashed line, the DCV-rich threshold. Dotted lines, percentiles of scored neurons. (B) Median cell body NP-DCV density per cell type by region of the nervous system, in FAFB and BANC. Violet, cell types with protein-level evidence. Gray, all others (gold-brown above the threshold). Large labeled dots, example cell types, named by cell type or neuropeptide. Small dots (FAFB brain), cell types in the human review (**Figure S1D**), black if DCVs were observed and gray if not. (C) Distribution of cell body NP-DCV density among BANC neurons, by super class. (D–F) BANC cell types, two in the brain (left and middle columns, frontal view) and one in the nerve cord (right column, ventral view). (D) DCV-rich, with protein-level neuropeptide evidence. (E) DCV-rich, with no known neuropeptide. (F) DCV-poor, median below the 5th percentile of cell-type medians. Gray, up to six neurons per type rendered. Amber, whole-cell NP-DCV detections (subsampled). Under each name, the median percentile of the type’s neurons by cell body density of all detected DCVs, and any known neuropeptide. Bold, DCV-rich. Insets, EM through one cell body, with NP-DCVs overlaid in amber. Scale bars, 100 µm (first brain and first nerve cord tile of D) and 500 nm (insets). See also **Figures S3–S8**.

Ranking cell types by median cell body DCV density gives an estimate of how widespread neuropeptide signaling is across the fly CNS (**Tables S1 and S2**). We labeled a cell type DCV-rich if its median cell body NP-DCV density exceeded a threshold that separated the BANC cell types with protein-level (e.g., immunohistochemical) evidence for a neuropeptide from others (**Figure 2A, B**). At this threshold, 16% of BANC cell types are DCV-rich, and at the corresponding threshold for FAFB, 22% of cell types are DCV-rich (**Figure 2B**). Because DCV-rich cell types tend to have few neurons, they account for a smaller fraction of neurons, 6.5% to 11% depending on connectome and region. The threshold misses some known neuropeptidergic cell types. Kenyon cells express short neuropeptide F (sNPF) ^82^ yet have few DCVs in their cell bodies (**Figure 1F**), and every Kenyon cell type falls below the threshold. They nonetheless have more DCVs at their presynaptic sites than their cell body density predicts (**Figure 1L**), perhaps because sNPF is made or packaged locally in the axon, where other proteins are known to be translated near synapses ^83^. An independent expert review found few false positives above the DCV-rich threshold, and identified DCVs in a minority of cell bodies below the threshold (**Figure S1D, E**).

DCV density varied across the CNS. The optic lobe had the lowest density, the superior brain, fan-shaped body ^77,84^ (**Figure S5A**) and gustatory regions of the subesophageal zone had the highest, and nerve cord neuropils fell in between (**Figure 1M** and **Figure 2B**). Neuroendocrine neurons ^39^ and motor neurons ^85^ had the highest density among super classes (broad groups such as sensory, ascending or optic lobe intrinsic neurons), and optic lobe intrinsic neurons the lowest (**Figure 2C**). Neuroendocrine neurons are the efferent neurons that target visceral organs or release neuropeptides into the hemolymph, annotated in BANC as visceral/circulatory, because the two cannot always be distinguished ^63^. Neurons with higher DCV density had larger cell bodies ^86^, longer arbors, and fewer input synapses per unit length of neurite (**Figure S5B, C**). They also contained slightly more mitochondria after controlling for neurite length, caliber and synapse counts (**Figure S5C**).

### DCV-rich neurons express the genes that make and fill DCVs

If DCV-rich neurons are neuropeptidergic, they should express genes involved in neuropeptide processing and secretory pathways. We found that DCV density differed widely among neurons of the same hemilineage (groups of sibling neurons that develop together) in the nerve cord ^87^ (**Figure S5D**), suggesting that neuropeptide-producing neurons are not all derived from specific neural stem cells. Median DCV density nonetheless differed among hemilineages, which can be matched between a connectome and a single-cell transcriptome atlas of the nerve cord. Across 32 hemilineages, DCV density correlated with the expression of the neuropeptide precursor gene *Neuropeptide-like precursor 1* (*Nplp1*) and of three neuropeptide-processing genes, namely the convertase *amon*, its chaperone *7B2* ^88^, and the amidating enzyme *Pal2* (**Figure S5E, F**).

Genes whose expression rose with DCV density tended to be those that build and fill DCVs, encoding the clathrin coat of vesicles budding from the trans-Golgi network ^41^, the vacuolar ATPase, and the neuropeptides themselves. Glycolysis genes followed the same trend (**Figure S5E**), suggesting that DCV-rich neurons require more ATP. Monoamines can also be packaged into DCVs, mostly outside the cell body ^89,90^. Octopaminergic, tyraminergic and serotonergic neurons had high DCV density (**Figure S6A**), but aminergic cell types made up only 2.4% of DCV-rich cell types in BANC and 0.9% in FAFB (Methods), and monoamine synthesis genes did not correlate with DCV density (**Figure S7A**). Exosomes can also resemble DCVs in EM ^91^, but of the genes that make them, only *Ykt6* correlated with DCV density, and *Ykt6* also helps degrade secretory granules ^92^. Gene expression is therefore consistent with DCV-rich neurons being neuropeptidergic.

### A large fraction of CNS cell types are DCV-rich

Over 96% of DCV-rich types (2,449 of the 2,545 cell types DCV-rich in either connectome, **Table S3**) have not been previously reported as neuropeptidergic (examples in **Figure 2E** and **Figure S3**, and every DCV-rich BANC cell type in **Data S1**). Some of these have well-characterized functions, for example oviposition control neurons (oviDNs) ^93^, uterine motor neurons that expel the egg (CMU) ^94^, a cell type that shifts consumption from sugar to water (BiT) ^95^, internal warmth sensors that promote wakefulness (AC neurons) ^96^, proboscis motor neurons ^97,98^ and a cell type whose silencing enhances visual learning (LHPV6m1) ^99^. DCV density also revealed heterogeneity within some cell types. In all, 23 cell types may be further subdivided into DCV-rich and DCV-poor subtypes, or else retyped with this dimension in mind (**Figure S6B, C**). For example, the central complex type PFNp/m can be divided into subtypes whose mean cell body DCV counts are 3.6-fold apart (**Figure S6B**), perhaps because it contains some neurons positive and some negative for myoinhibitory peptide (MIP) ^77^.

Single-cell transcriptomes provide an independent estimate of how many neurons are neuropeptidergic, but its results can be difficult to interpret. In the adult central brain, 63% of neurons had at least two sequencing reads of a neuropeptide gene, and a stricter five-read threshold gives 31%, so expression is broad ^100^. In BANC, 98% of neurons contained at least 10 NP-DCVs. Far fewer neurons belong to DCV-rich cell types, so many neurons below the threshold may use neuropeptides at lower levels. The fraction of cells in which *Nplp1* was detected ranked CNS regions in the same order as the fraction of DCV-rich neurons (**Figure S6D, E**). *Nplp1* is a direct target of DIMM, the transcription factor that drives the regulated secretory pathway in neuropeptidergic neurons ^101,102^, so its detection may mark cells that have switched on this program. Other single genes were poorer predictors. For example, *dimm* itself was detected in far fewer cells than are DCV-rich, and the processing enzymes and the DCV release factor *Cadps* ^87,100,103^ in more (**Figure S6F, G**). Neuropeptide–receptor pairs were co-detected more often than chance (**Figure S7B**, with pairs in **Table S4**), which would allow autocrine signaling ^104^. Across cell types, neuropeptide genes were expressed together with the processing enzymes (**Figure S7C and Figure S8**). Within each fly atlas, the fraction of cells with *Nplp1* rose over development, and early in pupal development it was higher in nerve cord hemilineages born in the embryo (primary) than in those born later (secondary) (**Figure S6H, I**). Together, these results identify thousands of candidate neuropeptidergic cell types across the CNS, most not previously known to use neuropeptides.

### DCVs are trafficked from the cell body

How DCVs are organized in neurons reflects the biogenesis, storage, trafficking, and release of neuropeptides. Small-molecule transmitters are released at presynaptic sites ^105^, but neuropeptides can also be released from the cell body, axon and dendrite ^106,107^. Release near presynaptic sites could help confine a neuropeptide to a neuron’s synaptic partners, whereas release elsewhere could target non-synaptically connected cells. We localized NP-DCVs (67% of DCVs in DCV-rich neurons in BANC and 82% in FAFB) by assigning each one to the cell body, primary neurite, axon, dendrite or to the neurite that links the axon and dendrite ^108^ (**Figure 3A, B**).

**Figure 3.**
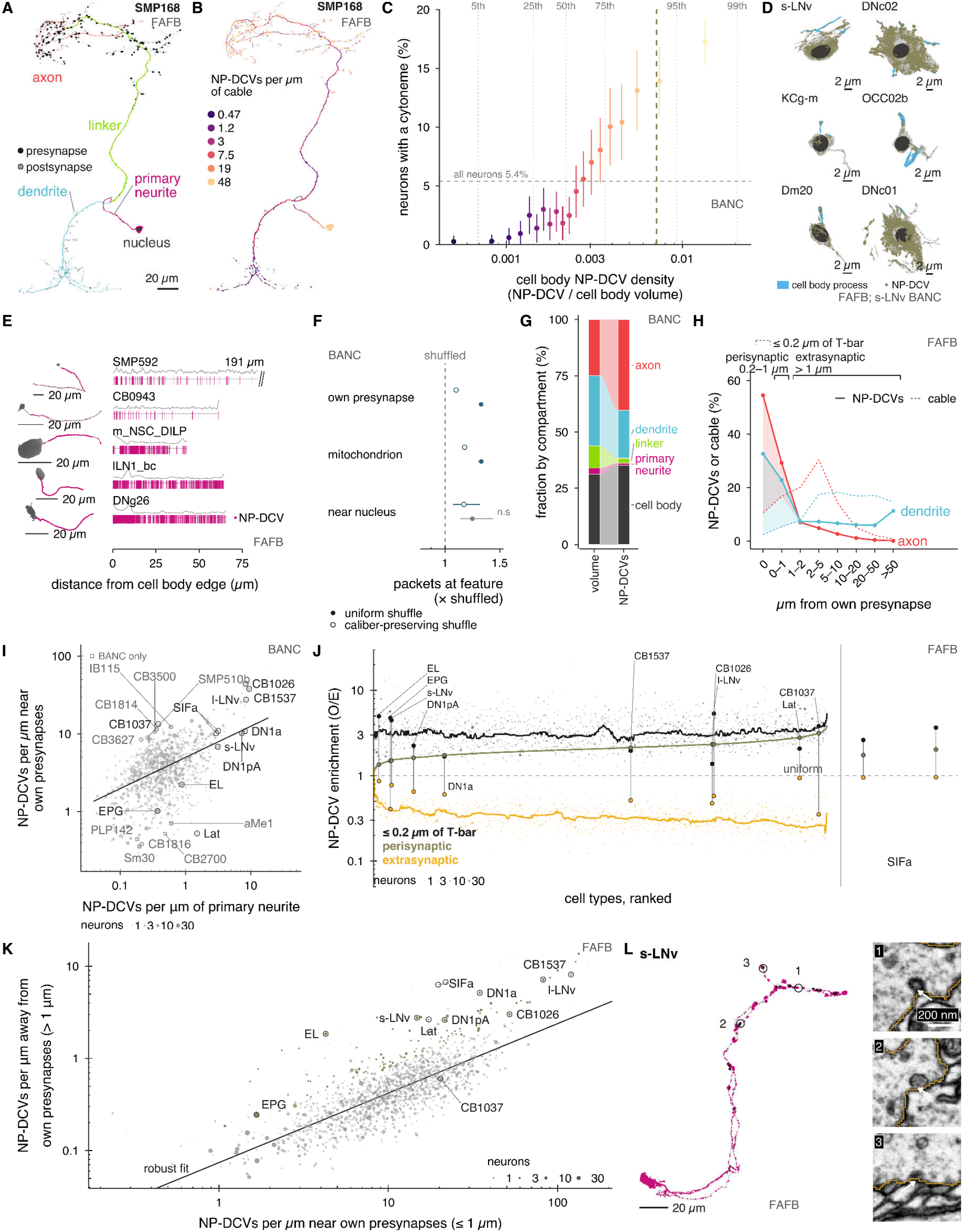
Subcellular distribution of NP-DCVs in DCV-rich neurons. (A) Rendering of a DCV-rich neuron (SMP168) with its compartments labeled. Dots, presynaptic (black) and postsynaptic (gray) sites. (B) NP-DCV density along its arbor. (C) Fraction of neurons with a potential cytoneme as a function of cell body NP-DCV density. A potential cytoneme is a cell body process, other than the primary neurite, that contains at least 5 NP-DCVs. Dots, 20 equal groups of neurons ranked by density, across 116,395 neurons (weighted sample, Methods). Bars, 95% CI. Color, the group’s percentile. Dotted lines, percentiles. Gold-brown dashed line, the DCV-rich threshold. Dashed gray line, all neurons (5.4%). (D) Potential cytonemes in s-LNv (BANC) and DNc02, KCg-m (γ Kenyon cell), OCC02b, Dm20 and DNc01 (FAFB). Processes sky blue, NP-DCVs gold-brown. s-LNv neurons with a potential cytoneme, 8 of 10 (BANC) and 3 of 10 (FAFB). SIFa neurons (DNc01, DNc02), 4 of 4 and 4 of 4. (E) NP-DCVs (magenta) on the primary neurite of five DCV-rich neurons. Gray, neurite radius. Of 6,938 DCV-rich neurons, 99.8% had them. (F) NP-DCV packets (clusters of at least five within 1 µm) at a neuron’s own presynaptic sites, at mitochondria and near the nucleus, observed over shuffled. Filled, uniform shuffle along the cable. Open, shuffle in proportion to cable volume. Gray, not significant. At presynaptic sites, packets are 1.3-fold (BANC, 95% CI 1.29–1.32) and 1.6-fold (FAFB, not drawn, 95% CI 1.5–1.6) greater than a uniform shuffle, and 1.1-fold (95% CI 1.07–1.10) and 1.02-fold (95% CI 1.01–1.04) greater than a shuffle controlling for cable volume. (G) Cell volume (left) and NP-DCVs (right) by compartment in 6,738 neurons. The cell body has 1.1 times the whole-cell NP-DCV density in BANC (95% CI 1.05–1.25) and 1.4 times in FAFB (not drawn, 95% CI 1.35–1.44). CIs, bootstrap over neurons. (H) Fraction of axonal and dendritic NP-DCVs (solid lines) and cable (dashed lines) as a function of distance along the arbor from the neuron’s nearest presynaptic site. (I) NP-DCVs per µm within 1 µm of the neuron’s own presynaptic sites as a function of NP-DCVs per µm of primary neurite (1,251 types). Line, robust fit. Dark gray, the five other types furthest from the fit on each side. Open squares, BANC-only types. (J) Fraction of a neuron’s NP-DCVs over fraction of its cable volume (observed/expected, O/E) within 0.2 µm of own T-bars (black), 0.2–1 µm (perisynaptic, olive) and beyond 1 µm (extrasynaptic, gold), by cell type (1,619 types). Lines, running medians. Right, SIFa neurons, not ranked. (K) Extrasynaptic NP-DCVs per µm as a function of NP-DCVs per µm within 1 µm of a neuron’s own presynaptic sites (1,624 types). Line, robust fit. Gold, 133 types with more extrasynaptic NP-DCVs than the fit predicts (solid, also in BANC, n = 75). SIFa, not fitted. (L) Three omega profiles (DCV fusion sites, arrows) on two s-LNv neurons. Magenta, NP-DCVs. Black dots, omega profiles. Open circles, docked DCVs ^54^. Rings, sites 1–3. See also **Figures S9–S11**.

Some non-synaptic structures are known to release neuropeptide, the first of which is found in the cell body itself. The small ventral lateral clock neurons (s-LNv) release neuropeptide from cytonemes, thin processes that leave the cell body ^109^. Taking a potential cytoneme to be a cell body process that contains at least 5 NP-DCVs, we found them in most BANC s-LNv neurons and in every SIFamide (SIFa) neuron (**Figure 3D**). Across the nervous system, 13% of neurons had a cell body process and 5.4% had a potential cytoneme. Potential cytonemes became steadily more common with cell body NP-DCV density, from 1.5% of neurons in the lower half of the density range to 16% in the top tenth (**Figure 3C**, **Figure S9A**). In EM, potential cytonemes ran alongside and contained the most NP-DCVs where they contacted neighboring cell bodies (**Figure S9B–E**).

Beyond the cell body, DCVs are trafficked down the primary neurite (**Figure 3E**, **Figure S10A**). A neuron’s axonal NP-DCVs were 15% smaller than in the cell body, and their dark core filled 21% less of the vesicle (**Figure S10B**). This is consistent with DCV contents condensing as they mature ^110–112^, or potentially with partial release by kiss-and-run exocytosis ^113^. Larger DCVs were enriched in the cell body, and to a lesser degree along the primary neurite, and depleted near presynaptic sites, in both connectomes (**Figure 1I** and **Figure S10C**). Along neurites we found “packets” or clusters of at least five NP-DCVs within 1 µm. Packets contained 51% of the NP-DCVs outside the cell body of DCV-rich neurons in BANC, compared with 9.2% when NP-DCVs were shuffled in proportion to neurite volume. Packets were only slightly more common at presynaptic sites than neurite volume predicted (**Figure 3F**). NP-DCVs therefore cluster along the neurite, consistent with local capture of circulating DCVs ^42,43^.

### DCVs are located near presynaptic sites, with substantial extrasynaptic pools in select cell types

In both connectomes, the axon contained more NP-DCVs than its fraction of cell volume (1.6-fold in BANC, 1.7-fold in FAFB), while the cell body exceeded its fraction by a smaller margin (1.1-fold and 1.4-fold, **Figure 3G**). Within axons, 55% of NP-DCVs were on the 11% of arbor that contains the neuron’s presynaptic sites (FAFB, **Figure 3H**). Within 1 µm of presynaptic sites, nearly every cell type contained more NP-DCVs per micrometer of neurite than in its primary neurite (median 7.7-fold in BANC and 18-fold in FAFB, **Figure 3I**). In both connectomes, the clock neurons (s-LNv, l-LNv, DN1a and DN1pA) and the SIFa neurons ^114^ had among the densest primary neurites, and their enrichment near presynaptic sites was among the lowest (**Figure 3I**). Compared with uniform placement along neurites, NP-DCVs were enriched within 1 µm of a neuron’s own presynaptic specializations (T-bars), greatest within 0.2 µm, and depleted beyond 1 µm (**Figure 3J**). In a typical neuron 20% (FAFB) and 17% (BANC) of the NP-DCVs outside its cell body were located more than 1 µm from its presynaptic sites. Most NP-DCVs therefore were found near presynaptic sites, where released neuropeptide would reach the neuron’s synaptic partners and their neighbors.

A neuron could target a neuropeptide to particular partners by localizing DCVs to specific presynaptic sites. For most cell types, NP-DCV placement followed the local density of presynaptic sites, consistent with stochastic capture from a recirculating DCV pool ^42^, though a few cell types were possible exceptions (**Figure S10E–M**). However, partner-specific placement of NP-DCVs appears to be rare. DCVs far from presynaptic sites are candidates for release away from synapses, though many will simply be in transit. We measured how many NP-DCVs each neuron had beyond 1 µm of its own presynaptic sites, per micrometer of neurite. Across cell types, this extrasynaptic NP-DCV density rose with NP-DCV density near presynaptic sites (**Figure 3K**). The clock neurons, the SIFa neurons and the central complex cell types EL and EPG were exceptions, with far more extrasynaptic NP-DCVs than predicted. In total, 133 FAFB cell types showed such an excess, and 75 of these, among them the clock, EL and EPG neurons, showed it in BANC as well. These cell types are candidates for extrasynaptic, volume release. Extrasynaptic release without a synaptic partner is known to occur at neurohemal release sites, where neuroendocrine cells release neuropeptides into the hemolymph ^115,116^, and at peripheral active zones, where serotonergic neurons form presynaptic-like sites with no postsynaptic partner ^117^. At the dorsal surface of the nerve cord, boutons of the CAPA (ENXXX012) and FMRFa (EN27X010) neuroendocrine cells contained NP-DCVs, and CAPA boutons abutted the sheath (BANC, **Figure S9F, G**).

We then looked for evidence of DCV release away from synaptic sites. A DCV fusing with the membrane to release its cargo is rarely caught in EM, but putative DCV fusion sites have been manually annotated before in s-LNv reconstructions ^54^. We also identified “omega” profiles, where a DCV fuses with a membrane to make a shape like the Greek letter Ω, on s-LNv boutons (**Figure 3L, Figure S11A, B**) and in a cell body process of a SIFa neuron (**Figure S11C**). We measured the distance from each of the 59 fusion sites in s-LNv neurons to the neuron’s nearest T-bar. Fusion sites were enriched just outside of synapses. They were 1.5 times more common than expected 0.2–1 µm from a T-bar, and 0.71 times as common beyond 1 µm (**Figure S11D**).

### DCV appearance identifies cell types and specific neuropeptides

Ultrastructural features of a synapse can predict which small-molecule transmitter it releases ^65^. DCVs vary in size, shape and electron density, and in some organisms their appearance corresponds to the neuropeptide they contain ^118,119^. We therefore tested how well the ultrastructure of DCVs in the fly connectomes predicts cell type and neuropeptide content (**Figure 4**).

**Figure 4.**
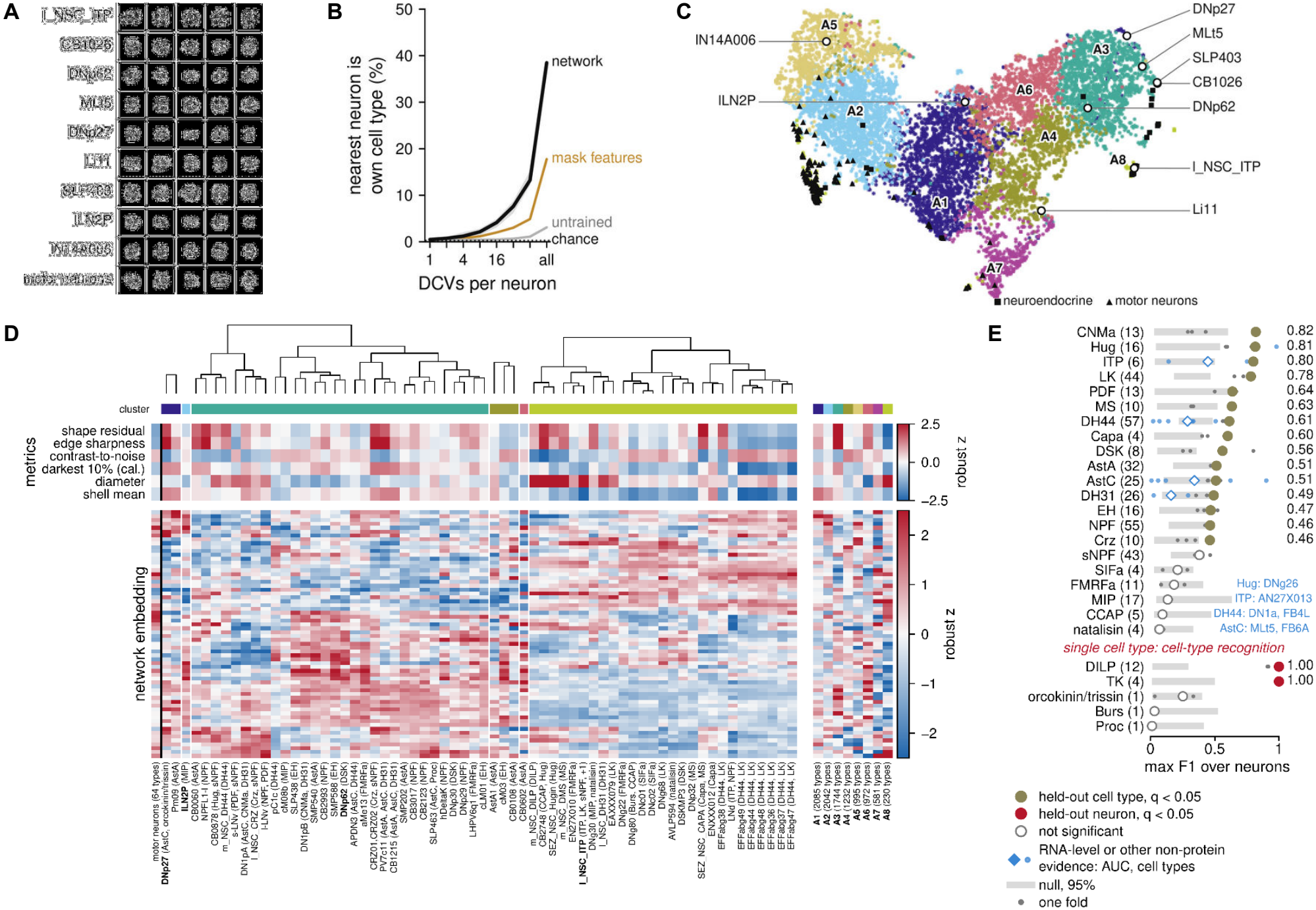
DCV appearance predicts cell type and identifies a subset of neuropeptides. BANC NP-DCVs. (A) The five NP-DCVs nearest the mean contrastive-network output of each cell type labeled in (C) and of held-out motor neurons. Tiles, 256 × 256 nm. (B) Fraction of neurons whose most similar neuron is of the same cell type, as a function of the number of NP-DCVs sampled per neuron (1,492 neurons of 399 held-out cell types). Black line, the contrastive network, trained so that sets of 64 NP-DCVs from two neurons of the same cell type give similar outputs (shaded band, range over random draws of NP-DCVs). Amber line, 13 measured features of each DCV (mask features). Gray line, the untrained network. Dotted line, chance. (C) UMAP of the mean network embeddings of all 9,881 cell types with at least 2 neurons (1,696 of them DCV-rich), colored by appearance cluster (A1–A8). Black squares, neuroendocrine. Triangles, motor neurons. Open circles, labeled cell types. (D) Cell types with protein-level neuropeptide evidence (columns, neuropeptides in parentheses) and motor neurons. Top, median of six of the 19 measurements used for metric classes. Bottom, mean 64-dimensional embedding. Both as robust z-scores. Cell types are grouped by cluster in (C) (strip) and ordered by hierarchical clustering within each group. Bold, labeled in (A) and (C). After the gap, the mean of each appearance cluster of (C) over all its cell types. (E) Maximum F1 score per neuropeptide over held-out neurons (305 neurons, 72 cell types with protein-level evidence) for a supervised network trained on primary-neurite and linker NP-DCVs of 63 cell types (in parentheses, neurons with each neuropeptide). Gray bar, 95th percentile of a cell-type permutation null. Gold, Benjamini–Hochberg q < 0.05 on held-out cell types (15 of 21 neuropeptides). Red, neuropeptides found in a single cell type, tested on held-out neurons. Blue diamonds, AUC over cell types with RNA-level or other non-protein evidence. See also **Figure S12**.

Among neuropeptidergic neurons, 47% express more than one neuropeptide (**Figure S6J**). These may be co-packaged into the same vesicle, as PDF and sNPF are in s-LNv clock neurons ^49^, or sorted into separate vesicles, as in the bag cells of *Aplysia* ^120^. Because a neuron can contain several kinds of DCV, images of individual DCVs cannot reliably identify cell types. We therefore tested whether combining a neuron’s NP-DCVs together can predict their cell type. We trained a self-supervised contrastive network on EM images of NP-DCVs to group neurons of the same cell type (**Figure 4A**). In cell types held out of training, including more of a neuron’s NP-DCVs increased the proportion of neurons whose most similar neuron was of the same type to 38%, compared with 18% from just mask features (i.e. size, darkness and shape; **Figure S12B**) of the same NP-DCVs (**Figure 4B**, **Figure S12A**). Within a neuron, DCVs were more similar to one another than to DCVs of other neurons (**Figure S12C**), and a cell type’s mixture of NP-DCVs agreed between its left and right copies (**Figure S12D**).

We then arranged every cell type containing at least two neurons (9,881) by the mean network output of its NP-DCVs. Clustering these embeddings grouped related cell types into eight clusters based on their appearance (**Figure 4C**, with region and cell body DCV density in **Figure S12E, F**, and FAFB in **Figure S12G**). Motor and neuroendocrine cell types were often clustered like with like. For 76% of their neurons, the most similar neuron of another cell type was also motor or neuroendocrine (3.6% by chance). Cell types with protein-level neuropeptide evidence were concentrated in two of the eight clusters, A3 and A8, and each had unique profiles of metrics and embeddings (**Figure 4D**). The clusters reflected cell type more than neuropeptide identity, although cell types with the same neuropeptide could look different, and cell types with different neuropeptides could look similar (**Figure S12H**). For example, two AstA cell types (Pm09 and CB0108) fall in different clusters, whereas a leucokinin cell type (DNg68) and a SIFa cell type (DNc02) fall in the same cluster.

NP-DCV appearance was nonetheless sufficient to infer a subset of neuropeptides they contain. A separate, supervised network, trained on NP-DCVs of cell types with protein-level evidence, predicted up to 15 of 21 neuropeptides above chance, including CNMamide, Hugin, ion transport peptide and leucokinin (**Figure 4E**, with FAFB in **Figure S12I** and the control in **Figure S12L**). It did not infer many neuropeptide assignments made from RNA expression alone ^76^ (**Figure S12J, K**), perhaps because RNA detection does not always translate into neuropeptides packaged in DCVs. We found that a neuron’s NP-DCVs, taken together, can identify its cell type and, for most neuropeptides, which neuropeptides they contain.

### DCV-rich neurons include sensory, neuroendocrine and a third of motor neuron types

Neuropeptides can act at any stage between sensory input and effector output. They could act from the first synapse of a sensory pathway if sensory neurons are themselves DCV-rich. Because the cell bodies of afferent neurons are located outside the CNS, we measured afferent DCVs per µm³ of axon. 10% of sensory cell types were DCV-rich in the BANC, mostly taste or nociceptive neurons ^121^ and sensors of internal organs and hemolymph (**Figure 5A, Figure S13A**). Notably, mammalian nociceptive neurons also express neuropeptides, substance P and calcitonin gene-related peptide ^122^. The more DCVs an afferent type had per µm³ of axon, the higher the cell body DCV density of its central targets (**Figure 5B, Figure S13B–D**), within each sensory modality and in both connectomes. Neuromodulation can therefore act at the earliest levels of a sensory pathway.

**Figure 5.**
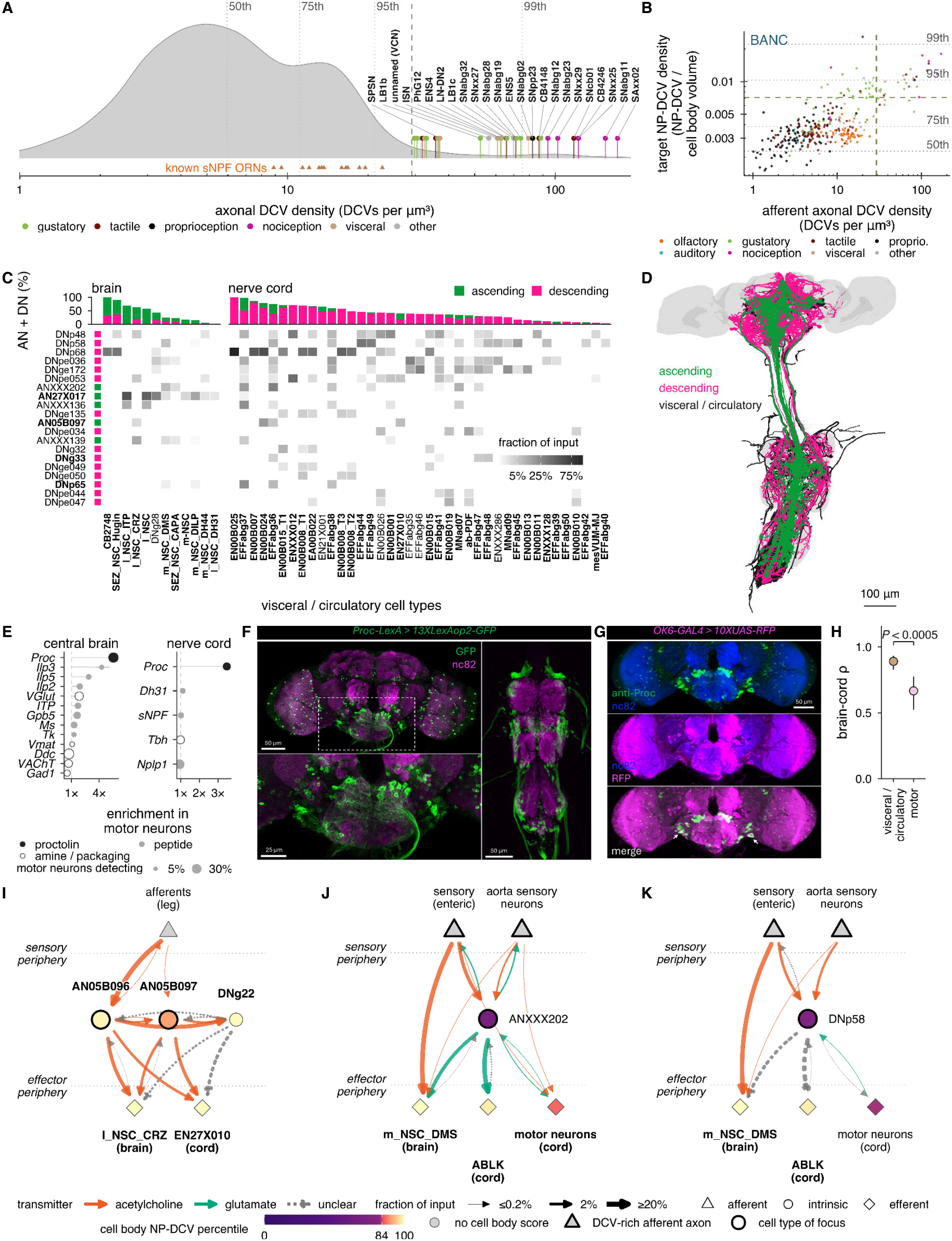
DCV-rich afferent and efferent neurons and shared sensory drive of neuroendocrine cells. (A) Distribution of afferent DCV density (axonal DCVs per µm³ of axon) among BANC sensory neurons (gray). Lollipops, cell-type medians above the DCV-rich threshold (29.1 µm⁻³, dashed line). Color, sensory modality. Dotted lines, percentiles of afferent DCV density. Triangles, olfactory receptor neuron (ORN) types with protein-level evidence for sNPF. VCN, ventral cervical nerve. (B) Afferent DCV density vs. synapse-weighted cell body NP-DCV density of central targets (333 types, Spearman ρ = 0.64, within modality 0.44). Color, sensory modality. Dashed lines, DCV-rich thresholds for afferent (vertical) and cell body (horizontal) density. Dotted lines, cell body NP-DCV percentiles. (C) The 20 ascending and descending (AN/DN) cell types (rows) each supplying at least 2% of input to three or more of 51 neuroendocrine types with AN/DN input (columns, labeled visceral/circulatory). Together they supply 90% (median) of a neuroendocrine type’s AN/DN input. Top, AN/DN fraction of each neuroendocrine type’s input. Fill, fraction of input. Bold, DCV-rich. (D) Every BANC neuron of the rows and columns of C, frontal view: ascending (green), descending (pink) and neuroendocrine (black). (E) Fold enrichment of gene detection in motor neurons over all other neurons, in single-cell atlases of the adult brain ^100^ and pupal nerve cord ^87^. Bars, 95% intervals. Fill, gene class. Size, fraction of motor neurons detecting the gene. We think that Ilp2, Ilp3 and Ilp5 detections are likely false positives from ambient RNA contamination. (F) GFP, driven by a proctolin driver line (Proc-T2A-LexA > 13XLexAop2-mCD8::GFP) in the brain and nerve cord, with nc82 neuropil stain. Scale bars, 50 µm and 25 µm (inset). (G) Anti-proctolin staining of a brain with RFP in motor neurons (OK6-GAL4 > 10XUAS-IVS-mCD8::RFP), with nc82. Arrows indicate colocalization. Scale bar, 50 µm. (H) Agreement between brain and nerve cord in sensory influence ^63^ on neuroendocrine (labeled visceral/circulatory, brain 12 and nerve cord 45) and motor cell types (brain 42, nerve cord 163), as Spearman ρ over 92 (neuroendocrine) and 101 (motor) sensory channels between the mean influence on brain and nerve cord cell types. Bars, 95% bootstrap intervals. P, bootstrap test (Methods). (I–K) Circuits of the ascending neurons AN05B096 and AN05B097 (I) and ANXXX202 (J), and of the descending neuron DNp58 (K). Labels ending in (cord), nerve cord nodes. The ABLK node pools several cell types (Methods). Arrow color and dash, transmitter of the presynaptic type. Width, fraction of the target’s input (log scale). Node shape, afferent (triangle), intrinsic (circle) or efferent (diamond). Fill, cell body NP-DCV percentile of the cell type (gray, no cell body score). Thick outline, cell type of focus (circle) or sensory type with a DCV-rich axon in the FAFB whole-cell model (triangle). Here and in other circuit diagrams, only some partners are shown. See also **Figures S13–S17**.

Effector neurons convey CNS output to the body. They are either motor neurons, which target muscles (mostly skeletal) or neuroendocrine neurons, which release signaling molecules into the hemolymph or onto visceral organs (**Figure S14D**). Most make no output synapses inside the CNS (**Figure S14E**), and many of both types are DCV-rich (**Figure 2C**). How neuropeptidergic capacity is divided between these two outputs has not been measured across the CNS, and it is not known whether DCV density alone can distinguish them.

Because neuroendocrine neurons release hormones in bulk, we reasoned that they should contain more DCVs than motor neurons. Among efferent cell types whose targets are known ^22,59,63,80,81,85,123,124^ (**Figure S14A**, **Figure S15**), we found cell body DCV density alone separated neuroendocrine from motor neurons in the brain and nerve cord (**Figure S14B**). In the brain, neuroendocrine and motor neurons leave by different nerves ^39,97,98^, but nerve cord neuroendocrine neurons form release sites in several regions ^22,124,125^, making them challenging to identify. Effector neurons with high DCV density, but no confirmed muscle target, including some annotated as motor neurons in the male adult nerve cord (MANC) connectome, are candidate neuroendocrine neurons for future anatomical and genetic tests of hormone release (**Figure S14G**).

*Drosophila* motor neurons are classically considered fast glutamatergic effectors ^126^, yet 33% of adult motor neuron types are DCV-rich (**Figure S16A, B**). These motor neurons may release neuropeptides alongside glutamate, but which ones are not known. We hypothesized that one such neuropeptide is proctolin, one of the first neuropeptides identified in insects and proposed as a neurotransmitter ^127^. Proctolin was detected in 50% of brain and 31% of nerve cord motor neuron transcriptomes (**Figure 5E**), and is present at larval neuromuscular endings ^128,129^. Of the brain motor neurons that expressed proctolin, 69% also expressed the vesicular glutamate transporter (*VGlut*). A proctolin driver line (Proc-T2A-LexA) ^81^ labeled pharyngeal, neck and wing motor neurons (**Figure 5F**), and a proctolin antibody labeled neurons marked by the motor neuron driver line OK6-GAL4 ^130^ (**Figure 5G**). The proctolin receptor is also the most enriched neuropeptide receptor in head skeletal muscle and is present in most heart muscle cells ^131^ (**Figure S16C**), consistent with proctolin’s role in sustaining contraction in tonic muscles ^132,133^. A substantial subset of fly motor neurons may therefore co-release proctolin and glutamate.

### Neuroendocrine neurons of the brain and nerve cord share interoceptive input

Neuroendocrine neurons can release hormones from the brain and the nerve cord. If these distant populations are driven by the same sources, hormone release could be coordinated across the body. To compare what input drives them, we used “influence”, an estimate of how strongly one neuron can affect another over all synaptic paths, weighted by connection strength ^63,134^, which serves as a measure of network proximity. Ranked by influence, the sensory inputs to neuroendocrine neurons were more similar between brain and nerve cord than those to motor neurons (**Figure 5H, Figure S17A–D**). The strongest inputs were interoceptive. Aorta sensory neurons (cell type CB0991 in the connectomes), which respond to circulating sugar ^63,135^, and hemolymph sensory neurons ^136^ had the highest influence on neuroendocrine neurons in both the brain and nerve cord, with abdominal sensors of respiratory gases ^116,123,137,138^ close behind (**Figure S17C**), followed by abdominal segmental ^59^ and multidendritic sensory neurons ^139^.

Ascending and descending neurons (ANs and DNs) could convey this shared input between brain and nerve cord. ANs and DNs of the “visceral control” group ^63^ connected directly to neuroendocrine neurons in both brain and cord (**Figure 5C, D**, **Figure S14F**), received sensory input, and provided output to efferent neurons in both the brain and nerve cord (**Figure S17E, F**). For example, two ascending neurons (AN05B096 and AN05B097) and an FMRFa-positive descending neuron (DNg22) converge on the corazonin neuroendocrine cells of the brain (l_NSC_CRZ) and on FMRFa-positive efferent neurons (EN27X010) (**Figure 5I**). Corazonin signaling alters carbohydrate stores through the fat body ^140^, and FMRFa from thoracic neurons builds glycogen stores in jump muscle ^141^, so this circuit may coordinate carbohydrate metabolism across the body. Two additional examples include one ascending (ANXXX202) and one descending neuron (DNp58), which both receive enteric ^39,142,143^ and aorta sensory neuron (CB0991) input, and both converge on putative abdominal leucokinin (ABLK) neurons (EFFabg36 in both circuits, **Figure S15A**), which regulate water and salt balance ^22^, and on the myosuppressin-expressing medial neuroendocrine cells of the brain (m_NSC_DMS), which control feeding ^144^ (**Figure 5J, K**). Both also influence motor neurons, which would permit hunger and thirst signals to reach motor and neuroendocrine output in parallel. Neuroendocrine neurons in the brain and nerve cord thus share much of their interoceptive drive, carried by ANs and DNs. This shared input may enable coordinated responses to changes in internal state across the body and systemic homeostasis.

### DCV-rich neurons preferentially connect to one another in shared connectivity groups

If neuropeptide signaling were organized independently of synaptic wiring, we would expect DCV-rich neurons to connect to one another no more often than chance. If it is organized by synaptic wiring, we might expect them to connect preferentially to one another. We found the most DCV-rich neurons connected to one another 2.2 times more often than expected (**Figure 6A**). DCV-poor neurons also preferentially synapsed onto one another, and connections between DCV-rich and DCV-poor neurons were rarer than expected. This raised the possibility that DCV-rich neurons are preferentially connected into one or multiple subnetworks that may support different behaviors.

**Figure 6.**
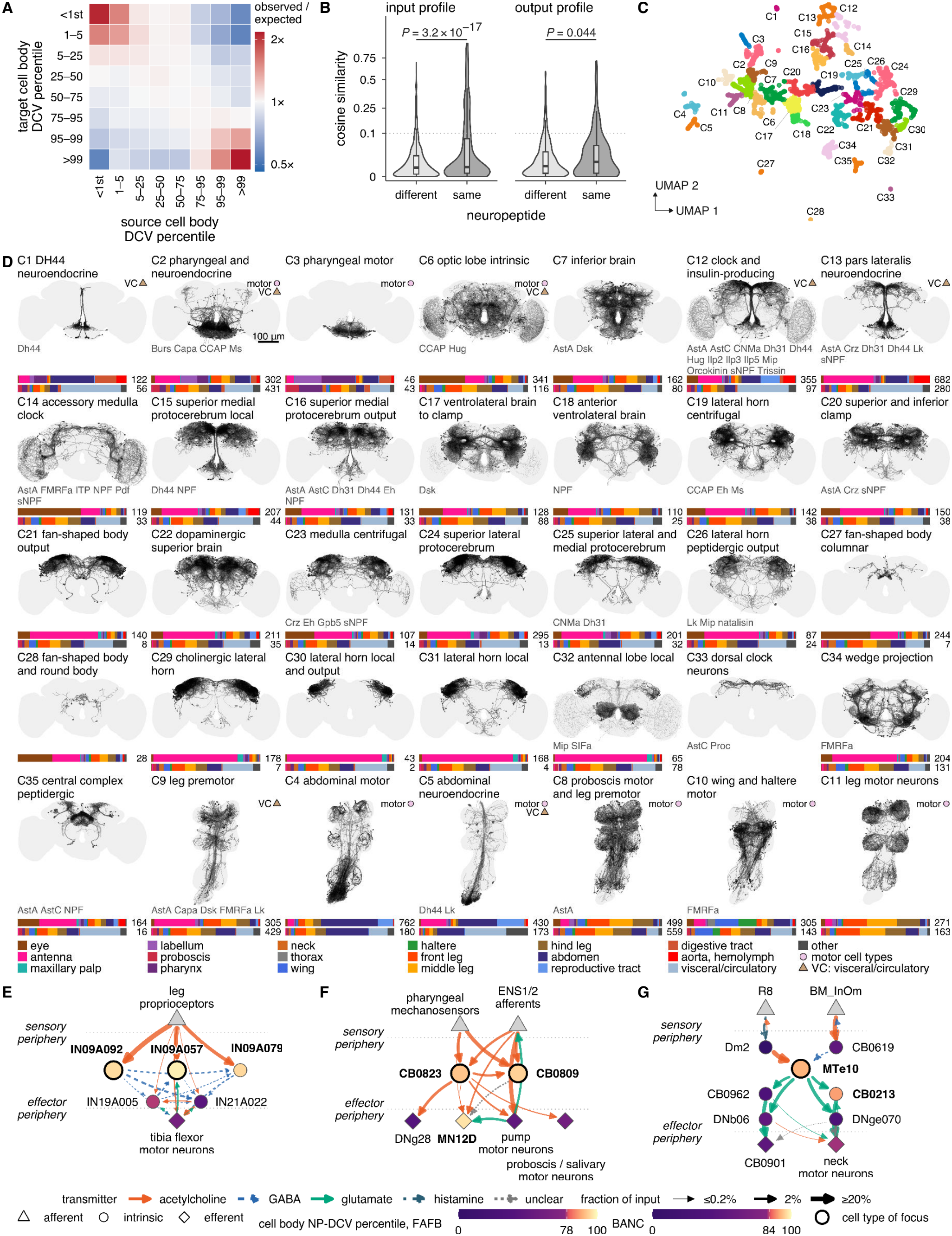
Wiring of DCV-rich neurons. (A) Observed over expected synaptic connections between BANC intrinsic neurons, binned by the cell body DCV percentile of the source (presynaptic) and target (postsynaptic) neuron across the whole CNS (19,173,795 synapses). Connections among the most DCV-poor neurons were 2.1 times more frequent than expected. (B) Cosine similarity of input (left) and output (right) connectivity for cell types expressing the same or different neuropeptides. Connectivity profiles are over pre- or postsynaptic partner cell types, of the 66 BANC cell types with protein-level evidence for one of the 15 neuropeptides. Above 0.10 (dotted line) were 24% of same- vs. 6.6% of different-neuropeptide pairs for input (3.6 times as likely, Fisher’s exact test, P = 3.2 × 10⁻¹⁷), and for output, 13% vs. 8.2% (P = 0.044). (C) UMAP of 3,138 DCV-rich cell types from FAFB and BANC (each connectome’s copy counted separately) by input and output connectivity, colored by the 35 shared connectivity groups (SCGs). Efferent cell types are included, although their outputs are incomplete. (D) Rendering of each SCG’s intrinsic neurons. One neuron (black) per side for each cell type (FAFB brain in frontal view, BANC nerve cord ventral view). Scale bar, 100 µm. Above, SCG number (C1–C35) and name. Gray, neuropeptides of its cell types with protein-level evidence. Circle, the SCG includes motor cell types. Triangle, neuroendocrine (visceral/circulatory, VC) cell types. Bars, fraction of the SCG’s total influence by body part (BANC). Upper, sensory input to the SCG. Lower, output onto effector neurons. Numbers, each bar’s total influence (a.u.). C28 has too few cell types for an effector bar, and C33 too few BANC neurons for either bar. (E–G) Circuit diagrams of DCV-rich intrinsic neurons (black rings, cell types of focus), from sensor–intrinsic–effector triads (7,047 in BANC, through 246 DCV-rich cell types). (E) IN09A092 and IN09A057, between leg proprioceptors and tibia flexor motor neurons. (F) CB0823 and CB0809, from pharyngeal mechanosensory (aPhM4/5) and enteric (ENS1/2) input to pharyngeal motor neurons (MN12D, pump motor neurons). (G) MTe10, from R8 and bristle input to neck motor neurons (CvN4, 6 and 7). BANC (E, F), FAFB (G). Arrow width, fraction of the target’s input. Color, dash, node shape and fill as in Figure 5I**–K**. One color bar per connectome with DCV-rich threshold (FAFB 78th, BANC 84th percentile) marked. Bold, DCV-rich cell type. See also **Figures S18 and S19**.

DCV-rich neurons were wired to one another, but not as a single shared connectivity group (SCG). Cell types that shared a neuropeptide were more likely than other pairs to have similar inputs, yet 50% of such pairs shared no synaptic partners (**Figure 6B**), consistent with most neuropeptides being pleiotropic ^8^. Because DCV-rich cell types differed widely in their synaptic partners, we grouped those of both connectomes by the similarity of their synaptic inputs and outputs, which resulted in 35 SCGs (**Figure 6C** and **Table S5**). A cell type usually fell in the same SCG in FAFB and BANC (**Figure S18A, D**). The SCGs were in different parts of the CNS and differed in their transmitters and known neuropeptides (**Figure 6D, Figure S18B, C, E**). They included the circadian clock neurons (C14), neuroendocrine cells (C1, C2, C5, C12 and C13), pharyngeal motor cells (C3), proboscis motor and leg premotor neurons (C8), fan-shaped body tangential and hΔ neurons (C35), leg premotor neurons (C9) and antennal lobe circuits (C32). Thus, DCV-rich neurons form several distinct groups, each embedded in a different circuit, and no neuropeptide is restricted to a single group.

### DCV detections can be used to reinterpret neuronal circuits

Some DCV-rich interneurons are part of short sensor-to-effector pathways, in which a sensory neuron influences a behaviorally related effector neuron both directly and through a DCV-rich interneuron (**Figure 6E–G**, **Figure S19**). For example, two DCV-rich local neurons (IN09A092 and IN09A057) receive leg proprioceptor input and influence tibia flexor motor neurons (**Figure 6E**). In the wing system, a DCV-rich interneuron (IN17A085) receives wing proprioceptor input and connects directly to a wing motor neuron (**Figure S19A**). In another case, a DCV-rich interneuron (INXXX390) receives abdominal touch and taste input and provides output to motor neurons of the segment that contains the neurohemal organs, where hormones are released into the hemolymph (**Figure S19B**).

Similar pathways may regulate feeding. Two DCV-rich interneurons (CB0823 and CB0809) relay pharyngeal mechanosensory and enteric input onto pump motor neurons (**Figure 6F**) and could adjust the vigor of swallowing ^145^. Enteric and abdominal afferents reach the sugar-sensing diuretic hormone 44 (DH44) neuroendocrine neurons ^23^ through recurrently connected DCV-rich interneurons (**Figure S19C**). A DCV-rich descending neuron (DNg26), which expresses allatostatin C (AstC) and Hugin ^76^, receives abdominal wall sensory input and drives wing steering motor neurons directly and, indirectly, Hugin-expressing neuroendocrine neurons, which suppress feeding and promote locomotion ^146^ (**Figure S19D**).

Other pathways may adjust gains between their neurons to account for ethologically relevant changes in the external sensory world, e.g., the color of light, temperature, or time of day. A DCV-rich visual projection neuron (MTe10) receives color input and influences DCV-rich neck motor neurons that orient the head (**Figure 6G**). A DCV-rich accessory medulla neuron (aMe4) receives chromatic input and provides a large fraction (17–21%) of the input to the arousal neurons of the clock (l-LNv), which release pigment-dispersing factor (PDF) ^147–149^ (**Figure S19E**). A DCV-rich centrifugal neuron (cM08b) is thought to express MIP ^150^, a neuropeptide that stabilizes sleep ^151^. It receives antennal cold-sensing input ^152^ through a DCV-rich clock neuron (DN1a), which expresses CCHa1 and DH44 ^142^, and returns output to the medulla (**Figure S19F**). In each of these circuits, a sense reaches its output both directly and through a DCV-rich neuron, whose neuropeptide can change how strongly that sense drives the output.

### DCV-rich neurons are enriched in sensory-to-effector pathways related to internal state

If neuropeptides set behavioral states such as hunger and arousal, DCV-rich neurons should be located along or across the pathways that carry information about internal state. Influence can be measured at both stages, from each sense onto DCV-rich neurons and from DCV-rich neurons onto each class of effector. We defined a sensory channel as the afferents of one sensory modality in one body region or internal organ, and measured how strongly each channel influenced DCV-rich cell types. Interoceptive channels from the pharynx, gut, reproductive tract, and the circulatory sensors, namely the aorta sensory neurons (CB0991) and the hemolymph sensors (interoceptive subesophageal zone neurons, or ISNs, and AC neurons) showed a strong positive correlation between influence and DCV density. In contrast, most exteroceptive channels, such as vision, audition and touch, as well as proprioceptive inputs showed negative correlations overall, although single DCV-rich cell types lie on some of these pathways (**Figure 7A**). Running the analysis backward from each effector class, the neurons that most influenced neuroendocrine neurons and the crop and pharynx motor neurons tended to be DCV-rich, and those upstream of skeletal motor neurons, especially those for the wings, halteres and neck, did not (**Figure 7B**).

**Figure 7.**
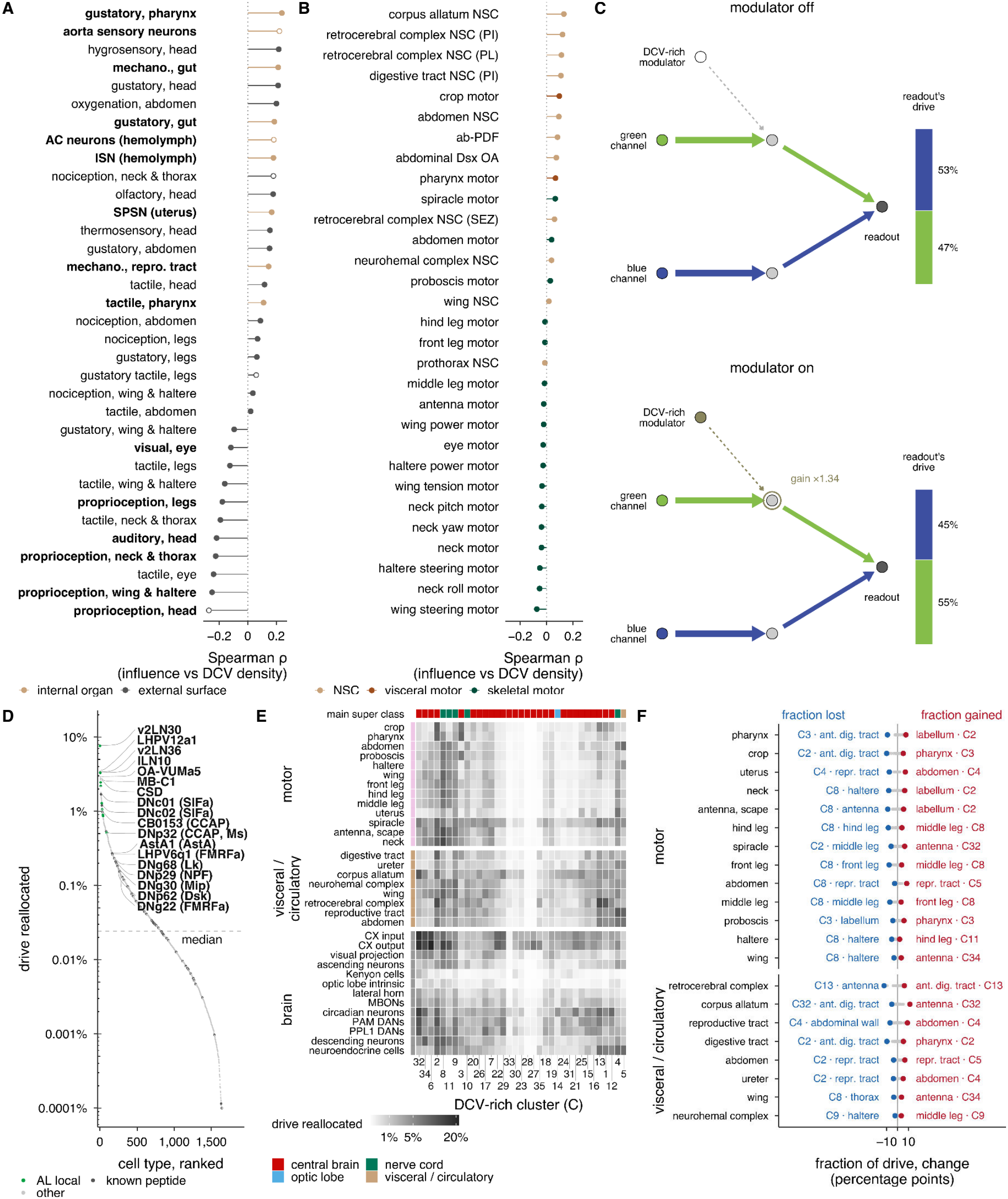
DCV-rich neurons are enriched in internal-state pathways and can modulate sensory influence. (A) Correlations between sensory pathway influence and DCV density across interoceptive and exteroceptive sensory organs. For each sensory channel (afferents of one sensory modality in one body region or internal organ), Spearman ρ across cell types between the channel’s influence and cell body DCV density. Open, channels with fewer than 4 sensory neurons. Color, internal or external surface organ. Bold, channels named in the text. Channel ρ correlates with afferent DCV density (ρ = 0.72, 34 channels). (B) As (A), for influence onto each efferent class (87,121 intrinsic neurons), showing the 30 with at least 4 neurons. NSC, neurosecretory cell. Color, NSC, visceral motor or skeletal motor. Class ρ correlates with efferent class cell body DCV density (ρ = 0.65 for those shown, 0.43 for all 44). (C) Schematic of the model used in (D–F) in a simple network, in which two sensory channels drive a readout neuron through one interneuron each, and a DCV-rich modulator raises the gain of the green channel’s interneuron. Top, modulator off. Bottom, modulator on. Arrow width, synapse count. Bars, the readout’s fraction of drive from each channel. (D–F) Modeled reallocation of sensory drive in BANC when DCV-rich neurons raise their partners’ gain. (D) Drive reallocated by each DCV-rich cell type with partners (1,650 of the 1,679 screened) sorted by rank. Green, antennal lobe local neurons. Black, cell types with a known neuropeptide (named in parentheses). Gray, other cell types. Drive reallocated is the fraction of the sensory drive to central brain neurons that shifted between 24 sensory body parts. The number of partners explains 44% of the variation in drive reallocated. (E) Drive reallocated at each target (rows) by each SCG (columns) of Figure 6. Nerve cord neuromere targets are included in the statistics but not displayed for simplicity. In 60% of SCG-target pairs less than 1% of drive shifted, and more drive shifted at targets driven by more senses (Spearman ρ = 0.57, 46 targets). (F) Largest loss (blue) and gain (red) in each effector group’s fraction of drive from one sensory body part (percentage points), over all 35 SCGs. Labels, sensor and SCG. See also **Figure S20**.

Neuropeptidergic capacity is therefore concentrated in pathways from internal senses to neuroendocrine and visceral motor output, perhaps because these pathways depend on internal state, while fast visual and skeletal motor circuits rely more on small-molecule transmission.

### Modeling how DCV-rich neurons reallocate sensory drive

Neuropeptides act mostly through G-protein-coupled receptors, and change excitability and synaptic gain over hundreds of milliseconds to minutes ^8,10,153^. To examine how such changes could alter how sensory inputs drive a neuron, we turned back to our “influence” measure ^63^. In this model, the influence of one neuron on another decreases with increasing network distance between them. Although receptor expression is unknown, we let a DCV-rich neuron raise the gain of all of its direct postsynaptic partners by the same factor (1.34-fold, **Figure S20A**). We then measured how much of a downstream (readout) neuron’s sensory drive shifted from one sensory channel (the olfactory receptor neurons of one type, or all the sensory neurons of one body part) to another, which we refer to as drive reallocation. A DCV-rich neuron can reallocate drive without being on the direct path from sensor to target, because it can act through its partners’ other inputs (**Figure 7C**).

We applied the model in the olfactory system, where the effects of some neuropeptides are known (**Figure S20B**). Olfactory receptor neurons detect odorants at the periphery and those that express the same receptor converge onto glomeruli in the antennal lobe (AL) where they synapse onto local neurons (LNs) and second-order projection neurons (PNs). AL output reaches the Kenyon cells of the mushroom body, an olfactory memory center, and the lateral horn, thought to serve innate behavior ^154,155^. A subset of the “Patchy” LNs, lLN2P ^156^, express MIP ^157^, and of the three morphologically indistinguishable lLN2P subtypes, lLN2P_b has the highest DCV density. Like the candidate MIP-expressing LNs of that study, it also receives the most input from the serotonergic CSD neuron. Exogenous MIP application reduces the responses of receptor neurons to a food odor in two glomeruli, DM2 and DM5, and increases them in two others, DM1 and DM4 ^157^. Raising the gain of the partners of lLN2P_b reallocated 13% of lateral horn drive and 17% of Kenyon cell drive among the 61 olfactory receptor neuron types. DM1’s fraction of drive increased at both the lateral horn and Kenyon cells, DM4’s fraction increased at the lateral horn, and DM2’s and DM5’s fractions decreased at Kenyon cells, matching the direction of MIP’s effect. Lowering the gain reversed each of these shifts (**Figure S20C**, lLN2P_b row). The model thus produced results consistent with known neuropeptide effects.

When applied more broadly, each of the 21 antennal lobe cell types we tested as modulators reallocated drive, from 1.1% to 13% at the lateral horn, and each favored its own glomeruli and odor categories (**Figure S20C**). For instance, one modulator (v2LN36), whose morphology is sexually dimorphic and depends on mating state ^158^, shifted lateral horn drive toward pheromone channels. Kenyon cells and lateral horn neurons responded differently. Most modulators (19 of 21) reallocated more drive at Kenyon cells than at the lateral horn (**Figure S20C**). DCV-rich lateral horn neurons that synapse onto PNs, grouped by SCG (**Figure 6C**), had the opposite bias, with 6 of 7 groups reallocating more drive at the lateral horn than at Kenyon cells, by up to 7.1% (**Figure S20C**). Because each Kenyon cell receives input from only a few glomeruli ^159^, a gain change would shift more of its drive among them, which would alter the combination of glomeruli from which the mushroom body forms odor associations. Lateral horn neurons integrate input from many glomeruli ^155^, so the same change shifted less of their drive but reordered more of their inputs, which would shift the balance among the odors that drive innate behavior (**Figure S20C**, Methods). Lengthening the partners’ time constants instead of raising their gain changed response latency, with a similar pattern across modulators (**Figure S20D**). The same gain change can therefore affect Kenyon cells and lateral horn neurons differently.

### Modeling how DCV-rich groups reallocate sensory drive across the CNS

Across the whole CNS, an individual DCV-rich cell type rarely shifted much sensory drive. In BANC, we raised the gain of the partners of each of 1,679 DCV-rich cell types in turn and measured how drive was reallocated from 24 sensory body parts (each grouping the sensory neurons of one body part across modalities) in central brain neurons (**Figure 7D**). Most cell types (78%) shifted less than 0.1% of drive. Antennal lobe LNs shifted the most, partly because each has many partners, followed by cell types with known neuropeptides, including SIFa, crustacean cardioactive peptide (CCAP) and allatostatin A (AstA). Among the labeled cell types with known neuropeptides, 8 of 11 are descending neurons (**Figure 7D**), whose many partners include the ascending neurons that carry sensory drive from the body to the brain.

Groups of DCV-rich cell types had larger and selective effects. We raised the gain of the partners of each of the 35 SCGs (**Figure 6C**) and followed the fraction of drive from each sensory body part to 46 groups of target neurons (**Figure 7E, F**). Each SCG had a specific effect, changing only a few targets. The targets that changed most were those that combined several senses. They included the central complex, where 16 of the 35 SCGs had their largest effect, the clock neurons, dopaminergic neurons, and the neuroendocrine neurons of the retrocerebral complex. Targets dominated by one body part, such as Kenyon cells (the antenna) and optic lobe neurons (the retina), changed the least.

In most cases, the sense whose fraction of drive grew was the one that most strongly drives the SCG itself. Over the 24 sensory body parts, the two were positively correlated for 31 of 35 SCGs (**Figure S20G**), as would be expected if each SCG’s partners are on the pathways that carry its own sensory input. The antennal lobe SCG (C32), which contains the MIP-expressing LNs and the SIFa neurons, raised the antenna’s fraction of drive to central complex output neurons from 33% to 51%, and raised it at clock neurons and the corpus allatum, at the expense of the retina. The proboscis motor and leg premotor SCG (C8) did the opposite at the central complex, moving drive from the antenna to the middle leg. Different SCGs could thus set which sense dominates the input to the central complex to guide navigation.

SCGs of the feeding and neuroendocrine systems instead balanced taste and the internal senses. The pharyngeal and neuroendocrine SCG (C2) shifted the drive of crop motor neurons from enteric input (66% to 56%) toward pharyngeal input. Three neuroendocrine SCGs (C1, C12 and C13), which include the insulin-producing, corazonin and DH44 cells, lowered the antenna’s fraction of drive to the neuroendocrine neurons of the retrocerebral complex in favor of enteric and pharyngeal senses. The abdominal SCGs (C4 and C5) shifted the drive to neuroendocrine neurons of the reproductive tract from the abdominal wall toward sensory neurons of the abdomen and the reproductive tract itself. Many of the largest effects arose with neither the SCG nor its partners in the strongest path from sense to target (77%, **Figure S20E**), suggesting effects are often mediated through weaker parallel pathways.

## Discussion

We mapped neuropeptidergic dense core vesicles (DCVs) across two fly connectomes, and found that neuropeptidergic capacity is broad and graded, extending beyond a few specialized cells. In BANC, 16% of cell types are DCV-rich (22% in FAFB), among them 33% of motor neuron types. Afferent, intrinsic and efferent neurons all contain DCVs, so neuropeptides can act at every level of a sensory–effector pathway. Moreover, these fractions are likely a lower bound on neuropeptide use, because our DCV-rich threshold was calibrated based on highly neuropeptidergic cell types. Neurons therefore appear to span a continuum of neuropeptidergic capacity, with DCV-rich cell types at its upper end, and most other neurons using neuropeptides at lower levels, often as co-transmitters ^33–36^. Indeed, fly transcriptomes suggest that 63% of central brain neurons express a neuropeptide gene, and gene atlases of an ant, honeybee, mosquito and spider also show broad, graded expression of neuropeptide-processing genes (**Figure S5G, H**), suggesting this may be a common principle across species ^160^.

Within neurons, the density, localization and appearance of DCVs are stereotyped by cell type. DCV density in the cell body and primary neurite is correlated between cell types on the left and right sides of the nervous system and between individuals, providing a reproducible estimate of a cell type’s neuropeptidergic capacity (**Figure 1**). Most DCVs beyond the cell body are enriched near presynaptic sites (**Figure 3**). A few cell types, among them the clock and SIFa neurons, instead contain large pools of DCVs far from synapses. These are candidates for extrasynaptic release ^10^, including from structures that lack conventional presynaptic specializations such as potential cytonemes and neurohemal sites. DCV appearance is also characteristic of a cell type (**Figure 4**). This may reflect the neuropeptides a cell produces, its peptide-processing machinery and/or the maturation of its vesicles. Recently, it was shown that vesicle classes can also differ by neuron type in *Hydra* ^52^. If this is conserved across species, orthologous cell types ^161^ and their neuropeptides ^7,162,163^ may be readily inferred as more connectomes become available.

DCV localization and how DCV-rich neurons are wired indicate that neuropeptide signaling is largely coordinated with synaptic connectivity. DCV-rich neurons preferentially synapse onto one another forming shared connectivity groups (**Figure 6**). How closely neuropeptide signaling aligns with synaptic wiring depends in part on how far neuropeptides travel from their release sites, which differs for synaptic, paracrine and neuroendocrine release ^164^. Neuropeptide diffusion has not been measured systematically, however, indirect estimates range from ∼14 µm for pigment-dispersing factor in the fly ^165^ to over 100–200 µm for somatostatin in the mouse cortex ^166^. With comprehensive structural labeling, EM connectomes could serve as a substrate for modeling how far signaling molecules, including neuropeptides, spread from release sites. Release near synapses could give a neuropeptide synaptic partner specificity, whereas diffuse release could more readily reach neurons that are not synaptically connected, as with neuroendocrine neurons when they interact by paracrine signaling ^39^. In *C. elegans*, the neuropeptide network inferred from ligand and receptor expression forms a dense “wireless” network, organized largely independent from the synaptic wiring diagram ^12,13^ (but see ^167^). In the fly, our data instead suggest that neuropeptide signaling is largely embedded in synaptic wiring.

Neuropeptidergic capacity is not uniformly spread across a connectome. DCV-rich neurons are concentrated on pathways that link internal senses to neuroendocrine and visceral-motor output, and are less prevalent in fast visual and skeletal-motor circuits, consistent with neuropeptides acting where circuit output depends on internal state (**Figure 7**). A single neuropeptide often serves several functions ^8,163^. Cell types that produce the same neuropeptide are more similar in their synaptic partners than expected by chance, yet most are non-overlapping (**Figure 6**). The same neuropeptide can therefore act within largely separate circuits, which could contribute to their pleiotropy. Neuromodulators also permit the same circuit to produce different outputs ^6,70^. Our results illustrate loci within connectomes where this modulation could act. In a simple model, raising the gain of a single antennal lobe cell type’s synaptic partners was sufficient to reallocate sensory drive, often through many weaker parallel pathways.

By detecting DCVs across two connectomes, we add to wiring diagrams a structural correlate for neuromodulation. For any circuit, our detections now specify which neurons are DCV-rich, where their DCVs are concentrated and which neurons are best positioned to be influenced by them. Researchers can now use this information to inform genetic and functional tests. This work complements neuropeptide-receptor maps now emerging ^77,81,142^ and could be combined with expansion-based light microscopy ^168^ or correlated EM and tomography ^169,170^ to further resolve which neuropeptides are released where and how their receptors are localized. The same approach can be applied to other connectomes as they are completed, to identify how neuromodulation can reshape each circuit’s output.

### Limitations of the Study

First, each connectome is a static reconstruction from a single animal. EM is a high-resolution, comprehensive imaging technique, but not a dynamic one, so it rarely captures vesicular fusion. We note that DCV locations can reflect multiple features including storage, trafficking and/or release. In the one cell type where fusion has been mapped, s-LNv ^54^, DCV release occurs at locations with high DCV densities (**Figure 3**) consistent with high DCV densities we observe in other cell types. We therefore infer neuropeptide release based on DCV enrichment. Second, current connectomes do not resolve individual receptors nor directly map their diversity. Our detections therefore characterize the sources of neuropeptide signaling, whereas identifying their targets will require receptor maps that are currently being released ^77,81,142^. Third, classifying DCVs by their appearance performs well at identifying cell types, but it is more challenging to predict neuropeptides within each DCV. This is because our ground truth is at the level of cell types, multiple neuropeptides can be expressed in the same cell type, and few *Drosophila* cell types share the same neuropeptide combinations. A supervised network nonetheless predicted 15 of 21 neuropeptides from images alone, and more ground truth from more connectomes should improve both classification and detections overall. Finally, we developed a highly simplified model. We used influence as a readout, which estimates network distance rather than simulating activity, and our analysis does not integrate the sign of connections, the time course of diffusion, and receptor diversity or binding dynamics ^8,10,153^. Real neurons are complex and nonlinear, so the model provides qualitative rather than quantitative predictions.

## Resource availability

### Materials availability

This study did not generate new unique reagents.

### Data and code availability

Ground truth annotations on EM data used to train our models are available at https://doi.org/10.7910/DVN/AJTJKJ. Code for building and running our models is available at https://github.com/htem/drosophila_dense_core_vesicles (dcv_segmentation) and archived as `drosophila_dense_core_vesicles` 1.0.0 (https://doi.org/10.5281/zenodo.24696517). The `dcvdetect` Python package, for running our DCV detectors on new EM data, is publicly available at https://github.com/htem/dcvdetect and archived as `dcvdetect` 1.0.0 (https://doi.org/10.5281/zenodo.24693670). Analysis code is at https://github.com/htem/drosophila_dense_core_vesicles (dcv_analysis), in the same archive. The literature-based annotation of neuropeptide expression is available at https://github.com/flyconnectome/drosophila_neuropeptides and archived as `drosophila_neuropeptides` 1.2.1 (https://doi.org/10.5281/zenodo.20818143).
Per-neuron DCV counts, densities and volumes are in **Tables S1 and S2**. BANC and FAFB per-neuron DCV scores, metrics and coordinates are deposited at Harvard Dataverse (https://doi.org/10.7910/DVN/AJTJKJ) and are available in FlyWire Codex as per-neuron attributes. A precomputed Neuroglancer annotation layer showing the DCV segmentation is available at neuromaps.app, for BANC at https://neuromaps.app/v/fruitfly_cns_banc, and for FAFB at https://neuromaps.app/v/fruitfly_brain_fafb. A BANC Neuroglancer view is also available at https://ng.banc.community/view. DCV detections across the BANC and FAFB volumes can be viewed as Neuroglancer layers (BANC: `precomputed://gs://fly_dense_core_vesicles/banc_dcv_detect_v1`, and FAFB: `precomputed://gs://fly_dense_core_vesicles/fafb_dcv_detect_v1`).
Any additional information required to reanalyze the data reported in this paper is available from the lead contact upon request.

## Acknowledgments

This work was inspired by the thesis work of Hannah Somhegyi. We thank Michael Pankratz, Dick Nässel, Isabel Beets and Anthony Crown for discussions and comments on the manuscript; Arie Matsliah for making our results available through FlyWire Codex; Eric Perlman and Jasper Phelps for maintaining the BANC data infrastructure in CAVE; Noah Pettit for the FAFB mitochondrion segmentation and the BANC mitochondrion-to-neuron assignment, and for sharing both; Diane-Yayra Adjavon, Mala Murthy and Jan Funke for discussions and feedback on DCV detection; Sven Dorkenwald for advice on DCV discrimination; Ramin Khajeh for feedback on the modeling; Erika Donà, Sebastian Cachero, Anthony Azevedo, Yichen Luo, Yerbol Kurmangaliyev and Orkun Akin for discussions related to neuropeptide identity and gene expression among *Drosophila melanogaster* neuronal cell types; Erika Donà for identifying CCHa1 neurons in the ventral nerve cord; Minsu Kim for initial work on annotations and ground-truth, and Paul L. Tang and Emily Ye for help with additional ground-truth annotation; Ian Orchard and Angela Lange for the proctolin antibody; Jung Hwan Kim for the goat anti-chicken Cy3 antibody; Shu Kondo, Tatsuo Okubo and Yi Rao for finding and sharing published light microscopy data; Erin Allen, Yerbol Kurmangaliyev, Weiwei Liu, Shuqiang Li and Neşet Özel for sharing and responding to questions about processed single-cell transcriptomic data; Damon Clark for discussing his group’s experience detecting DCVs in FIBSEM data. This work was supported by NIH grant R01NS121874 to W.-C.A.L. M.Z. was supported by funding from the FWO Odysseus Type I grant WIRED2FEED G0ASQ25N and KU Leuven C+ grant CPC1/26/008. A.S.B. was supported by a Sir Henry Wellcome Postdoctoral Fellowship (222782/Z/21/Z) and a Warren Alpert Distinguished Scholar award. A.S.B. thanks Rachel I. Wilson for her support. W.G. acknowledges support from the Murthy lab and funding from a W. M. Keck Foundation award and an NINDS R35 award to Mala Murthy. Our work has benefited from the O2 High-Performance Compute Cluster, supported by the Research Computing Group, at Harvard Medical School (https://it.hms.harvard.edu/our-services/research-computing). Stocks obtained from the Bloomington *Drosophila* Stock Center (BDSC) were used in this study. The BDSC is supported by grant P40OD018537 from the NIH Office of Research Infrastructure Programs (ORIP) in collaboration with the National Institute of General Medical Sciences (NIGMS), National Institute of Neurological Disorders and Stroke (NINDS), and National Institute of Child Health and Human Development (NICHD).

## Author Contributions

W.-C.A.L. and A.S.B. conceived the study. Curation of training data and development of deep learning models by K.M.D., Y.A., S.G., M.Z. and A.S.B. S.G. produced the first whole-cell DCV detections in FAFB. Y.A. produced the first cell body DCV detections in FAFB. K.M.D. improved and expanded these detections into our production versions, including into BANC. A.S.B. and K.M.D. conducted machine learning for DCV discrimination. A.S.B., M.Z. and G.S.X.E.J. built a mapping between cell types of the connectomes and reported wet-lab neuropeptide expression. Y.A., K.M.D., R.M., M.Z. and S.G. organized ground-truth annotation of DCVs in EM data. This annotation was conducted by F.S., J.J., E.Y., E.X., Z.C., J.S., D.A., S.C. and W.G. Confocal imaging and immunohistochemistry by J.S. and M.Z. Pilot analyses were conducted by Z.C., T.H.M., Y.A., K.M.D. and A.S.B. Authors A.S.B., M.Z. and W.-C.A.L. directed and managed the study. A.S.B. performed the paper’s analyses. K.M.D. and A.S.B. coordinated code and data release. A.S.B., M.Z. and W.-C.A.L. wrote the paper, with feedback from T.H.M.

## Declaration of generative AI and AI-assisted technologies in the manuscript preparation process

Our code base and detection methods began before the advent of agentic AI tools. During the preparation of this work, the authors used large language models, Claude Code (Opus 5.5, provided to HHMI-affiliated laboratories by HHMI) and the Harvard AI Sandbox (https://www.huit.harvard.edu/ai-sandbox, accessed 2026), in order to review, recommend and execute code for analyses, to draft code and methods documentation for human review, correction and editing and to assist in copy editing this manuscript. After using these tools, the authors reviewed and edited the content and take full responsibility for the content of the published article. All output was evaluated for accuracy, in compliance with the Harvard University Generative AI guidelines (https://www.huit.harvard.edu/ai/guidelines). The Harvard AI Sandbox is a secure environment in which all queries are recorded.

## Supplemental information

**Figure S1.**
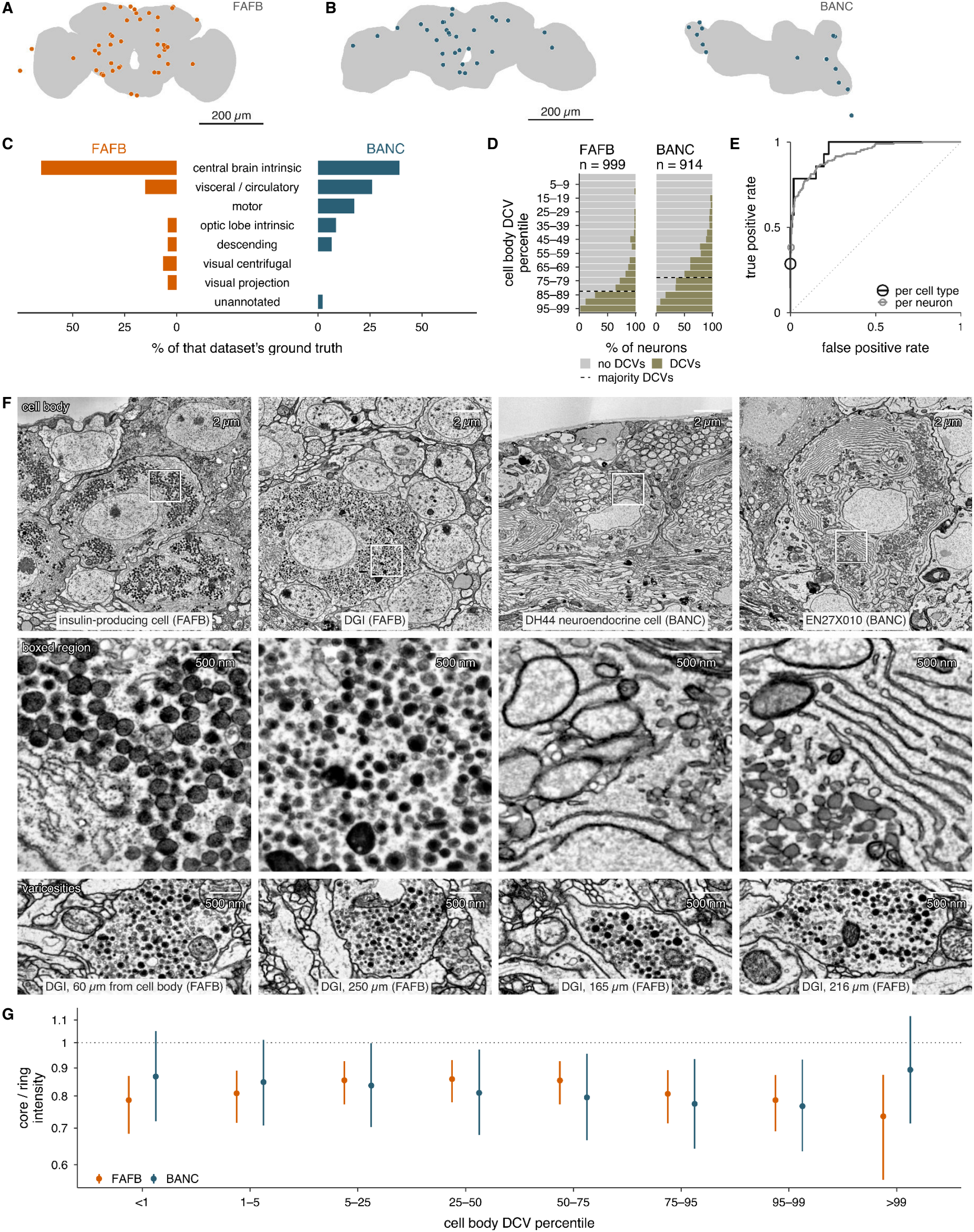
Ground truth, human review and DCVs in EM. Related to Figure 1. (A, B) Locations of cell body cutouts annotated to train and test the DCV detector, in (A) FAFB (46), frontal view. (B) BANC (46, 15 in the nerve cord, with 45 drawn because one lacks a recorded position), brain frontal, nerve cord ventral views. (C) Ground-truth cell bodies per super class. (D) Human review of 999 FAFB and 914 type-matched BANC cell bodies, by cell body DCV density percentile. (E) Receiver operating characteristic (ROC) curve of cell body NP-DCV density against the FAFB review, per neuron (AUC 0.94, n = 990) and per cell type (AUC 0.96, n = 121 types). Open circles, DCV-rich threshold. (F) Electron micrographs of DCVs. Top row, cell bodies of four DCV-rich cell types (insulin-producing cell and dorsal giant interneurons (DGI) in FAFB, and DH44 neuroendocrine cell and EN27X010 in BANC). Middle row, the boxed region enlarged. The DH44 neuroendocrine cell body also holds large, pale membrane-bound compartments, which appear to be dilated cisternae of the endoplasmic reticulum. Bottom row, DGI varicosities in the neuropil, labeled by distance from the cell body. (G) Electron density of DCV core relative to surrounding cytoplasm. Core (eroded DCV mask) over adjacent-ring intensity (core and ring as drawn in **Figure S2B**) for every cell body DCV detection, binned by the neuron’s cell body DCV density percentile. Median and interquartile range. Dotted line, parity.

**Figure S2.**
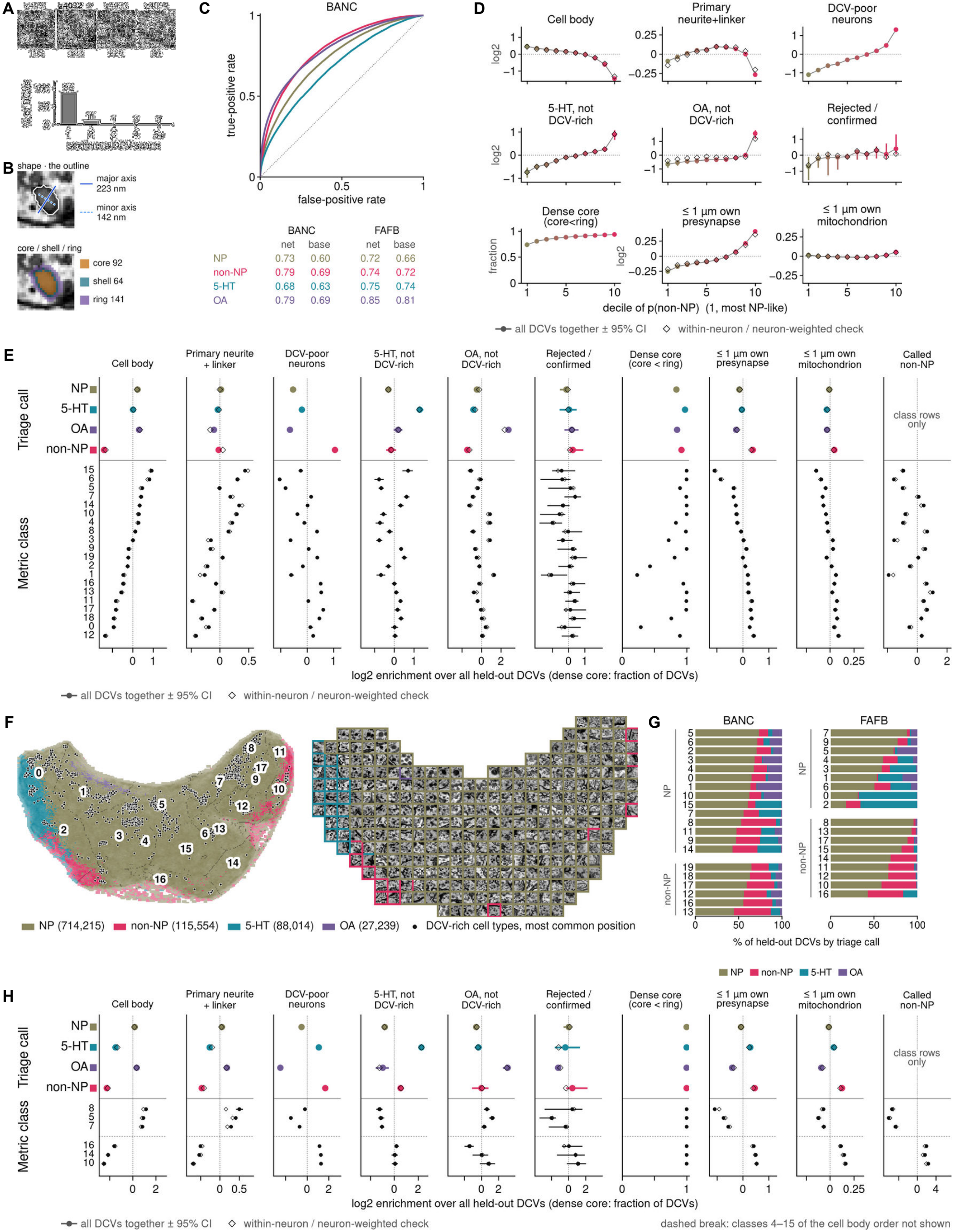
The triage network. Related to Figure 1. (A) Electron micrographs of one DCV (from DNp32) across four serial-sections. Check mark on the section (z4092) where it is the largest (number of pixels the DCV covers below each micrograph). Below, the number of serial-sections each DCV spans (88% are in one). (B) DCV outline, axes and regions (with number of pixels in the core, shell, and ring regions). (C) Performance of the triage network on DCVs of cell types held out of training. Each curve is the receiver operating characteristic (ROC) for separating one triage class from the other three, in BANC (158,212 DCVs of 703 cell types). Below, area under the curve (AUC) for the network (net) and for a logistic regression on the 19 measurements (base), BANC and FAFB (101,280 DCVs of 508 cell types). (D) As Figure 1I, with held-out DCVs divided into ten equal groups (deciles) by the probability that the network assigns to the non-NP classes, 1 − p(NP), from the most NP-like (decile 1) to the least (decile 10). (E) The test of Figure 1I with every BANC metric class, ordered by cell body enrichment. (F–H) FAFB whole-cell DCVs, with a triage network, metric classes and maps fitted on FAFB alone. (F) As Figure 1H, for FAFB (945,022 DCVs from 690 neurons, EM at 8 nm, 18 metric classes, black dots for 1,699 DCV-rich cell types), with NP assigned at p(NP) ≥ 0.17. (G) Triage classifications of held-out DCVs of labeled cell types (BANC 151,842, FAFB 100,843) in each metric class of Figure 1H and (F), with classes grouped as enriched in DCV-poor neurons or not. (H) As Figure 1I (5,338,716 held-out DCVs in 8,413 neurons), with FAFB’s three most and three least cell-body-enriched metric classes.

**Figure S3.**
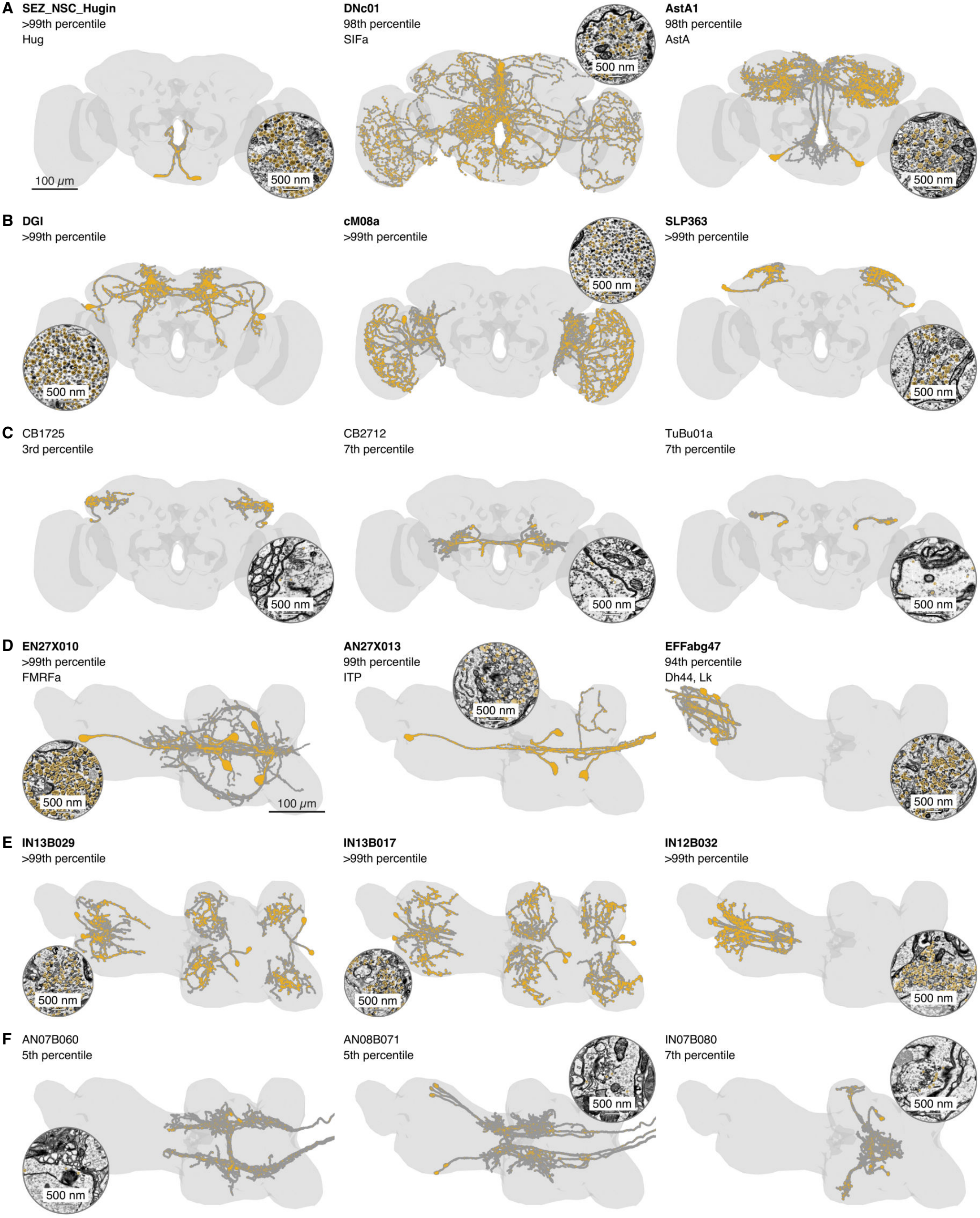
Exemplar cell types across the DCV density range. Related to Figure 2. As in Figure 2D–**F**. (A–C) FAFB cell types with (A) protein-level neuropeptide evidence, (B) DCV-rich status but no known neuropeptide and (C) a density below the 5th percentile of cell-type medians. Gray, up to four neurons rendered per type. Amber, whole-cell NP-DCV detections (subsampled). Under each name, the median percentile of the type’s neurons, by cell body DCV density, among all scored neurons, and any known neuropeptide. Bold, DCV-rich. (D–F) Same categories in the BANC nerve cord, up to six neurons rendered. In (D), AN27X013 (ITP) is matched by driver line, not protein-level evidence. Insets (A–F), EM through one cell body, NP-DCVs overlaid. Scale bars, 100 µm (first tiles of A and D) and 500 nm (insets).

**Figure S4.**
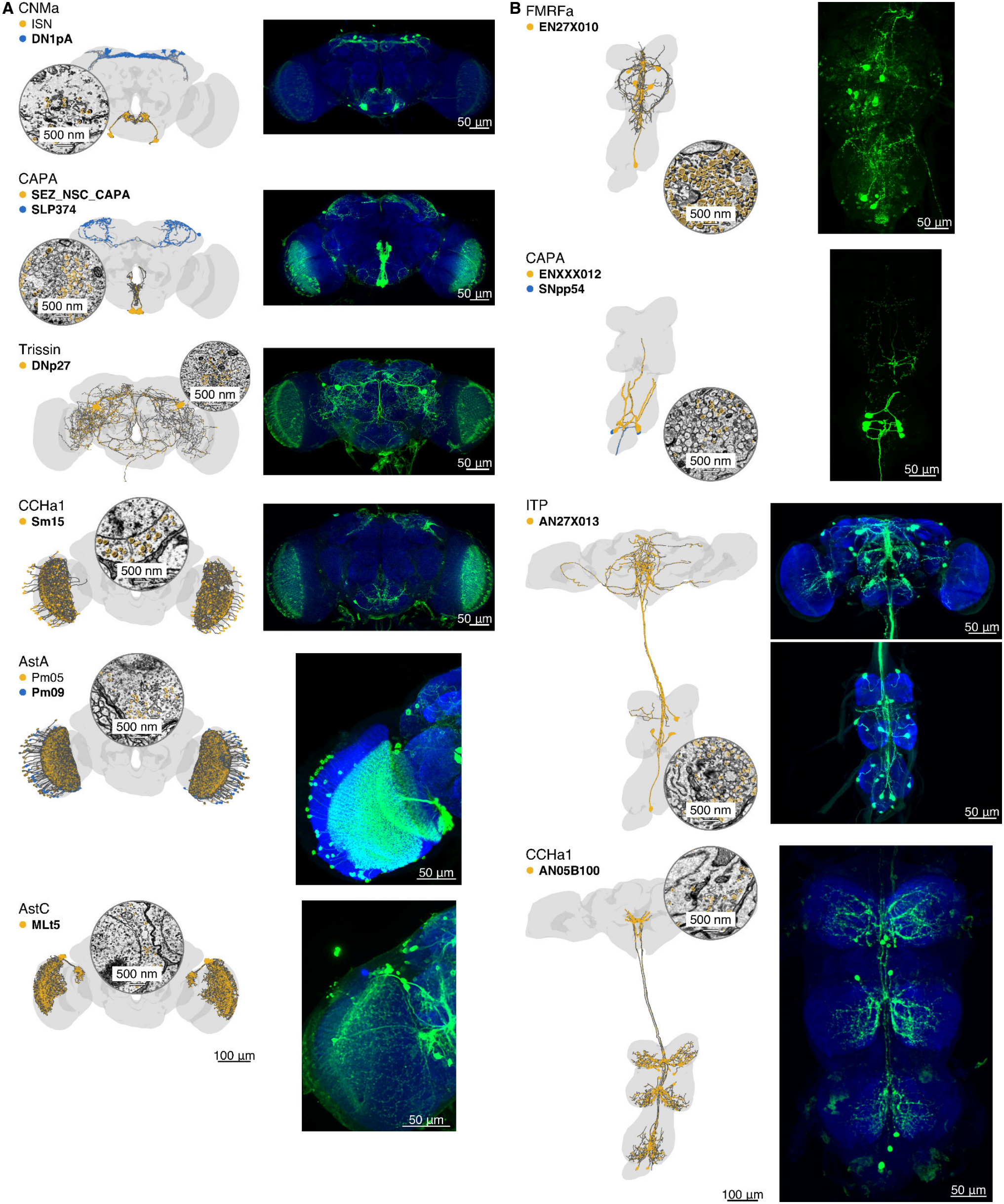
Neuropeptidergic cell types matched between light microscopy and connectomes. Related to Figure 2. (A, B) One row per neuropeptide, showing cell types matched to their expression patterns, between EM (left) and light-microscopy (right) (Zandawala lab, neuropeptide driver lines). Gray, neuron meshes. Dots, a subsample of whole-cell NP-DCVs (Figure 1H). Where a row has two cell types, one has NP-DCVs rendered in amber and the other in blue. Bold, DCV-rich cell types. (A) FAFB, brain. (B) BANC nerve cord, or brain-and-cord when a neuron is in both. The CCHa1 row in (B) matches AN05B100 to a CCHa1-M nerve cord image ^81^. The AstA and AstC rows in (A) match Pm05 and Pm09 (AstA) and MLt5 (AstC) to optic-lobe images from the same study. Circles, EM through the cell body of one neuron of the row’s first cell type listed, NP-DCVs amber. Scale bar, 500 nm. Light microscopy, GFP (green) and neuropil (blue) where shown. Scale bars, 50 µm. Scale bar on meshes, 100 µm.

**Figure S5.**
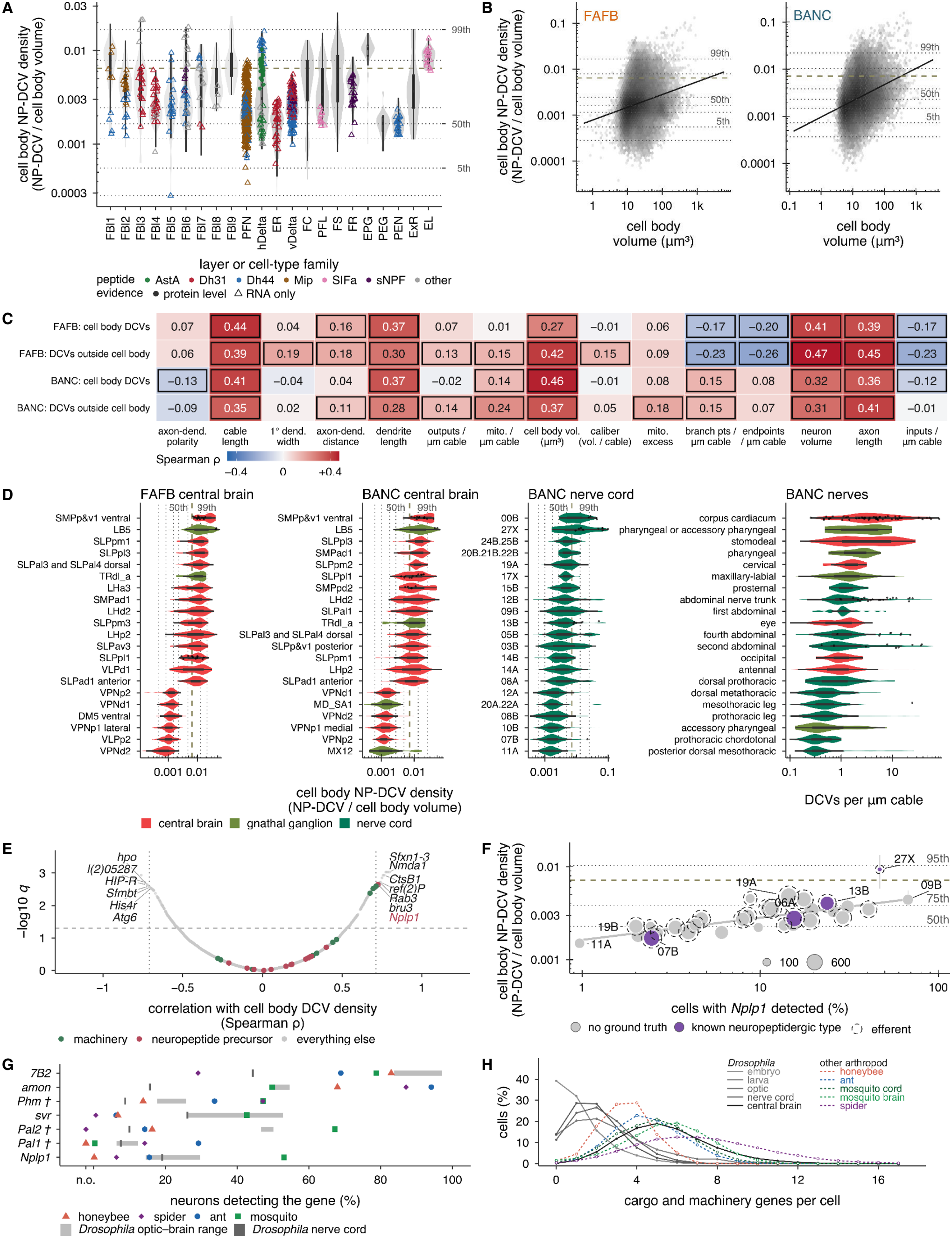
Correlates of cell body NP-DCV density, and neuropeptidergic gene expression. Related to Figure 2. (A) FAFB cell body NP-DCV density of fan-shaped body tangential neurons by layer, followed by other central complex families. Gold-brown dashed line, DCV-rich threshold. Points, neurons with a known neuropeptide (color, the neuropeptide, and shape, type of evidence). (B) Cell body NP-DCV density as a function of cell body volume. Shading, neurons per bin. Black line, log-log fit. (C) Per-neuron Spearman correlation of DCV density with neuronal metrics, using all detected DCVs (not only NP-DCVs). Rows, DCV density in the cell body and DCVs outside the cell body (inside a neuropil) per µm of cable. Mito., mitochondria. Excess, residual of log count on log cable, caliber and synapses. Outlined, |ρ| ≥ 0.1. (D) The 15 highest and 6 lowest hemilineages ranked by median cell body NP-DCV density (20 or more neurons), and BANC nerves by whole-cell DCVs per µm of cable. Black points, neurons with protein-level evidence. (E) Spearman correlation of 7,290 genes’ expression with median cell body DCV density across 32 nerve cord hemilineages. Dashed line, Benjamini–Hochberg q = 0.05. Dotted lines, family-wise threshold. Correlations of neuropeptide-processing and DCV-machinery genes persisted after controlling for cell body volume and sequencing depth (partial ρ = 0.52–0.80). (F) Median BANC cell body NP-DCV density as a function of the percentage of cells with *Nplp1* detected (depth-matched), per nerve cord hemilineage (32, ρ = 0.78). Size, BANC neurons. Gray line, fit without hemilineage 27X. (G) Machinery-gene and *Nplp1* detection in four other arthropods, compared with the fly optic-lobe and brain range (gray bar) and nerve cord (tick). n.o., no ortholog. †, amidation enzyme. (H) Cargo and machinery genes detected per cell in ten atlases, depth-matched to 2,817 UMI. Gene sets differ (57–58 fly, 17–23 ant, honeybee and mosquito, more in the spider).

**Figure S6.**
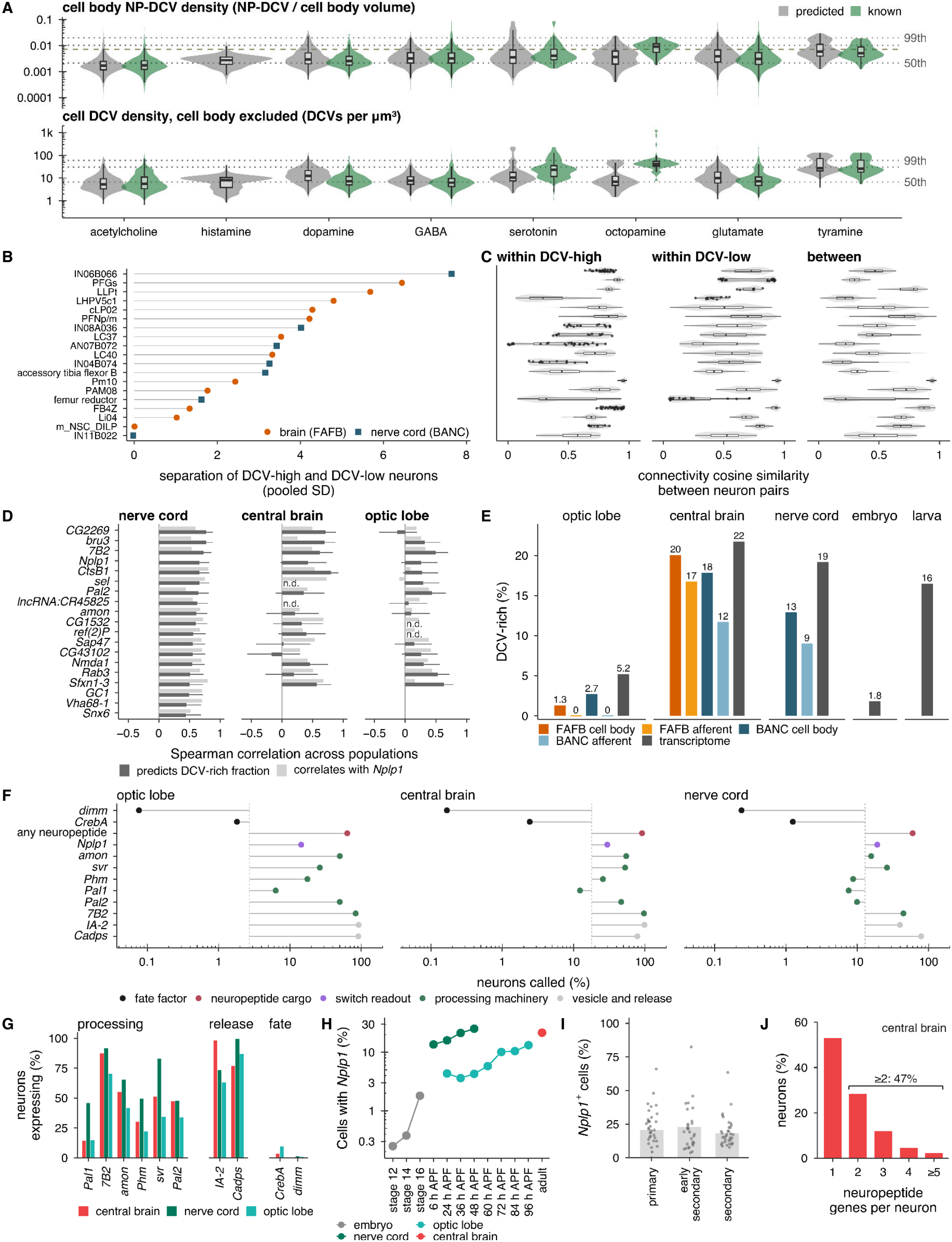
DCV-rich subtypes, neurotransmitter class and transcriptomic readouts. Related to Figure 2. (A) BANC DCV density by neurotransmitter, predicted and known, for cell types whose predicted neurotransmitter agrees between FAFB and BANC. Histamine and tyramine, predicted only in BANC, are not filtered for agreement. Top, cell body NP-DCV density. Gold-brown dashed, DCV-rich threshold. Bottom, whole-cell DCVs outside the cell body per µm³ of neuron volume outside the cell body. Dotted, 50th, 95th and 99th percentiles of predicted neurons in each facet. (B) Candidate cell types whose neurons divide into a DCV-high and a DCV-low group by cell body DCV count (each group with four or more neurons). Separation, the difference between the two groups’ mean log DCV count, divided by their pooled standard deviation. (C) Cosine similarity of connectivity between neuron pairs within DCV-high, within DCV-low and between groups. Black dots, neuron pairs (where there are 30 or fewer). (D) Dark bars, for each gene, the correlation across populations (hemilineages or cell types) between the fraction of cells expressing the gene above a threshold and the fraction of neurons that are DCV-rich in the connectome (Spearman ρ, 95% interval). Light bars, the gene’s correlation with *Nplp1*. n.d., gene cannot be thresholded in that region. Transcriptomes are depth-matched to 2,817 UMI per cell unless otherwise noted. (E) DCV-rich percentage by region in connectomes and transcriptomes (*Nplp1* detected). Connectome neurons include those whose own cell body DCV density is above the threshold. Afferent bars, percentage of sensory cell types that are DCV-rich by axonal DCV density (whole-cell model). Embryo (stage 16) and larva, transcriptome only. (F) Neurons classified as neuropeptidergic by each candidate gene, or by detection of any neuropeptide precursor gene, per region, transcriptome over all cells of each atlas. Dotted, the BANC DCV-rich rate. (G) Raw detection of machinery genes and two fate factors in central brain ^100^, nerve cord ^87^ and optic lobe ^103^. (H) Cells with *Nplp1* detected across development. Gray, *elav*+ cells of whole embryos at stages 12, 14 and 16 ^178^. Green, nerve cord. Teal, optic lobe. Red, adult central brain. (I) Nerve cord cells with *Nplp1* detected, by birth order (primary, early secondary, secondary). Bars, cells from all stages together. Points, hemilineages (Wilcoxon signed-rank, primary vs. secondary, on hemilineage means). Median P over 100 random downsamplings of each cell’s reads to a common depth was 0.0011, 0.016, 0.29 and 0.50 at 6, 24, 36 and 48 h after pupal formation, and 0.060 with all stages together. (J) Number of different neuropeptide precursor genes detected per neuron in the adult central brain ^100^, among the 181,637 neurons with at least one of 52 precursor genes at two or more reads. Bracket, the 47% with two or more.

**Figure S7.**
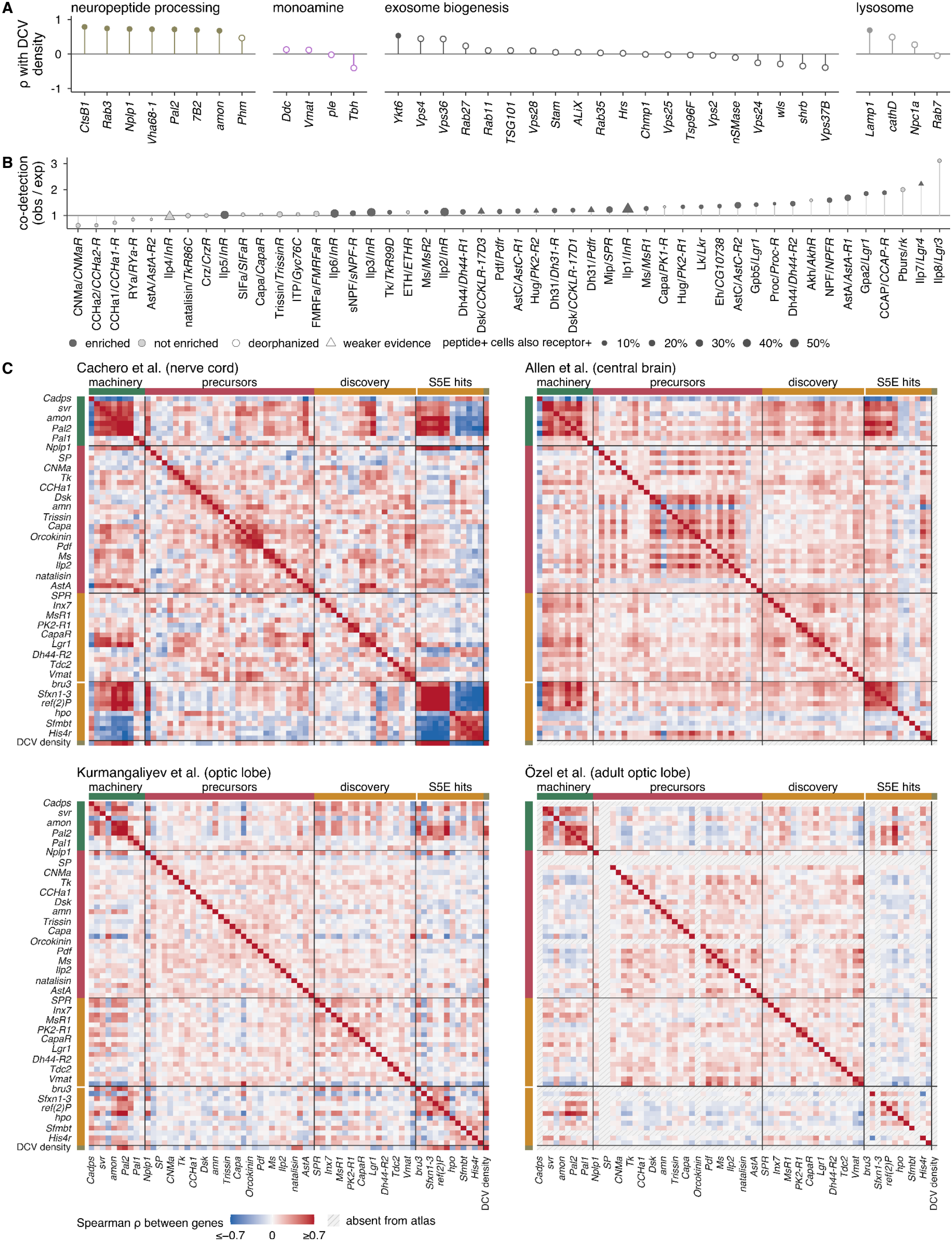
Co-detection of neuropeptides with their receptors, and co-expression of neuropeptidergic genes. Related to Figure 2. (A) Spearman correlation between each gene’s expression and median cell body NP-DCV density across 32 nerve cord hemilineages ^87^, for neuropeptide-processing, monoamine, exosome-biogenesis ^91,221^ and lysosome genes. Filled, Benjamini–Hochberg q < 0.05. Ykt6 is a SNARE protein needed for exosomal Wnt secretion ^222,223^ that also fuses Lamp1-positive vesicles with secretory granules during crinophagy, their degradation in lysosomes ^92^. Lamp1 marks late endosomes and lysosomes ^224^. *Trh* and *Tdc2* are absent because they were detected in too few hemilineages to pass the gene filter (Methods). (B) Observed over expected co-detection of each neuropeptide–receptor pair in single central brain cells ^100^ (48 pairs). Dark gray, Benjamini–Hochberg q < 0.05 (one-sided hypergeometric, 30 pairs). Raw counts. Pairings, **Table S4**. Circles, pairs rated high confidence in the table (deorphanized). Triangles, pairs rated medium confidence (weaker evidence), based on our assessment of the literature. Size, percentage of neuropeptide-expressing cells also expressing the receptor. (C) Gene-by-gene Spearman correlation over populations in four atlases, the nerve cord hemilineages ^87^, central-brain populations ^100^, pupal optic-lobe cell types ^103^ and adult optic-lobe clusters ^172^. Gene order follows the nerve cord heatmap. Colored blocks, processing machinery, neuropeptide precursors, discovery genes and the genes of **Figure S5E**. Gray striped cells are genes absent from that atlas. DCV row, median cell body DCV density per population, where populations map to the connectome.

**Figure S8.**
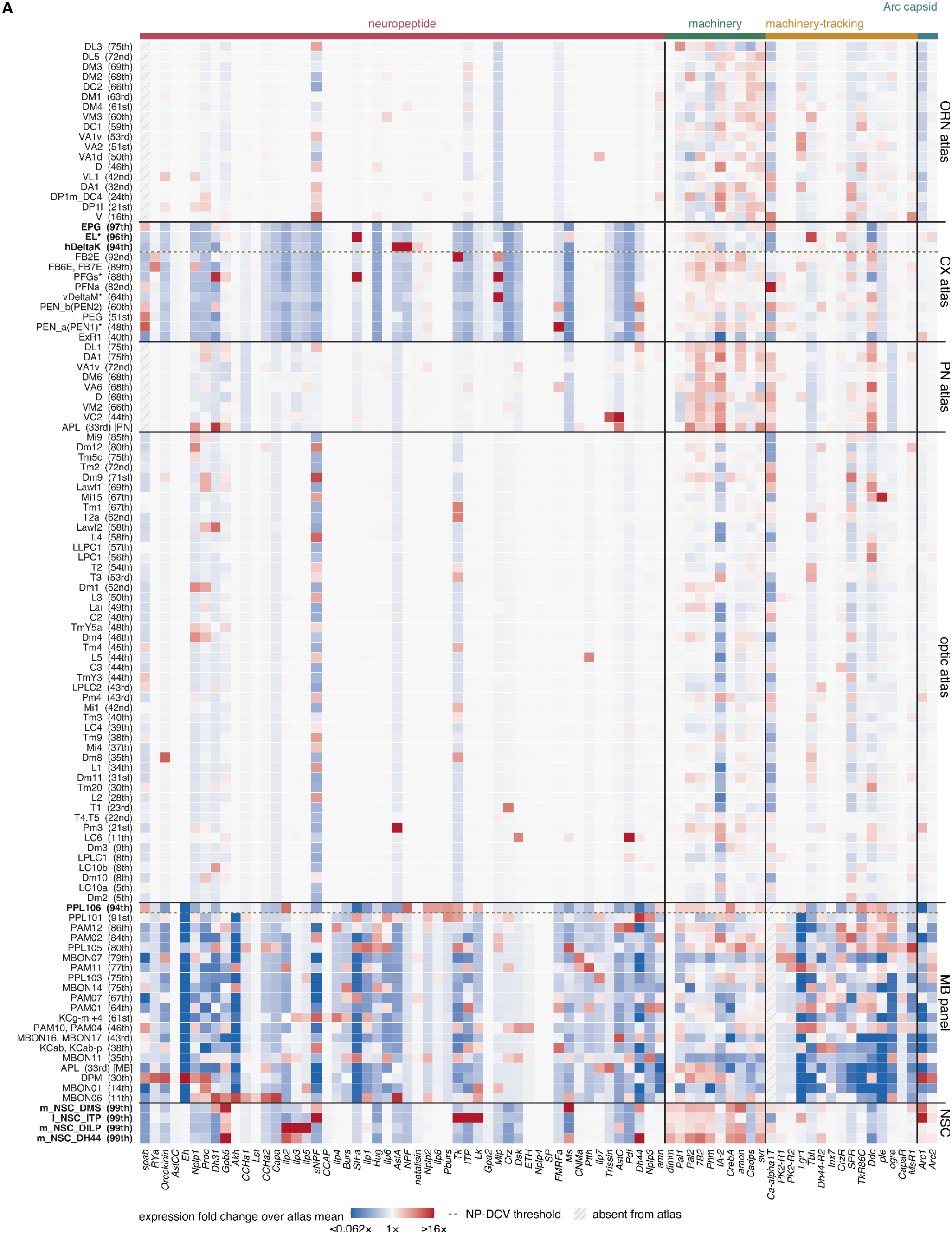
Neuropeptide and machinery gene expression by cell type, ordered by DCV density. Related to Figure 2. (A) Expression of genes in 110 cell types: olfactory receptor neurons, central complex, projection neurons, optic lobe, mushroom body (bulk RNA-seq) and, below, four neuroendocrine cell types (the NSC block) from the central brain atlas ^100^ (cell-type names inferred from marker genes, Methods). Columns, genes in four families: neuropeptides, known machinery, machinery-tracking genes (15 genes, including *ple*) and Arc capsids. Gray striped cells are genes absent from that atlas. In parentheses, DCV density percentile within the dataset (cell body NP-DCV density, or axonal DCV density for olfactory receptor neurons). Bold, DCV-rich types. Gold-brown dashed, DCV-rich threshold. Asterisk, a type label the atlas marks uncertain.

**Figure S9.**
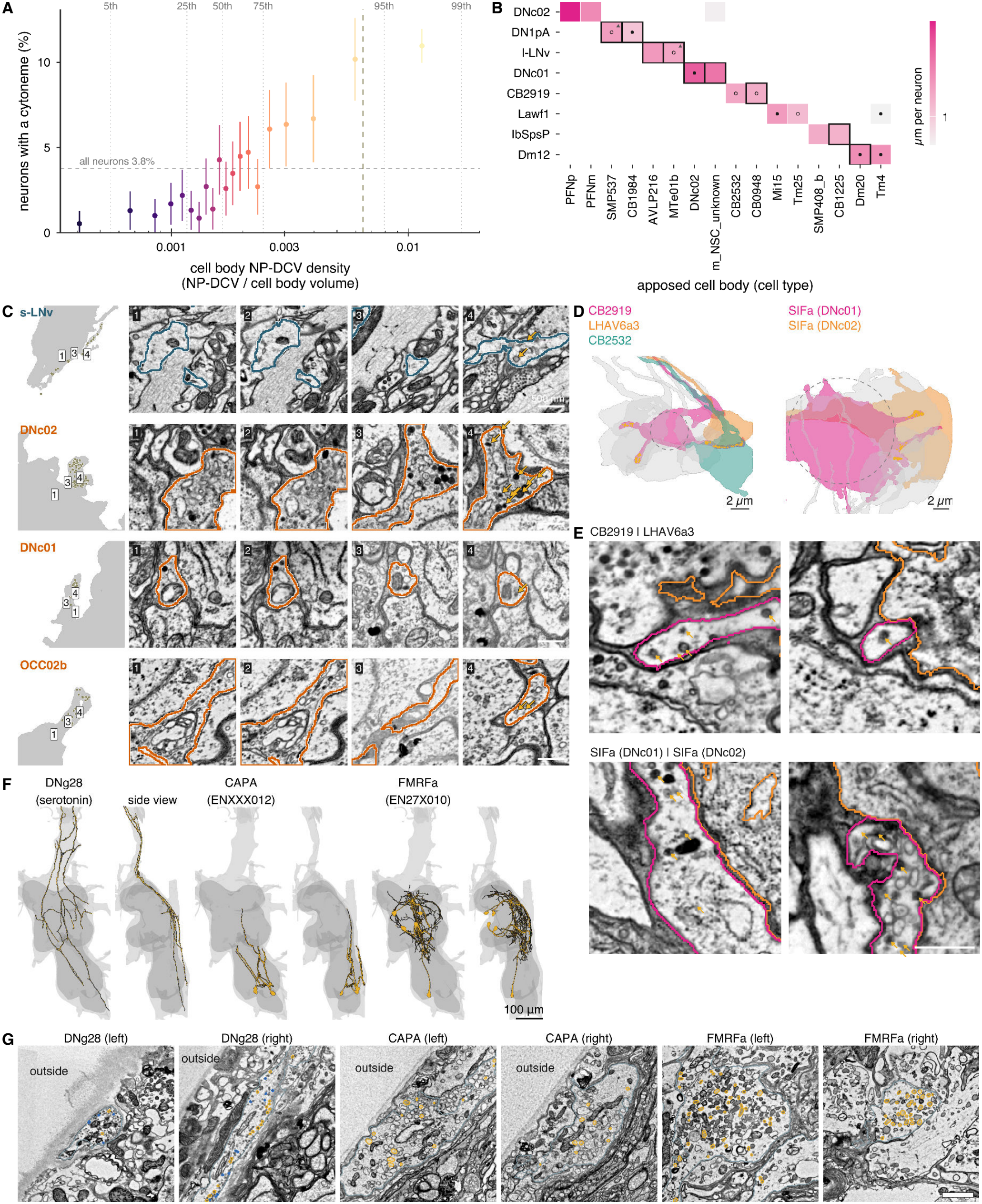
Potential cytonemes. Related to Figure 3. (A) As Figure 3C, for FAFB (109,406 neurons, all neurons 3.8%, odds ratio per 10-fold density 6.1, 95% CI 5.1–7.3). (B) Cell types apposing potential cytonemes. Rows, source types. Columns, their two most-apposed cell body types. Fill, µm of process within 100 nm of that cell body per source neuron. Dot, synapses between the two types (filled, at least 5). Black frame, above a local-cell-body null (25 of 177 type pairs, Benjamini–Hochberg q < 0.1). Triangle, both hemispheres contribute. Processes carry 3.7 times (95% CI 2.1–7.3) the NP-DCVs per µm where they contact another cell body (91 processes). (C) Each verified process in EM, continuous with its cell body. Locator (gold-brown, NP-DCVs, with tiles 1–4) and 2.0 µm tiles from where the process leaves the cell body (1, 2) to its NP-DCV-filled part (4, arrowheads). Outline, the neuron’s segment (FAFB vermilion, BANC blue). (D) Cell body processes (pink) of CB2919 against the cell bodies of LHAV6a3 and CB2532 (orange, teal), and of a SIFamide (SIFa) neuron (DNc01) against the cell body of a second SIFa neuron (DNc02, orange). Gray, other cell bodies within 100 nm. Gold, the processes’ NP-DCVs. Dashed circle, the cell body surface. Scale bars, 2 µm. (E) EM at two contacts of D, two sections each, for CB2919 with LHAV6a3 and DNc01 with DNc02. Process pink, apposed neuron orange. Arrows, NP-DCVs. Scale bar, 500 nm. (F) DNg28, CAPA (ENXXX012) and FMRFa (EN27X010) neurons over the nerve cord (BANC), dorsal (left) and side (right) views. Black, neuron meshes. Amber, NP-DCVs. Blue, DCVs classified as 5-HT. Gray, neuropil (dark) and tissue outline (light). DNg28 is an efferent serotonergic type (2 neurons) and is not DCV-rich. (G) EM at boutons of these neurons, 5 µm fields. Outline, the neuron’s segment. Amber, NP-DCVs. Blue, DCVs classified as 5-HT. Outside, the exterior of the tissue. The FMRFa fields do not include the exterior. Scale bar, 1 µm. FAFB NP-DCVs unless stated.

**Figure S10.**
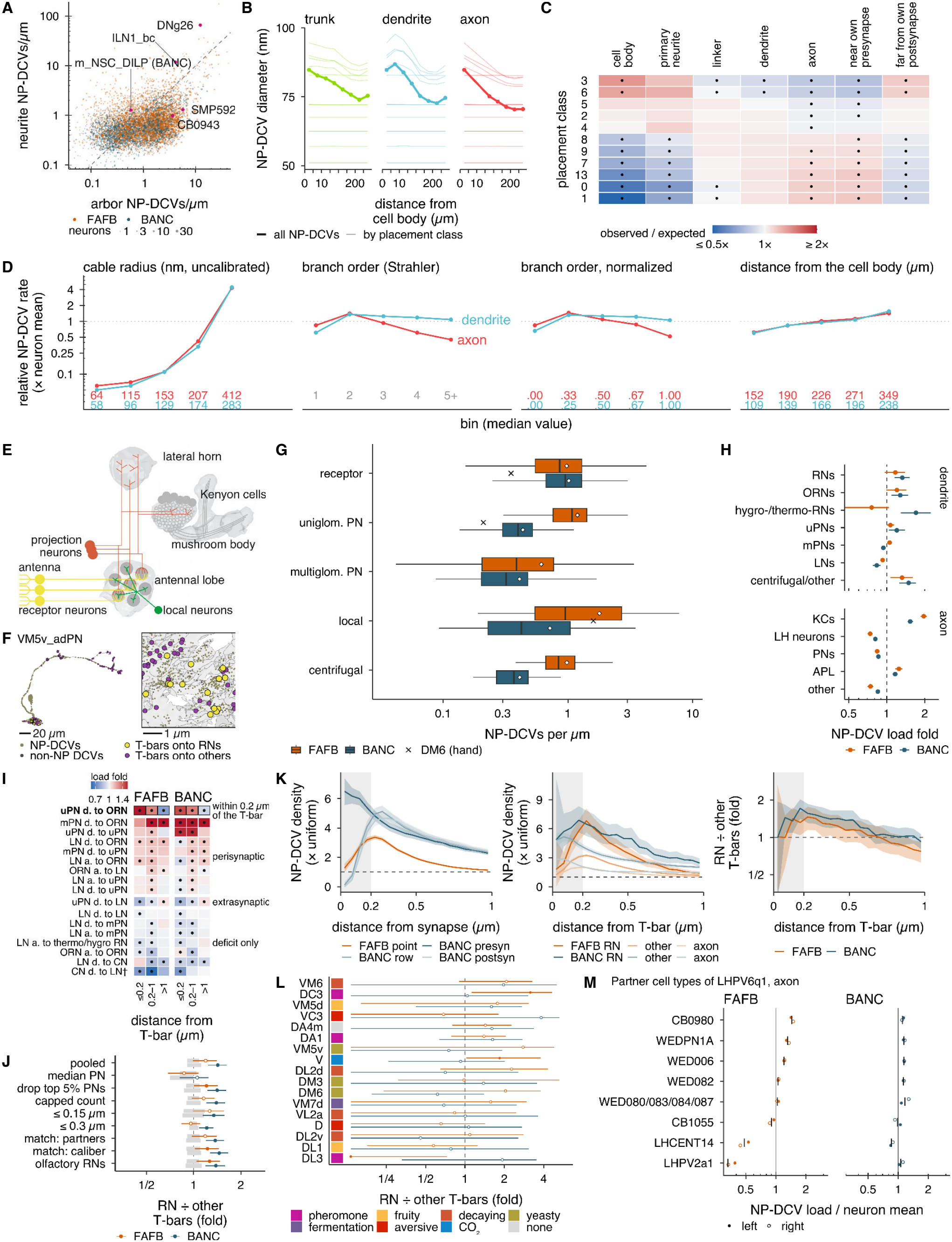
Subcellular and synaptic distribution of NP-DCVs. Related to Figure 3. (A) Primary-neurite against arbor NP-DCV density by cell type (4,230 FAFB, 3,456 BANC types). Magenta, the cell types of Figure 3E (m_NSC_DILP from BANC). Dashed line, equal density. (B) NP-DCV diameter by geodesic distance from the cell body in trunk (primary neurite and linker), dendrite and axon. Thin, each placement class. (C) DCV placement classes by compartment (observed over expected). Dot, the same sign in at least 60% of neurons carrying the class. (D) Rate of NP-DCVs within 1 µm of own presynaptic sites, relative to the neuron’s mean, across fifths of cable radius, branch order and distance from the cell body (6,942 neurons). (E) Antennal lobe receptor neurons (RNs), projection neurons (PNs) and local neurons (LNs). (F) A uniglomerular PN (VM5v_adPN) dendrite with NP-DCVs and T-bars onto RNs or other partners. (G) NP-DCVs per µm of cable by antennal lobe class, each connectome on its own skeletons. Box, quartiles. Diamond, mean. Cross, DM6 hand count ^215^. (H) NP-DCV load at PN dendritic T-bars onto RNs relative to the PN’s other T-bars (1.2 FAFB, 95% CI 0.96–1.4, and 1.3 BANC, 95% CI 1.2–1.5). CIs, bootstrap over PNs. Below, PN axons by partner class. (I) The same by distance from the T-bar, for connections whose fold excludes 1 in both connectomes in at least one band. Dot, 95% CI excludes 1. a. and d., presynaptic axon and dendrite. Dagger, fewer than 10 presynaptic neurons in a connectome. (J) The RN preference within 0.2 µm of the T-bar under 9 planned robustness checks (3 pass). Gray, RN labels shuffled within each PN. (K) NP-DCVs by distance from the synapse point, relative to a uniform spread through the cytoplasm. Left, each connectome’s point definition. Middle, T-bars by partner class. Right, RN against other T-bars. Bands, 95% CI over neurons. (L) The within-0.2 µm fold by glomerulus (17 glomeruli, FAFB–BANC ρ = −0.30). Filled, CI excludes 1. Strip, odor scene. (M) NP-DCV load of LHPV6q1 axonal partner types relative to the neuron’s mean. Filled, left. Open, right. Bar, median. FAFB NP-DCVs unless stated. Panels C, D and H–M exclude efferent neurons.

**Figure S11.**
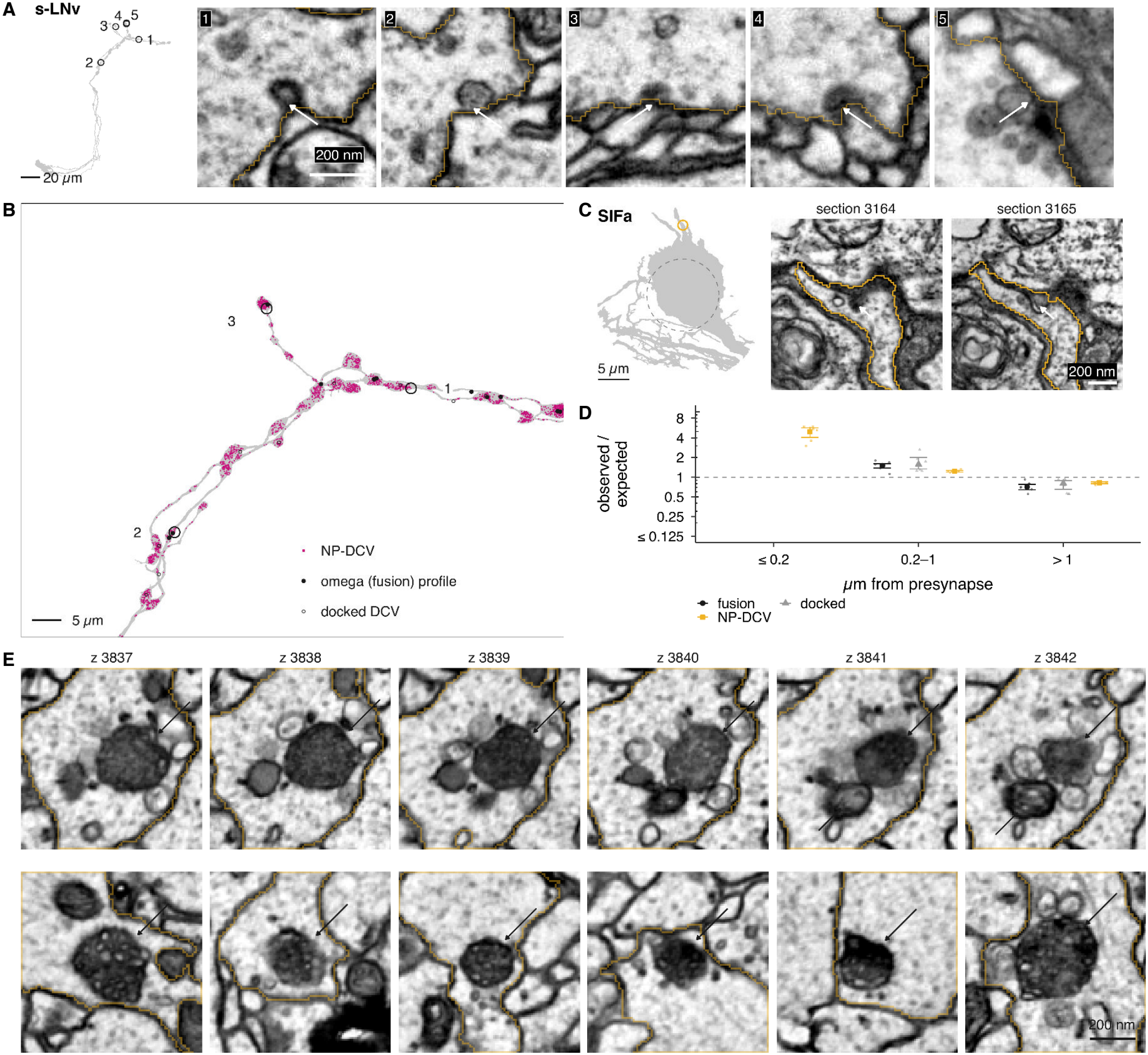
DCV fusion and multivesicular body-like structures. Related to Figure 3. (A) Omega profiles on s-LNv boutons (FAFB v14, 4 nm, 600 nm fields) at five sites on three left s-LNv neurons. Arrows, the pore. At sites 4 and 5 the opening is not resolved. Further omega profiles, with pale cores presumably due to cargo expulsion, are at a neurohemal release site in FAFB, for example seven within 1 µm of FlyWire voxel 132541, 59142, 5946 (4 × 4 × 40 nm). (B) The terminal arbor around sites 1–3 of A, on the two s-LNv neurons of Figure 3L, with NP-DCVs in magenta, omega profiles as black dots and docked DCVs as open circles. Scale bar, 5 µm. (C) An omega profile in a cell body process of a SIFa neuron (DNc01), 5.4 µm past the cell body surface, on two consecutive sections. (D) s-LNv fusion sites, docked DCVs and NP-DCVs by distance from the neuron’s own T-bars, over caliber-matched cable (7 neurons, 59 fusion sites ^54^). Fusion sites, 1.5-fold 0.2–1 µm and 0.71-fold beyond 1 µm. Within 0.2 µm, too few are expected to test (not drawn). Bars, 95% CI over neurons. (E) Candidate multivesicular bodies or lysosomes (BANC), found by eye, that the BANC mitochondria model labels as mitochondria. Top, a dense body without cristae in an m_NSC_DMS neuroendocrine cell, six 45 nm sections (arrows from the upper right marking the body and arrows from the lower left marking a mitochondrion). Bottom, six more in insulin-producing cells (m_NSC_DILP). Leech serotonergic neurons take DCVs retrieved after release from the cell body into multivesicular bodies ^225^, and fly secretory cells degrade surplus secretory granules by fusing them with lysosomes ^226^. Scale bar, 200 nm. FAFB NP-DCVs unless stated. Fusing and docked DCVs were manually annotated.

**Figure S12.**
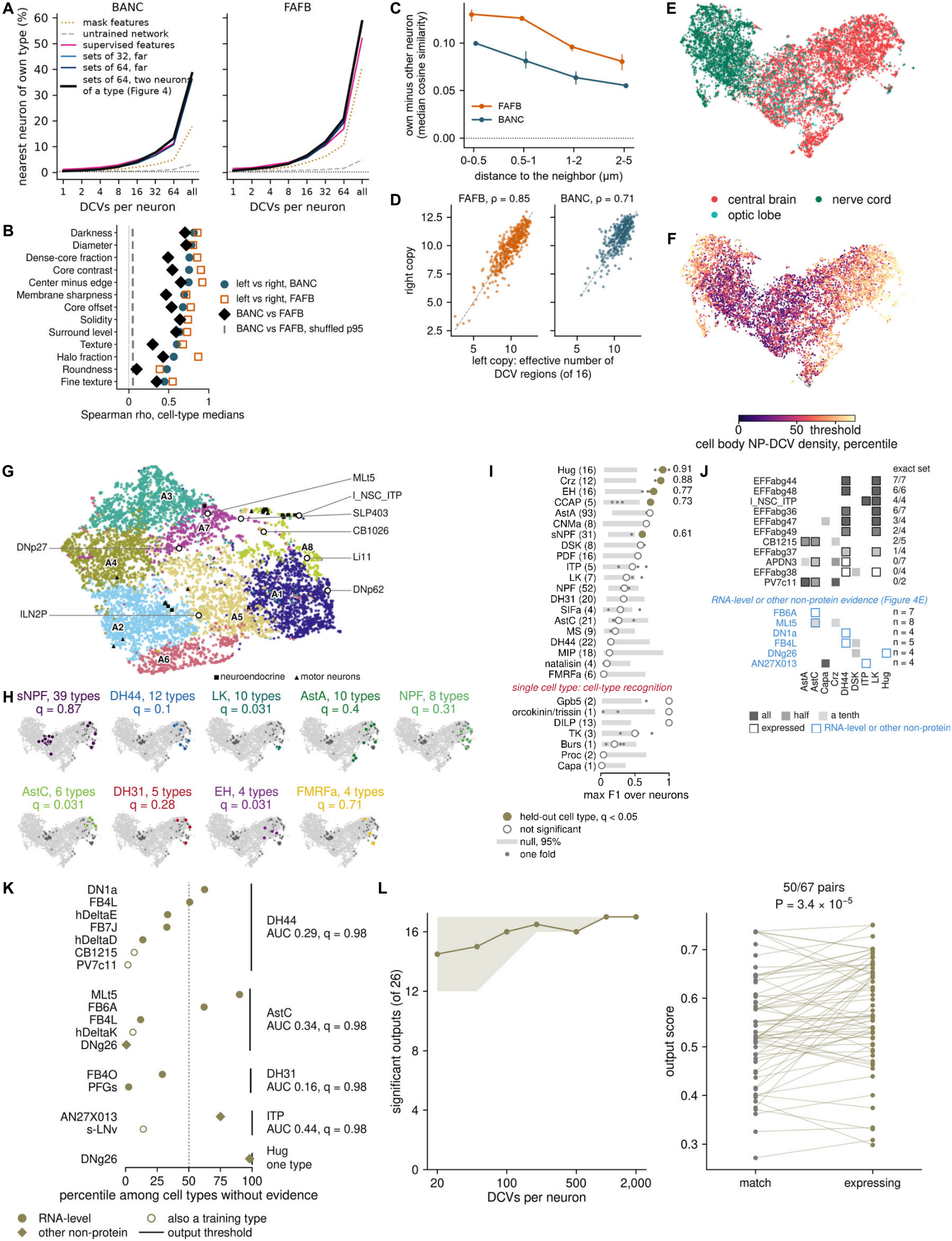
The contrastive DCV network, the cell-type map and the supervised network. Related to Figure 4. (A) As Figure 4B, for BANC and FAFB, comparing representations of a neuron’s NP-DCVs. Black, the network of Figure 4. Blue, contrastive networks trained on sets of 32 or 64 NP-DCVs from two compartments of the same neuron (far). Magenta, features of the supervised network of Figure 4E. Dotted line, mask features. Dashed line, the untrained network. (B) Spearman correlation of cell-type medians of the 13 mask features between hemispheres (BANC 1,420, FAFB 1,814 cell types) and connectomes (1,105). Gray ticks, shuffle 95th percentile. (C) Cosine similarity (contrastive-network output) of a DCV to a neighbor in its own neuron minus that to a neighbor in another neuron, by physical distance. (D) How varied a neuron’s NP-DCVs are in appearance, as the effective number of groups of similar-looking DCVs (regions of the network’s DCV space) that they fall into. Dots, cell types not used in training (median over neurons), left vs. right side. (E, F) UMAP from Figure 4C colored by main region (E) and by median cell body NP-DCV density (F, gray if no cell body was scored). (G) As Figure 4C, but for FAFB, from a network trained on FAFB alone (8,568 cell types). (H) The map of Figure 4C once per neuropeptide expressed by at least 4 cell types. Color, cell types with protein-level evidence for it. Dark gray, other cell types with neuropeptide evidence. q, Benjamini–Hochberg q for clustering of these cell types. (I) As Figure 4E, for a network trained on FAFB alone (306 neurons, 60 cell types, with 5 of 20 outputs passing). (J–L) The network of Figure 4E. (J) Fraction of a cell type’s neurons that score above threshold on each neuropeptide output (shading), for outputs that were significant on held-out cell types and for cell types that express 2 or more of those neuropeptides. Black outline, a neuropeptide that the cell type expresses. (K) Cell types with RNA-level (circle) or other non-protein (diamond) evidence, which was not used in training (17 pairs, 15 cell types). Open, cell types also in the training set. Printed, AUC and q. (L) Left, significant outputs with each neuron capped at n NP-DCVs. Right, cell types expressing a neuropeptide against the nearest cell type that does not, in the contrastive embedding (50 of 67 pairs, sign test, P = 3.4 × 10⁻⁵). BANC unless otherwise stated.

**Figure S13.**
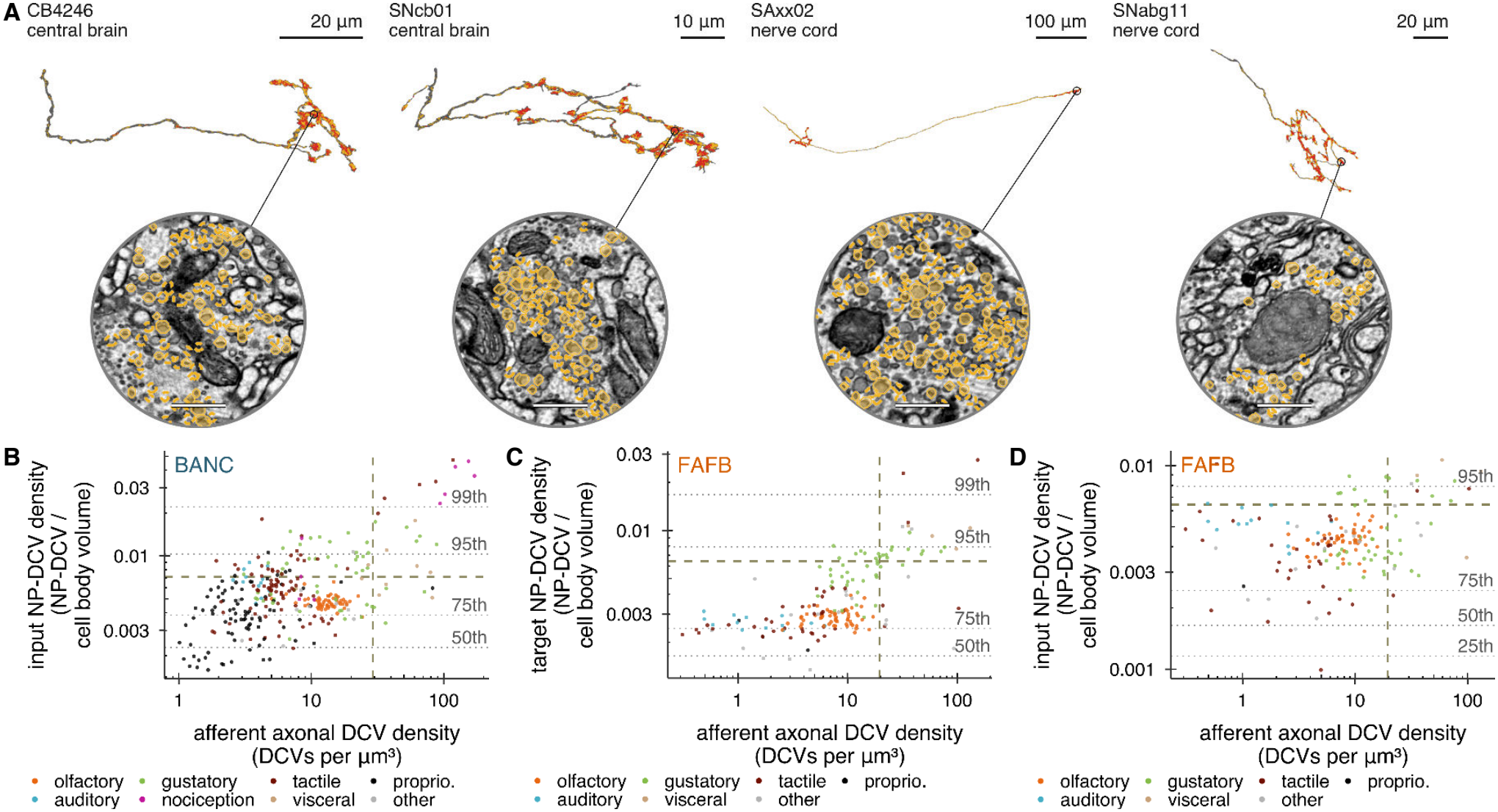
DCV-rich afferent neurons and their synaptic partners. Related to Figure 5. (A) Four DCV-rich afferent types (gray), their NP-DCVs (amber) and presynaptic sites (red, not to scale). Insets, EM at one axonal bouton of each neuron, with detected NP-DCVs overlaid in amber and those on adjacent sections dashed. Scale bars, 500 nm. (B–D) As Figure 5B, for (B) presynaptic inputs, (C) FAFB targets and (D) FAFB inputs. BANC data unless stated.

**Figure S14.**
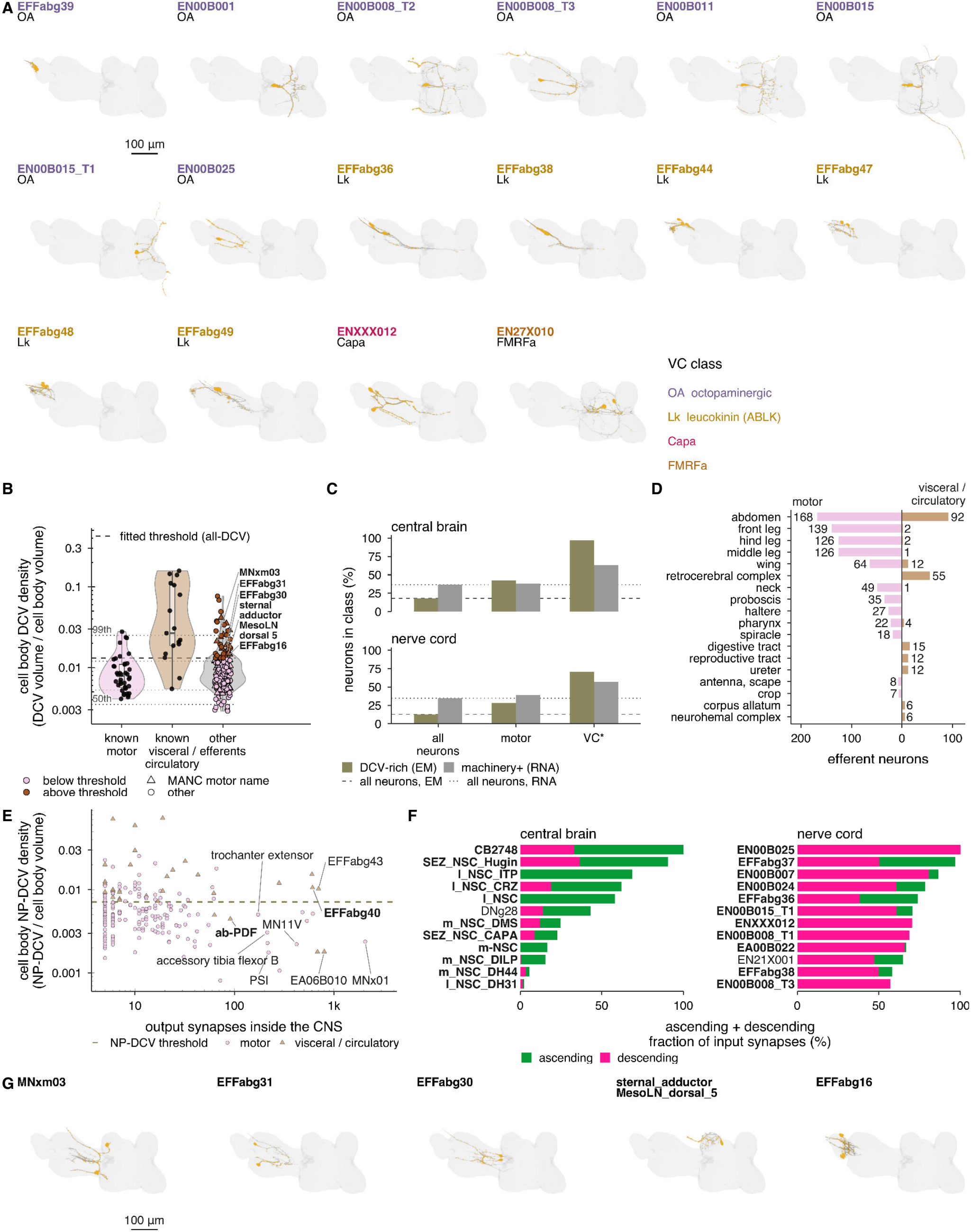
DCV-rich efferent neurons and the separation of motor from neuroendocrine neurons. Related to Figure 5. (A) Nerve cord neuroendocrine cell types (labeled visceral/circulatory, VC), 16 in the right hemicord, grouped by neuroendocrine class from light microscopy into octopaminergic ^81^, leucokinin (ABLK) ^22,80^, CAPA ^124^ and FMRFa. Neurons gray, whole-cell NP-DCVs amber. (B) Median cell body DCV density per BANC efferent cell type, for 40 motor and 17 neuroendocrine types identified by light microscopy (AUC 0.88). Dashed line, threshold fit on these types (Youden’s J, 0.01314). Right, 205 efferent types without light-microscopy evidence. Triangles, MANC motor neuron (MN*) names. Fill (right group), side of the threshold. Dotted lines, BANC percentiles. 19% (15 of 81) MN* and 15% (6 of 40) known motor types were above threshold. (C) Fraction of DCV-rich neurons (EM) and of neurons expressing two or more of *amon*, *Pal2* and *7B2* (RNA). Neuroendocrine, cells annotated as neurosecretory in BANC (EM) and *dimm*+ cells (RNA). Dashed lines, all neurons (EM). Dotted lines, all neurons (RNA). (D) BANC efferent neurons per body part innervated (top 18 shown). Motor, left. Neuroendocrine, right. (E) Cell body NP-DCV density against the number of output synapses a neuron makes inside the CNS (efferent axons leave the dataset), for motor and VC neurons separately. Dashed line, the DCV-rich threshold. Bold, DCV-rich cell types. (F) Proportion of each neuroendocrine cell type’s input synapses from ascending and descending neurons. Green, ascending. Pink, descending. Top 12 per ganglion, each above 2%. Bold, DCV-rich cell types. (G) All neurons, from both sides, of the 5 of the 15 MN-named types above the threshold in (B) that BANC still annotates as motor neurons. Gray, neurons. Amber, whole-cell NP-DCVs.

**Figure S15.**
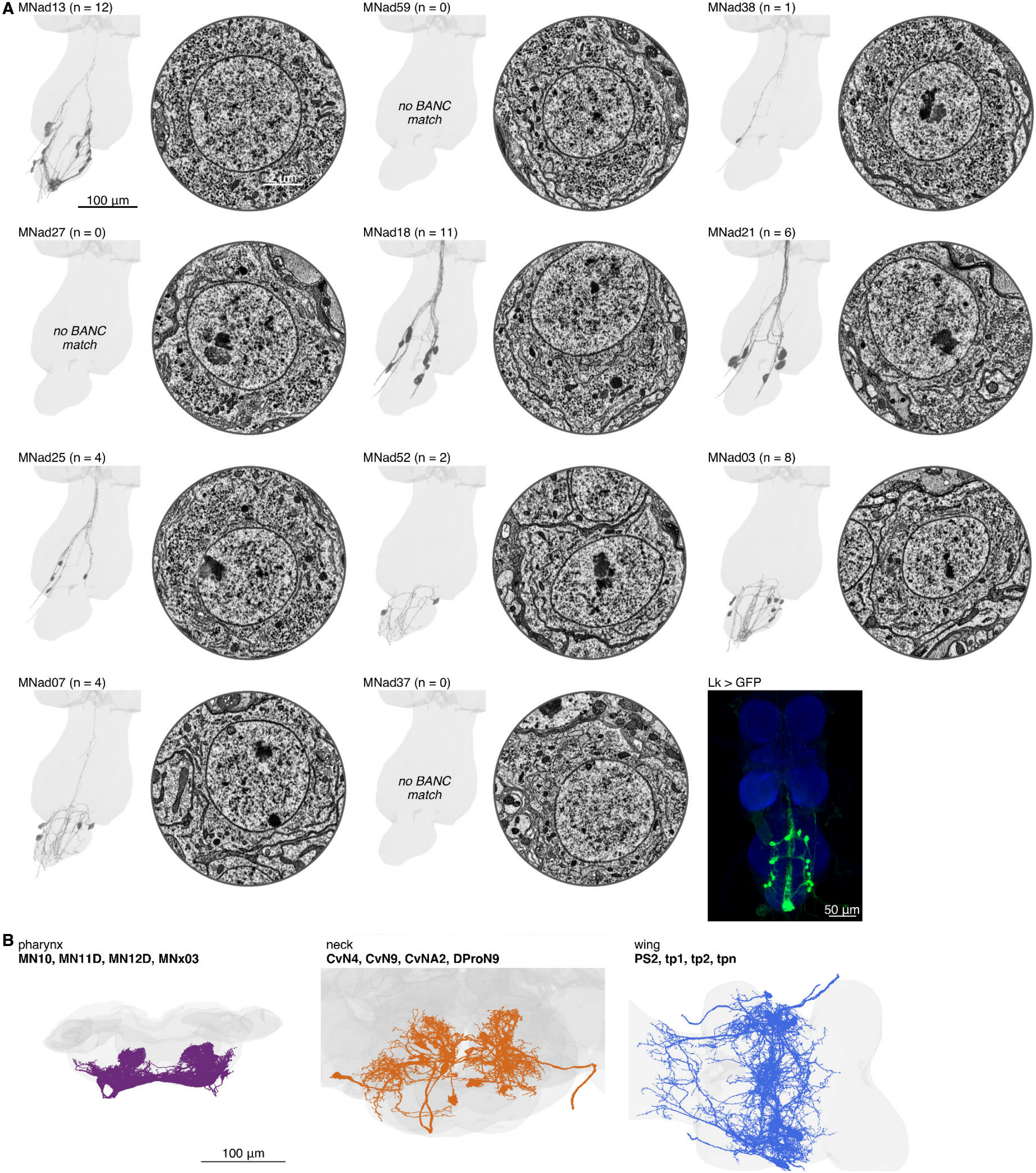
Putative abdominal leucokinin (ABLK) neuroendocrine neurons matched to light microscopy, and DCV-rich motor neuron types. Related to Figure 5. (A) The 11 MANC MNad cell types matched to *Lk* > GFP light microscopy. Each example shows a rendering of the BANC (female CNS) neurons matched to the MNad type by their MANC, male CNS or BANC cell type (n, neurons; matches by NBLAST alone left out; types with no BANC neuron marked), and a MANC EM field through one cell body. *Lk* > GFP abdominal neuromeres, with GFP (green) and neuropil (blue). (B) Rendering of BANC DCV-rich motor neuron cell types of the pharynx (left), neck (middle) and wing (right), the body parts labeled by the Proc-T2A-LexA driver.

**Figure S16.**
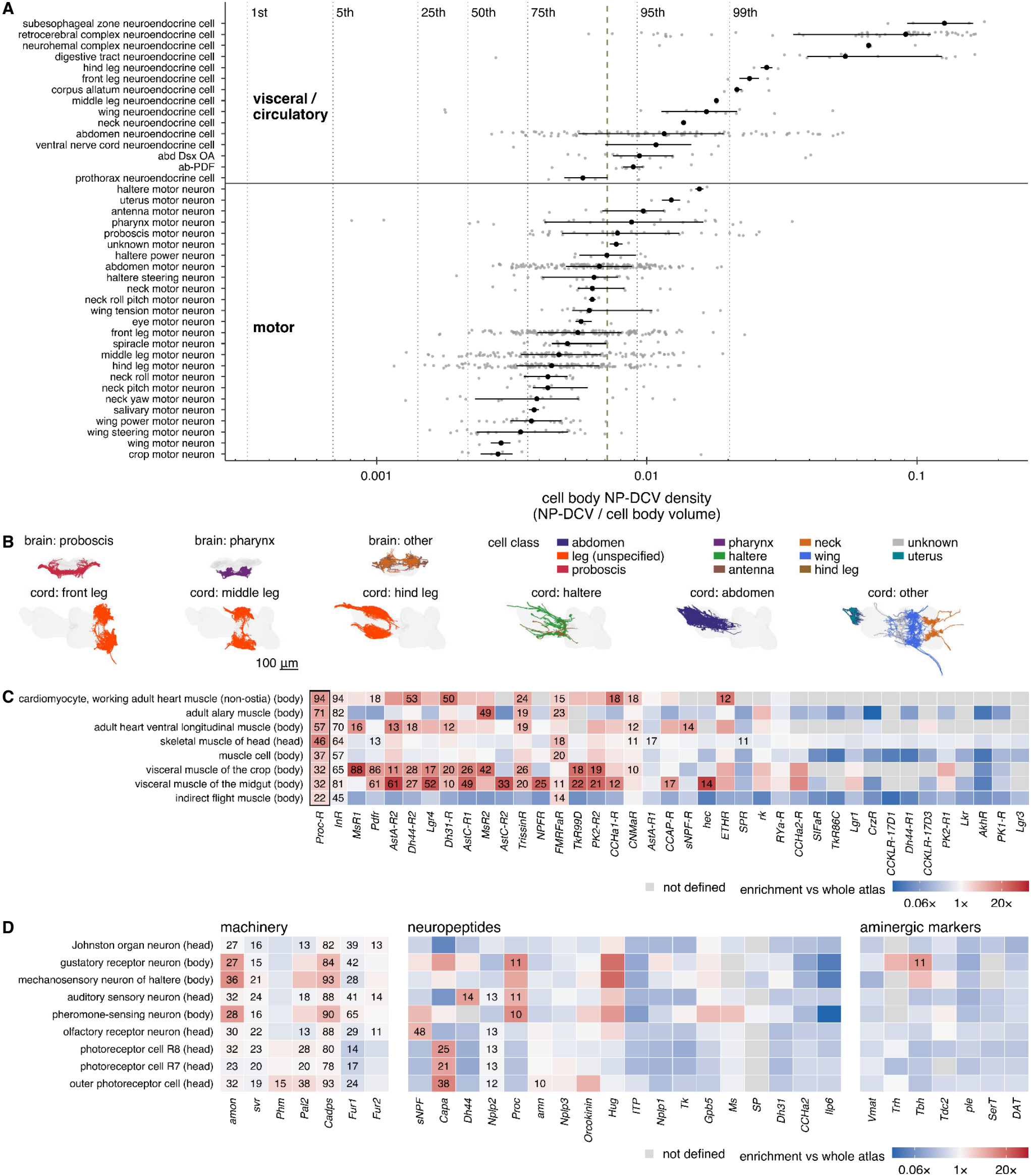
Efferent DCV density, DCV-rich motor neurons, and neuropeptide signaling genes in muscle and sensory cells. Related to Figure 5. (A) Cell body NP-DCV density of the 1,015 scored BANC efferent neurons by cell sub-class. Of all efferent neurons, 41% belong to DCV-rich cell types. Gray, neurons. Black, median and IQR. Dotted lines, BANC percentiles. Dashed line, DCV-rich threshold. Above the solid line, neuroendocrine (labeled visceral/circulatory) sub-classes. Below, motor. (B) Renderings of the 229 neurons of the 67 DCV-rich BANC motor cell types, one panel per brain or nerve cord body part, rarer parts grouped as other. Color, cell class. (C) Neuropeptide receptor detection in eight Aging Fly Cell Atlas muscle populations ^131^. Color, enrichment over the whole atlas (gray, not defined). Number, percentage of cells in which the gene was detected; labeled only when values were at least 10%. Outlined column, Proc-R. (D) As (C), for neuropeptidergic machinery, neuropeptides and aminergic markers in sensory populations.

**Figure S17.**
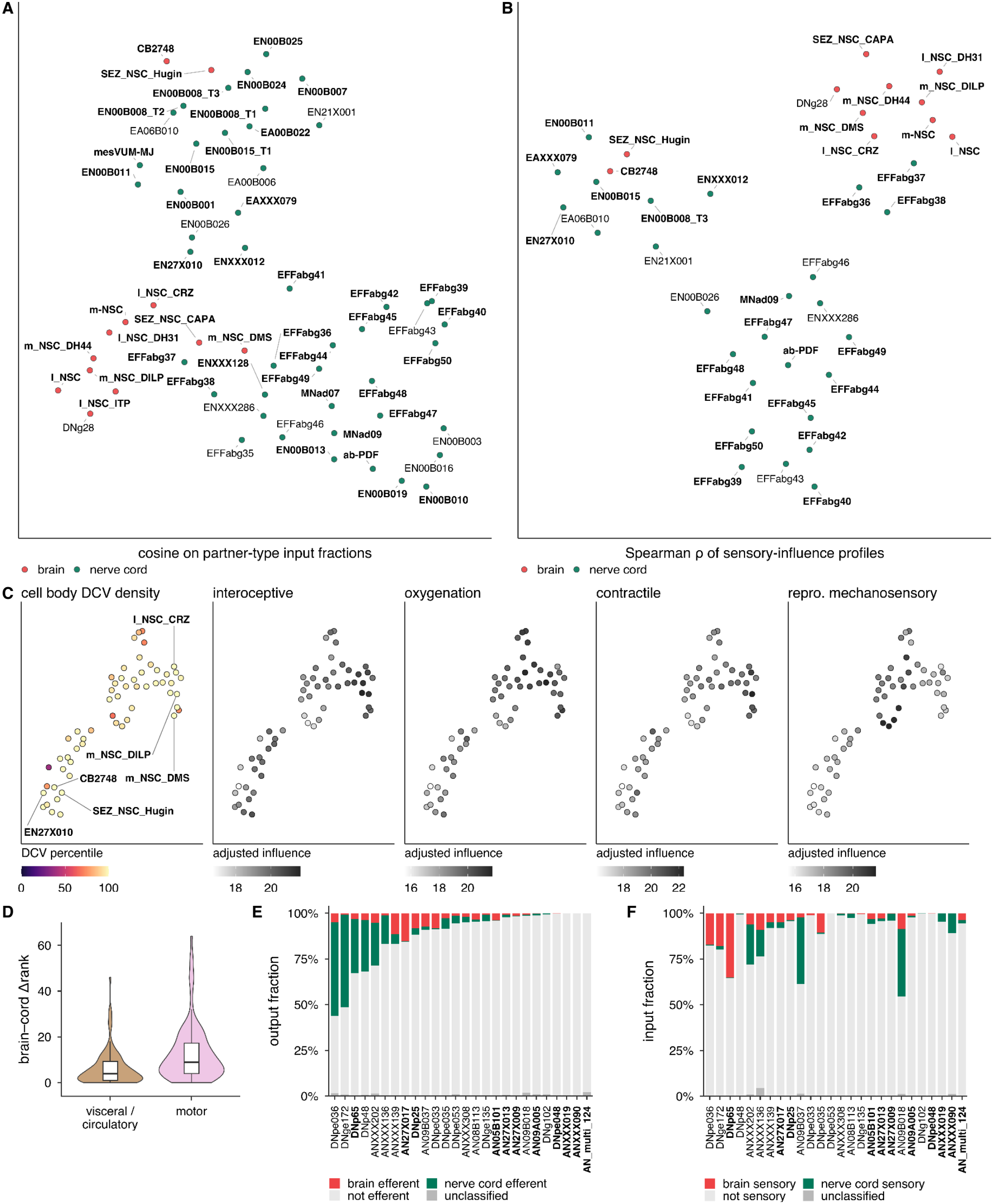
Shared drive of neuroendocrine neurons and brain-cord agreement. Related to Figure 5. (A, B) UMAPs of neuroendocrine cell types by (A) similarity of synaptic input (cosine similarity of fractional input from partner cell types, 57 neuroendocrine cell types, neuroendocrine inputs removed) and (B) correlation between silenced sensory-influence profiles (38 neuroendocrine cell types with two or more neurons). Color, brain or nerve cord. Bold, DCV-rich cell types. (C) UMAP of neuroendocrine cell types (57 with a scored cell body) by cosine similarity of silenced sensory-influence profiles. Color, cell body DCV percentile or the four most influential sensory channels (left to right). (D) Violin plots of the difference in sensory influence rank between the brain and nerve cord for 108 sensory sub-classes, neuroendocrine (labeled visceral/circulatory) vs. motor cell types (medians 4 and 9, Wilcoxon signed-rank P = 2.8 × 10⁻¹⁰). (E, F) The 26 ascending and descending cell types of the BANC visceral-control super-cluster, as the percentage of synaptic output onto efferent (E) and input from sensory (F) neurons. Red, brain. Green, nerve cord. Light gray, not efferent (E) or not sensory (F). Dark gray, unclassified. Bold, DCV-rich cell types.

**Figure S18.**
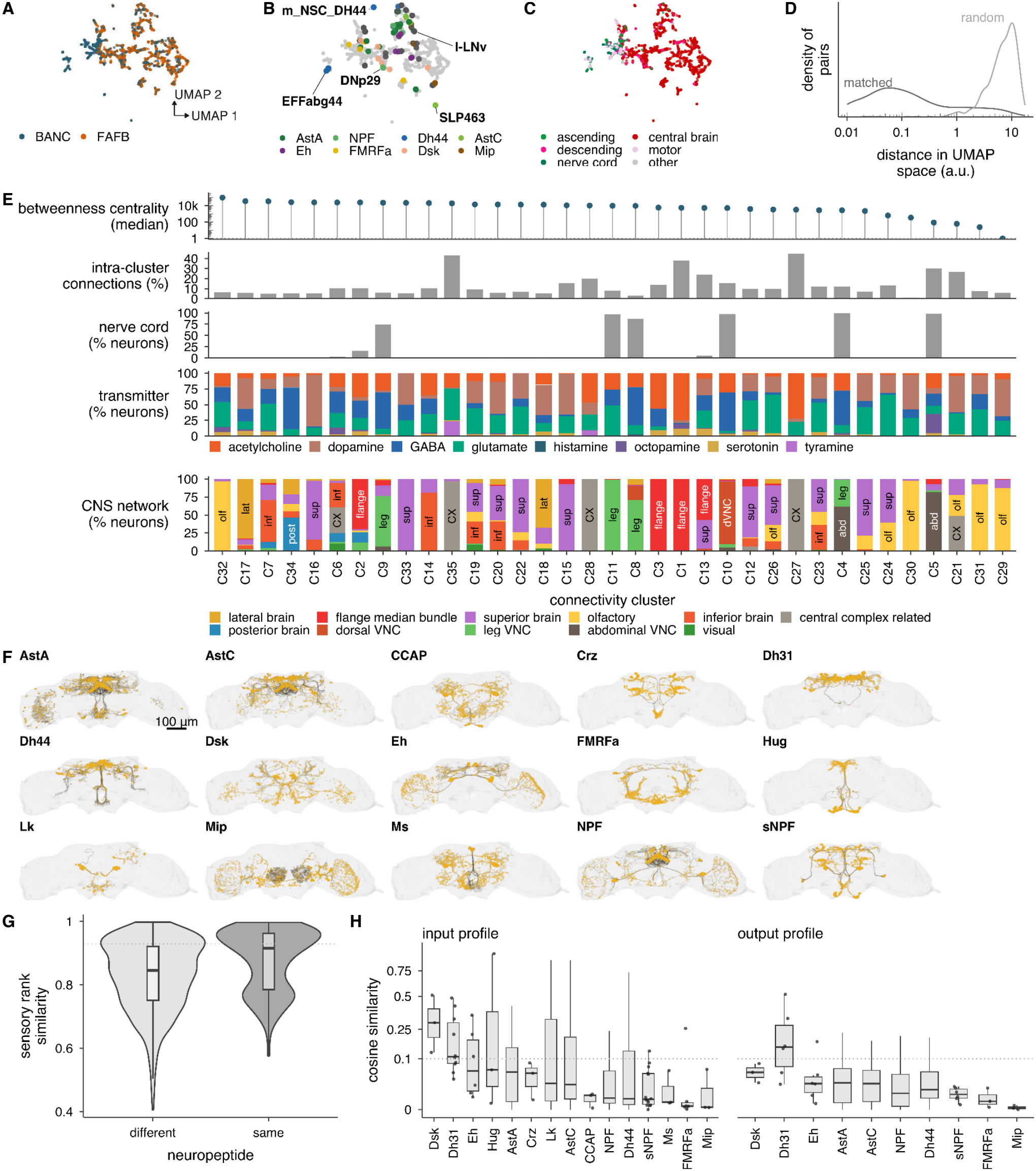
Properties of the shared connectivity groups (SCGs) and connectivity between cell types that share a neuropeptide. Related to Figure 6. (A) The embedding of Figure 6C, colored by connectome. (B) Same embedding, showing 112 FAFB and BANC copies of cell types with protein-level neuropeptide evidence, colored by neuropeptide (dark gray, other neuropeptides), others pale gray. (C) Same embedding, colored by class. (D) Embedded distance between FAFB and BANC copies of the 806 cell types in both (median 0.1) and between randomly paired types (7.2). Permutation P ≤ 0.005 (200 permutations). (E) Features of DCV-rich neurons for each SCG (columns) in the BANC. From top to bottom: median betweenness centrality (how often a neuron is on the shortest paths between other neurons), percentage of connections within the SCG, percentage of neurons in the nerve cord, and percentage of neurons by predicted transmitter and by CNS network (as annotated in BANC). (F) The BANC cell types expressing each of 15 neuropeptides made by three or more cell types overall (the 66 cell types of Figure 6B). Neurons rendered in gray and whole-cell NP-DCVs in amber. Scale bar, 100 µm. (G) Violin plot of pair-wise Spearman correlations of adjusted sensory influence (108 sub-classes) between 61 cell types expressing the same or different neuropeptides. 41% of same- vs. 22% of different-neuropeptide pairs (Fisher P = 7.4 × 10⁻¹⁰) were above the upper quartile of all pairs (dotted line). (H) As Figure 6B, broken out by neuropeptide expression with three or more cell-type pairs in that input or output profile.

**Figure S19.**
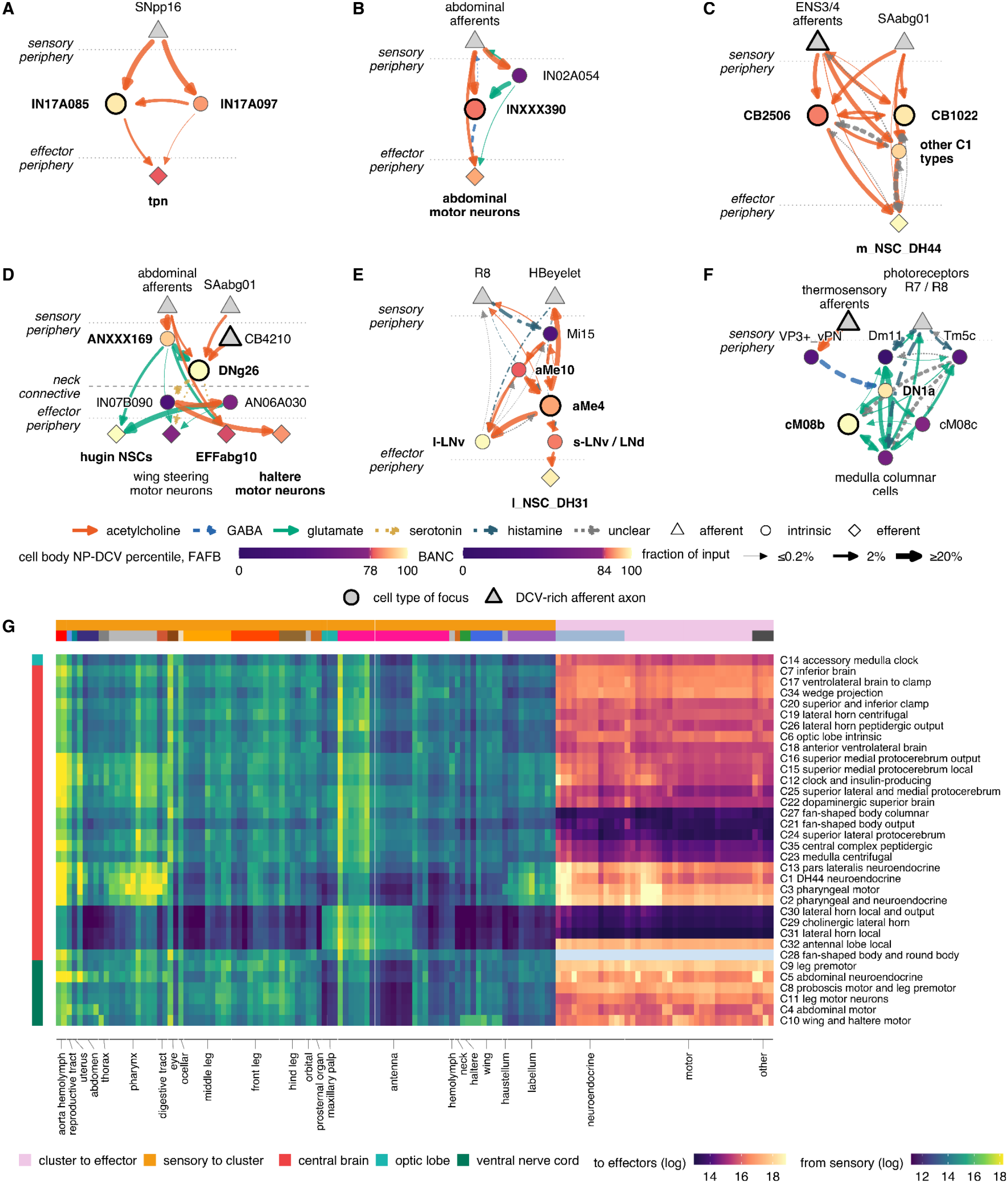
Additional DCV-rich circuit motifs and the SCG influence matrix. Related to Figure 6. Circuits drawn as in Figure 6E**–G** (black-outlined triangle, afferent type with a DCV-rich axon; one color bar per connectome), for the nerve cord (A, B in BANC), central brain (C, D in BANC) and optic lobe (E, F in FAFB). (A) IN17A085, with 16–30% of input from the wing proprioceptor SNpp16 and 9–15% of output to the tpn wing motor neuron. (B) INXXX390, carrying abdominal touch and taste input. (C) CB2506 and CB1022, receiving enteric (ENS3, ENS4) and abdominal (SAabg01) afferents and converging with four other types onto DH44 neuroendocrine neurons. (D) DNg26, driving wing steering motor neurons (PS1, tp2) directly and Hugin neuroendocrine neurons indirectly. (E) aMe4, supplying 17–21% of l-LNv input. (F) cM08b receives antennal cold-sensing input through the clock neuron DN1a. (G) Normalized adjusted influence (indirect drive, Methods) from sensory groups onto the SCGs and from the SCGs onto effector groups in the BANC. The two blocks have separate color scales. Pale blue, not measured. C33 is not shown (too few BANC neurons). Clustered within strip groups.

**Figure S20.**
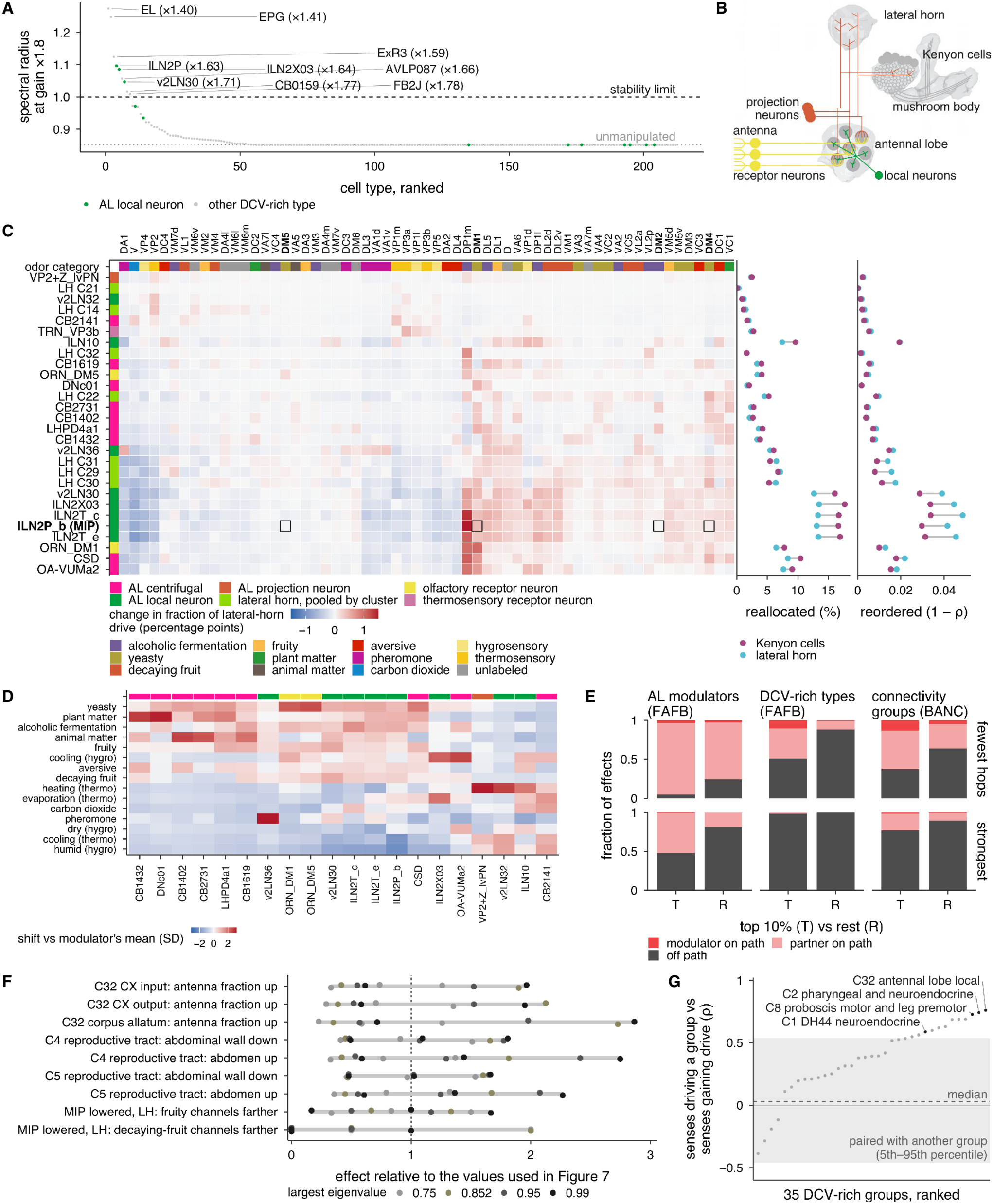
Model stability, parameterization, and sensitivity and modeled neuromodulation of the olfactory subnetwork. Related to Figure 7. (A) Tuning model gain. Cell type ranked plot of the largest eigenvalue of the network (spectral radius) when the gain of a cell type’s partners is raised 1.8-fold, for the 212 measured FAFB DCV-rich types. The other 1,614 with partners are guaranteed stable by a bound computed on their sub-networks. Dashed line, the stability limit of 1, above which activity in the model does not settle to a steady state. Labels, cell types above the limit and the gain at which they cross it. None reaches it at 1.34-fold, the gain used in Figure 7. (B, C) FAFB olfactory subnetwork. (B) The olfactory system, with receptor neurons, antennal lobe (AL) and projection neurons to the lateral horn (LH) and the Kenyon cells (KC) of the mushroom body. (C) Left, change in each glomerulus’s (columns) relative drive of LH neurons (percentage points, red gained, blue lost) when the gain is raised for the partners of each of 21 AL cell types tested as modulators and 7 groups of lateral horn DCV-rich modulators (rows, by SCGs in Figure 6, labeled LH plus the SCG). Rows and columns ordered by Ward’s clustering. Top bar, odor category. Side bar, cell class. Middle, percentage of drive reallocated among the 61 olfactory channels. Right, change in the order of channels by drive (“reordered”, 1 minus the Spearman correlation of a neuron’s channel ranks before and after the gain is raised). Middle and right, mean over the KCs (purple) or LH output neurons (sky blue) at which drive is measured. More drive was reallocated at KC than at LH (19 of 21 modulators), and channel order changed more at LH than at KC (21 of 21). A KC’s drive is concentrated in fewer channels than an LH output neuron’s, with a median effective number of 15 vs. 25. (D) Latency change of each odor category at the LH under the time-constant change, z-scored within modulator, for 20 AL modulators (those of C except TRN_VP3b). Top bar, cell class as in (C). A time constant lengthened threefold on a modulator’s partners, with its effect measured as each neuron’s latency to half its steady state. (E) Fraction of modeled effects in which the modulator (red), one of its partners with raised gain (pink) or neither (gray) is on the path from the sensory channel to the neuron at which drive is measured. Upper row, any path with the fewest synaptic steps. Lower row, the single strongest path. T, the top 10% of effects in each experiment. R, the rest. Experiments, AL modulators (61 channels), FAFB DCV-rich types as in (A), and BANC (35 SCGs). (F) Seven SCG effects (C32, C4 and C5) and two MIP effects at the 11 other combinations of largest eigenvalue (0.75–0.99, shades) and gain step (1.16–1.55), relative to the values used in Figure 7. Combinations past the stability limit are not solved, so C32 effects have fewer points. (G) For each SCG (dots, ranked), Spearman ρ over 24 sensory body parts between two quantities: the fraction of the SCG’s sensory input that comes from each body part, and the mean change in that body part’s fraction of drive over 46 targets when the gain of the SCG’s partners is raised. Each is taken relative to its mean over SCGs (median ρ = 0.39, with 31 of 35 positive). Gray band and dashed line, 5th–95th percentile and median of the same correlation between one SCG’s inputs and another SCG’s changes (median 0.03). In (A) and (E–G), efferent neurons are excluded as modulators (Methods).

**Table S1. DCV counts and densities for every annotated BANC segment (neurons, glia and other segments)** One row for each of the 188,507 annotated BANC v888 segments (neurons, glia and other segments). Identity and annotation columns are root_id, nucleus_id, cell_type, fafb_cell_type, super_class, cell_class, flow, side, region, hemilineage, neurotransmitter_predicted, known_peptides and dcv_rich (the cell type’s DCV-rich status; empty for segments with no cell type, or labeled with a cut nerve (such as ventral_cervical_nerve_cut) rather than a cell type). Whole-cell DCV columns are dcv_count and dcv_density (DCV volume divided by cell_volume). Cell body DCV columns are soma_dcv_count and soma_dcv_density (DCV volume divided by soma_volume), empty for neurons with no cell body score, including afferents. Size columns are soma_volume and cell_volume (µm³) and cable_length_um. Cell body NP-DCV columns are soma_np_share (the fraction of the neuron’s sampled DCVs that the triage network classifies as neuropeptidergic, cross-validated for cell types used in training), soma_np_share_source (“soma” when at least 10 cell body DCVs were sampled, otherwise “whole” for the whole neuron) and soma_np_dcv_density (soma_dcv_density × soma_np_share, the density on which the DCV-rich threshold is set). 143 nuclei are matched to two segments in BANC; cell body values are given for one.

**Table S2. DCV counts and densities for every FAFB neuron As Table S1, for the 137,992 FAFB v783 neurons, without fafb_cell_type.**

**Table S3. Census of cell types** One row per cell type, matched on FAFB cell-type names across connectomes, with super class, region, known neuropeptides with citation, evidence and confidence, and for each connectome the neuron count, median cell body NP-DCV density (on which DCV-rich status is assigned) and median cell body density of all DCVs, percentile and DCV-rich status. It leaves out the 44 DCV-rich BANC cell types with only a provisional FAFB name, so 1,814 rows are DCV-rich in BANC. For the maintained annotation, see ^76^.

**Table S4. Neuropeptide genes, mature peptides and receptors** One row per neuropeptide–receptor pair (a gene with no known receptor has one row) across the 52 neuropeptide genes. Gene and peptide columns are gene, name, other_names, annotation_id, cytology, scaffold, mature_peptide_sequence, molecular_mass_da, receptor_annotation_ids, vertebrate_ortholog, ortholog_abbreviation, family, expressed_in_brain, coexpressed_with_other_peptide and in_transcriptomic_panel. Receptor columns are receptor, receptor_status (established, contested or no known receptor), and its confidence, evidence and citation.

**Table S5. Membership of the shared connectivity groups (SCGs)** One row per dataset and cell type, with SCG and its name, neuron count, median cell body DCV and NP-DCV densities, predicted transmitter, flow, cross-connectome match and known neuropeptides.

**Methods S1. Guide to identifying dense core vesicles (DCVs) in electron micrographs (EM) used to annotate ground truth in FAFB and BANC**

The guide includes examples of DCVs across sections, DCV annotations and non-DCV structures. DCVs were annotated based on size, shape, completeness and darkness in relationship to the cytoplasm. Vesicle caps were not annotated.

**Data S1. Morphology and DCVs of every DCV-rich cell type in BANC**

One tile for each of the 1,834 DCV-rich cell types (connectivity subtypes combined, afferents classified on their axons), ordered as intrinsic, then efferent, then afferent neurons, each by descending DCV density (cell body median, or axonal median for cell types classified on the axonal threshold). The subtitle gives super class, percentile of the type’s DCV density (cell body, among cell-type medians, or axon, among neurons with an axonal measure), the type’s median DCV count in that compartment, and known neuropeptides. The main view shows the member neuron with the most whole-cell DCV detections (gray mesh) and its DCVs (amber), over pale neuropil. Dot opacity is set separately for each view by dot density, so it cannot be compared across tiles. The inset shows all neurons of the type in both hemispheres, in a standard brain or nerve cord view, colored by depth (brighter is nearer). At right are 9 DCVs of the drawn neuron, chosen at random, from its primary neurite and linker, or otherwise elsewhere in the neuron (4 nm EM, 256 nm field). Pixels within the mask dilated by 24 nm left as EM, the rest Gaussian blurred with sigma 12 nm. White bar, 100 nm.

## STAR Methods

### Key resources table

| **REAGENT or RESOURCE** | **SOURCE** | **IDENTIFIER** |
|---|---|---|
| **Antibodies** |  |  |
| Chicken anti-GFP | Rockland | 600-901-215 |
| Chicken anti-RFP | Rockland | 600-901-379 |
| Mouse anti-Bruchpilot (nc82) | <sup>171</sup> | RRID: AB_2314866 |
| Rabbit anti-proctolin | Gift from I. Orchard and A. Lange | N/A |
| Goat anti-chicken Alexa Fluor 488 | Thermo Fisher Scientific | A-11039 |
| Goat anti-rabbit Alexa Fluor 488+ | Thermo Fisher Scientific | A32731 |
| Goat anti-chicken Cy3 | Gift from Jung Hwan Kim | N/A |
| Goat anti-mouse Alexa Fluor 647+ | Thermo Fisher Scientific | A32728TR |
| **Deposited data** |  |  |
| FAFB connectome, materialization v783 | <sup>61,62</sup> | FlyWire Codex |
| FAFB electron microscopy image data, v14 (4 × 4 × 40 nm) | <sup>71</sup> | Google Cloud Storage, gs://neuroglancer-fafb-data/fafb_v14/fafb_v14_orig (layer list: https://fafb-ffn1.storage.googleapis.com/data.html); CATMAID-FAFB, https://catmaid-fafb.virtualflybrain.org |
| BANC connectome, v888 | <sup>63</sup> | FlyWire Codex; Harvard Dataverse, https://doi.org/10.7910/DVN/7WTH1N |
| BANC electron microscopy image data | <sup>63</sup> | BossDB, https://doi.org/10.60533/boss-2025-941r |
| DCV ground truth annotations (drosophila_dense_core_vesicles 1.0.0) | This paper | https://github.com/htem/drosophila_dense_core_vesicles (dcv_gt), Zenodo, https://doi.org/10.5281/zenodo.24696517 (all versions); https://doi.org/10.5281/zenodo.24696518 (v1.0.0), Harvard Dataverse, https://doi.org/10.7910/DVN/AJTJKJ |
| Per-neuron DCV scores, metrics and coordinates | This paper | FlyWire Codex; Harvard Dataverse, https://doi.org/10.7910/DVN/AJTJKJ |
| DCV detections in BANC and FAFB, Neuroglancer layers | This paper | precomputed://gs://fly_dense_core_vesicles/banc_dcv_detect_v1; precomputed://gs://fly_dense_core_vesicles/fafb_dcv_detect_v1 |
| Neuropeptide literature annotation (drosophila_neuropeptides 1.2.1) | This paper | https://github.com/flyconnectome/drosophila_neuropeptides, Zenodo, https://doi.org/10.5281/zenodo.20818143 (all versions); https://doi.org/10.5281/zenodo.25422080 (v1.2.1) |
| MANC connectome, v1.2.1 | <sup>59,60</sup> | neuPrint, manc:v1.2.1 |
| Aging Fly Cell Atlas (head, body) | <sup>131</sup> | GEO: GSE218661 |
| Adult central brain atlas | <sup>100</sup> | GEO: GSE296540 |
| Pupal nerve cord atlas | <sup>87</sup> | GEO: GSE304221 |
| Pupal optic lobe atlas | <sup>103</sup> | GEO: GSE156455 |
| Optic lobe atlas | <sup>172</sup> | GEO: GSE142787 |
| Brain hemilineage atlas | <sup>173</sup> | GEO: GSE298900 |
| Antennal olfactory receptor neuron transcriptomes | <sup>174</sup> | GEO: GSE162121 |
| Projection neuron transcriptomes | <sup>175</sup> | GEO: GSE161228 |
| Mushroom body bulk transcriptomes | <sup>176</sup> | GEO: GSE139889 |
| Larval brain atlas | <sup>177</sup> | GEO: GSE134722 |
| Embryonic atlas | <sup>178</sup> | GEO: GSE202987 |
| Larval nervous system atlas | <sup>179</sup> | GEO: GSE135810 |
| *Monomorium pharaonis* brain atlas | <sup>180</sup> | Bioproject: PRJNA833256 |
| *Apis mellifera* brain atlas | <sup>181</sup> | GEO: GSE130785 |
| *Aedes aegypti* brain atlas | <sup>182</sup> | https://cells.ucsc.edu/?ds=mosquito |
| *Hylyphantes graminicola* brain atlas | <sup>183</sup> | GEO: GSE241696 |
| **Experimental models: organisms/strains** |  |  |
| *D. melanogaster* strains (3 genotypes) | Bloomington *Drosophila* Stock Center (BDSC) | BDSC: 64199, 84432, 32229 |
| *P{w[+mW.hs]=GawB}OK6* | BDSC | 64199 |
| *w[\*]; TI{2A-lexA::GAD}Proc[2A-lexA]/CyO* | BDSC | 84432 |
| *y[1] w[\*] P{y[+t7.7] w[+mC]=10XUAS-IVS-mCD8::RFP}attP18 P{y[+t7.7] w[+mC]=13XLexAop2-mCD8::GFP}su(Hw)attP8* | BDSC | 32229 |
| **Software and algorithms** |  |  |
| DCV detection model development (drosophila_dense_core_vesicles 1.0.0) | This paper | https://github.com/htem/drosophila_dense_core_vesicles (dcv_segmentation); https://doi.org/10.5281/zenodo.24696517 (all versions); https://doi.org/10.5281/zenodo.24696518 (v1.0.0) |
| Analysis code (drosophila_dense_core_vesicles 1.0.0) | This paper | https://github.com/htem/drosophila_dense_core_vesicles (dcv_analysis); https://doi.org/10.5281/zenodo.24696517 (all versions); https://doi.org/10.5281/zenodo.24696518 (v1.0.0) |
| dcvdetect 1.0.0 (run our models) | This paper | https://github.com/htem/dcvdetect; https://doi.org/10.5281/zenodo.24693670 (all versions); https://doi.org/10.5281/zenodo.24693671 (v1.0.0) |
| R 4.2.1; ggplot2; patchwork; Seurat 4.4.0 | <sup>184</sup> | https://www.r-project.org |
| natverse (nat 1.11.0) | <sup>185</sup> | https://natverse.org |
| fafbseg 0.15.18 | <sup>62</sup> | https://github.com/natverse/fafbseg; https://doi.org/10.5281/zenodo.2641697 |
| skeletor | <sup>186</sup> | https://github.com/navis-org/skeletor; https://doi.org/10.5281/zenodo.4704488 |
| bancr 0.3.6 | <sup>63</sup> | https://doi.org/10.5281/zenodo.20350647 |
| neuronbridger 2.3.0 | <sup>63</sup> | https://github.com/natverse/neuronbridger |
| nat.ggplot 1.1.6 | <sup>63</sup> | https://doi.org/10.5281/zenodo.20350565 |
| Python 3.12.2 | Python Software Foundation | https://www.python.org |
| Fiji | <sup>187</sup> | https://fiji.sc |
| webKnossos | <sup>188</sup> | https://webknossos.org |
| CATMAID | N/A | https://catmaid.org |
| CloudVolume 12.9.2 | N/A | https://github.com/seung-lab/cloud-volume |
| influencer 0.1.0 | N/A | https://github.com/natverse/influencer; https://doi.org/10.5281/zenodo.20350563 |
| BANC-Project v2.0.5 | <sup>63</sup> | https://doi.org/10.5281/zenodo.20350641 (all versions); https://doi.org/10.5281/zenodo.20350642 (v2.0.5) |
| bancpipeline v2.0.5 | <sup>63</sup> | https://doi.org/10.5281/zenodo.20350571 (all versions); https://doi.org/10.5281/zenodo.20350572 (v2.0.5) |
| ConnectomeInfluenceCalculator 2.0.0 | <sup>63</sup> | https://doi.org/10.5281/zenodo.15999929 |
| synister_banc v1.0.4 | <sup>63</sup> | https://doi.org/10.5281/zenodo.20350569 (all versions); https://doi.org/10.5281/zenodo.20350570 (v1.0.4) |
| mclust 6.0.1 | <sup>189</sup> | https://mclust-org.github.io/mclust/ |
| uwot 0.1.14 | <sup>190</sup> | https://CRAN.R-project.org/package=uwot |
| dynamicTreeCut 1.63-1 | <sup>191</sup> | https://CRAN.R-project.org/package=dynamicTreeCut |
| VesiclePy | <sup>52</sup> | https://github.com/PytorchConnectomics/VesiclePy |
| PyTorch 2.3.1 | N/A | https://pytorch.org |
| scikit-image 0.26.0 | N/A | https://scikit-image.org |
| MitoNet (empanada) | <sup>192</sup> | https://github.com/volume-em/empanada |
| robustbase 0.95-0 | <sup>193</sup> | https://CRAN.R-project.org/package=robustbase |
| umap-learn 0.5.12 | <sup>194</sup> | https://github.com/lmcinnes/umap |
| leidenalg | N/A | https://github.com/vtraag/leidenalg |

### Experimental model and study participant details

#### Fly strains

*Drosophila melanogaster* strains were maintained under LD12:12 at 25°C on Nutri-Fly Bloomington Formulation Pre-Mixed Fly Food (Genesee Scientific, Flystuff 66-112) containing 3 ml/L propionic acid and 10 ml/L Nipagin solution.

### Method details

#### Overview

We measured DCVs in two connectomes, FAFB (FlyWire v783), an adult female brain ^61,62,71^, and BANC (v888), an adult female brain and nerve cord ^63^. Cell body analyses exclude neurons whose cell bodies lie outside the volume (afferent neurons, by annotated flow, and FAFB ascending neurons). The full settings are in the code released with this paper (https://github.com/htem/drosophila_dense_core_vesicles, https://doi.org/10.5281/zenodo.24696517).

#### Influence

Except in the neuromodulation experiments (below), we computed influence as in the BANC connectome paper ^63^ with the influencer package (**Figures 5H**, **6D**, **7A, B, S17B–D, S18G and S19G**). Influence is the steady state of a linear dynamical model on the synaptic graph, in which each connection of at least 5 synapses is weighted by its fraction of the postsynaptic neuron’s input and the weight matrix is rescaled to a largest real eigenvalue of 0.99. Adjusted influence is log(influence) + 24, set to 0 where negative. Where seed groups differ in size, influence is first divided by the number of seed neurons. When a sensory group or efferent group was seeded, the outgoing connections of every other sensory or efferent neuron were set to zero for that run and its baseline.

#### Neuropeptide ground truth

Neuropeptide ground truth came from a literature survey (^76^, **Table S3**) that records, for each cell type, the neuropeptide, the evidence and the citation. We used protein-level evidence only but excluded Kenyon cells, which express sNPF ^82^ but are not DCV-rich at the cell body (**Figure 1F, L**). Neuropeptide identities for additional cell types were determined by manually comparing neuropeptide expression patterns ^81^ with candidate cell types (short-listed based on cell body location) in the connectomes. These assignments are not protein-level and did not set the threshold. *Nplp1* was not counted as a neuropeptide, because the signaling role of its products is uncertain. *amn* was counted on one protein-level report, an antibody against its predicted amidated peptide in the dorsal paired medial (DPM) neuron ^195^. Fast and aminergic transmitters came from the same kind of survey (**Figure S6A**). The threshold used the 72 BANC cell types with a cell body DCV score (**Figure 2A**). The NP class of the triage network (106 BANC cell types) requires protein-level evidence in any of a type’s neurons but no cell body DCV score, so it includes 35 olfactory receptor neuron types. The supervised classifier used the 63 DCV-rich cell types with at least 2 neurons in the supervised population.

#### DCV ground truth and detection

We annotated DCVs by hand to train and test the detectors (guidelines in **Methods S1**). A DCV is a vesicle at least 50 nm in diameter, bounded by an electron-dense elliptical membrane, whose lumen contains pixels darker than the surrounding cytoplasm. At least 90% of the DCV had to be present in the volume for it to be annotated. We labeled every DCV pixel in webKnossos ^188^ in six consecutive sections through each of 46 FAFB and 46 BANC cell bodies (**Figure S1A–C**), and in 10 to 100 consecutive sections of 8 FAFB and 4 BANC whole-cell cutouts. We annotated 23,187 vesicles in FAFB and 15,084 in BANC.

We segmented DCVs with a 2.5D U-Net ^196^ on 8 × 8 nm images (**Figure 1B**). FAFB was imaged at 4 × 4 × 40 nm ^71^, but the FlyWire realignment (FAFB14.1), on which its neuron segmentation and synapses are defined, was generated only at 8 × 8 nm ^61^. One model per connectome was trained from scratch on its cell body and whole-cell annotations together, with focal binary cross-entropy ^197^ plus Dice loss. We measured cell body precision and recall by five-fold cross-validation, in which each of the 46 FAFB and 46 BANC annotated cell bodies was scored by the one fold model not trained on it. Whole-cell precision and recall were measured on 1 BANC and 3 FAFB validation cutouts held out of training (232 and 1,166 DCVs). Whole-cell annotations had no separate test set. Probabilities were thresholded at 0.8, the value at which the median predicted DCV diameter equals the median ground-truth diameter. Instances were separated with a seeded watershed at 16 nm and linked across sections. Detections in 3D whose largest cross-section was below 50 nm in diameter were removed, as clear synaptic vesicles fall within that range ^198,199^. Glycogen granules, which are also electron-dense, lie mainly in glia ^200^, although clusters build up in the neuronal processes of aged flies ^201^. A ground-truth vesicle counted as detected when at least 25% of its voxels were predicted. Cell body precision was the number of detected ground-truth DCVs divided by the number of detections. Whole-cell precision was the number of detected ground-truth DCVs divided by that number plus the false positives, the detections that touched no ground-truth voxel.

Cell body DCVs are detections whose centroid falls inside the cell body mask, the neuron’s own segmentation around its cell body with the nucleus removed. Cell body DCV density is the fraction of cell body voxels occupied by DCVs. Of the 111,097 FAFB and 153,008 BANC cells whose cell bodies the detector was run on, we scored 109,523 FAFB and 122,669 BANC neurons. We excluded 107 FAFB and 41 BANC neurons whose cell bodies lie outside the volume, 20 FAFB and 26 BANC neurons whose cell body DCV density was zero or missing, 1,447 FAFB cells absent from the FlyWire neuron annotation table, 12,205 BANC glial and other non-neuronal nuclei, and 18,067 unannotated BANC nuclei lacking a predicted transmitter or any synapse.

We ran each connectome’s model on the other’s annotated cell bodies and scored it with the cross-validation rule above. The FAFB model detected 24% of BANC DCVs at 50% precision and the BANC model 5.6% of FAFB DCVs at 76% precision. We also ran the published vesicle segmenter VesiclePy ^52^ on the same cell bodies, with its released weights, fine-tuned or trained from scratch per fold, and split its output into objects with our instancing step. Here a DCV counted as found when one predicted object overlapped it at a 3D intersection over union of at least 0.5. Our models found 79% of FAFB and 68% of BANC DCVs, fine-tuned VesiclePy 78% and 60%, VesiclePy trained from scratch 75% and 60%, and VesiclePy with released weights 31% and 3.8%. Our models were also trained on whole-cell annotations that VesiclePy did not use. From cross-validation on expert annotations, the BANC model detected cell body DCVs with 72% precision and 84% recall, and the FAFB model with 83% precision and 88% recall. Outside the cell body, on whole-cell validation cutouts, BANC achieved a precision of 74% and recall of 81% and the FAFB model, 84% and 75%.

#### Detection maps, replication and human review

We binned every detection in space, in 2–2.8 µm bins (**Figure 1C–E**). To test replication, we compared each cell type’s median cell body NP-DCV density between hemispheres (**Figure 1J**, linear fit on log2 values) and between connectomes over types matched by FAFB cell type name (**Figure 1K**, with Spearman’s ρ and R² of a linear fit on log2 values). We compared each FAFB cell type’s median cell body NP-DCV density with its median whole-cell DCV count per presynaptic site, over types with at least 3 neurons with 20 or more presynaptic sites (**Figure 1L**, statistics as in **Figure 1K**). We excluded efferent neurons. Per BANC neuropil with at least 50,000 presynaptic sites, we compared whole-cell detections per presynaptic site with the cell body NP-DCV density of each site’s parent neuron, averaged over sites. Detections were assigned to neuropils by majority vote of labeled presynaptic sites in 4 µm cubes (**Figure 1M**).

An expert reviewer scored cell bodies for visible DCVs in 999 FAFB cell bodies sampled in 5-percentile bins of cell body DCV density, and 914 BANC cell bodies of the same cell types and sides, none used in training (**Figure S1D**); rates and ROC curves use the 990 FAFB cell bodies with a cell body NP-DCV density. We computed receiver operating characteristics per neuron and per cell type (**Figure S1E**). Above the DCV-rich threshold, the reviewer judged 3 of 76 FAFB (3.9%) and 1 of 58 BANC cell bodies (1.7%) DCV-poor (two-sided Fisher’s exact test between connectomes, P = 0.63). Below the threshold, the reviewer saw DCVs in 13% of FAFB and 24% of BANC cell bodies. To test whether detections have dense cores, we took, for every cell body detection in both connectomes, the ratio of the mean intensity of its core (the eroded DCV mask) to that of the adjacent ring (**Figure S1G**).

#### The DCV-rich threshold

A cell type is DCV-rich if the median cell body NP-DCV density of its neurons exceeds its connectome’s threshold (**Figure 2A, B**). A neuron’s cell body NP-DCV density is its cell body DCV density multiplied by the fraction of its sampled DCVs that the triage network classified as neuropeptidergic. The fraction is taken over the neuron’s cell body DCVs when at least 10 were sampled, and over all its sampled DCVs otherwise. For cell types the network was trained on, the fraction comes from the cross-validation model that did not see them (Triage network). We set the threshold in BANC, where brain and nerve cord can be judged together, by comparing the type medians of the 72 cell types with protein-level evidence for a neuropeptide with those of all other cell types (area under the receiver operating characteristic (ROC) curve, AUC, 0.961, cross-validated sensitivity 0.91). Many thresholds gave nearly the same Youden’s J ^202^, so we took the most inclusive threshold whose J lies within one bootstrap standard error of the maximum (1,000 resamples of cell types) ^203^. This threshold was 0.00714, at which 17% of BANC cell types with a cell body score are DCV-rich (95% bootstrap interval, 12.1–23.8%); with afferent cell types classified on their axons (below), 1,834 of 11,189 BANC cell types (16%) are DCV-rich. FAFB’s threshold is the value that best reproduces BANC’s classification, maximizing Cohen’s kappa ^204^ over the 7,233 matched types, excluding Kenyon cell types and BANC neurons matched to several FAFB types. The threshold is 0.00644 (kappa 0.63), at which 22% of FAFB cell types are DCV-rich (1,748 of 8,003). Moving the threshold to either end of the bootstrap interval, or to BANC’s Youden maximum, left DCV-rich types preferring one another (1.2 to 1.4 times expectation) and changed no efferent identity assignment. Of the DCV-rich cell types, 1,703 BANC and 1,699 FAFB types have at least 20 usable primary-neurite and linker DCVs (**Figure 1H, Figure S2F**), and combining connectivity types into cell types gives 1,801 BANC types classified on the cell body, with 1,679 screened in the wiring graph after leaving out 114 efferent types and 8 types with no neuron in the graph (**Figure 7D**). Setting the threshold on all cell body DCVs instead kept 84% (BANC) and 92% (FAFB) of DCV-rich cell types by Jaccard overlap.

For sensory neurons, whose cell bodies mostly lie outside the volume, we used all whole-cell DCV detections in the axon per µm³ of axon volume, with no triage classification. We thresholded the cell-type medians in each connectome at Youden’s J between its own cell-body-DCV-rich types and the types whose median cell body NP-DCV density lay below half the cell body threshold (at least 2 neurons per type), giving 29.1 µm^−3^ in BANC and 19.5 µm^−3^ in FAFB (**Figure 5A**).

#### Per-DCV measurements

We measured every whole-cell detection on the section where its instance mask (16 nm per pixel) was largest (**Figure S2A, B**). The core is the mask eroded by one pixel, the shell is the rest of the mask, and the ring is the two-pixel dilation annulus, excluding other vesicles (**Figure S2B**). We used 19 measurements of each DCV’s size, shape and intensity, with intensities taken within the segmentation mask and shape measured on a sub-pixel outline traced by marching squares (scikit-image). In BANC, this outline is the contour at half the vesicle’s contrast in 4 nm EM. In FAFB, it is the contour at the detection threshold (0.8) of the 8 nm DCV probability map. The neuron a DCV came from explained at most 9.8% of the variance in any of 40 measurements (median 3.4%, ICC(1), BANC), and two measurements of the same DCV on adjacent sections correlated with Spearman ρ of at most 0.60.

To lay out DCVs by appearance, we rank-Gaussian transformed 19 measurements and took their first six principal components, which kept 93% of the variance in BANC and 93% in FAFB. These exclude grain size, which is censored at 32 nm, and measurements whose values on adjacent sections of the same DCV agreed poorly (Spearman ρ < 0.20 in either dataset). One measurement that ranked DCVs identically to another was also left out. The fit used a sample of at most 3 DCVs per neuron and compartment in BANC and 4 in FAFB. The map in **Figure 1H** and **Figure S2F** is a UMAP of these components (15 neighbors, minimum distance 0). The metric classes outlined and numbered on the map are k-means clusters of the six components (20 in BANC, fitted separately in FAFB). Diameter densities beside the map share one Silverman bandwidth ^205^ across datasets.

#### Triage network

To classify each DCV as neuropeptidergic (NP) or not, we trained a convolutional network in each connectome on DCVs labeled by their cell type’s class (**Figure 1H, I, Figure S2C, F, H**). NP cell types have protein-level neuropeptide evidence (Neuropeptide ground truth). Non-NP cell types are DCV-poor. Serotonergic (5-HT) and octopaminergic (OA) cell types are known from the literature (see Monoamines vs. NP-DCVs), with 5-HT types not DCV-rich. The classes use all cell body DCVs, not NP-DCVs, because NP-DCV density depends on the network’s classifications. Per cell type and side, we sampled up to 4 neurons with at least 8 whole-cell DCVs and up to 400 DCVs per neuron, removing clear-core vesicles and artifacts (4 nm mask features). This gave 106, 542, 24 and 31 NP, non-NP, 5-HT and OA cell types in BANC, and 74, 393, 25 and 16 in FAFB.

Each input is a 64 × 64 pixel EM crop at 4 nm per pixel (256 × 256 nm) centered on the DCV mask. For FAFB, crops from the 8 nm FlyWire realignment were upsampled to 4 nm per pixel. Within 24 nm of the mask, EM intensities were divided by a cytoplasm reference, the 95th percentile of the Gaussian-blurred (σ = 12 nm) EM outside that region, and shifted by −1. All other pixels were set to −1. We used a ResNet-18 with four softmax outputs, trained with cross-entropy loss with label smoothing (0.05) and AdamW (learning rate 3 × 10⁻⁴; weight decay 10⁻³). Training used dropout (0.5) and augmentations (flip, rotation, shift, intensity and Gaussian noise). Batches were sampled evenly across classes, then cell types and neurons. Held-out probabilities were obtained by five-fold cross-validation, with folds split by cell type. For final classification, we averaged predictions from three models trained on all labeled cell types.

A DCV is classified as NP if its NP probability, p(NP), reaches a threshold that keeps 80% of the out-of-fold DCVs of NP cell types (0.19 in BANC, 0.17 in FAFB), and otherwise takes the most probable other class. We measured one-vs-rest ROC AUC on out-of-fold probabilities, compared with a multinomial logistic regression on the 19 measurements (**Figure S2C**). To test the classifications (**Figure 1I, Figure S2D, G, H**), we computed each class’s log2 enrichment among held-out DCVs in compartments, DCV-poor and monoaminergic neurons, neurons with rejected cell bodies, dense-core DCVs, and DCVs within 1 µm of the neuron’s own presynaptic sites (efferent neurons excluded) or mitochondria, with 95% intervals from 1,000 resamples of neurons, and repeated it by decile of 1 − p(NP) and by metric class.

#### 4 nm mask features

For hand-defined features compared between hemispheres and connectomes (**Figure S12B**), we read a 384 nm crop around each primary-neurite or linker DCV in the networks’ population. We first removed clear-core vesicles, those whose mean intensity in the mask eroded by one pixel, over that in the surrounding ring, was at or above 1.00 in FAFB and 1.19 in BANC. From pixels inside the mask dilated by 12 nm, excluding other DCVs, we measured 13 mask features, including equivalent diameter, darkness, core-to-rim contrast, sharpness and solidity. We removed artifacts by rules on texture, solidity, halo fraction and sharpness, which removed 1.9% of BANC DCVs and, with three of those rules, 1.1% of FAFB DCVs. A neuron’s value on each feature is the mean over its DCVs (neurons with at least 20), and a cell type’s value is the median of its neurons. We correlated (Spearman) medians between sides and between connectomes.

#### Monoamines vs. NP-DCVs

Monoamines can be packaged into DCVs. Of the cell types with a monoamine known from the literature, 31% were DCV-rich in BANC and 17% in FAFB, compared with 17% and 22% of all cell types (in BANC, 9 of 59 dopaminergic, 10 of 37 serotonergic and 4 of 14 tyraminergic, but 22 of 31 octopaminergic cell types). Aminergic cell types make up 2.4% of DCV-rich cell types in BANC and 0.9% in FAFB, and leaving them out changed the DCV-rich fraction of cell types from 17% to 16% in BANC and not at all in FAFB. Because transmitter predictions over-predict monoamines in DCV-rich neurons (6.7% vs. 3.4% of neurons annotated with another transmitter in BANC, 8.2% vs. 0.5% in FAFB, Kenyon cells excluded), we did not use them to identify aminergic neurons.

#### DCV-rich subtypes and exemplars

We screened cell types with at least 8 neurons per side (FAFB brain and BANC nerve cord, columnar optic types excluded) for both DCV-rich and DCV-poor neurons. Candidates had a large within-side spread and a small left–right difference in log10 cell body DCV count. We split each candidate with a two-component Gaussian mixture (mclust ^189^) and dropped groups of fewer than 4 neurons (**Figure S6B**). Connectivity cosine similarity used partner-type synapse counts (edges of at least 3 synapses). Pairs within and between groups were compared by one-sided Mann–Whitney test with Benjamini–Hochberg ^206^ correction (**Figure S6C**). Exemplar cell types (**Figure 2D–F** and **Figure S3**) are known neuropeptidergic types, the highest types above the threshold with no reported neuropeptide, and types below the 5th percentile of type medians. One type whose EM showed many DCVs the detector missed (IN12B029) was excluded.

#### Correlates of cell body DCV density

We compared cell body DCV density with fan-shaped body layer (median per type) and central complex family in FAFB (**Figure S5A**), with cell body volume (Spearman, **Figure S5B**), and with 15 neuronal metrics, counts normalized by cable length (per-neuron Spearman, **Figure S5C**). Mitochondria excess is the residual of a per-neuron fit of log mitochondria count on log cable length, log caliber and log input and output synapse counts. Efferent neurons were left out of the output-synapse metric and of this fit.

A hemilineage is one of the two (A and B) sets of neurons that a neuroblast produces ^78^. We ranked hemilineages with at least 20 neurons by median density within each region. BANC nerves use neuropeptidergic whole-cell DCVs per µm of cable (**Figure S5D**).

#### Single-cell atlases and depth matching

Our main comparisons with DCV density used four atlases, the adult central brain atlas of 288,018 neurons with Kenyon cells excluded ^100^, the pupal nerve cord atlas of 218,664 mature cells from 6–48 h after puparium formation (APF) ^87^, the pupal optic lobe atlas of 162,709 neurons from 24–96 h APF ^103^, and the brain hemilineage atlas ^173^.

Detection rises with sequencing depth, so rates compared across atlases were computed after binomially downsampling every cell’s transcript counts to 2,817 unique molecular identifiers (UMI), the 10th percentile of the shallowest atlas, and shallower cells were excluded. Expression levels are counts per 10,000 (cp10k). Comparisons with EM use median cell body DCV density, because both cp10k (normalized to library size) and DCV density are concentrations, whereas a DCV count would also reflect cell size.

#### Hemilineage gene expression and DCV density

We correlated (Spearman) each gene’s mean cp10k across 32 nerve cord hemilineages annotated in the pupal nerve cord atlas ^87^ with the hemilineage’s median BANC cell body DCV density. We tested 7,290 genes detected in at least 5% of cells in at least half the hemilineages. Significance used Benjamini–Hochberg q and a family-wise threshold, the 95th percentile of the maximum |ρ| over 2,000 shuffles of density across hemilineages (**Figure S5E**). For the *Nplp1* readout, the x value is the percentage of a hemilineage’s cells with at least one *Nplp1* read after thinning to 2,817 UMI, combined across developmental stages (**Figure S5F**). To test whether these associations reflect cell size, we repeated each as a partial Spearman correlation controlling for the hemilineage’s median BANC cell body volume and median nUMI. The neuropeptide secretory-pathway genes were the processing enzymes *amon*, *svr*, *Pal1*, *Pal2* and *Phm*, the *amon* chaperone *7B2*, the release factor *Cadps*, and the transcription factors *dimm* and *CrebA* ^207,208^. Partial correlations are reported for eight genes (*Nplp1*, *Pal2*, *amon*, *7B2* and the DCV-machinery genes *Rab3*, *CtsB1*, *Vha68-1* and *Vha16-1*). The fate factor *dimm* is expressed in only a subset of neuropeptidergic neurons ^209,210^ and did not correlate with DCV density (ρ = −0.02). For gene ontology (**Figure S5E**), we compared the correlations of the scanned genes annotated to each term with those of the other scanned genes (area under the curve). FlyBase gene associations of 2026-05-21 were propagated to parent terms of go-basic release 2026-07-26, and we used terms with 10–500 scanned genes (3,062 terms). Each term’s p value came from 10,000 permutations of DCV density across hemilineages.

#### Transcriptomes and the DCV-rich fraction

We counted cells in which *Nplp1* is detected by at least one read after thinning to 2,817 UMI. We compared that rate with the connectome’s DCV-rich rate per region (**Figure S6E**), which also shows larval (GSE134722, *elav*+, 177) and embryonic (GSE202987, stage 16, 178) atlases. We chose *Nplp1* because it is a direct transcriptional target of DIMM, which drives the regulated secretory pathway, through the cascade *col* > *ap*/*eya* > *dimm* > *Nplp1* ^101,102^. We compared eleven other genes and rules (**Figure S6F**, optic lobe at 96 h APF). For each gene and region, one cp10k threshold was set to reproduce the connectome’s DCV-rich fraction, and predicted and observed fractions were correlated across populations (Spearman, Fisher-z 95% interval, **Figure S6D**). Machinery detection is at least one read (**Figure S6G**). Developmental comparisons (**Figure S6E, H, I**) use the same rule. Birth order was tested by Wilcoxon signed-rank test across hemilineages (**Figure S6I**).

For other arthropods we used atlases of an ant (*Monomorium pharaonis*) and the honeybee ^180,181^, a mosquito (*Aedes aegypti*) ^182^ and a spider (*Hylyphantes graminicola*, ^183^), each thinned to 2,817 UMI (**Figure S5G, H**). **Figure S5H** also shows five fly atlases at the same depth, the embryonic (GSE202987) ^178^, larval (GSE135810) ^179^, pupal optic lobe ^103^, pupal nerve cord ^87^ and adult central brain ^100^.

#### Expression by cell type and co-expression

We related each cell type’s expression to its DCV density in five datasets with a cell-type transcriptome and a connectome DCV measure (**Figure S8**), comparing antennal olfactory receptor neurons (GSE162121) ^174^, with axonal whole-cell DCV density, and central complex types ^100^, projection neurons (GSE161228) ^175^, optic lobe types ^103^ and mushroom body split-GAL4 bulk samples ^176^, with cell body NP-DCV density. These datasets match 110 connectome cell-type groups to transcriptomic clusters, including the four neuroendocrine cell types below. Expression is log2((type cp10k + 1)/(atlas mean + 1)), and each gene’s Spearman ρ with DCV density was compared with the same family-wise threshold. No neuropeptide gene cleared it in any dataset. One machinery-tracking gene, *ple* (tyrosine hydroxylase), cleared it in the mushroom body samples. For four neuroendocrine cell types (**Figure S8**), we took clusters of the central brain atlas’s neuroendocrine cells ^100^ defined by each class’s marker genes. These were c03 for m_NSC_DILP (180 cells with *Ilp2*, *Ilp3* and *Ilp5*), c08 for m_NSC_DMS (90 cells with *Ms*, *EcR* and *rk*), c06 for l_NSC_ITP (103 cells with *ITP*, *Tk*, *sNPF* and *ImpL2*) and c19 for m_NSC_DH44 (48 cells with markers *Dh44*, *CG13248*, *CG13743*, *Lkr* and *Phm*) ^39^. The cell-type names are inferred from these markers.

Gene co-expression is the Spearman correlation across populations in four atlases, the nerve cord hemilineages ^87^, central brain subclusters ^100^, pupal optic lobe types ^103^ and adult optic lobe populations ^172^ (**Figure S7C**). To test whether neurons express receptors for their own neuropeptides, we scored each central brain atlas cell for pairs in a curated neuropeptide–receptor table (**Table S4**), and compared co-detection with independence by one-sided hypergeometric test with Benjamini–Hochberg correction for each of the 48 co-detected pairs (**Figure S7B**). To estimate how many neuropeptides a neuron expresses, we counted for each of the 288,018 neurons of the central brain atlas ^100^ the neuropeptide precursor genes, of 52, with at least 2 reads. Of the 181,637 neurons with at least one, 47% had two or more (**Figure S6J**) and 19% three or more. This fraction rose with sequencing depth, from 29% in the shallowest quarter of neurons to 62% in the deepest, so it is probably limited by detection. Precursor genes occurred together about as often as expected if each were detected independently at a given depth (46%).

#### NP-DCV populations from the triage network

The contrastive network and the supervised classifier were trained on DCVs that the triage network classified as NP, in neurons of DCV-rich cell types (**Figure 4A–E**). For both networks, DCV-rich cell types are those whose median cell body density of all DCVs exceeds the threshold fitted by the same rule on all cell body DCVs (The DCV-rich threshold). Of the 1,652 BANC and 1,838 FAFB cell types in the contrastive population, 1,396 and 1,676 are also DCV-rich by NP-DCV density. For the contrastive network, we drew a candidate sample by the rules of the triage sample (Triage network), with at least 16 DCVs from each compartment and the rest stratified in space, and with larger limits, taking neurons with at least 64 DCVs, in cell types with at least 2 such neurons, and up to 800 DCVs per neuron. We scored this sample, kept the DCVs classified as NP and redrew at most 400 per neuron by the same rules. For the supervised classifier, we kept the primary-neurite and linker DCVs classified as NP. From both populations, we removed clear-core vesicles, including those whose core-to-ring intensity is undefined, and artifacts (4 nm mask features). The contrastive population then keeps neurons that still meet the candidate sample’s conditions, and the supervised population keeps neurons with at least 20 remaining DCVs (246,363 NP-DCVs of 1,653 cell types in BANC and 417,929 of 1,837 in FAFB). Its outputs were evaluated on every neuron of a cell type with protein-level evidence and at least 20 primary-neurite and linker DCVs classified as NP, including neurons outside DCV-rich cell types (305 neurons of 72 cell types in BANC, 306 of 60 in FAFB).

#### Contrastive network of NP-DCVs

We trained a contrastive convolutional network on the triage network’s window around each NP-DCV (Triage network), without neuropeptide labels, in BANC and FAFB separately (**Figure 4A–D, Figure S12A, C–H**). The contrastive population (NP-DCV populations from the triage network) comprised 2,376,484 DCVs of 1,652 cell types in BANC and 2,643,010 of 1,838 in FAFB. A hash of the type name splits cell types into training, validation and test sets (1,012, 238 and 402 in BANC).

The per-DCV CNN has five blocks of 3 × 3 convolution (32–128 channels), and its 128-dimensional output places each DCV in the network’s DCV space. A set of DCVs is the mean of its members’ outputs, passed through a two-layer head to a 64-dimensional unit vector ^211^.

We trained with symmetric InfoNCE ^212^ with temperature 0.1 and AdamW (learning rate 3 × 10^−4^, weight decay 10^−4^) under three objectives, each from three seeds, evaluated the validation rank every 250 steps, and kept the best checkpoint, stopping after 8 evaluations without improvement or at 12,000 steps. Two objectives paired two disjoint sets of 32 or 64 DCVs from one neuron, from different compartments where possible, with one neuron from each of 128 or 64 training cell types per step. The third paired sets of 64 DCVs from two neurons of the same cell type, on opposite sides of the body where possible, for 64 training cell types per step. We chose the network on the BANC validation cell types, by top-1 own-type retrieval from all of a neuron’s DCVs (Cell-type retrieval test and maps), with ties within 0.02 broken by left-right cell-type retrieval. This chose sets of 64 DCVs from two neurons of one cell type. Retrieval is reported on the test cell types, which played no part in training or in this choice (**Figure 4B, Figure S12A**).

#### Cell-type retrieval test and maps

To measure cell-type retrieval, we represented each neuron by its occupancy of the DCV space, the soft assignment of its DCVs to their 8 nearest of 256 k-means centers fitted on training-type DCVs, averaged and square-rooted (Hellinger). For neurons of the test cell types with at least 64 DCVs, in cell types with at least 2 such neurons, we scored how often each neuron’s nearest other test neuron by cosine similarity was of its own cell type, from n = 1–64 random DCVs (10 draws) or all of them, compared with cell-type labels shuffled across neurons (100 draws, **Figure 4B**). Other representations (**Figure S12A**) were compared on the same neurons, in cell types the supervised classifier never trained on. For **Figure S12C**, we took the cosine similarity of the features of a DCV and a neighboring DCV of its own neuron minus that with a neighboring DCV of another neuron at the same distance (0–0.5, 0.5–1, 1–2 and 2–5 µm, with 100,000 DCVs per connectome and 3 training seeds). For **Figure S12D**, a neuron’s mixedness is the effective number (exponential of the Shannon entropy) of 16 coarse regions of the DCV space occupied by 40 of its NP-DCVs, averaged over 20 draws, and we compared the medians of the left and right copies of held-out cell types. **Figure 4C** is a UMAP (cosine, 10 neighbors, minimum distance 0.05) of the unit-length mean embeddings of every cell type with at least 2 neurons, where a neuron’s embedding is the head applied to the mean output of its NP-DCVs (at least 20, at most 400). DCV-rich cell types contribute to the neurons of the contrastive population. Every other cell type contributes up to one neuron per side, whose NP-DCVs are those the triage network classifies as NP among up to 100 drawn from the sampled DCVs behind its cell body NP-DCV density (median 45 per neuron, at most 256; n_sampled in the deposited files banc_888_np_dcv_soma_density.csv.gz and fafb_783_np_dcv_soma_density.csv.gz). These cell types were never seen in training. Its colors are appearance clusters of the cell types: Leiden clustering (RB configuration) of the cosine 15-nearest-neighbor graph of their mean embeddings at resolution 0.7, chosen to resolve related cell types (8 clusters, median pairwise adjusted Rand index between the partitions from 20 seeds, 0.61), taking the partition of the seed most similar to the others. For motor and neuroendocrine neurons (the visceral/circulatory super class and the cell types named NSC), we counted how often a neuron’s nearest neuron of another cell type among the neurons of **Figure 4C** was also motor or neuroendocrine, compared with 1,000 draws of as many cell types from the same cell body regions. **Figure 4D** shows, for cell types with protein-level neuropeptide evidence and reference groups that each combine many cell types, the median of each whole-cell measurement over the type’s DCVs (omitting any with |Spearman ρ| > 0.9 to one shown) and the 64-dimensional embedding, as robust z-scores ordered by Ward clustering of the embedding.

The named cell types (**Figure 4A, C, D**) are DCV-rich, non-motor BANC test cell types present in FAFB, with at least 2 neurons on each side and 1,000 NP-DCVs, chosen for a high fraction of same-type nearest neighbors (at or above the 95th percentile) and for their spread over the map. We added lLN2P and IN14A006 from the two appearance clusters that contain most nerve cord cell types (A2 and A5). The fraction counts same-type neurons among the 15 nearest samples, each the mean output of 16 DCVs of another neuron, with 6 samples per neuron. For each named cell type and for the held-out motor neurons, **Figure 4A** shows the five NP-DCVs whose unit-length 128-dimensional outputs are nearest by cosine similarity to the mean of the type’s outputs. For **Figure S12H**, we tested, for each neuropeptide carried by at least 4 cell types of the map of **Figure 4C**, whether its carrier cell types lie closer together in the embedding than random cell types with neuropeptide evidence from the same super classes (mean cosine similarity, Benjamini–Hochberg q). In **Figure S12E**, each cell type takes the most common region among all its neurons in the BANC annotation. In **Figure S12F**, it takes the median cell body DCV density of its neurons, as a percentile among BANC cell types.

#### Supervised neuropeptide classifier

We trained a classifier to identify neuropeptides from the supervised population (NP-DCV populations from the triage network) in BANC (**Figure 4E, Figure S12J–L**) and, separately, in FAFB (**Figure S12I**). It is a ResNet-18 with the input, optimizer and augmentation of the triage network and one sigmoid output per neuropeptide (shared by neuropeptides with identical carrier sets), trained by binary cross-entropy in 6 folds on windows drawn uniformly over cell types, then neurons, then windows, with at most 2,000 per neuron. Every DCV of a cell type with protein-level evidence and at least 2 neurons (Kenyon cells excluded) took all of the type’s neuropeptides as labels. A cell type that is the only carrier of a neuropeptide kept its left neurons in training and had the rest held out, so an output whose carriers are all such cell types tests cell-type recognition only. Every other output is a held-out-type output. A neuron’s score is its mean over windows out of fold, averaged over three fold assignments.

Each output’s maximum F1 over the ranked neurons sets its threshold and was tested against a null that draws as many positive cell types from all scored types (4,000 draws), with Benjamini–Hochberg q over outputs. A neuron not used in training was scored by the fold model that held out its cell type. A cell type never used in training was scored by one fold model per fold assignment. An output is significant if q < 0.05 and models trained on labels shuffled across cell types clear its null in fewer than 3 of 5 shuffles.

We compared the cosine similarity of the mean contrastive embeddings of cell types with protein-level neuropeptide evidence that share a neuropeptide or none, within and across super classes, permuting neuropeptide sets among cell types of the same super class, and tested each neuropeptide carried by at least 4 cell types for whether its carriers lie closer together than random cell types of the same super classes (Benjamini–Hochberg q). Within super classes, the median similarity of cell types that share a neuropeptide minus that of cell types that share none was 0.11 in BANC (P = 0.052) and −0.13 in FAFB (P = 0.84). We also compared fully held-out cell types that do and do not share a neuropeptide within a super class, permuting neuropeptide sets among types with the same number (4,000 draws): pairs that share one were more similar in the contrastive embedding (+0.32 in cosine similarity, P = 0.0072), but not significantly so in output scores (+0.21, P = 0.054). We compared the carriers of each significant held-out-type output with their nearest held-out non-carriers in the contrastive embedding (one-sided sign test) and repeated the output test with neurons capped at 20 to 2,000 random DCVs (20 draws per cap, **Figure S12L**). For co-expression (**Figure S12J**), we counted the neurons on which exactly a cell type’s carried set fired, for cell types carrying 2 or more significant outputs that also passed a neuron AUC test (Benjamini–Hochberg q < 0.05, cell-type permutation null). For labels never used in training (**Figure S12K**), we scored cell types with only RNA-level or other non-protein evidence for a neuropeptide on the 12 outputs that passed on held-out cell types when scored on DCV-rich neurons, by AUC vs. DCV-rich cell types without that evidence, with a null that redraws the carrier types.

#### DCV subcellular localization and neuronal compartments

We located NP-DCVs within neurons on a skeleton of each neuron, whose nodes are labeled axon, dendrite, linker or primary neurite by flow centrality ^108^ (**Figure 3A**). For BANC, we skeletonized each neuron’s mesh with skeletor ^186^ (wavefront method, one wave, called through fafbseg ^62^) and split the skeleton by flow centrality. For FAFB, we used the public FlyWire mesh skeletons, split in the same way. In both connectomes, we removed terminal twigs shorter than 0.5 µm. BANC skeletons trace finer branches than FAFB skeletons, with a median of 0.39 branch tips per µm of cable compared with 0.19 in FAFB, so we report densities per µm of cable within each connectome. The axon is the side of the split with most of the neuron’s presynaptic sites. Where a skeleton had no compartment split, as for FAFB descending neurons, the primary neurite was the cell-body-rooted trunk, with twigs under 5 µm pruned. Because the FAFB volume cuts the nerves, we split each FAFB efferent neuron at the point of its annotated nerve nearest its skeleton, with nerve positions mapped from BANC’s nerve exits within 100 µm, and left out 26 efferent neurons with no usable nerve or skeleton. Each NP-DCV and each presynaptic site took the compartment of the nearest 0.5 µm piece of its neuron’s skeleton, and the cell body was the skeleton within 5 µm geodesic or 10 µm Euclidean distance of the skeleton root (**Figure 3G**). For **Figure 3G** (BANC), a neurite compartment’s volume was the sum of truncated-cone volumes along its skeleton, and the cell body’s volume was its cytoplasm. NP-DCV fractions are from the same neurons (DCV-rich cell types, at least 100 NP-DCVs). Local density is NP-DCVs per µm of cable within 2 µm geodesic distance (**Figure 3B**). For each compartment, in 6,511 FAFB neurons with cell body NP-DCV density above FAFB’s threshold, at least 100 NP-DCVs and an axon, we binned NP-DCVs and cable by geodesic distance from the nearest own presynaptic site (**Figure 3H**). In 6,942 non-efferent FAFB neurons selected in the same way but without the axon requirement, we compared the rate of NP-DCVs within 1 µm of own presynaptic sites across bins of caliber, Strahler order, normalized branch order and distance from the cell body (**Figure S10D**). An NP-DCV is extrasynaptic if it lies more than 1 µm (Euclidean) from every presynaptic site of its own neuron. Placement classes (**Figure S10B, C**) were fitted in each connectome on 14 measurements of size, shape and intensity from the 16 nm instance segmentation (20 classes in BANC, 4 of them enriched in DCV-poor neurons, and 14 in FAFB, with 3 enriched) and differ from the metric classes of **Figure 1H**. Per placement class, observed over expected fractions by compartment used expectations from the DCVs of the same neurons (125,161 neurons with at least 100 detections, **Figure S10C**).

To compare NP-DCV load away from and near synapses (**Figure 3K**), we cut the skeleton of each neuron of a DCV-rich cell type with at least 100 NP-DCVs and 20 own presynaptic sites into pieces of at most 0.5 µm, excluded the cell body, and called pieces within 1 µm of an own presynaptic site presynaptic cable and the rest eligible cable. Load near synapses was NP-DCVs within 1 µm of an own presynaptic site per µm of presynaptic cable, and load away from synapses was NP-DCVs beyond 1 µm per µm of eligible cable. We fitted the log10 medians of all brain-intrinsic cell types by robust MM regression, weighted by each type’s number of neurons (robustbase) ^193^. A type with at least 2 neurons was a candidate if the 95% interval of its residual (1,000 resamples of its neurons) lay above 0 and its residual was in the top decile. A type with at least 3 neurons also needed two-thirds of its neurons above the line. BANC was fitted separately on its own skeletons, with neurons grouped by FAFB cell type, and a FAFB candidate was reproducible if its BANC residual was in the top quartile. The SIFa neurons were placed relative to the line but not used to fit it. The 1 µm threshold is a convention, so we repeated these measurements with thresholds of 0.5 µm and 2 µm. Of the 133 FAFB candidates at 1 µm, 99 and 106 were candidates again at 0.5 µm and 2 µm, respectively. To count each T-bar once, we grouped each neuron’s presynaptic points into T-bar sites by clustering them at 200 nm. For **Figure 3J**, we sorted NP-DCVs by distance to the nearest own T-bar site into T-bar (within 0.2 µm), perisynaptic (0.2–1 µm) and extrasynaptic (beyond 1 µm) bands, and compared the fraction in each band with that of points placed uniformly by volume inside the neuron’s own skeleton cable, modeled as truncated cones (cell body excluded, neurons with at least 20 NP-DCVs and 5 T-bar sites).

To ensure every DCV detection was localized to a labeled portion of a neuron’s skeleton (**Figure 3**, **Figures S9–S11**), we left out neurons without a split skeleton. In BANC these were 6,569 segments with cable, accounting for 1.3% of BANC NP-DCVs. Of the 6,942 BANC neurons in the **Figure 3** cohort, 149 had no split skeleton. No FAFB neuron was left out. Efferent neurons (annotation flow ‘efferent’, covering motor, neuroendocrine and other efferent neurons) were excluded from every analysis based on a neuron’s own presynaptic sites (**Figure 3F, H–K** and **Figure S10C, D, H–M**), because their axons leave the central nervous system and their presynaptic sites are incomplete. The DCV-rich classification and the threshold for afferent neurons use the published split skeletons, with neurite volumes from truncated cones.

#### DCVs on the primary neurite

The primary neurite is the skeleton path from the cell body edge to the first branch point beyond the cell body whose side branch has at least a fraction 0.03 of the neuron’s total cable. This threshold best reproduced the primary-neurite label of the skeletons. We analyzed neurons with a primary neurite of at least 30 µm carrying at least 30 NP-DCVs (11,991 FAFB, 7,232 BANC). For **Figure 3E**, the cohort was the 6,938 FAFB neurons of DCV-rich cell types with a primary neurite of at least 30 µm and a cell body at the skeleton root, with no minimum number of NP-DCVs. For **Figure 3I**, a cell type’s primary-neurite density was its NP-DCVs on the primary neurite over primary-neurite length, summed over its neurons (primary neurites longer than 5 µm, types with at least 5 primary-neurite NP-DCVs), and its near-synapse density was the load near synapses of **Figure 3K**. We fitted log10 near-synapse density on log10 primary-neurite density across brain-intrinsic types by robust MM regression weighted by neurons, as for **Figure 3K**. We compared the NP-DCV density of the primary neurite with that of the arbor (cable outside the primary neurite) as geometric means per cell type (every cell type, **Figure S10A**). Left–right and FAFB–BANC agreement used Spearman correlation over cell types, with BANC neurons grouped by FAFB cell type (primary-neurite over arbor density, ρ = 0.88 and 0.86 left–right, 0.70 FAFB–BANC). Packets (**Figure 3F**) were identified on each neuron’s skeleton outside the cell body. Along the piece tree, the NP-DCV count in a window of ±0.5 µm geodesic distance was compared with a Poisson expectation from the local baseline, the median window density within 10 µm (P < 10^−4^). We split each stretch of cable with a significant excess of NP-DCVs into packets of at most 1 µm of cable that contained at least five NP-DCVs. For each packet, chance was 20 skeleton pieces within 10 µm geodesic distance of its peak, each with the packet’s radius. The features drawn were an own presynaptic site within 1 µm, a mitochondrion of the same neuron within 0.5 µm (see Mitochondria detection and to-neuron mapping) and the nucleus within 10 µm. The ratio for a feature is the number of packets at the feature divided by the summed chance. To calibrate the scan, we shuffled each neuron’s NP-DCVs among the skeleton pieces of each compartment, in proportion to cable length (uniform) or to cable volume (caliber-preserving), and repeated the packet detection and the chance on the shuffled NP-DCVs (50 shuffles of each kind in 6,503 BANC and 11,080 FAFB neurons, smallest P 0.039). **Figure 3F** shows, for BANC, the observed ratio divided by the ratio for packets of shuffled NP-DCVs, with 95% intervals from 200 resamples of cell types and two-sided permutation P. Efferent neurons were excluded (373 BANC, 129 FAFB).

#### Mitochondria detection and to-neuron mapping

To segment mitochondria in FAFB, we ran MitoNet ^192^ on every section of the FlyWire-aligned volume at 16 × 16 × 40 nm, within 12 µm of the FlyWire neuropil meshes. We averaged the per-pixel probabilities of two versions of the 2D model, the released weights and a version fine-tuned on machine segmentations of mitochondria in the hemibrain ^213,214^ and BANC ^63^, and smoothed them across sections with a Gaussian (σ = 0.7 sections), skipping defective sections. Voxels with p ≥ 0.5 were grouped into 3D connected components, and each component was split so that it lay within one FlyWire v783 segment, which assigns each mitochondrion to one neuron. We discarded objects under 100 voxels (0.001 µm³), leaving 23.8 million mitochondria. The BANC neuron segmentation excludes mitochondria, so most of the 39.4 million mitochondria of the BANC v888 mitochondrion segmentation fall in small segments of their own. We assigned each to the most common other segment in a 0–96 nm shell around it, excluding mitochondrial voxels. A mitochondrion’s own segment was taken as its host only if it surrounded at least two other mitochondria, marking it as a neurite, not an orphan fragment. We kept a BANC mitochondrion if its host fraction (the fraction of it assigned to that neuron) was at least 0.6 for DCV–mitochondrion distances, or at least 0.4 for per-neuron counts (**Figure S5C**). In a check by eye of the FAFB EM, 38 of 40 detections on primary-neurite cable were mitochondria and none of 20 control sites was, and mitochondria per 100 µm of cable ranked cell types alike in FAFB and BANC (Spearman ρ = 0.54). FAFB mitochondrion masks are slightly eroded: checked against about 90 hand-drawn mitochondria in 8 randomly placed 4.1 × 4.1 µm windows of FAFB sections, 98.5% of mask pixels were mitochondrial and whole mitochondria were rarely missed, but mask edges lay 30–50 nm inside the mitochondrion edge, so we compare mitochondrion results within each connectome only.

#### DCV position, function and synaptic loading

For **Figure S10B**, we took NP-DCVs, averaged each FAFB neuron’s median NP-DCV diameter (at least 3 detections) in bins of compartment and geodesic distance from the cell body for all NP-DCVs and for the NP-DCVs of each placement class. To place DCV fusion sites, we used seven s-LNv neurons traced in FAFB in CATMAID, with fusing and docked DCVs marked by hand ^54^, and compared their distances to the nearest own T-bar site with points on cable of the same skeleton label and caliber decile on the same neuron (**Figure S11D**). We located further omega profiles on s-LNv neurons by eye in the FAFB EM (**Figure 3L, Figure S11A, B**), and one in a cell body process of a SIFa neuron (**Figure S11C**). We found candidate multivesicular bodies or lysosomes by eye in the BANC EM of neuroendocrine cells, looking for round, single-membrane bodies without cristae, with dense content or internal vesicles, that the BANC mitochondria model labels as mitochondria (**Figure S11E**). We defined each output synapse’s NP-DCV load as Σ exp(−d/250 nm) over the presynaptic neuron’s own NP-DCVs, with d the Euclidean distance, for neurons of cell types DCV-rich in both connectomes. A connection is one neuron, partner cell type and compartment. To test single partner types, we averaged the log2 ratio of each connection’s load to its neuron’s mean load in that compartment over the cell type’s left neurons and, separately, over its right neurons, for cell type–partner pairs with at least two neurons on each side, each with at least 5 synapses onto the partner type. The score was the smaller absolute side mean when the two shared a sign, and zero otherwise. The null shuffled partner labels among each neuron’s own connections (up to 99,999 shuffles, with Benjamini–Hochberg q within each connectome, **Figure S10M**).

To count potential cytonemes (**Figure 3C, D, Figure S9A**), we took each neuron’s mesh (FAFB v783, BANC v888) within 6 µm of the cell body surface, voxelized the part connected to the cell body at 0.08 µm and opened it with a 0.5 µm ball. A cell body process was a thin piece removed by the opening that touches the cell body (or the primary neurite within 1 µm of the surface), stands at least 0.5 µm off it, has an equivalent cross-section radius below 0.5 µm, is not a flat lamella, leaves the cell body through a neck no wider than 1.2 µm and is at least twice as long as it is wide. The primary neurite was excluded. We kept processes at least 1.75 µm long with an equivalent radius of at least 0.2 µm, the tightest thresholds that kept every potential cytoneme of the s-LNv and SIFa neurons. A cell body process was a potential cytoneme if it carried at least 5 NP-DCVs. We measured every neuron of the DCV-rich cell types, a random sample of the same size from all other neurons, and up to 150 neurons of each named type (15,765 FAFB and 14,402 BANC neurons, leaving out 290 BANC neurons without a skeleton and 5 FAFB neurons whose mesh failed). To describe the 116,395 BANC and 109,406 FAFB typed, non-afferent neurons with a primary neurite, we weighted each measured neuron by the inverse of its sampling fraction and gave fractions 95% intervals. For **Figure 3C** and **Figure S9A**, we binned neurons into 5-percentile bins of cell body NP-DCV density and fitted a weighted logistic regression of potential cytoneme presence on log10 density, with sandwich standard errors (odds ratio per 10-fold increase in density, 10 in BANC, 95% CI 8.5–12). Because a potential cytoneme is defined by its NP-DCVs, we checked the two parts separately: having any cell body process barely tracked density (Spearman ρ with the density percentile 0.16 in BANC, 0.077 in FAFB), whereas NP-DCVs per µm of process rose with it (ρ 0.59 and 0.56). With a threshold of at least 10 NP-DCVs, 0.32% of neurons in the lower half of density and 12% in the top tenth had a potential cytoneme in BANC (0.48% and 8.7% in FAFB). Without the length and radius thresholds, 6.6% of BANC and 4.6% of FAFB neurons had a potential cytoneme. BANC meshes yield more processes than FAFB meshes, so we compared fractions within each connectome. The rule under-detects processes that run flat over the cell body without a neck, as in some s-LNv neurons. To check processes in EM (**Figure S9C**), we followed the main process of each named type from the cell body to its DCVs on single sections.

For contacts between processes and other cell bodies (**Figure S9B, D, E**), we took the mesh-confirmed cell body processes of the FAFB survey, measured the 0.1 µm segments of each process, 1–7 µm past the cell body surface, whose boundary lay within 100 nm of another neuron’s cell body in the FlyWire v783 segmentation, and compared them with segments of the neuron’s own primary neurite at the same distance from the cell body. DCVs per µm on touching and non-touching stretches were compared within 1 µm distance bins by a Mantel–Haenszel rate ratio, with a 95% interval from resampling processes. In the apposition matrix, each type pair was compared with a null that replaces each apposed cell body by a random cell body whose center lies within 10 µm of the source cell body surface (2,000 permutations, Benjamini–Hochberg q < 0.1).

For antennal lobe classes (**Figure S10E–L**), we combined olfactory, hygrosensory and thermosensory receptor neurons. Density is DCVs per µm of cable in both connectomes. For PNs with at least 30 antennal lobe presynaptic sites (269 FAFB, 370 BANC), we divided the mean DCV load of T-bar sites onto each partner class by that of the same PN’s other sites in the compartment (**Figure S10H**), and repeated this by distance band (**Figure S10I**) and for occupancy, at least one DCV within 0.2 µm of the T-bar (**Figure S10J**). Intervals come from 2,000 resamples of PNs. To test the result within 0.2 µm of the T-bar (**Figure S10J**), we recomputed the occupancy fold, summed over PNs, under 8 planned variants (9 checks with the main analysis), which were the median PN, dropping the 5% most loaded PNs, capping counts per T-bar, radii of 0.15 and 0.3 µm, matching T-bars within each PN on postsynaptic partner count or caliber quintile, and olfactory receptor neurons only. A variant passed if its fold exceeded 1 with a 95% interval excluding 1 in both connectomes (2,000 PN resamples, against a null with receptor-neuron labels shuffled among each PN’s T-bars, 200 shuffles). We measured the distance from each PN’s synapse points to its own DCVs (PNs with a skeleton, 391 FAFB and 503 BANC, **Figure S10K**), at up to 300 antennal lobe synapses per PN (the single synapse point in FAFB, and the presynaptic, synapse and postsynaptic points in BANC) and at the T-bar sites of **Figure S10H**, and divided the DCV count in each 50 nm bin by the count expected if the PN’s DCVs filled its own cytoplasm uniformly. For the receptor-neuron contrast, we divided each PN’s count at T-bars onto receptor neurons by that expected from its other dendritic T-bars (PNs with at least 1 receptor-neuron and 5 other T-bars), with 95% intervals from 1,000 resamples of PNs. We computed the occupancy fold within 0.2 µm of the T-bar for each glomerulus, pooling its uniglomerular PN types and both sides (PNs with at least 1 T-bar onto receptor neurons and 5 other dendritic T-bars), for the 17 glomeruli with at least 30 PN T-bars onto receptor neurons in both connectomes (**Figure S10L**), with 95% intervals from 2,000 resamples of PNs and then of each PN’s T-bars. We compared glomeruli between connectomes by the Spearman correlation of log2 folds. Projection neurons in the central brain atlas ^100^ were identified from marker genes (3,511 cells). Detection is one or more reads, as in **Figure S8**. *Proc* was detected in 29% of these cells and in 30% of adult projection neurons in a second atlas ^175^. For comparison, **Figure S10G** shows class means of DCVs per µm of path length from a manual annotation of glomerulus DM6 ^215^. In that annotation, projection-neuron values are from dendrites only.

#### Neurohemal sites

We drew BANC neurons whose terminals lie at the surface of the nerve cord: DNg28 (2 neurons), the CAPA cells (ENXXX012) and the FMRFa cells (EN27X010). In the CAPA boutons, many vesicles have pale cores and many are not marked as DCVs. EM fields (5 µm, 4 nm) were centered on boutons at the cord surface. BANC synapses are detected from the postsynaptic side, so a release site without a postsynaptic partner may carry no synapse detection, and we did not count synapses at these sites.

#### DCV-percentile wiring and connectivity groups

The DCV-percentile wiring matrix measures whether DCV-rich neurons connect preferentially to one another. We binned BANC intrinsic neurons with a positive cell body DCV score into eight brackets at the 1st, 5th, 25th, 50th, 75th, 95th and 99th percentiles of cell body DCV density, and counted the 19,173,795 synapses between binned neurons, over the whole CNS (**Figure 6A**). The expected count from bracket i to bracket j is E_ij_ = Σ_k_ C_ki_ P_kj_ / Σ_j′_ P_kj′_, where C_ki_ is the number of synapses bracket-i neurons make in neuropil k and P_kj_ the number made in k onto bracket-j neurons. We report O_ij_/E_ij_ with a two-sided Poisson test per cell, Benjamini–Hochberg adjusted over the 64 cells. A degree-preserving null, permuting each connection’s target among connections in the same neuropil with the same synapse count (1,000 rewirings), gave the same result, 2.2 times as often as expected among the most DCV-rich neurons (95% interval 2.1–2.3). Pairs of the same cell type made 10% of the synapses among the most DCV-rich neurons, and removing them changed the ratio (expectation from synapse counts alone) from 5.0 to 4.5.

We grouped DCV-rich cell types by their wiring, embedding 3,138 cell types of both connectomes in one space (1,491 BANC and 1,647 FAFB), 806 of them in both (**Figure 6C, Figure S18A–D**). Each type’s input and output synapse counts to partner types (connections of at least 5 synapses) were normalized to sum to 1 and concatenated, reduced to 100 components by PCA, and embedded by UMAP ^194^ with uwot ^190^ (cosine metric). We clustered the embedding by Ward.D2 hierarchical clustering cut with dynamicTreeCut ^191^, giving 35 clusters, which we call shared connectivity groups (SCGs). This is fewer than all DCV-rich types because a type enters only if at least two of its neurons have a cell body DCV score and it makes at least one connection of at least 5 synapses. BANC types are also grouped by their FAFB match. Matched types’ FAFB–BANC embedding distances were compared with 200 random pairings (**Figure S18D**).

We summarized each SCG’s BANC neurons by measures that did not enter the embedding (**Figure S18E**). Influence was seeded from each sensory cell type in each body part, with all other sensory neurons silenced, onto each SCG, and summarized by sensory modality and body part (**Figure S19G**) or by body part (**Figure 6D**). It was also seeded from each SCG’s non-efferent neurons onto efferents. An SCG is marked as including motor or neuroendocrine neurons (**Figure 6D**) if any of its cell types belongs to the motor or visceral/circulatory super class in either connectome. Following the BANC super-clusters ^63^, we named each SCG for what it does, from its network, the neuropils that contain its synapses, transmitters, neuropeptides, influence and best-studied member types (**Figure 6D**). **Table S5** gives every cell type’s SCG.

#### Circuit vignettes

We looked for circuits from a sensor to an effector through a DCV-rich cell type by scoring every DCV-rich type for its fraction of input from one sensory group and of output to one effector body part, directly or through one intermediary (**Figure 6E–G, Figure S19A–F**). The sensor–intrinsic–effector triads of **Figure 6E–G** consist of a sensory, an intrinsic and an effector (motor or visceral/circulatory) cell type, linked by connections of at least 5 synapses at each step, whose intrinsic type is DCV-rich. Candidates had to be DCV-rich in both connectomes (BANC alone for the nerve cord) and repeat on both hemispheres. The neuroendocrine vignettes (**Figure 5I–K**) are ascending and descending types with neuroendocrine partners in both brain and nerve cord. The ABLK node pools EFFabg36, EFFabg37 and EFFabg38 in **Figure 5J**, and EFFabg36, EFFabg44, EFFabg45, EFFabg48 and EFFabg49 in **Figure 5K**. EFFabg37 and EFFabg45 are not among the ABLK types matched to light microscopy (**Figure S15A**).

#### Same-neuropeptide wiring

We took the 15 neuropeptides made by three or more BANC cell types with protein-level neuropeptide evidence, and the 66 cell types that express them (**Figure 6B, Figure S18F**). For pairs of types, we computed the cosine similarity of input, and of output, partner-type profiles, and compared the fraction above 0.10 among pairs sharing a neuropeptide with that among other pairs (Fisher’s exact test, **Figure 6B, Figure S18H**). Output profiles left out efferent neurons, whereas input profiles kept them. For sensory influence profiles we used Spearman correlation, with the threshold at the upper quartile of all pairs’ correlations (**Figure S18G**).

#### The neuroendocrine–motor threshold

Efferents are BANC neurons of the motor and visceral/circulatory super classes (the latter are the neuroendocrine or neurosecretory cells of the text), with connectivity subtypes combined into cell types (**Figure S14, Figure S16A, B**). Motor neurons of visceral organs (crop, pharynx, salivary gland and uterus) are annotated as motor neurons and treated as such. CNS output is an efferent neuron’s output synapses onto CNS neurons, on connections of at least 5 synapses (**Figure S14E**). Body parts are BANC’s annotation of the body part each efferent innervates (**Figure S14D**). A type was “known” only if its entry in our cell-type annotation table cites light-microscopy, immunohistochemical or driver-line studies, or nerve cord EM studies that matched motor neurons to named muscles and driver lines ^85,216,217^. Citations to other EM connectome papers did not count. To separate neuroendocrine from motor types, we fitted a threshold on the known types’ median cell body DCV density (40 motor, 17 neuroendocrine) by Youden’s J, and applied it unchanged to the 205 types without light-microscopy evidence, flagging MANC names beginning MN (**Figure S14B, G**). This threshold (0.01314, AUC 0.88) is not the DCV-rich threshold. Under cross-validation, sensitivity was 0.81 and specificity 0.85. Cell body size explained little of this separation (AUC 0.86 after regressing log10 cell body volume out of log10 DCV density, and 0.70 for cell body volume alone). The nerve cord neuroendocrine types and their four classes are from light microscopy, namely octopaminergic ^81^, leucokinin ^22,80^, CAPA ^124^ and FMRFa (**Figure S14A**). Putative abdominal leucokinin neuroendocrine neurons (ABLKs), first annotated in MANC ^59^, were matched to ABLK light-microscopy morphology (**Figure S15**). In **Figure S15A**, a BANC neuron is drawn for an MNad type if its MANC ^60^, male CNS ^64^ or BANC cell type is that type. Matches by NBLAST ^218^ alone were left out.

#### Sensory drive and input budgets of efferents

We seeded influence from each sensory cell type in one body part, adjusted per seed neuron and scaled it within each target type. **Figure 5H** averages each group over the cell types of each ganglion, for neuroendocrine and motor types, and correlates brain with nerve cord over sensory channels (Spearman). Intervals are from 2,000 bootstrap resamples of the channels and P is the fraction of resamples in which motor agreement equals or exceeds neuroendocrine agreement. **Figure S17C** embeds the neuroendocrine types by UMAP on the cosine similarity of their profiles, each profile min-max scaled and ranked within its type. For **Figure S17D**, we scored each of 108 sensory sub-classes by its rank difference between brain and nerve cord (Wilcoxon signed-rank test).

We embedded neuroendocrine cell types by cosine UMAP of input fractions from partner types (**Figure S17A**), and by Spearman correlation of their sensory influence profiles (**Figure S17B**). Ascending and descending input is a type’s fraction of input synapses on connections of at least 5 (**Figure S14F, Figure 5C**). **Figure 5C** shows the ascending and descending cell types that each supply at least 2% of the input of three or more neuroendocrine types. **Figure 5D** draws every BANC neuron of these types. For the 26 ascending and descending types of BANC’s visceral control super-cluster ^63^, we computed output to efferents and input from sensory neurons by partner region (**Figure S17E, F**).

#### Motor-neuron transcriptomes

Motor neurons were cells detecting *rhea*, *futsch* and *twit* ^219^ in the central brain ^100^ and nerve cord ^87^ atlases. Enrichment is detection in motor over all other neurons after binomial thinning to one depth per atlas, with a 95% interval (**Figure 5E**). A gene counted as detected in a cell with at least one read after thinning, and cells shallower than the common depth were left out in both atlases. Genes detected in fewer than 5% of motor neurons were not drawn. Nerve cord values use cells at 48 h after puparium formation. Among brain motor neurons, *VGlut* was detected in 69% of cells with *Proc* and 21% of cells without (odds ratio 8.3, compared with 1.5 in other neurons, where co-detection reflects sequencing depth). Processing capability is detection of at least two of *amon*, *Pal2* and *7B2*. Neuroendocrine neurons are *dimm*+ cells in the transcriptome atlases and, in EM, BANC neurosecretory cells. The EM bars give the fraction of neurons whose cell body NP-DCV density is above the DCV-rich threshold, and the RNA bars give detection after thinning each atlas to its own depth (**Figure S14C**). In the Aging Fly Cell Atlas (GSE218661) ^131^, we scored detection and enrichment for 39 neuropeptide receptors in muscle (**Figure S16C**), and for processing machinery, neuropeptides and aminergic markers in sensory populations (**Figure S16D**).

#### DCV density along influence rankings

We compared influence with cell body DCV density to see whether the neurons nearest a sensory channel or an efferent class are DCV-rich (**Figure 7A, B**). A sensory channel is the BANC sensory neurons of one cell function (sensory modality) in one of six external body regions or six internal organs. An efferent class is a BANC efferent cell subclass, with neuroendocrine sub-classes split by cell class. Classes are grouped as neuroendocrine (the visceral/circulatory super class), visceral motor (crop, pharynx, salivary gland and uterus motor neurons, including CMU) or skeletal motor (all other motor neurons) (**Figure 7B**). For each channel or class we computed Spearman’s ρ over cell types between median adjusted influence and median cell body DCV density, and compared groups by permuting the group label (10,000 permutations). For afferent partners (**Figure 5B, Figure S13B–D**), we correlated each afferent cell type’s median axonal DCVs per µm³ of axon, counting all detections, with the synapse-weighted mean cell body NP-DCV density of its intrinsic partners (connections of at least 3 synapses), permuting afferent density across types.

#### Modeling neuromodulation

We modeled how a DCV-rich neuron that changes its partners’ gain could change the sensory drive to other neurons with the linear dynamical model of the BANC connectome paper ^63^ (**Figure 7, Figure S20**):

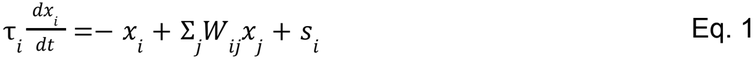

where x_i_ is the activity of neuron i, τ_i_ its time constant and s_i_ its stimulation (1 for each neuron of the stimulated sensory channel, 0 elsewhere). Each weight W_ij_ is the synapse count from neuron j onto neuron i, c_ij_, over neuron i’s total input, Σ_k_c_ik_ (connections of at least 3 synapses, no transmitter signs):

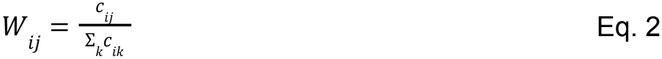

Influence is the steady state,

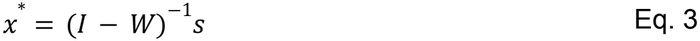

computed for one sensory channel at a time, with the outgoing connections of every other sensory neuron set to zero. A modulator acts on the set M of its direct postsynaptic partners, all treated alike. Gain scales each partner’s inputs,

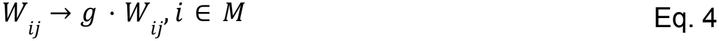

and the time constant sets τ_i_ = 3 for i ∈ M and 1 elsewhere, which leaves x* unchanged. For the time constant we integrated from rest and read each neuron’s latency to half its steady state (**Figure S20D**). The gain g took values spaced evenly in log gain and symmetric about 1, with a maximum of 1.34. With W at the largest eigenvalue of 0.99 used elsewhere, the top step made the olfactory network unstable for 4 modulators, so we rescaled W to a largest eigenvalue of 0.852, that of the same network with transmitter signs, at which every manipulation stayed stable. We repeated the main experiments at largest eigenvalues from 0.75 to 0.99 and at each gain step (**Figure S20F**). The networks were a FAFB olfactory subnetwork (10,532 neurons, **Figure S20B–E**), the whole FAFB brain (**Figure S20A**) and the whole BANC (**Figure 7D–F**). In FAFB we repeated the screen for each DCV-rich cell type with partners, driving each of 13 sensory channels (**Figure S20E**), and checked stability at 1.8-fold gain (**Figure S20A**). Drive reallocated at readout neuron n is

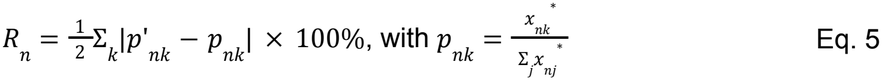

where p_nk_ is the fraction of neuron n’s summed influence from sensory channel k (that channel’s fraction of the neuron’s sensory drive) before (p) and after (p′) a manipulation, and x*_nk_ is the steady-state response of readout neuron n to stimulation of sensory channel k. We report its mean over readout neurons (**Figure 7C–F, Figure S20C**). **Figure 7C** solves the same model on a six-node feedforward toy network.

We drove each of 61 receptor-neuron types and read out the lateral horn output neurons and the Kenyon cells (**Figure S20C–E**). The 21 modulators are eight local neuron types, one projection neuron type, the output side of three receptor-neuron types (ORN_DM1 and ORN_DM5, whose input MIP changes, and TRN_VP3b, the one receptor-neuron type that is DCV-rich by axonal DCV density) and nine DCV-rich types with at least 200 output synapses that send at least 40% of their output into the antennal lobe. We also grouped, by SCG (**Figure 6C**), the DCV-rich lateral horn types that send at least 5% of their output onto antennal lobe projection neurons (7 groups). Each group raised the gain of the network neurons that receive at least 3 synapses from any of its neurons. MIP acts on the partners of lLN2P_b (**Figure S20C**). A modulator’s profile is each glomerulus’s change in fraction of lateral horn drive (**Figure S20C**), or the mean change in latency or log influence in each category, z-scored within the modulator (**Figure S20D**). Per readout neuron, rank departure is 1 minus the Spearman correlation of its channel vector before and after, and the fraction shifted is the drive reallocated (**Figure S20C**). The effective number of channels driving readout neuron n is 1 / Σ_k_ p_nk_², computed at baseline (neurons with no sensory drive excluded).

In BANC we raised the gain of the partners of each of 1,679 DCV-rich cell types alone, with connectivity types combined into cell types, drove each sensory body part with at least 20 neurons and read out the central brain intrinsic neurons (**Figure 7D**). **Figure 7E, F** do the same for each of the 35 SCGs, raising the gain of the partners of their non-efferent members. In both connectomes, efferent neurons were never modulators. An effect was on-path if a modulated neuron lay on a fewest-hop or strongest path from channel to readout (**Figure S20E**). To test whether an SCG shifts drive toward its own senses, we compared two quantities over the 24 sensory body parts, the SCG’s input specificity (a body part’s fraction of the sensory influence onto the SCG, minus that body part’s mean fraction over the 35 SCGs) and the mean change in that body part’s fraction of drive over the 46 targets when the SCG’s partners had their gain raised (also centered over SCGs). We correlated the two for each SCG (Spearman) and compared the median ρ with that between one SCG’s inputs and another SCG’s shifts (permutation P = 0.0001, 10,000 shuffles of the pairing, **Figure S20G**).

#### Immunohistochemistry

Immunohistochemistry was performed as described previously ^220^. Briefly, 5–7-day-old adult females were fixed in 4% paraformaldehyde in 0.1 M phosphate-buffered saline with 0.5% Triton X-100 (PBST) for 2.5 h at room temperature and washed in 0.5% PBST (4 × 15 min). Brains and ventral nerve cords were dissected in PBS and blocked in 5% normal goat serum in PBST with sodium azide (1:100) on ice. Tissues were incubated in primary antibodies (anti-proctolin, anti-RFP and anti-GFP at 1:1000, anti-Brp (nc82) at 1:50) in blocking solution, then in secondary antibodies (all at 1:1000), for two nights each at 4°C, with 0.5% PBST washes (4 × 15 min) after each and a final 15 min wash in PBS. Samples were mounted in Fluoromount-G (Invitrogen, Thermo Fisher), imaged with a Leica SP8 confocal microscope (Leica Microsystems) using 25×, 40× and 63× objectives (**Figure 5F, G**) and processed in Fiji.

#### Data visualization and analysis

Figures were assembled in R and Python. For EM panels, FlyWire coordinates were transformed to FAFB v14, and each panel was aligned to its detections by a single rigid offset (**Figure 1F, G**). We used R 4.2.1 and Python 3.12.2.

#### Use of artificial intelligence in the research

We used four neural networks, all developed and trained by the authors from scratch in PyTorch, to detect and classify DCVs. None is a generative model. DCVs were detected by a 2.5D U-Net ^196^, one per connectome, trained on our manual annotations (DCV ground truth and detection). Each detected DCV was classified as neuropeptidergic, non-neuropeptidergic, serotonergic or octopaminergic by the triage network, a ResNet-18 classifier trained on DCVs of cell types of known status (Triage network). The appearance of NP-DCVs was embedded by a contrastive convolutional network trained without neuropeptide labels (**Figure 4A–D**), and neuropeptides were predicted from images of NP-DCVs by a supervised ResNet-18 with one output per neuropeptide (**Figure 4E**). Network weights and training code are in the code archive (Data and code availability).

### Quantification and statistical analysis

Each statistical test is named where it is used. Rank correlations are Spearman’s ρ. Independent groups were compared by Mann–Whitney test, paired measurements by Wilcoxon signed-rank test and counts by Fisher’s exact test. Where a statistic has no standard null, we permuted the relevant label within the stated strata or took bootstrap 95% intervals over neurons. Repeated comparisons were corrected by the Benjamini–Hochberg procedure.

