## Supplementary material for "Dense core vesicles map neuropeptide signaling across the fly brain-and-cord": Data S1

### Intrinsic neurons, by descending DCV density



**DGI**
CB intrinsic · soma 99.95th · 75,042

**DNg30**
descending · soma 99.94th · 74,850 · Mip, natalisin

**CB0878**
CB intrinsic · soma 99.93rd · 17,500 · Hug, sNPF

**NPFL1-I**
CB intrinsic · soma 99.92nd · 38,750 · NPF

**IN13B029**
VNC intrinsic · soma 99.91st · 11,108

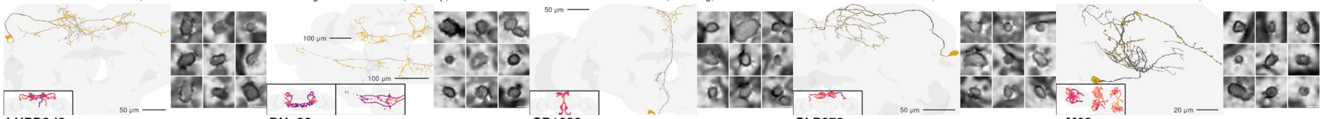


**LHPD2d2**
CB intrinsic · soma 99.9th · 7,422

**DNg26**
descending · soma 99.8th · 51,772 · AstC, Hug

**CB1026**
CB intrinsic · soma 99.8th · 16,530

**SLP273**
CB intrinsic · soma 99.8th · 2,904

**cM08a**
vis. centrif. · soma 99.8th · 44,780

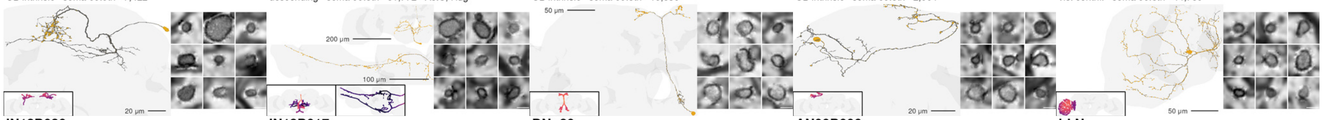


**IN12B029**
VNC intrinsic · soma 99.8th · 5,256

**IN13B017**
VNC intrinsic · soma 99.8th · 8,982

**DNg80**
descending · soma 99.8th · 38,404 · Burs, CCAP

**AN09B006**
ascending · soma 99.8th · 10,585

**l-LNv**
OL intrinsic · soma 99.7th · 84,184 · NPF, Pdf

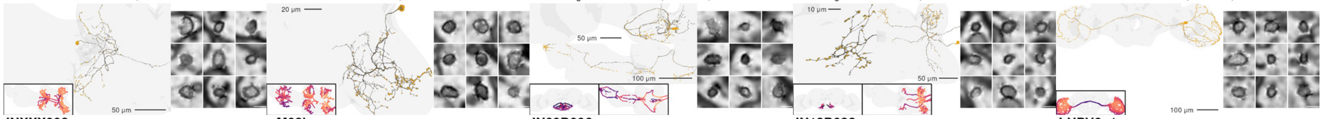


**INXXX903**
VNC intrinsic · soma 99.7th · 5,948

**cM08b**
vis. centrif. · soma 99.7th · 38,524 · Mip

**IN09B006**
VNC intrinsic · soma 99.7th · 14,438

**IN12B032**
VNC intrinsic · soma 99.7th · 5,296

**LHPV6q1**
CB intrinsic · soma 99.7th · 27,302 · FMRFa

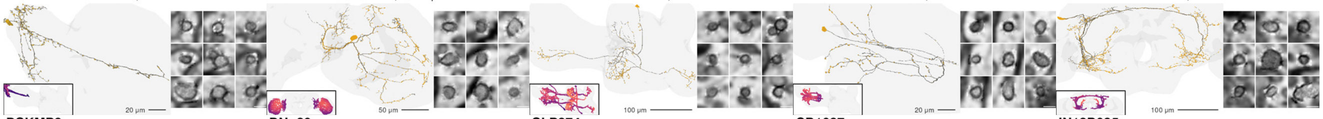


**DSKMP3**
CB intrinsic · soma 99.7th · 28,886 · Dsk

**DNp29**
descending · soma 99.7th · 89,640 · NPF

**SLP374**
CB intrinsic · soma 99.7th · 25,457 · Capa

**CB1037**
CB intrinsic · soma 99.7th · 2,654

**IN12B035**
VNC intrinsic · soma 99.7th · 4,420

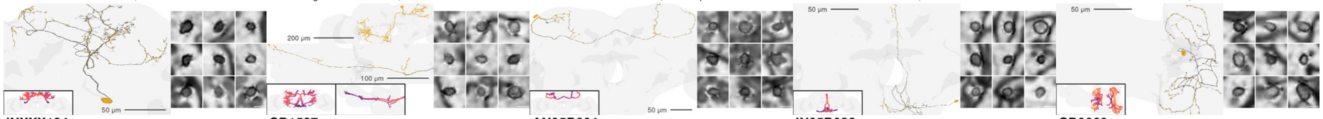


**INXXX184**
VNC intrinsic · soma 99.6th · 11,556

**CB1537**
CB intrinsic · soma 99.6th · 8,458

**AN05B004**
ascending · soma 99.6th · 39,511

**IN05B022**
VNC intrinsic · soma 99.6th · 10,164

**CB0060**
CB intrinsic · soma 99.6th · 6,882 · AstA

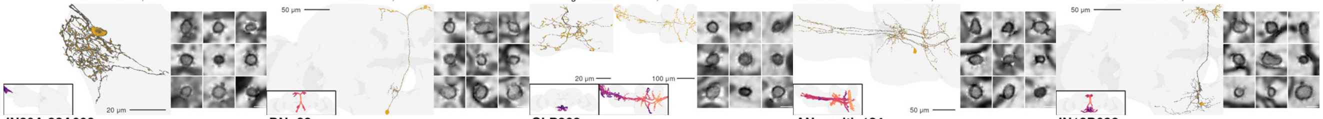


**IN20A.22A092**
VNC intrinsic · soma 99.6th · 1,788

**DNg22**
descending · soma 99.6th · 59,085 · FMRFa

**SLP363**
CB intrinsic · soma 99.6th · 3,840

**AN_multi_124**
ascending · soma 99.6th · 56,291

**IN12B038**
VNC intrinsic · soma 99.6th · 3,117

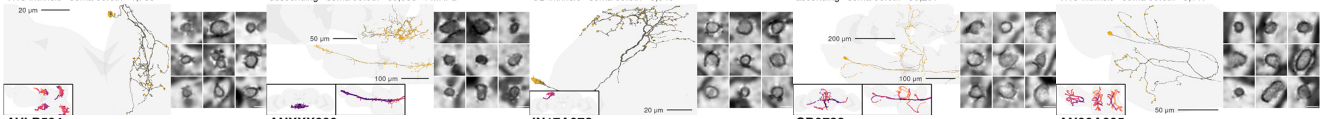


**AVLP594**
CB intrinsic · soma 99.6th · 19,198 · natalisin

**ANXXX090**
ascending · soma 99.5th · 48,141

**IN17A072**
VNC intrinsic · soma 99.5th · 4,381

**CB0722**
CB intrinsic · soma 99.5th · 16,211

**AN09A005**
ascending · soma 99.5th · 61,371

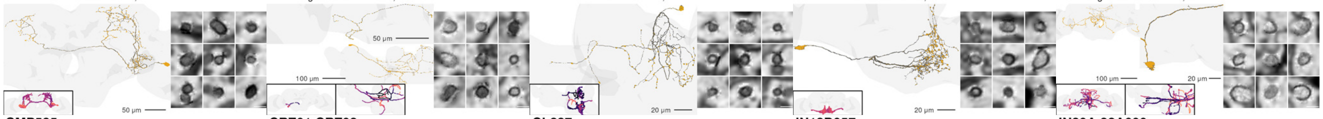


**SMP535**
CB intrinsic · soma 99.5th · 15,520

**CRZ01,CRZ02**
CB intrinsic · soma 99.5th · 12,265 · Crz, sNPF

**CL237**
CB intrinsic · soma 99.5th · 2,024

**IN12B057**
VNC intrinsic · soma 99.5th · 2,793

**IN20A.22A090**
VNC intrinsic · soma 99.5th · 1,767

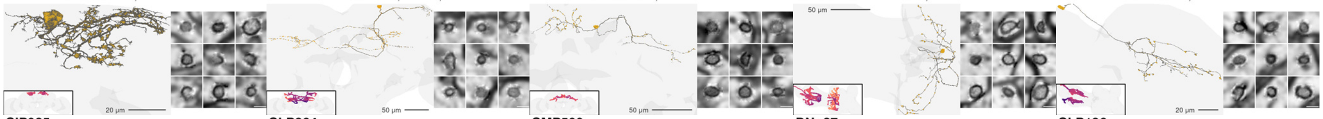


**SIP025**
CB intrinsic · soma 99.5th · 5,196

**SLP364**
CB intrinsic · soma 99.4th · 2,466

**SMP590**
CB intrinsic · soma 99.4th · 7,864

**DNp27**
descending · soma 99.4th · 239,742 · AstC, Orcokinin, Trissin

**SLP136**
CB intrinsic · soma 99.4th · 2,532

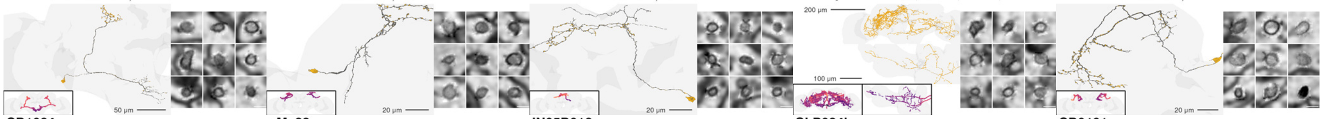


**CB1984**
CB intrinsic · soma 99.4th · 5,209

**aMe22**
CB intrinsic · soma 99.4th · 3,898

**IN05B018**
VNC intrinsic · soma 99.4th · 10,193

**SLP024b**
CB intrinsic · soma 99.4th · 3,091

**CB0191**
CB intrinsic · soma 99.4th · 7,198

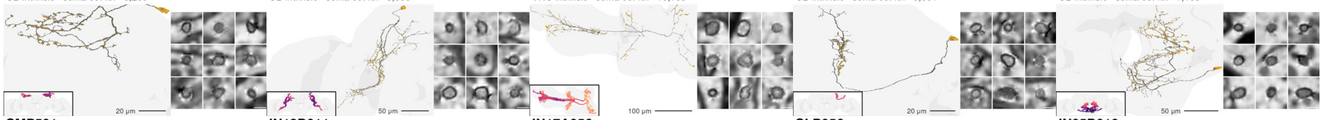


**SMP591**
CB intrinsic · soma 99.4th · 3,778

**IN13B011**
VNC intrinsic · soma 99.4th · 7,478

**IN17A056**
VNC intrinsic · soma 99.3rd · 4,912

**SLP056**
CB intrinsic · soma 99.3rd · 8,879

**IN05B019**
VNC intrinsic · soma 99.3rd · 11,584

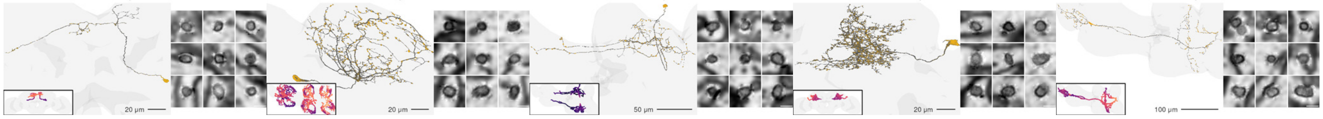

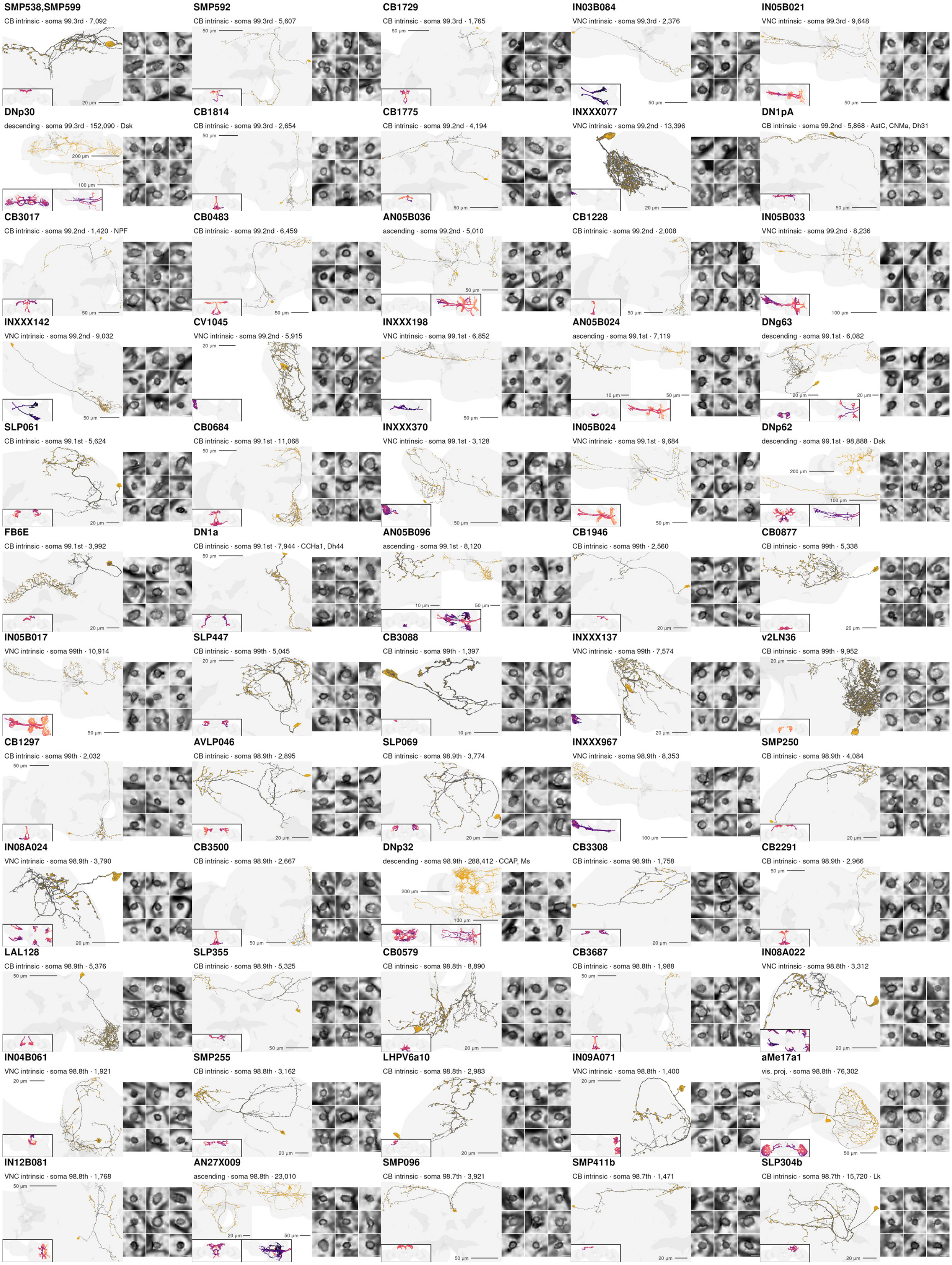


SMP538,SMP599
CB intrinsic · soma 99.3rd · 7,092
20 µm

SMP592
CB intrinsic · soma 99.3rd · 5,607
50 µm

CB1729
CB intrinsic · soma 99.3rd · 1,765
50 µm

IN03B084
VNC intrinsic · soma 99.3rd · 2,376
50 µm

IN05B021
VNC intrinsic · soma 99.3rd · 9,648
50 µm

DNp30
descending · soma 99.3rd · 152,090 · Dsk
200 µm
100 µm

CB1814
CB intrinsic · soma 99.3rd · 2,654
50 µm

CB1775
CB intrinsic · soma 99.2nd · 4,194
50 µm

INXXX077
VNC intrinsic · soma 99.2nd · 13,396
20 µm

DN1pA
CB intrinsic · soma 99.2nd · 5,868 · AstC, CNMa, Dh31
50 µm

CB3017
CB intrinsic · soma 99.2nd · 1,420 · NPF
50 µm

CB0483
CB intrinsic · soma 99.2nd · 6,459
50 µm

AN05B036
ascending · soma 99.2nd · 5,010
50 µm

CB1228
CB intrinsic · soma 99.2nd · 2,008
50 µm

IN05B033
VNC intrinsic · soma 99.2nd · 8,236
100 µm

INXXX142
VNC intrinsic · soma 99.2nd · 9,032
50 µm

CV1045
VNC intrinsic · soma 99.2nd · 5,915
20 µm

INXXX198
VNC intrinsic · soma 99.1st · 6,852
50 µm

AN05B024
ascending · soma 99.1st · 7,119
10 µm
50 µm

DNg63
descending · soma 99.1st · 6,082
20 µm
20 µm

SLP061
CB intrinsic · soma 99.1st · 5,624
20 µm

CB0684
CB intrinsic · soma 99.1st · 11,068
50 µm

INXXX370
VNC intrinsic · soma 99.1st · 3,128
50 µm

IN05B024
VNC intrinsic · soma 99.1st · 9,684
50 µm

DNp62
descending · soma 99.1st · 98,888 · Dsk
200 µm
100 µm

FB6E
CB intrinsic · soma 99.1st · 3,992
20 µm

DN1a
CB intrinsic · soma 99.1st · 7,944 · CCHa1, Dh44
50 µm

AN05B096
ascending · soma 99.1st · 8,120
10 µm
50 µm

CB1946
CB intrinsic · soma 99th · 2,560
20 µm

CB0877
CB intrinsic · soma 99th · 5,338
20 µm

IN05B017
VNC intrinsic · soma 99th · 10,914
50 µm

SLP447
CB intrinsic · soma 99th · 5,045
20 µm

CB3088
CB intrinsic · soma 99th · 1,397
10 µm

INXXX137
VNC intrinsic · soma 99th · 7,574
20 µm

v2LN36
CB intrinsic · soma 99th · 9,952
20 µm

CB1297
CB intrinsic · soma 99th · 2,032
50 µm

AVLP046
CB intrinsic · soma 98.9th · 2,895
20 µm

SLP069
CB intrinsic · soma 98.9th · 3,774
20 µm

INXXX967
VNC intrinsic · soma 98.9th · 8,353
100 µm

SMP250
CB intrinsic · soma 98.9th · 4,084
20 µm

IN08A024
VNC intrinsic · soma 98.9th · 3,790
20 µm

CB3500
CB intrinsic · soma 98.9th · 2,667
50 µm

DNp32
descending · soma 98.9th · 288,412 · CCAP, Ms
200 µm
100 µm

CB3308
CB intrinsic · soma 98.9th · 1,758
20 µm

CB2291
CB intrinsic · soma 98.9th · 2,966
50 µm

LAL128
CB intrinsic · soma 98.9th · 5,376
50 µm

SLP355
CB intrinsic · soma 98.9th · 5,325
50 µm

CB0579
CB intrinsic · soma 98.8th · 8,890
20 µm

CB3687
CB intrinsic · soma 98.8th · 1,988
50 µm

IN08A022
VNC intrinsic · soma 98.8th · 3,312
20 µm

IN04B061
VNC intrinsic · soma 98.8th · 1,921
20 µm

SMP255
CB intrinsic · soma 98.8th · 3,162
20 µm

LHPV6a10
CB intrinsic · soma 98.8th · 2,983
20 µm

IN09A071
VNC intrinsic · soma 98.8th · 1,400
20 µm

aMe17a1
vis. proj. · soma 98.8th · 76,302
50 µm

IN12B081
VNC intrinsic · soma 98.8th · 1,768
50 µm

AN27X009
ascending · soma 98.8th · 23,010
20 µm
50 µm

SMP096
CB intrinsic · soma 98.7th · 3,921
50 µm

SMP411b
CB intrinsic · soma 98.7th · 1,471
20 µm

SLP304b
CB intrinsic · soma 98.7th · 15,720 · Lk
20 µm

**AN27X013**
ascending · soma 98.7th · 40,426 · ITP

**IN05B020**
VNC intrinsic · soma 98.7th · 9,343

**FB6A**
CB intrinsic · soma 98.7th · 6,358 · AstC

**AN05B029**
ascending · soma 98.7th · 7,385

**AN05B046**
ascending · soma 98.7th · 3,846

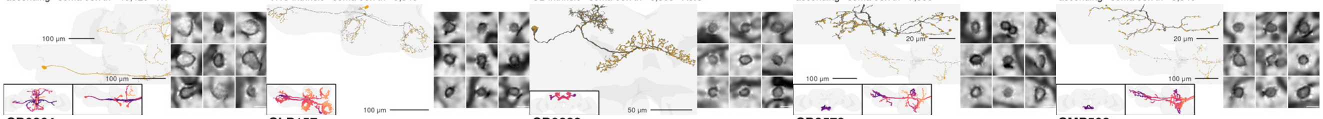


**CB0364**
CB intrinsic · soma 98.7th · 4,718

**SLP157**
CB intrinsic · soma 98.7th · 2,576

**CB0288**
CB intrinsic · soma 98.7th · 3,458

**CB3578**
CB intrinsic · soma 98.6th · 2,944

**SMP598**
CB intrinsic · soma 98.6th · 3,888

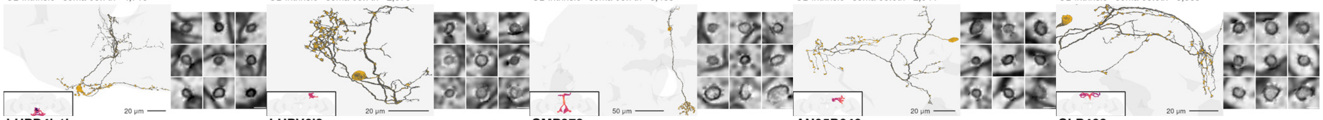


**LHPD4b1b**
CB intrinsic · soma 98.6th · 785

**LHPV6l2**
CB intrinsic · soma 98.6th · 1,766

**SMP373**
CB intrinsic · soma 98.6th · 2,877

**AN05B040**
ascending · soma 98.6th · 8,413

**SLP463**
CB intrinsic · soma 98.6th · 4,570 · AstC, Proc

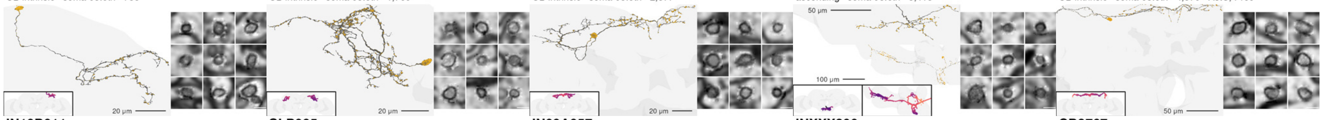


**IN10B011**
VNC intrinsic · soma 98.6th · 5,452

**SLP065**
CB intrinsic · soma 98.6th · 2,986

**IN09A057**
VNC intrinsic · soma 98.6th · 2,078

**INXXX300**
VNC intrinsic · soma 98.5th · 6,620

**CB3767**
CB intrinsic · soma 98.5th · 2,166

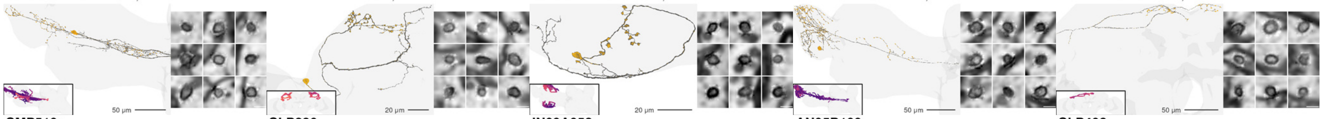


**SMP510a**
CB intrinsic · soma 98.5th · 1,986

**SLP280**
CB intrinsic · soma 98.5th · 4,505

**IN09A053**
VNC intrinsic · soma 98.5th · 2,441

**AN05B100**
ascending · soma 98.5th · 5,408

**SLP403**
CB intrinsic · soma 98.5th · 2,702

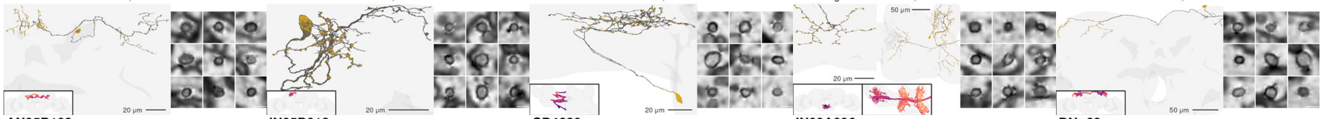


**AN05B103**
ascending · soma 98.5th · 13,244

**IN05B013**
VNC intrinsic · soma 98.5th · 11,280

**CB4230**
CB intrinsic · soma 98.4th · 1,098

**IN09A096**
VNC intrinsic · soma 98.4th · 838

**DNg68**
descending · soma 98.4th · 10,390 · Lk

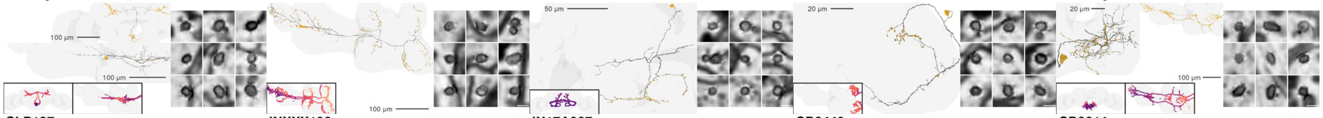


**SLP137**
CB intrinsic · soma 98.4th · 1,184

**INXXX193**
VNC intrinsic · soma 98.4th · 5,183

**IN17A067**
VNC intrinsic · soma 98.4th · 5,558

**CB3449**
CB intrinsic · soma 98.4th · 2,536

**CB2814**
CB intrinsic · soma 98.4th · 960

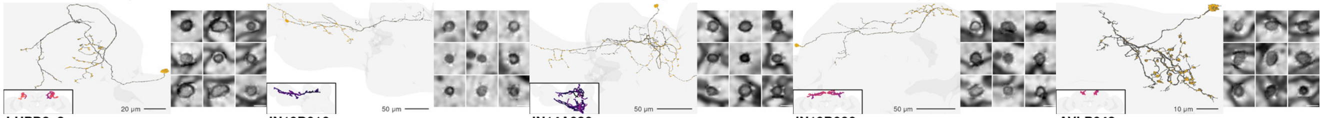


**LHPD3a2**
CB intrinsic · soma 98.4th · 1,382

**IN19B016**
VNC intrinsic · soma 98.4th · 7,726

**IN14A020**
VNC intrinsic · soma 98.3rd · 3,222

**IN19B066**
VNC intrinsic · soma 98.3rd · 2,768

**AVLP042**
CB intrinsic · soma 98.3rd · 2,616

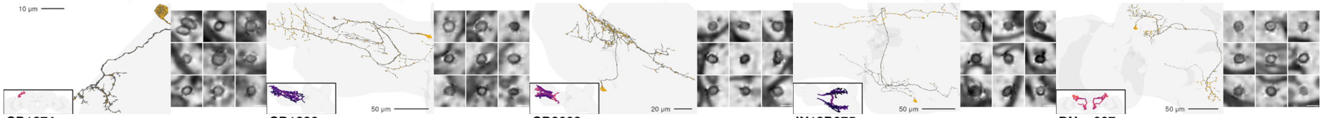


**CB1874**
CB intrinsic · soma 98.3rd · 1,045

**CB1226**
CB intrinsic · soma 98.3rd · 4,963

**CB2993**
CB intrinsic · soma 98.3rd · 1,107 · NPF

**IN12B075**
VNC intrinsic · soma 98.3rd · 1,650

**DNpe007**
descending · soma 98.3rd · 7,882

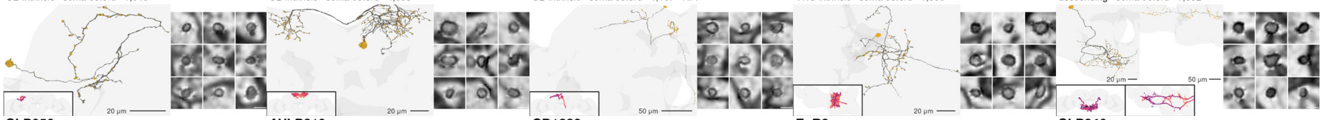


**SLP059**
CB intrinsic · soma 98.3rd · 3,808

**AVLP219a**
CB intrinsic · soma 98.3rd · 3,265

**CB1338**
CB intrinsic · soma 98.3rd · 1,255

**ExR8**
CB intrinsic · soma 98.2nd · 2,562

**SLP340**
CB intrinsic · soma 98.2nd · 2,781

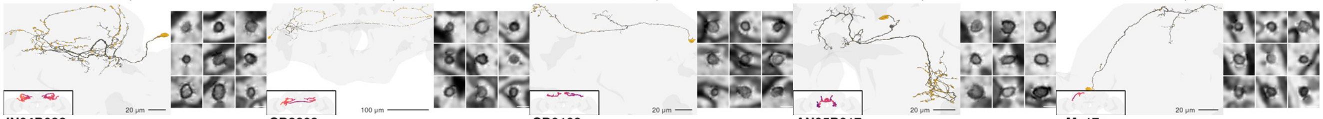


**IN04B082**
VNC intrinsic · soma 98.2nd · 1,704

**CB2803**
CB intrinsic · soma 98.2nd · 1,236

**CB0108**
CB intrinsic · soma 98.2nd · 9,002 · AstA

**AN05B017**
ascending · soma 98.2nd · 8,898

**aMe17c**
vis. proj. · soma 98.2nd · 22,410

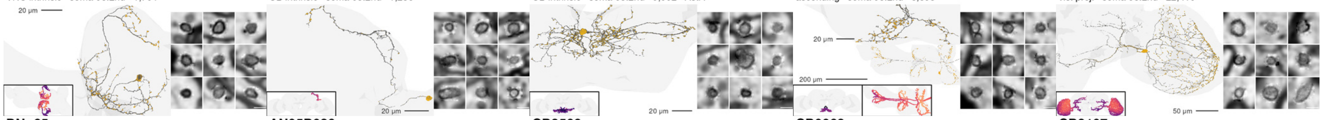


**DNg65**
descending · soma 98.2nd · 3,342

**AN05B026**
ascending · soma 98.2nd · 6,681

**CB3566**
CB intrinsic · soma 98.1st · 1,966

**CB0968**
CB intrinsic · soma 98.1st · 2,144

**CB3107**
CB intrinsic · soma 98.1st · 1,358

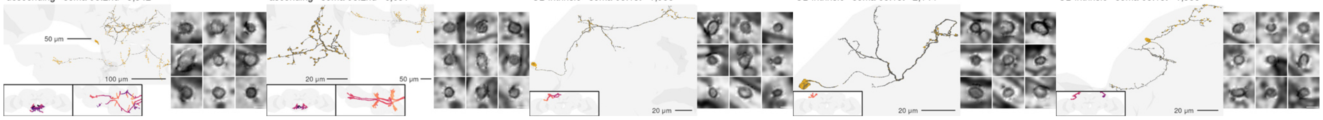

**ANXXX983**
ascending · soma 98.1st · 6,548

**IN12B085**
VNC intrinsic · soma 98.1st · 978

**IN08B019**
VNC intrinsic · soma 98.1st · 3,975

**INXXX926**
VNC intrinsic · soma 98.1st · 10,312

**SMP060,SMP374**
CB intrinsic · soma 98.1st · 3,702

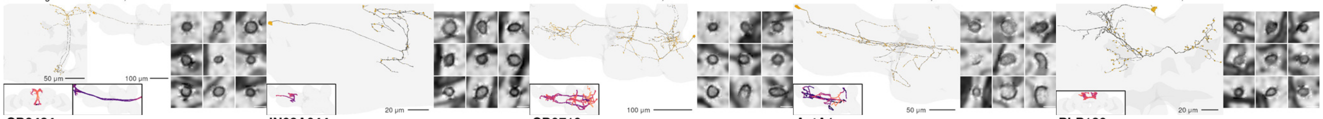


**CB3424**
CB intrinsic · soma 98.1st · 1,411

**IN08A044**
VNC intrinsic · soma 98.1st · 2,440

**CB0710**
CB intrinsic · soma 98.1st · 5,675

**AstA1**
CB intrinsic · soma 98th · 30,650 · AstA

**PLP130**
CB intrinsic · soma 98th · 4,206

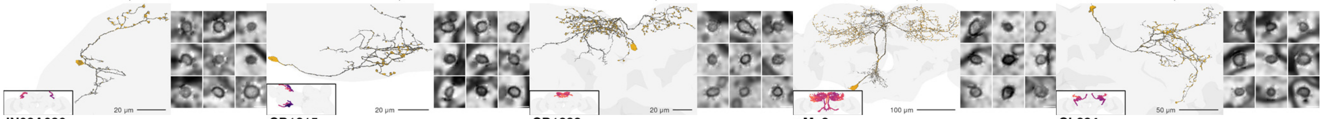


**IN08A039**
VNC intrinsic · soma 98th · 2,640

**CB1215**
CB intrinsic · soma 98th · 3,909 · AstA, AstC, Dh31, Dh44

**CB1332**
CB intrinsic · soma 98th · 2,306

**aMe3**
vis. proj. · soma 98th · 7,582

**CL234**
CB intrinsic · soma 98th · 4,143

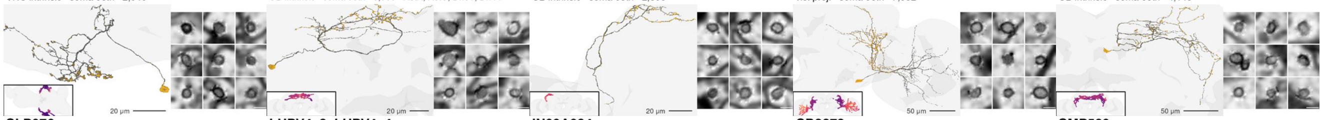


**SLP076**
CB intrinsic · soma 98th · 2,966

**LHPV4c3, LHPV4c4**
CB intrinsic · soma 98th · 1,249

**IN09A084**
VNC intrinsic · soma 98th · 1,161

**CB2273**
CB intrinsic · soma 98th · 1,531

**SMP589**
CB intrinsic · soma 97.9th · 5,139

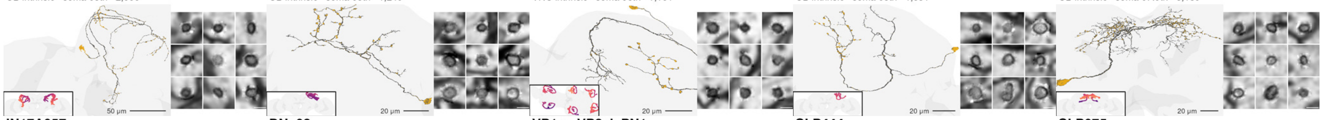


**IN17A057**
VNC intrinsic · soma 97.9th · 3,638

**DNc02**
descending · soma 97.9th · 19,507 · SIFa

**VP1m+VP2_lvPN1**
CB intrinsic · soma 97.9th · 1,654

**SLP444**
CB intrinsic · soma 97.9th · 7,706 · Crz, Gpb5, sNPF

**SLP075**
CB intrinsic · soma 97.9th · 6,652

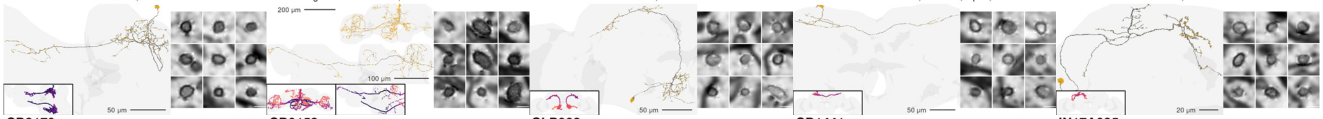


**CB3179**
CB intrinsic · soma 97.9th · 2,404

**CB0153**
CB intrinsic · soma 97.9th · 6,517 · CCAP

**SLP062**
CB intrinsic · soma 97.9th · 1,948

**CB1441**
CB intrinsic · soma 97.9th · 732

**IN17A085**
VNC intrinsic · soma 97.8th · 2,461

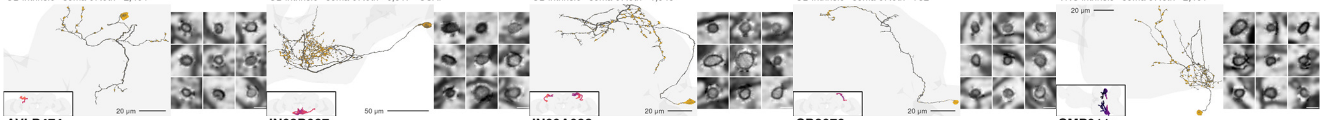


**AVLP474**
CB intrinsic · soma 97.8th · 4,230

**IN03B067**
VNC intrinsic · soma 97.8th · 1,879

**IN09A083**
VNC intrinsic · soma 97.8th · 1,334

**CB2976**
CB intrinsic · soma 97.8th · 1,306

**SMP011a**
CB intrinsic · soma 97.8th · 4,297

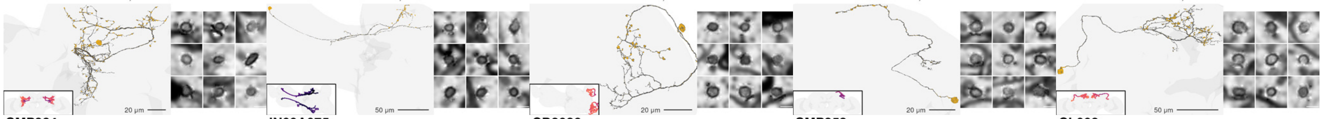


**SMP334**
CB intrinsic · soma 97.8th · 1,188

**IN09A075**
VNC intrinsic · soma 97.8th · 1,596

**CB2926**
CB intrinsic · soma 97.8th · 996

**SMP253**
CB intrinsic · soma 97.8th · 5,120

**CL008**
CB intrinsic · soma 97.7th · 3,860

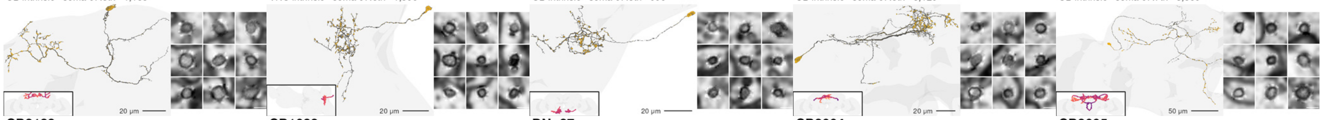


**CB2123**
CB intrinsic · soma 97.7th · 1,360 · NPF

**CB1022**
CB intrinsic · soma 97.7th · 2,737

**DNg27**
descending · soma 97.7th · 10,740

**CB2904**
CB intrinsic · soma 97.7th · 1,943

**CB3095**
CB intrinsic · soma 97.7th · 1,418

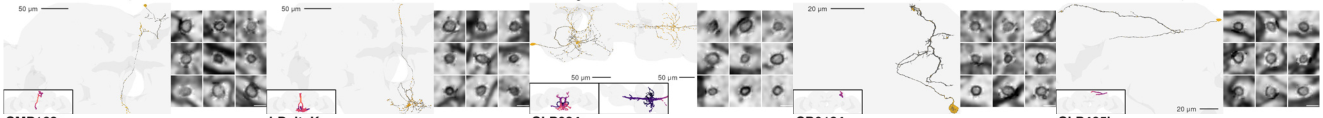


**SMP162c**
CB intrinsic · soma 97.7th · 5,810

**hDeltaK**
CB intrinsic · soma 97.7th · 1,918 · AstA, AstC, NPF

**SLP024a**
CB intrinsic · soma 97.7th · 1,558

**CB0184**
CB intrinsic · soma 97.7th · 2,084

**SLP465b**
CB intrinsic · soma 97.6th · 2,868

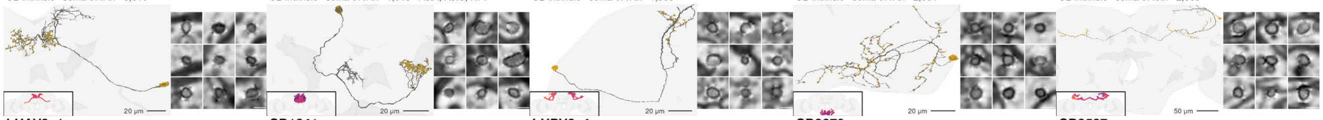


**LHAV3c1**
CB intrinsic · soma 97.6th · 1,206

**CB1341**
CB intrinsic · soma 97.6th · 928

**LHPV2a4**
CB intrinsic · soma 97.6th · 1,176

**CB2879**
CB intrinsic · soma 97.6th · 1,533

**CB3527**
CB intrinsic · soma 97.6th · 1,586

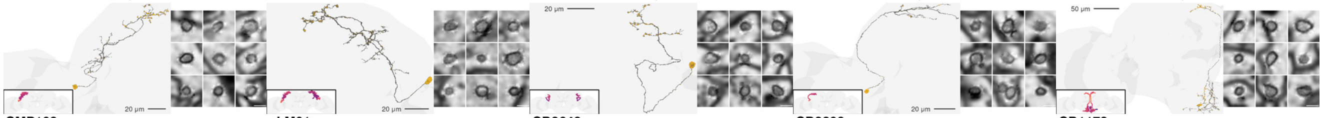


**SMP103**
CB intrinsic · soma 97.6th · 1,310

**cLM01**
vis. centrif. · soma 97.6th · 24,244 · Eh

**CB2648**
CB intrinsic · soma 97.6th · 1,492

**CB2298**
CB intrinsic · soma 97.6th · 2,291

**CB1172**
CB intrinsic · soma 97.6th · 2,026

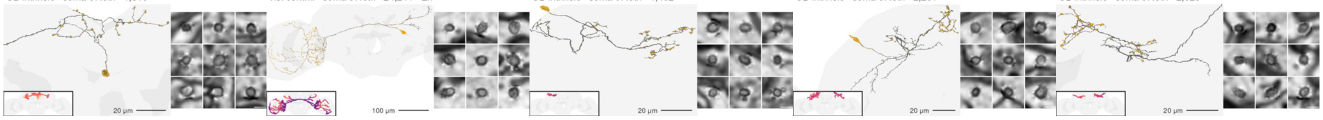

**DNg103** descending · soma 97.5th · 8,527
**OA-VUMa1** CB intrinsic · soma 97.5th · 26,303
**CB1700** CB intrinsic · soma 97.5th · 1,110
**IN02A044** VNC intrinsic · soma 97.5th · 2,152
**CB2377** CB intrinsic · soma 97.5th · 1,719

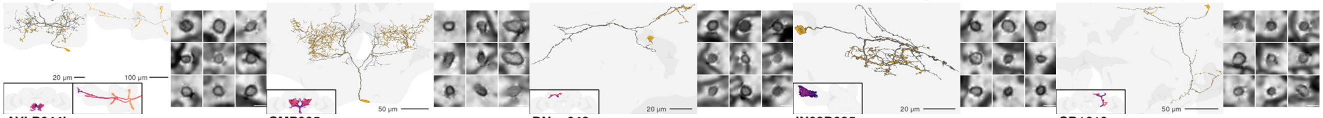


**AVLP044b** CB intrinsic · soma 97.5th · 2,096
**SMP095** CB intrinsic · soma 97.5th · 3,741
**DNpe048** descending · soma 97.5th · 12,268 · CCAP
**IN03B085** VNC intrinsic · soma 97.5th · 1,440
**CB1610** CB intrinsic · soma 97.5th · 2,133

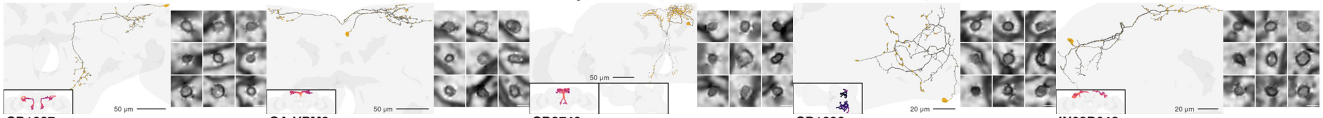


**CB1987** CB intrinsic · soma 97.5th · 1,186
**OA-VPM3** CB intrinsic · soma 97.4th · 16,558
**CB2749** CB intrinsic · soma 97.4th · 1,784
**CB1096** CB intrinsic · soma 97.4th · 2,128
**IN03B043** VNC intrinsic · soma 97.4th · 5,142

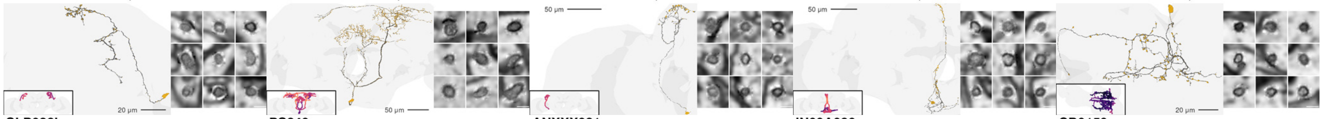


**SLP028b** CB intrinsic · soma 97.4th · 1,730
**PS249** CB intrinsic · soma 97.4th · 3,328
**ANXXX981** ascending · soma 97.4th · 14,776
**IN09A089** VNC intrinsic · soma 97.4th · 1,320
**CB0159** CB intrinsic · soma 97.4th · 5,842

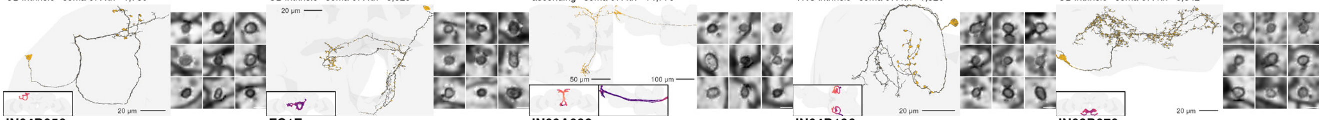


**IN04B056** VNC intrinsic · soma 97.4th · 1,560
**FC1E** CB intrinsic · soma 97.3rd · 769
**IN09A088** VNC intrinsic · soma 97.3rd · 1,338
**IN04B106** VNC intrinsic · soma 97.3rd · 1,190
**IN03B079** VNC intrinsic · soma 97.3rd · 2,579

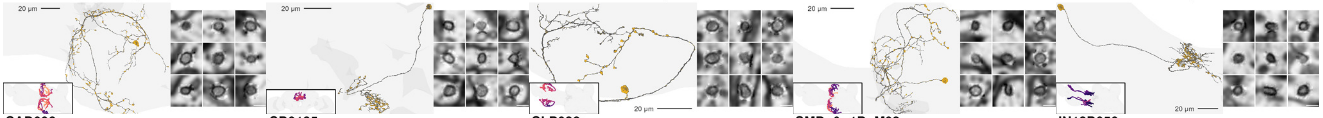


**SAD093** CB intrinsic · soma 97.3rd · 6,712
**CB0135** CB intrinsic · soma 97.3rd · 4,794
**SLP028a** CB intrinsic · soma 97.3rd · 1,402
**SMPp&v1B_M02** CB intrinsic · soma 97.3rd · 19,443
**IN12B059** VNC intrinsic · soma 97.3rd · 1,668

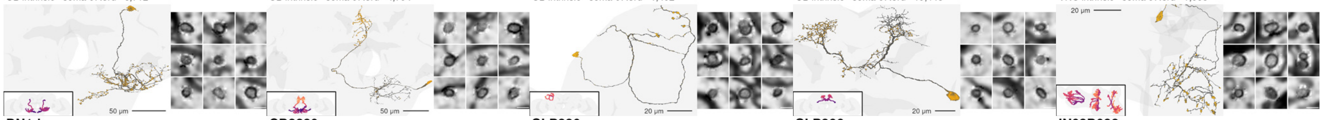


**DN1-l** CB intrinsic · soma 97.2nd · 994
**CB2280** CB intrinsic · soma 97.2nd · 2,565
**SLP380** CB intrinsic · soma 97.2nd · 1,773
**SLP366** CB intrinsic · soma 97.2nd · 2,112
**IN03B088** VNC intrinsic · soma 97.2nd · 1,328

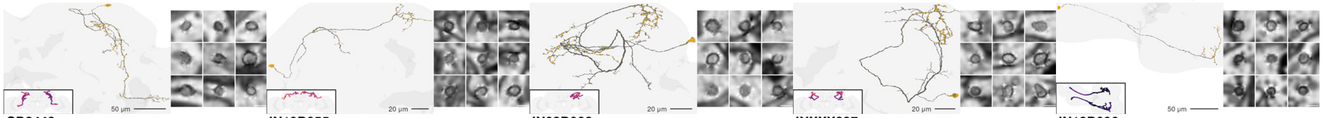


**CB2443** CB intrinsic · soma 97.2nd · 2,301
**IN19B055** VNC intrinsic · soma 97.2nd · 3,292
**IN03B062** VNC intrinsic · soma 97.2nd · 2,928
**INXXX887** VNC intrinsic · soma 97.1st · 8,726
**IN12B090** VNC intrinsic · soma 97.1st · 1,102

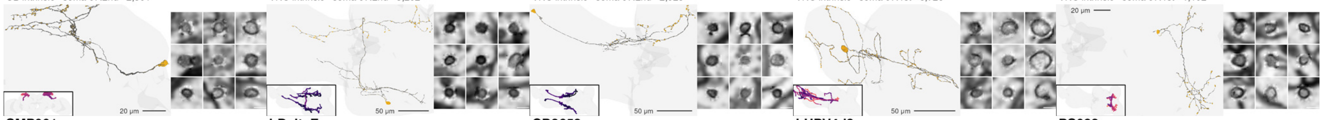


**SMP001** CB intrinsic · soma 97.1st · 18,123 · AstA
**hDeltaE** CB intrinsic · soma 97.1st · 2,135 · Dh44, SIFa, Tk
**CB3653** CB intrinsic · soma 97.1st · 2,573
**LHPV4d3** CB intrinsic · soma 97.1st · 897
**PS082** CB intrinsic · soma 97.1st · 2,654

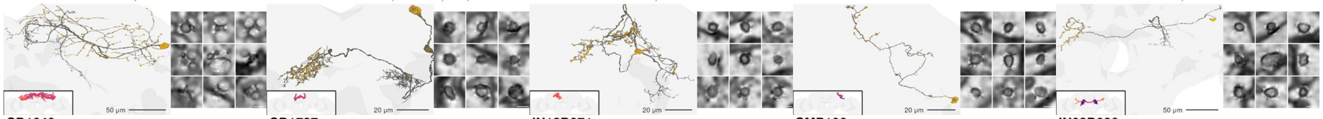


**CB1049** CB intrinsic · soma 97.1st · 1,620
**CB1737** CB intrinsic · soma 97.1st · 1,416
**IN12B071** VNC intrinsic · soma 97th · 936
**SMP106** CB intrinsic · soma 97th · 1,290
**IN03B089** VNC intrinsic · soma 97th · 1,050

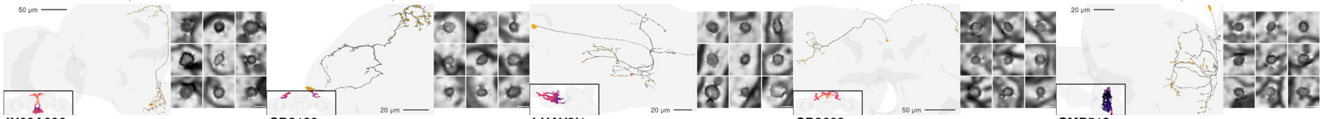


**IN09A090** VNC intrinsic · soma 97th · 925
**CB2139** CB intrinsic · soma 97th · 1,895
**LHAV3j1** CB intrinsic · soma 97th · 3,520
**CB3603** CB intrinsic · soma 97th · 2,367
**SMP513** CB intrinsic · soma 97th · 1,660

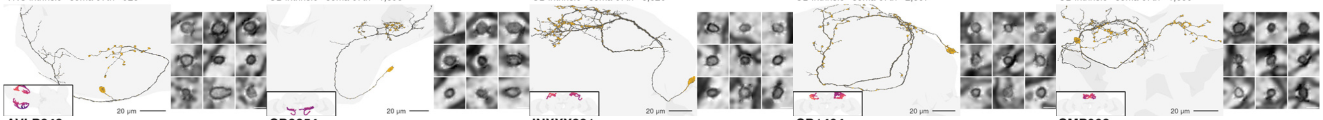


**AVLP343** CB intrinsic · soma 97th · 3,476
**CB3354** CB intrinsic · soma 97th · 1,184
**INXXX381** VNC intrinsic · soma 96.9th · 2,862
**CB1494** CB intrinsic · soma 96.9th · 1,722
**SMP093** CB intrinsic · soma 96.9th · 2,805

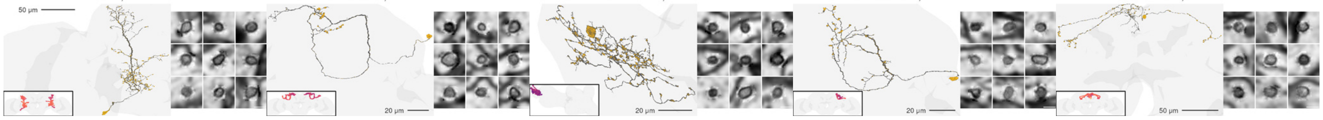

**CB0066**
CB intrinsic · soma 96.9th · 5,210

**INXXX907**
VNC intrinsic · soma 96.9th · 4,971

**CB2628**
CB intrinsic · soma 96.9th · 2,766

**CB1057**
CB intrinsic · soma 96.9th · 3,057

**CB0113**
CB intrinsic · soma 96.9th · 9,094

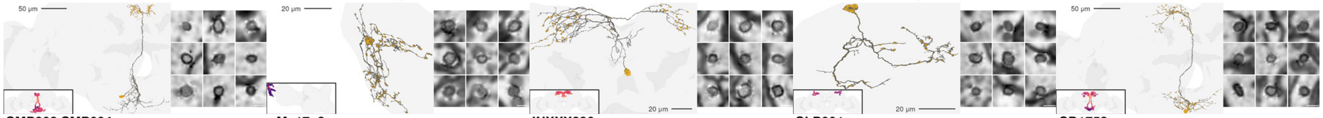


**SMP602,SMP094**
CB intrinsic · soma 96.9th · 4,880

**aMe17a2**
vis. proj. · soma 96.9th · 27,889

**INXXX239**
VNC intrinsic · soma 96.8th · 5,697

**SLP001**
CB intrinsic · soma 96.8th · 2,224

**CB1752**
CB intrinsic · soma 96.8th · 1,094

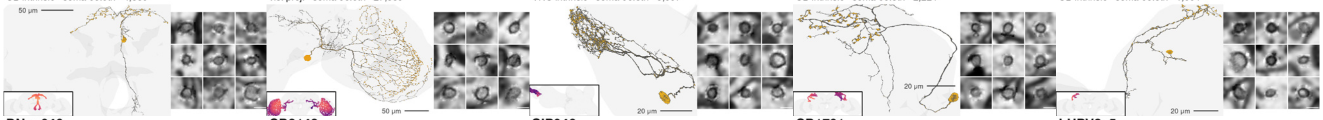


**DNpe046**
descending · soma 96.8th · 3,011

**CB2142**
CB intrinsic · soma 96.8th · 1,824

**SIP046**
CB intrinsic · soma 96.8th · 4,049

**CB1791**
CB intrinsic · soma 96.8th · 1,089

**LHPV2a5**
CB intrinsic · soma 96.8th · 888

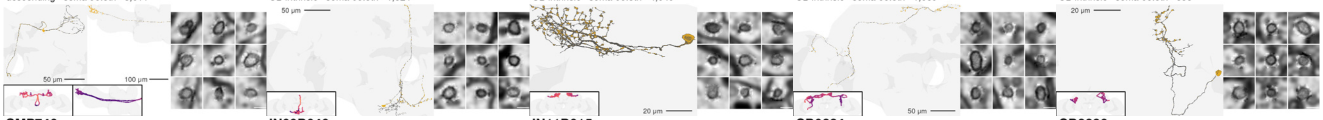


**SMP746**
CB intrinsic · soma 96.8th · 3,314

**IN09B049**
VNC intrinsic · soma 96.8th · 708

**IN11B015**
VNC intrinsic · soma 96.8th · 2,252

**CB0224**
CB intrinsic · soma 96.7th · 1,784

**CB2336**
CB intrinsic · soma 96.7th · 1,251

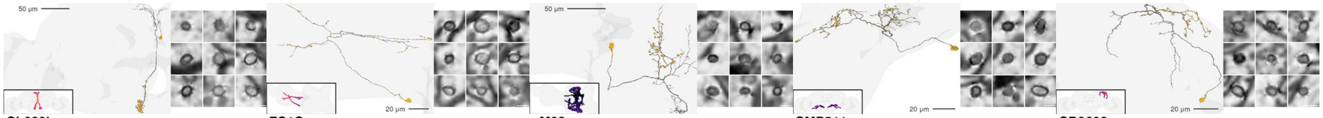


**CL029b**
CB intrinsic · soma 96.7th · 7,132

**FC1C**
CB intrinsic · soma 96.7th · 672

**cM03**
vis. centrif. · soma 96.7th · 20,939 · Eh

**SMP511**
CB intrinsic · soma 96.7th · 1,140

**CB3698**
CB intrinsic · soma 96.7th · 1,657

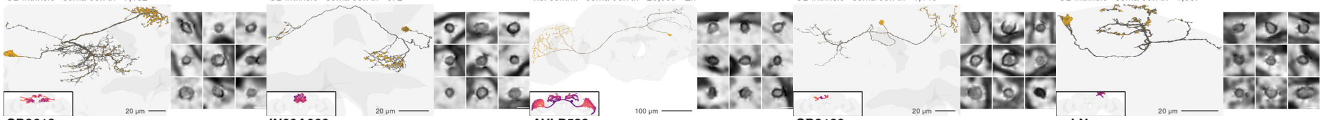


**CB3612**
CB intrinsic · soma 96.7th · 2,002

**IN09A069**
VNC intrinsic · soma 96.7th · 1,440

**AVLP533**
CB intrinsic · soma 96.7th · 4,558

**CB3180**
CB intrinsic · soma 96.7th · 809

**s-LNv**
vis. proj. · soma 96.6th · 4,130 · ITP, Pdf, sNPF

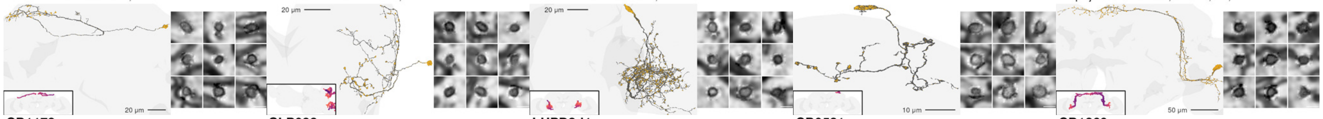


**CB1178**
CB intrinsic · soma 96.6th · 1,655

**SLP083**
CB intrinsic · soma 96.6th · 1,788

**LHPD2d1**
CB intrinsic · soma 96.6th · 3,806

**CB0521**
CB intrinsic · soma 96.6th · 2,676

**CB1369**
CB intrinsic · soma 96.6th · 1,089

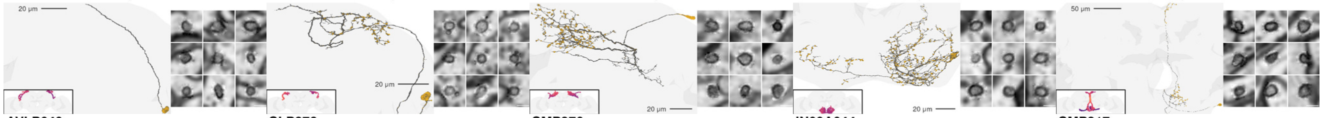


**AVLP049**
CB intrinsic · soma 96.6th · 1,475

**SLP373**
CB intrinsic · soma 96.6th · 5,464

**SMP276**
CB intrinsic · soma 96.6th · 4,228

**IN09A044**
VNC intrinsic · soma 96.6th · 1,910

**SMP217**
CB intrinsic · soma 96.5th · 1,087

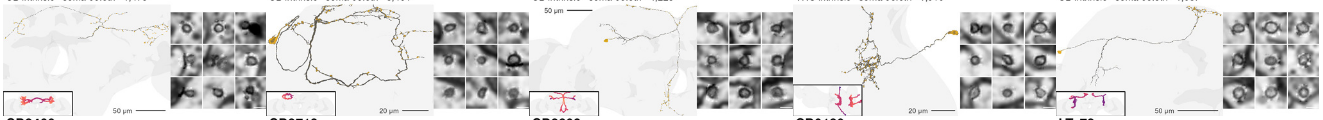


**CB2466**
CB intrinsic · soma 96.5th · 759

**CB3713**
CB intrinsic · soma 96.5th · 2,556

**CB2393**
CB intrinsic · soma 96.5th · 1,808

**CB0130**
CB intrinsic · soma 96.5th · 5,008

**LTe72**
vis. proj. · soma 96.5th · 2,412

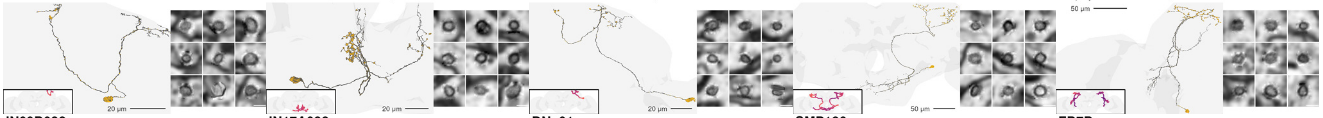


**IN09B022**
VNC intrinsic · soma 96.5th · 3,736

**IN17A083**
VNC intrinsic · soma 96.5th · 2,106

**DNc01**
descending · soma 96.5th · 21,739 · SIFa

**SMP186**
CB intrinsic · soma 96.5th · 4,618

**FB7B**
CB intrinsic · soma 96.4th · 881 · Dh31

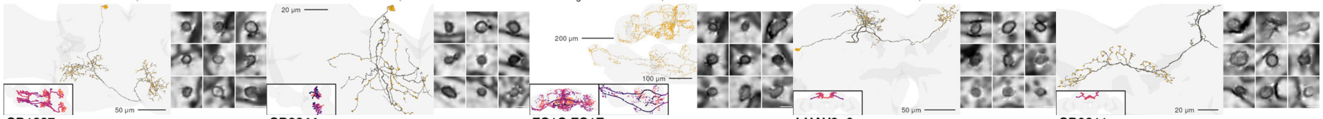


**CB1387**
CB intrinsic · soma 96.4th · 1,193

**CB3344**
CB intrinsic · soma 96.4th · 1,162

**FC1C,FC1E**
CB intrinsic · soma 96.4th · 778

**LHAV3e6**
CB intrinsic · soma 96.4th · 1,652

**CB0311**
CB intrinsic · soma 96.4th · 423

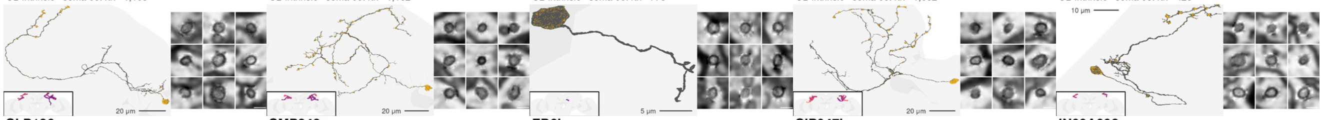


**SLP126**
CB intrinsic · soma 96.4th · 2,973

**SMP248a**
CB intrinsic · soma 96.4th · 1,755

**FB6I**
CB intrinsic · soma 96.4th · 3,483

**SIP047b**
CB intrinsic · soma 96.4th · 1,320

**IN09A092**
VNC intrinsic · soma 96.4th · 980

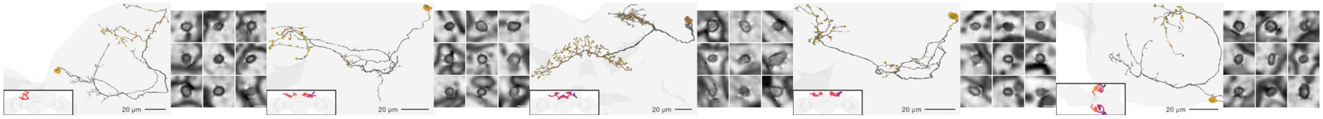

**hDeltaD**
CB intrinsic · soma 96.3rd · 2,466 · Dh44, Tk

**AN_GNG_SAD_6**
ascending · soma 96.3rd · 2,082

**APDN3**
CB intrinsic · soma 96.3rd · 3,127 · AstC, Dh44

**DNge152**
descending · soma 96.3rd · 13,676

**CB3571**
CB intrinsic · soma 96.3rd · 935

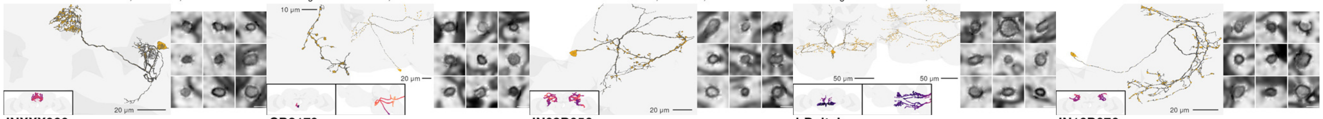


**INXXX960**
VNC intrinsic · soma 96.3rd · 2,338

**CB2179**
CB intrinsic · soma 96.3rd · 2,398

**IN03B056**
VNC intrinsic · soma 96.3rd · 3,196

**hDeltaL**
CB intrinsic · soma 96.3rd · 1,847

**IN16B076**
VNC intrinsic · soma 96.3rd · 1,904

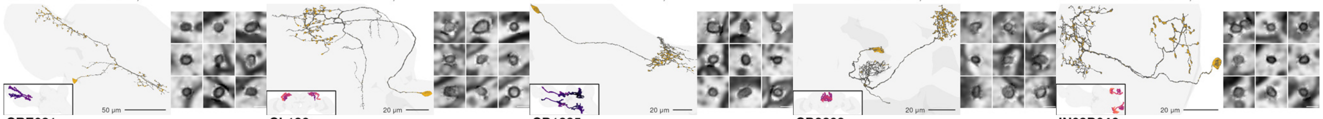


**CRE081**
CB intrinsic · soma 96.3rd · 2,497

**CL126**
CB intrinsic · soma 96.2nd · 4,566

**CB1335**
CB intrinsic · soma 96.2nd · 1,002

**CB2208**
CB intrinsic · soma 96.2nd · 908

**IN03B046**
VNC intrinsic · soma 96.2nd · 3,094

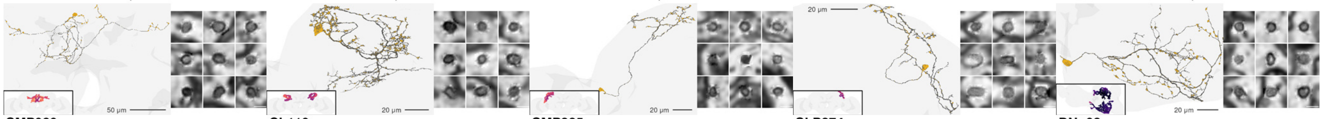


**SMP089**
CB intrinsic · soma 96.2nd · 2,246

**CL110**
CB intrinsic · soma 96.2nd · 8,436

**SMP285**
CB intrinsic · soma 96.2nd · 4,274

**SLP274**
CB intrinsic · soma 96.2nd · 1,193

**DNg93**
descending · soma 96.2nd · 14,011

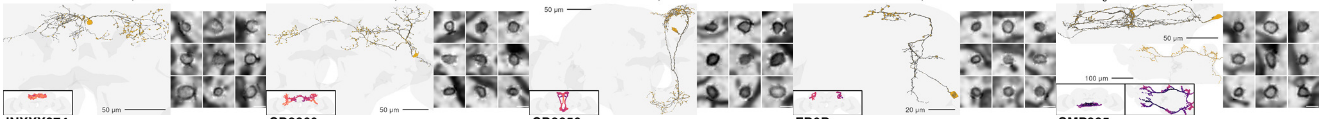


**INXXX374**
VNC intrinsic · soma 96.2nd · 3,461

**CB2360**
CB intrinsic · soma 96.2nd · 1,164

**CB2856**
CB intrinsic · soma 96.1st · 976

**FB9B**
CB intrinsic · soma 96.1st · 500

**SMP335**
CB intrinsic · soma 96.1st · 5,786

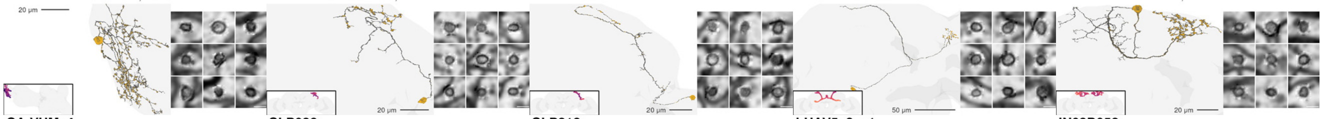


**OA-VUMa4**
CB intrinsic · soma 96.1st · 12,387

**SLP028c**
CB intrinsic · soma 96.1st · 1,110

**SLP212c**
CB intrinsic · soma 96.1st · 5,632

**LHAV5a2_a1**
CB intrinsic · soma 96.1st · 666

**IN03B052**
VNC intrinsic · soma 96.1st · 3,170

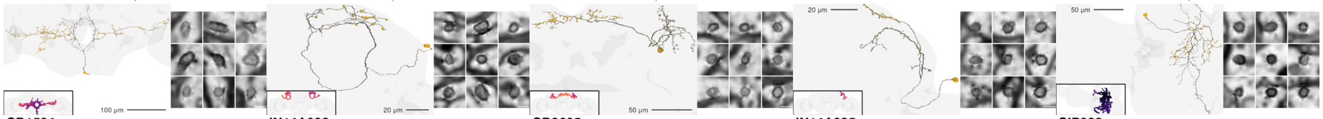


**CB1594**
CB intrinsic · soma 96.1st · 1,594

**IN14A033**
VNC intrinsic · soma 96.1st · 782

**CB3695**
CB intrinsic · soma 96th · 4,992

**IN14A035**
VNC intrinsic · soma 96th · 847

**SIP088**
CB intrinsic · soma 96th · 1,963

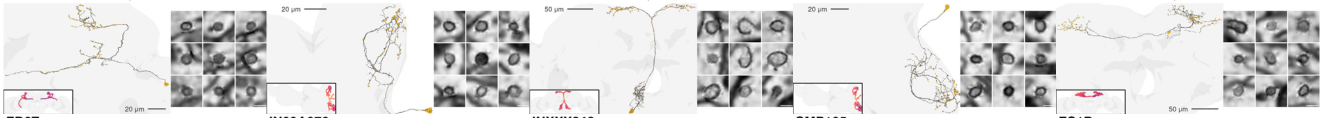


**FB6Z**
CB intrinsic · soma 96th · 3,164

**IN09A079**
VNC intrinsic · soma 96th · 1,029

**INXXX343**
VNC intrinsic · soma 96th · 2,163

**SMP105**
CB intrinsic · soma 96th · 1,336

**FC1B**
CB intrinsic · soma 96th · 754

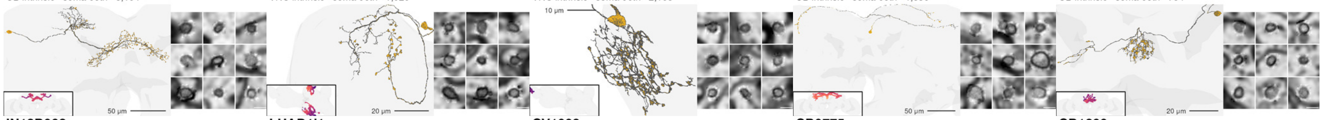


**IN12B062**
VNC intrinsic · soma 96th · 1,390

**LHAD1j1**
CB intrinsic · soma 96th · 2,116

**CV1008**
VNC intrinsic · soma 95.9th · 2,984

**CB0775**
CB intrinsic · soma 95.9th · 2,816

**CB1899**
CB intrinsic · soma 95.9th · 990

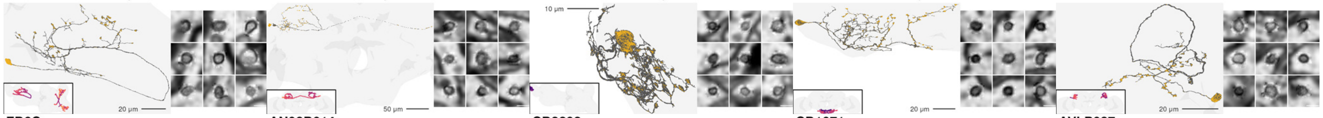


**FB6C**
CB intrinsic · soma 95.9th · 3,057

**AN08B014**
ascending · soma 95.9th · 8,046

**CB2292**
CB intrinsic · soma 95.9th · 926

**CB1071**
CB intrinsic · soma 95.9th · 1,190

**AVLP087**
CB intrinsic · soma 95.9th · 3,512

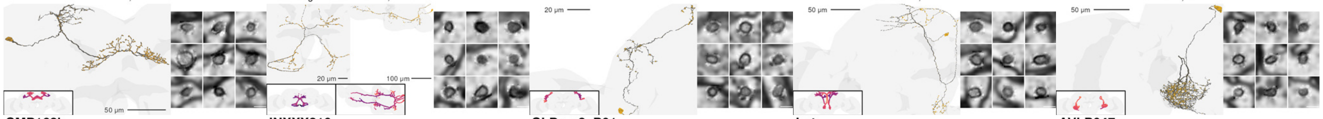


**SMP162b**
CB intrinsic · soma 95.9th · 4,662

**INXXX219**
VNC intrinsic · soma 95.9th · 2,030

**SLPpm3_P01**
CB intrinsic · soma 95.8th · 4,680

**Lat**
vis. centrif. · soma 95.8th · 3,402

**AVLP047**
CB intrinsic · soma 95.8th · 1,407

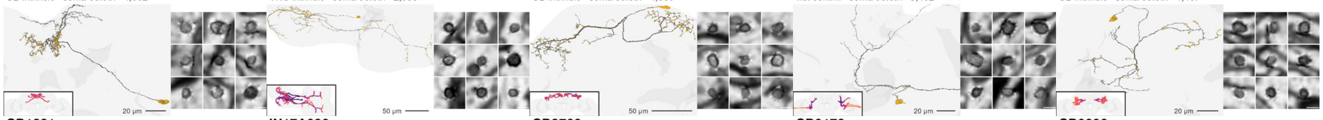


**CB1381**
CB intrinsic · soma 95.8th · 1,558

**IN17A080**
VNC intrinsic · soma 95.8th · 2,366

**CB2766**
CB intrinsic · soma 95.8th · 847

**CB0176**
CB intrinsic · soma 95.8th · 1,922

**CB0996**
CB intrinsic · soma 95.8th · 675

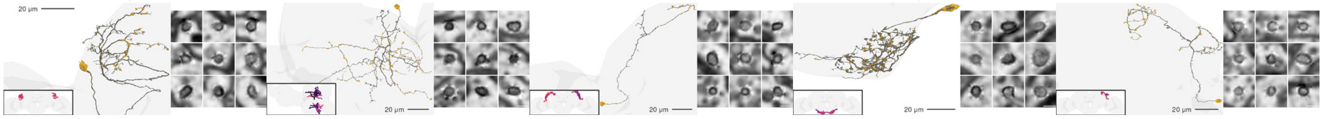

**LHPV4l1**
CB intrinsic · soma 95.8th · 1,854

**SMP252**
CB intrinsic · soma 95.8th · 4,937

**CB0937**
CB intrinsic · soma 95.7th · 1,648

**CB3781**
CB intrinsic · soma 95.7th · 3,358

**SMP168**
CB intrinsic · soma 95.7th · 7,669

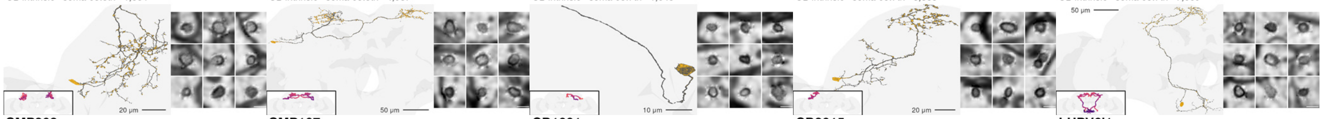


**SMP202**
CB intrinsic · soma 95.7th · 2,225 · AstA

**SMP107**
CB intrinsic · soma 95.7th · 1,062

**CB1991**
CB intrinsic · soma 95.7th · 1,062

**CB2915**
CB intrinsic · soma 95.7th · 1,018

**LHPV6l1**
CB intrinsic · soma 95.7th · 1,157

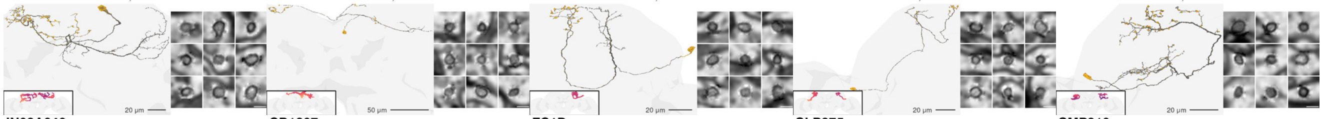


**IN08A049**
VNC intrinsic · soma 95.7th · 2,324

**CB1307**
CB intrinsic · soma 95.7th · 1,293

**FC1D**
CB intrinsic · soma 95.6th · 666

**SLP375**
CB intrinsic · soma 95.6th · 2,288

**SMP210**
CB intrinsic · soma 95.6th · 1,238

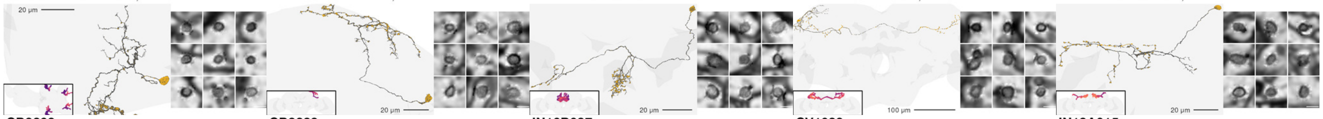


**CB3293**
CB intrinsic · soma 95.6th · 1,036

**CB3223**
CB intrinsic · soma 95.6th · 685

**IN16B037**
VNC intrinsic · soma 95.6th · 3,974

**CV1038**
VNC intrinsic · soma 95.6th · 3,233

**IN13A015**
VNC intrinsic · soma 95.6th · 5,632

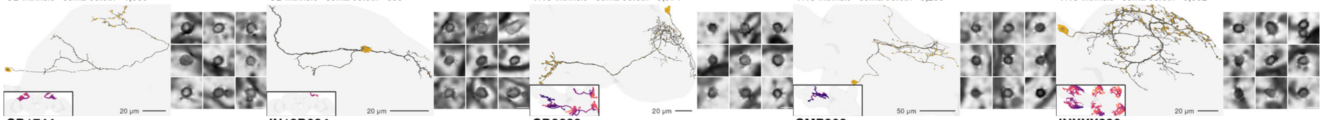


**CB1744**
CB intrinsic · soma 95.6th · 1,625

**IN12B084**
VNC intrinsic · soma 95.6th · 901

**CB2238**
CB intrinsic · soma 95.6th · 1,499

**SMP203**
CB intrinsic · soma 95.5th · 3,401

**INXXX339**
VNC intrinsic · soma 95.5th · 2,564

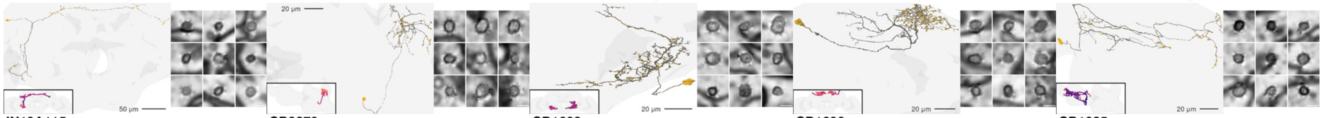


**IN19A115**
VNC intrinsic · soma 95.5th · 936

**CB3270**
CB intrinsic · soma 95.5th · 1,632

**CB1608**
CB intrinsic · soma 95.5th · 1,071

**CB1696**
CB intrinsic · soma 95.5th · 1,152

**CB1925**
CB intrinsic · soma 95.5th · 916

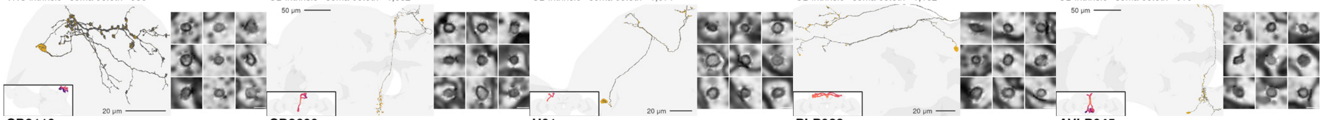


**CB3119**
CB intrinsic · soma 95.5th · 1,452

**CB2600**
CB intrinsic · soma 95.5th · 1,261

**H01**
CB intrinsic · soma 95.5th · 4,982

**PLP028**
CB intrinsic · soma 95.5th · 1,122

**AVLP045**
CB intrinsic · soma 95.4th · 1,725

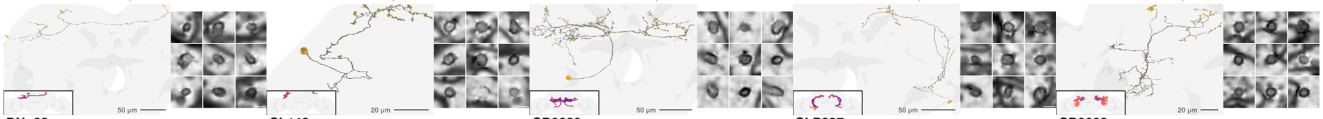


**DNg33**
descending · soma 95.4th · 5,702

**CL142**
CB intrinsic · soma 95.4th · 1,201

**CB0939**
CB intrinsic · soma 95.4th · 635

**SLP287**
CB intrinsic · soma 95.4th · 588

**CB0993**
CB intrinsic · soma 95.4th · 2,320

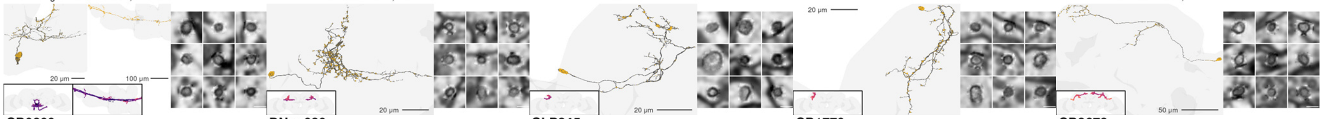


**CB0809**
CB intrinsic · soma 95.4th · 2,606

**DNpe030**
descending · soma 95.4th · 6,220

**SLP345**
CB intrinsic · soma 95.4th · 712

**CB1770**
CB intrinsic · soma 95.4th · 868

**CB3678**
CB intrinsic · soma 95.4th · 1,429

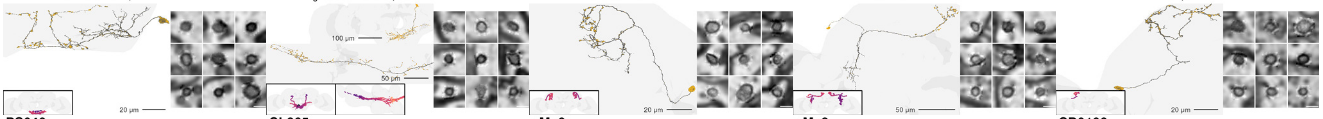


**PS046**
CB intrinsic · soma 95.3rd · 6,701

**CL265**
CB intrinsic · soma 95.3rd · 6,854

**aMe6a**
vis. proj. · soma 95.3rd · 4,045

**aMe8**
vis. proj. · soma 95.3rd · 1,678

**CB0106**
CB intrinsic · soma 95.3rd · 2,957

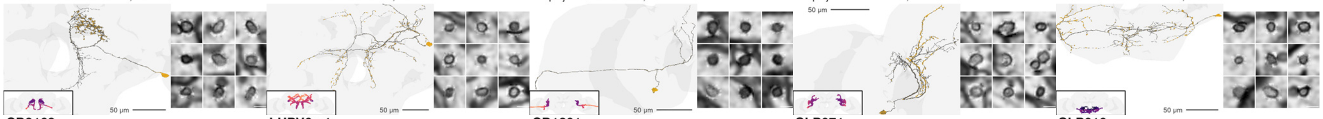


**CB3168**
CB intrinsic · soma 95.3rd · 1,717

**LHPV6m1**
CB intrinsic · soma 95.3rd · 4,304

**CB1201**
CB intrinsic · soma 95.3rd · 1,064

**SLP071**
CB intrinsic · soma 95.3rd · 2,452

**SLP019**
CB intrinsic · soma 95.3rd · 1,667

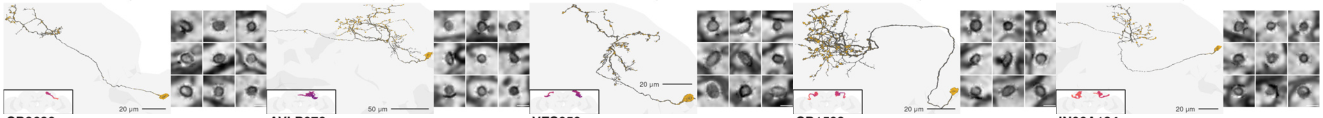


**CB3686**
CB intrinsic · soma 95.3rd · 1,438

**AVLP076**
CB intrinsic · soma 95.2nd · 7,637

**VES050**
CB intrinsic · soma 95.2nd · 1,886

**CB1593**
CB intrinsic · soma 95.2nd · 962

**IN06A134**
VNC intrinsic · soma 95.2nd · 1,595

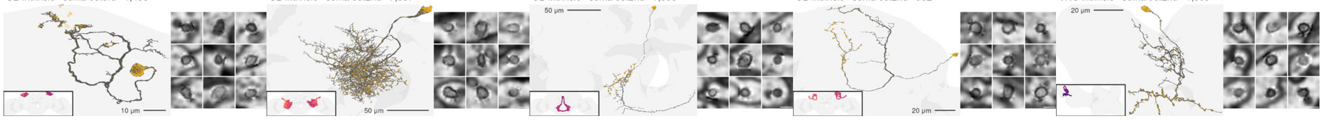

**CB1279**
CB intrinsic · soma 95.2nd · 986

**AN05B058**
ascending · soma 95.2nd · 1,412

**VES046**
CB intrinsic · soma 95.2nd · 3,792

**IN06A051**
VNC intrinsic · soma 95.2nd · 2,151

**IN17A077**
VNC intrinsic · soma 95.2nd · 2,810

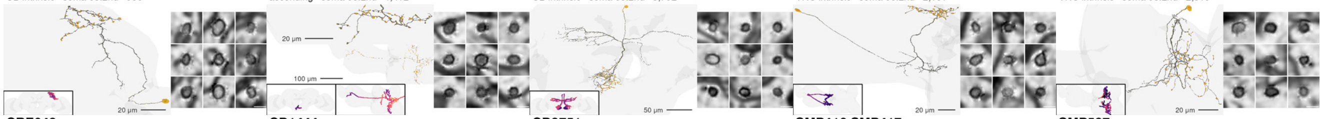


**CRE048**
CB intrinsic · soma 95.1st · 3,430

**CB1444**
CB intrinsic · soma 95.1st · 16,984

**CB3751**
CB intrinsic · soma 95.1st · 1,083

**SMP416,SMP417**
CB intrinsic · soma 95.1st · 1,188

**SMP537**
CB intrinsic · soma 95.1st · 2,920

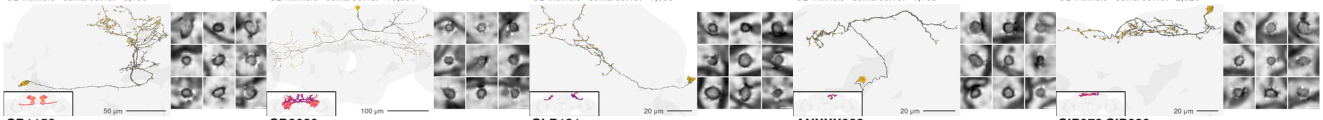


**CB1156**
CB intrinsic · soma 95.1st · 892

**CB2029**
CB intrinsic · soma 95.1st · 792

**SLP131**
CB intrinsic · soma 95.1st · 4,926

**ANXXX982**
ascending · soma 95.1st · 9,645

**SIP078,SIP080**
CB intrinsic · soma 95.1st · 1,257

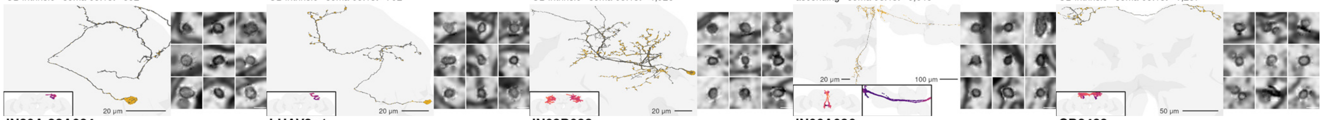


**IN20A.22A084**
VNC intrinsic · soma 95.1st · 1,004

**LHAV2p1**
CB intrinsic · soma 95th · 4,190

**IN03B083**
VNC intrinsic · soma 95th · 1,252

**IN06A036**
VNC intrinsic · soma 95th · 2,079

**CB2423**
CB intrinsic · soma 95th · 552

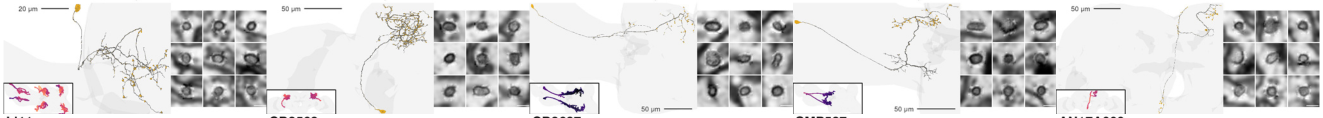


**Li11**
OL intrinsic · soma 95th · 575

**CB2563**
CB intrinsic · soma 95th · 1,655

**CB3637**
CB intrinsic · soma 95th · 2,159

**SMP527**
CB intrinsic · soma 95th · 17,344

**AN17A009**
ascending · soma 95th · 4,442

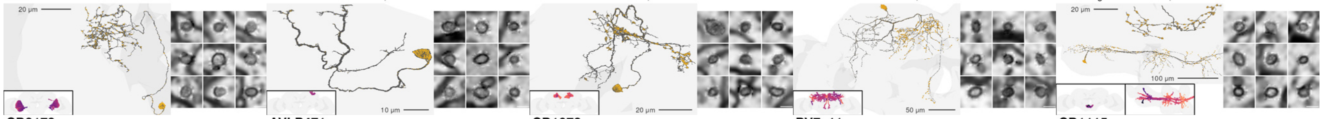


**CB3173**
CB intrinsic · soma 95th · 1,404

**AVLP471**
CB intrinsic · soma 95th · 1,018

**CB1972**
CB intrinsic · soma 94.9th · 675

**PV7c11**
CB intrinsic · soma 94.9th · 4,432 · AstA, AstC, Dh31, Dh44

**CB1115**
CB intrinsic · soma 94.9th · 867

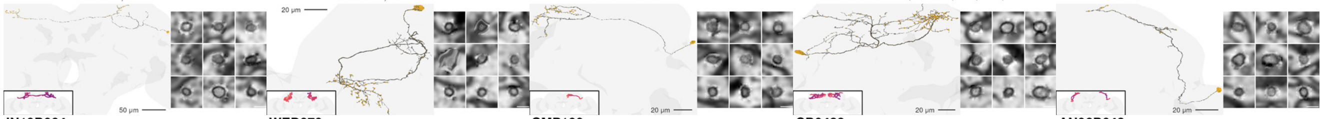


**IN19B064**
VNC intrinsic · soma 94.9th · 1,568

**WED070**
CB intrinsic · soma 94.9th · 3,435

**SMP190**
CB intrinsic · soma 94.9th · 4,656

**CB0438**
CB intrinsic · soma 94.9th · 3,412

**AN06B048**
ascending · soma 94.9th · 3,209

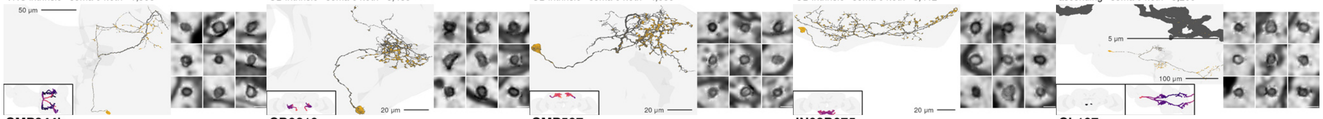


**SMP344b**
CB intrinsic · soma 94.9th · 1,642

**CB0219**
CB intrinsic · soma 94.8th · 5,054

**SMP597**
CB intrinsic · soma 94.8th · 3,317

**IN03B075**
VNC intrinsic · soma 94.8th · 1,854

**CL107**
CB intrinsic · soma 94.8th · 6,102

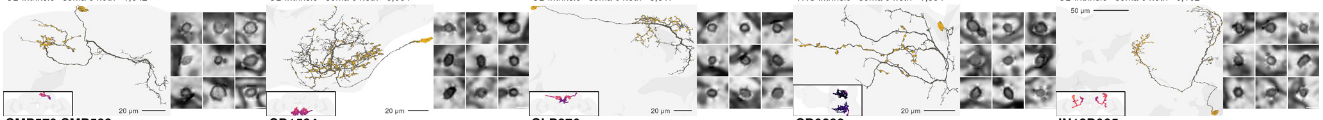


**SMP579,SMP583**
CB intrinsic · soma 94.8th · 3,014

**CB1534**
CB intrinsic · soma 94.8th · 1,550

**SLP270**
CB intrinsic · soma 94.8th · 2,358

**CB0232**
CB intrinsic · soma 94.8th · 6,236

**IN12B065**
VNC intrinsic · soma 94.8th · 1,048

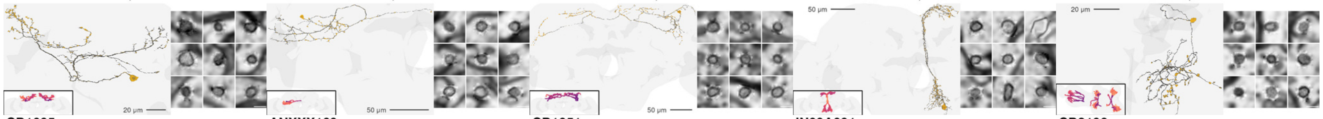


**CB1095**
CB intrinsic · soma 94.8th · 1,894

**ANXXX169**
ascending · soma 94.7th · 6,170

**CB1951**
CB intrinsic · soma 94.7th · 1,452

**IN09A091**
VNC intrinsic · soma 94.7th · 1,566

**CB2196**
CB intrinsic · soma 94.7th · 2,230

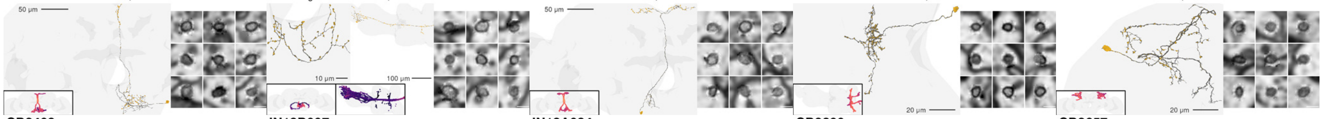


**CB2403**
CB intrinsic · soma 94.7th · 3,180

**IN13B007**
VNC intrinsic · soma 94.7th · 4,038

**IN12A024**
VNC intrinsic · soma 94.7th · 3,466

**CB3290**
CB intrinsic · soma 94.7th · 1,181

**CB2657**
CB intrinsic · soma 94.7th · 990

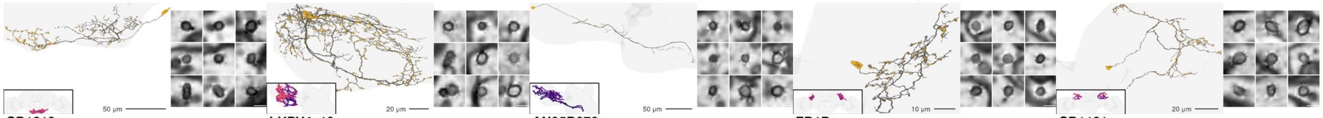


**CB1212**
CB intrinsic · soma 94.7th · 1,536

**LHPV4a10**
CB intrinsic · soma 94.7th · 638

**AN05B076**
ascending · soma 94.6th · 2,522

**FB1B**
CB intrinsic · soma 94.6th · 1,792

**CB1181**
CB intrinsic · soma 94.6th · 995

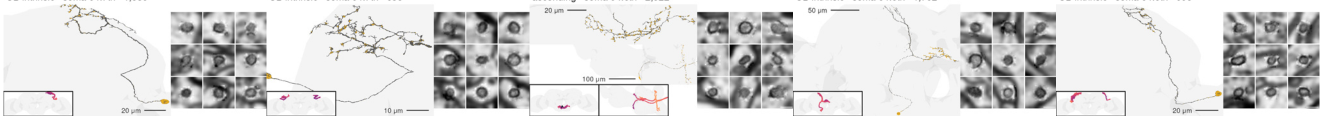

**SMP193a**
CB intrinsic · soma 94.6th · 2,063

**FC1A**
CB intrinsic · soma 94.6th · 673

**CB2854**
CB intrinsic · soma 94.6th · 598

**CRE025**
CB intrinsic · soma 94.6th · 3,594

**CB1567**
CB intrinsic · soma 94.6th · 1,560

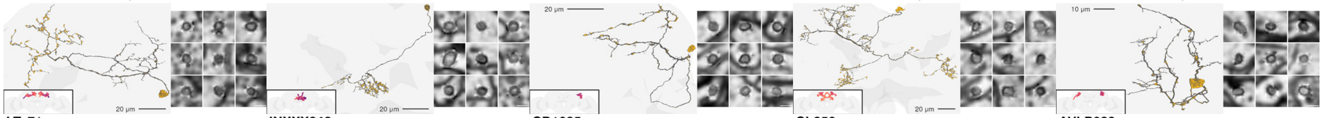


**LTe71**
vis. proj. · soma 94.6th · 2,924 · AstC, Dh44

**INXXX842**
VNC intrinsic · soma 94.6th · 1,449

**CB1035**
CB intrinsic · soma 94.5th · 802

**CL256**
CB intrinsic · soma 94.5th · 3,072

**AVLP022**
CB intrinsic · soma 94.5th · 1,135

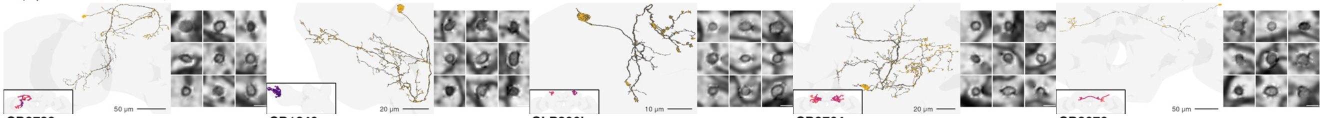


**CB2738**
CB intrinsic · soma 94.5th · 850

**CB1249**
CB intrinsic · soma 94.5th · 698

**SLP300b**
CB intrinsic · soma 94.5th · 628

**CB3764**
CB intrinsic · soma 94.5th · 975

**CB2076**
CB intrinsic · soma 94.5th · 1,267

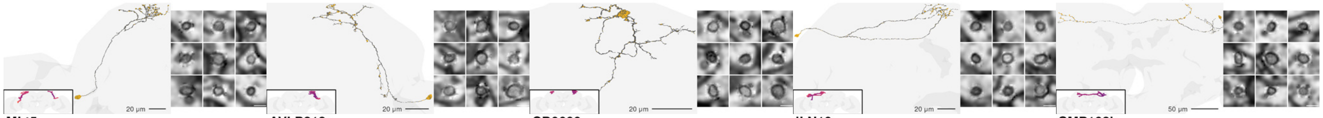


**MLt5**
OL intrinsic · soma 94.5th · 747 · AstC

**AVLP218a**
CB intrinsic · soma 94.5th · 1,728

**CB0099**
CB intrinsic · soma 94.4th · 4,804

**ILN10**
CB intrinsic · soma 94.4th · 2,320

**SMP193b**
CB intrinsic · soma 94.4th · 1,794

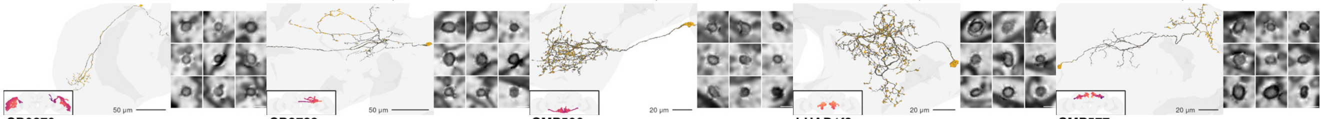


**CB0270**
CB intrinsic · soma 94.4th · 962

**CB3723**
CB intrinsic · soma 94.4th · 971

**SMP596**
CB intrinsic · soma 94.4th · 2,128

**LHAD1f3a**
CB intrinsic · soma 94.4th · 739

**SMP577**
CB intrinsic · soma 94.4th · 7,048

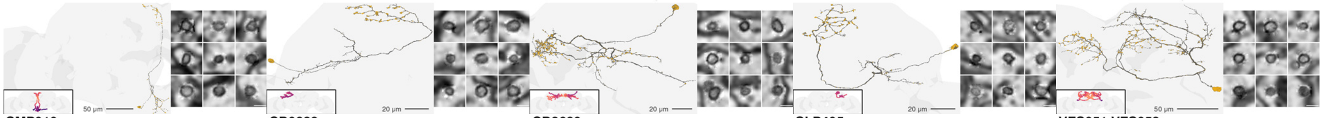


**SMP010**
CB intrinsic · soma 94.4th · 3,556

**CB0828**
CB intrinsic · soma 94.4th · 1,123

**CB2689**
CB intrinsic · soma 94.4th · 1,062

**SLP405**
CB intrinsic · soma 94.3rd · 1,722

**VES051,VES052**
CB intrinsic · soma 94.3rd · 1,563

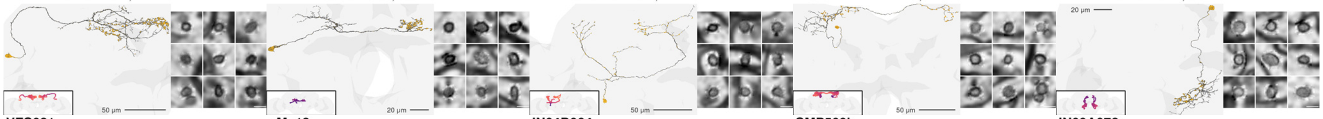


**VES021**
CB intrinsic · soma 94.3rd · 2,278

**aMe13**
vis. proj. · soma 94.3rd · 4,846 · FMRFa

**IN04B064**
VNC intrinsic · soma 94.3rd · 1,330

**SMP509b**
CB intrinsic · soma 94.3rd · 1,843

**IN09A072**
VNC intrinsic · soma 94.3rd · 1,182

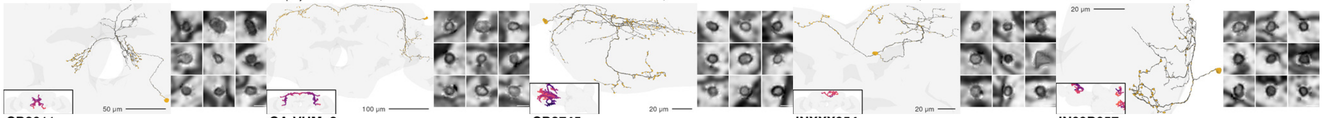


**CB2911**
CB intrinsic · soma 94.3rd · 893

**OA-VUMa2**
CB intrinsic · soma 94.3rd · 10,587

**CB2745**
CB intrinsic · soma 94.3rd · 1,573

**INXXX954**
VNC intrinsic · soma 94.2nd · 2,334

**IN09B057**
VNC intrinsic · soma 94.2nd · 444

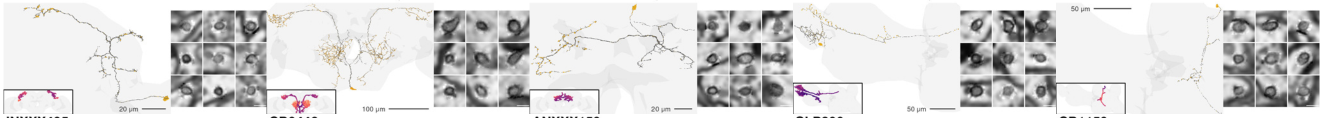


**INXXX405**
VNC intrinsic · soma 94.2nd · 2,130

**CB0446**
CB intrinsic · soma 94.2nd · 3,492

**ANXXX150**
ascending · soma 94.2nd · 7,086

**SLP300a**
CB intrinsic · soma 94.2nd · 737

**CB1150**
CB intrinsic · soma 94.2nd · 1,278

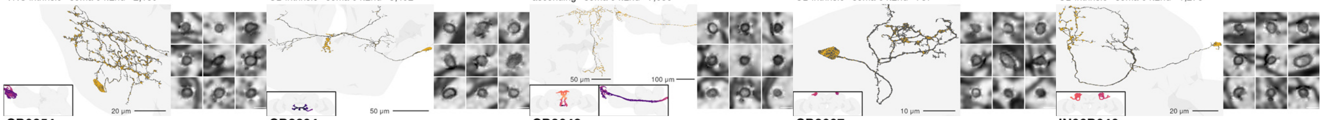


**CB0354**
CB intrinsic · soma 94.2nd · 6,330

**CB2894**
CB intrinsic · soma 94.2nd · 711

**CB3048**
CB intrinsic · soma 94.2nd · 859

**CB2007**
CB intrinsic · soma 94.2nd · 834

**IN06B040**
VNC intrinsic · soma 94.1st · 2,478

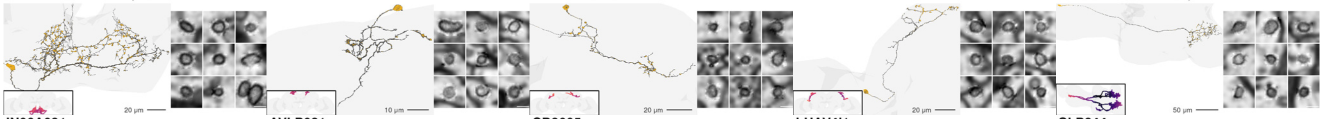


**IN06A031**
VNC intrinsic · soma 94.1st · 1,985

**AVLP021**
CB intrinsic · soma 94.1st · 2,254

**CB3005**
CB intrinsic · soma 94.1st · 1,502

**LHAV4l1**
CB intrinsic · soma 94.1st · 1,588

**SLP244**
CB intrinsic · soma 94.1st · 2,488

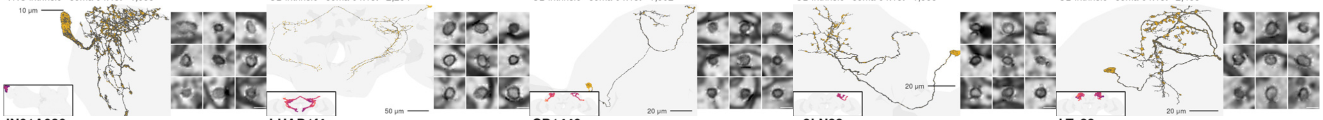


**IN01A029**
VNC intrinsic · soma 94.1st · 2,889

**LHAD1f4a**
CB intrinsic · soma 94.1st · 1,010

**CB1449**
CB intrinsic · soma 94.1st · 1,151

**v2LN32**
CB intrinsic · soma 94.1st · 1,323

**LTe23**
vis. proj. · soma 94th · 1,924

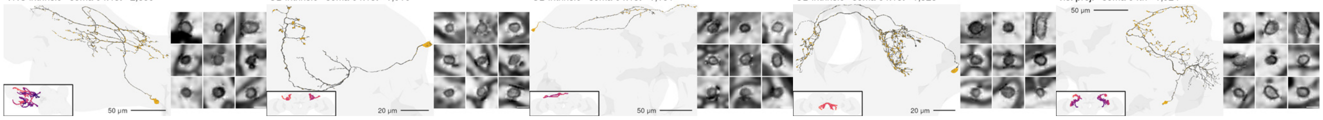

**CB0509**
CB intrinsic · soma 94th · 3,637

**CB1646**
CB intrinsic · soma 94th · 750

**PLP215**
CB intrinsic · soma 94th · 1,094

**AVLP290b**
CB intrinsic · soma 94th · 2,038

**IN14A031**
VNC intrinsic · soma 94th · 788

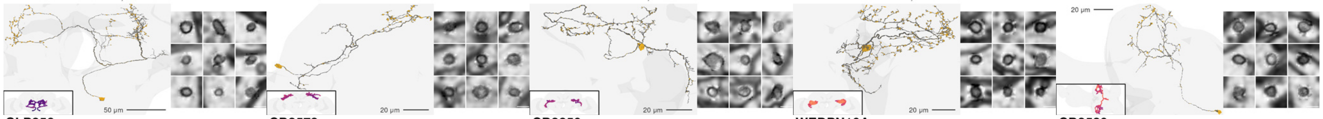


**SLP358**
CB intrinsic · soma 94th · 1,514

**CB2573**
CB intrinsic · soma 94th · 2,332

**CB2850**
CB intrinsic · soma 94th · 712

**WEDPN10A**
CB intrinsic · soma 94th · 2,908

**CB2520**
CB intrinsic · soma 94th · 2,435

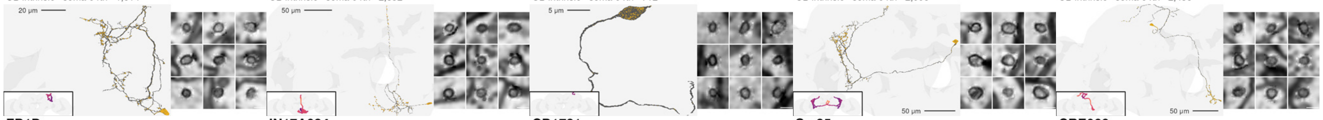


**FB1D**
CB intrinsic · soma 93.9th · 1,334 · Mip

**IN17A084**
VNC intrinsic · soma 93.9th · 1,815

**CB1781**
CB intrinsic · soma 93.9th · 1,447

**Sm35**
OL intrinsic · soma 93.9th · 2,388

**CRE066**
CB intrinsic · soma 93.9th · 1,560

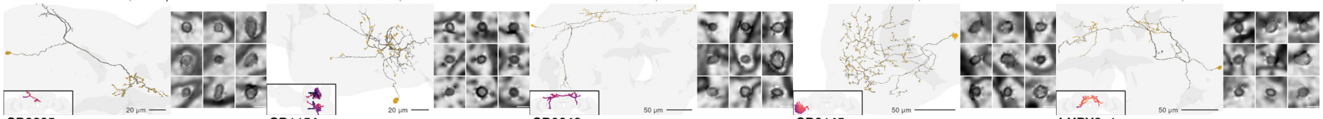


**CB3285**
CB intrinsic · soma 93.9th · 1,735

**CB1154**
CB intrinsic · soma 93.9th · 858

**CB0342**
CB intrinsic · soma 93.9th · 827

**CB2145**
CB intrinsic · soma 93.9th · 783

**LHPV8a1**
CB intrinsic · soma 93.9th · 3,230

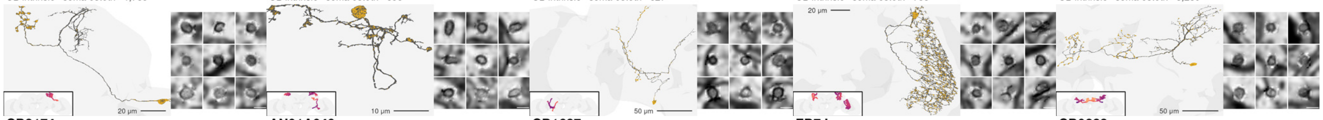


**CB3174**
CB intrinsic · soma 93.8th · 742

**AN01A049**
ascending · soma 93.8th · 2,550

**CB1687**
CB intrinsic · soma 93.8th · 854

**FB7J**
CB intrinsic · soma 93.8th · 2,134 · Dh44

**CB0823**
CB intrinsic · soma 93.8th · 7,065

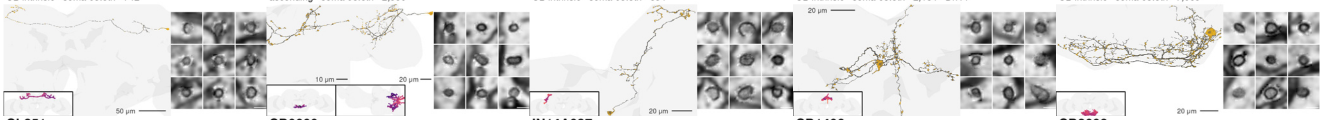


**CL251**
CB intrinsic · soma 93.8th · 1,874

**CB0999**
CB intrinsic · soma 93.8th · 830

**IN14A037**
VNC intrinsic · soma 93.8th · 736

**CB1406**
CB intrinsic · soma 93.8th · 478

**CB2098**
CB intrinsic · soma 93.8th · 604

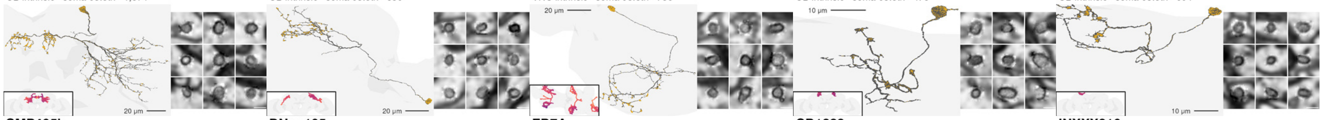


**SMP495b**
CB intrinsic · soma 93.7th · 1,110

**DNge105**
descending · soma 93.7th · 2,232

**FB7A**
CB intrinsic · soma 93.7th · 2,404

**CB1223**
CB intrinsic · soma 93.7th · 1,210

**INXXX810**
VNC intrinsic · soma 93.7th · 2,758

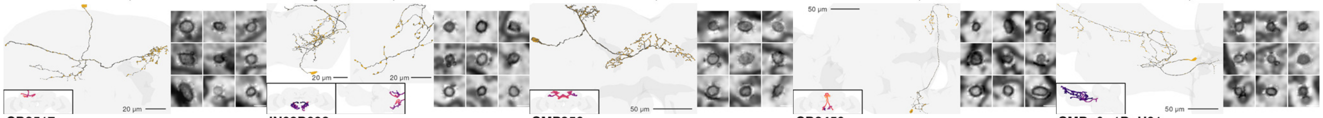


**CB2517**
CB intrinsic · soma 93.7th · 506

**IN03B093**
VNC intrinsic · soma 93.7th · 988

**SMP356**
CB intrinsic · soma 93.7th · 688

**CB2450**
CB intrinsic · soma 93.7th · 1,423

**SMPp&v1B_H01**
CB intrinsic · soma 93.7th · 16,442

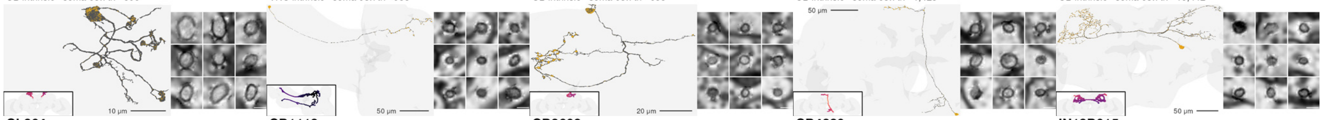


**CL364**
CB intrinsic · soma 93.7th · 1,236

**CB1113**
CB intrinsic · soma 93.6th · 1,026

**CB3608**
CB intrinsic · soma 93.6th · 1,142

**CB4229**
CB intrinsic · soma 93.6th · 1,181

**IN13B015**
VNC intrinsic · soma 93.6th · 1,666

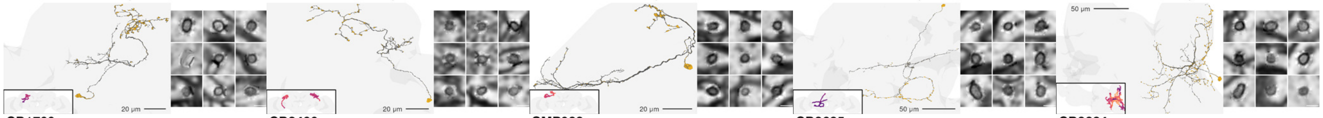


**CB1709**
CB intrinsic · soma 93.6th · 1,570

**CB2490**
CB intrinsic · soma 93.6th · 1,439

**SMP033**
CB intrinsic · soma 93.6th · 1,968

**CB2685**
CB intrinsic · soma 93.6th · 531

**CB3884**
CB intrinsic · soma 93.6th · 3,124

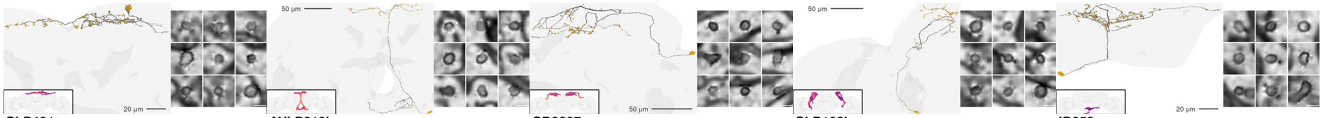


**SLP421**
CB intrinsic · soma 93.6th · 1,482

**AVLP219b**
CB intrinsic · soma 93.6th · 1,828

**CB2297**
CB intrinsic · soma 93.5th · 711

**SLP162b**
CB intrinsic · soma 93.5th · 1,340

**IB058**
CB intrinsic · soma 93.5th · 1,534

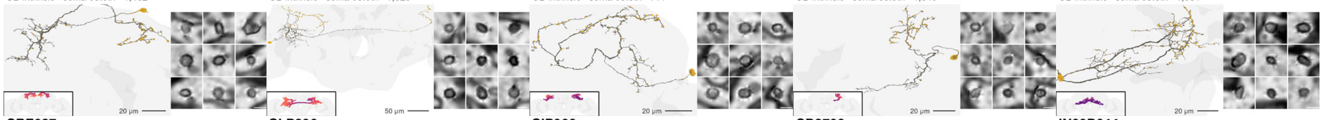


**CRE027**
CB intrinsic · soma 93.5th · 2,066

**SLP396**
CB intrinsic · soma 93.5th · 900

**SIP066**
CB intrinsic · soma 93.5th · 1,915

**CB2706**
CB intrinsic · soma 93.5th · 1,629

**IN09B044**
VNC intrinsic · soma 93.5th · 1,106

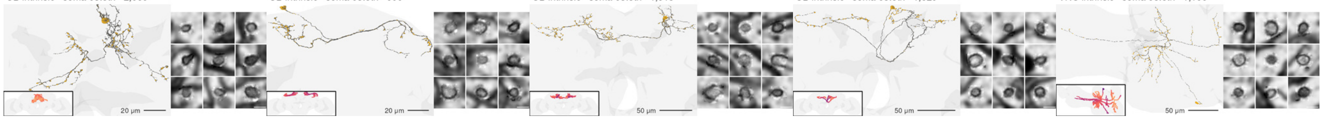

**SLP344**
CB intrinsic · soma 93.5th · 779

**SMP588**
CB intrinsic · soma 93.5th · 9,753 · Eh

**CB3676**
CB intrinsic · soma 93.4th · 1,410

**CB1011**
CB intrinsic · soma 93.4th · 724

**CB3548**
CB intrinsic · soma 93.4th · 767

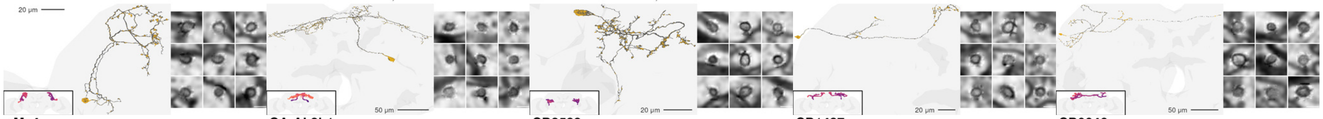


**aMe4**
vis. proj. · soma 93.4th · 3,469

**OA-AL2b1**
vis. centrif. · soma 93.4th · 26,998

**CB2588**
CB intrinsic · soma 93.4th · 1,319

**CB1437**
CB intrinsic · soma 93.4th · 1,132

**CB0946**
CB intrinsic · soma 93.4th · 830

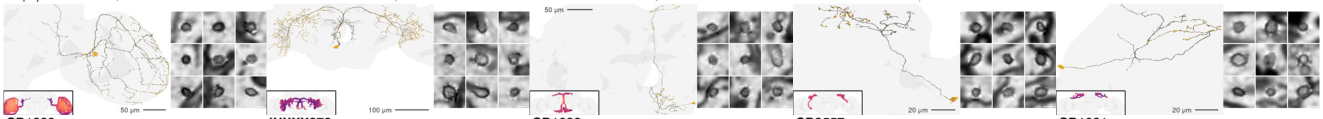


**CB1333**
CB intrinsic · soma 93.4th · 595

**INXXX273**
VNC intrinsic · soma 93.4th · 2,418

**CB1032**
CB intrinsic · soma 93.3rd · 836

**CB3557**
CB intrinsic · soma 93.3rd · 1,496

**CB1981**
CB intrinsic · soma 93.3rd · 596

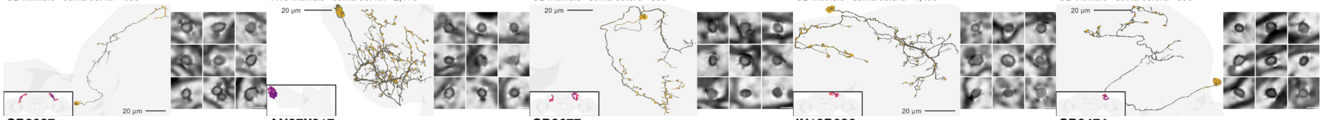


**CB2927**
CB intrinsic · soma 93.3rd · 858

**AN27X017**
ascending · soma 93.3rd · 5,416

**CB2677**
CB intrinsic · soma 93.3rd · 314

**IN18B026**
VNC intrinsic · soma 93.3rd · 2,444

**CB3474**
CB intrinsic · soma 93.3rd · 784

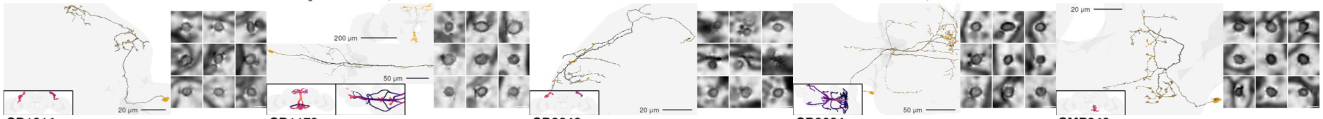


**CB1914**
CB intrinsic · soma 93.2nd · 2,338

**CB1179**
CB intrinsic · soma 93.2nd · 1,726

**CB2342**
CB intrinsic · soma 93.2nd · 1,285

**CB3084**
CB intrinsic · soma 93.2nd · 1,067

**SMP249**
CB intrinsic · soma 93.2nd · 1,640

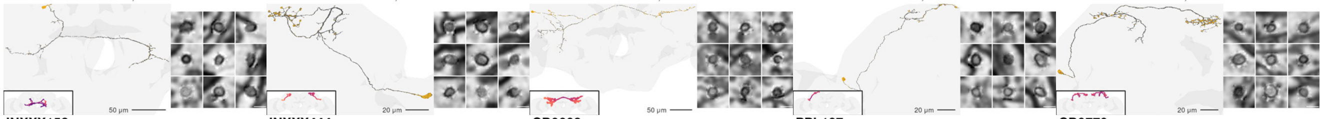


**INXXX158**
VNC intrinsic · soma 93.2nd · 4,280

**INXXX444**
VNC intrinsic · soma 93.2nd · 3,810

**CB0008**
CB intrinsic · soma 93.2nd · 2,196

**PPL107**
CB intrinsic · soma 93.2nd · 5,034

**CB0770**
CB intrinsic · soma 93.2nd · 928

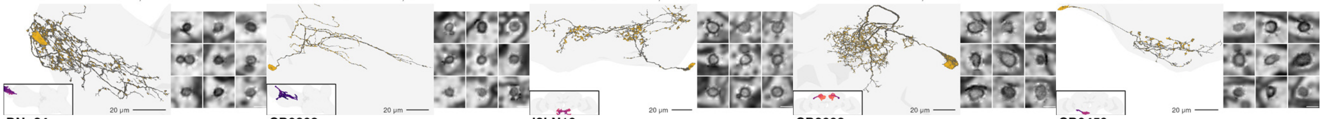


**DNp24**
descending · soma 93.1st · 4,034

**CB0302**
CB intrinsic · soma 93.1st · 1,662

**l2LN19**
CB intrinsic · soma 93.1st · 816

**CB2992**
CB intrinsic · soma 93.1st · 1,410

**CB0459**
CB intrinsic · soma 93.1st · 1,682

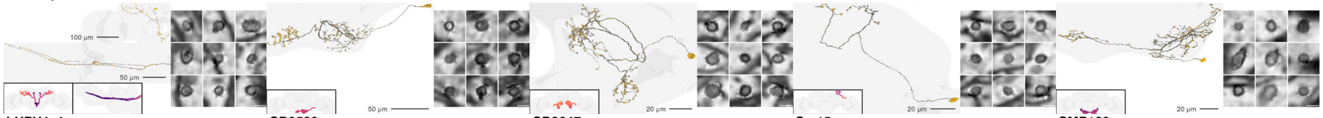


**LHPV4c4**
CB intrinsic · soma 93.1st · 1,002

**CB0580**
CB intrinsic · soma 93.1st · 5,774

**CB3047**
CB intrinsic · soma 93.1st · 685

**Sm15**
OL intrinsic · soma 93.1st · 672 · CCHa1

**SMP189**
CB intrinsic · soma 93rd · 1,879

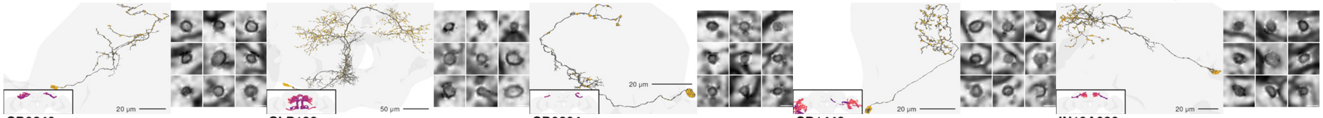


**CB0240**
CB intrinsic · soma 93rd · 2,499

**SLP188**
CB intrinsic · soma 93rd · 1,349

**CB0204**
CB intrinsic · soma 93rd · 2,452

**CB1448**
CB intrinsic · soma 93rd · 912

**IN19A089**
VNC intrinsic · soma 93rd · 1,103

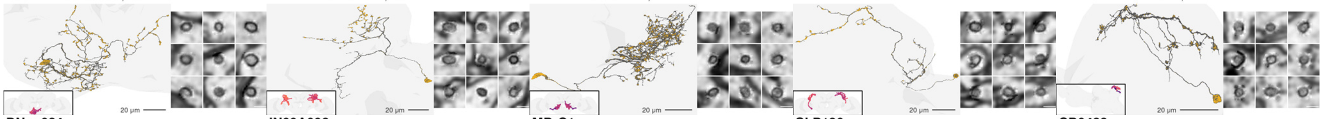


**DNge024**
descending · soma 93rd · 1,328

**IN09A093**
VNC intrinsic · soma 93rd · 1,132

**MB-C1**
CB intrinsic · soma 93rd · 1,506

**SLP130**
CB intrinsic · soma 93rd · 5,914

**CB0433**
CB intrinsic · soma 93rd · 1,683

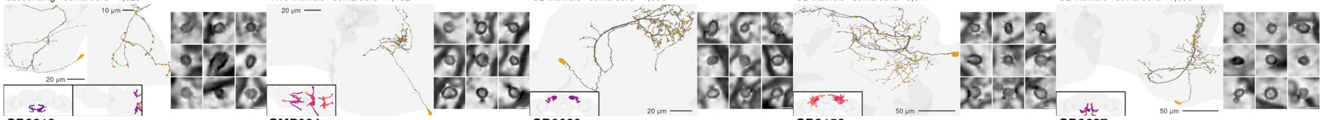


**CB3812**
CB intrinsic · soma 92.9th · 2,744

**SMP084**
CB intrinsic · soma 92.9th · 2,477

**CB0039**
CB intrinsic · soma 92.9th · 3,578

**CB3156**
CB intrinsic · soma 92.9th · 876

**CB3627**
CB intrinsic · soma 92.9th · 1,352

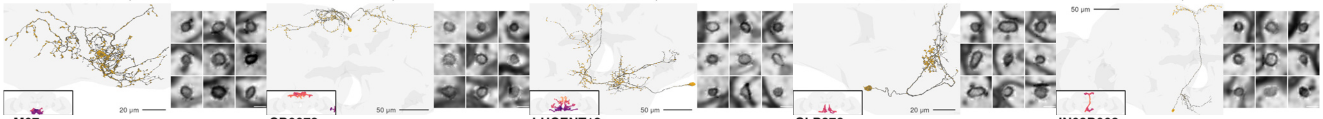


**cM07**
vis. centrif. · soma 92.9th · 5,558

**CB0972**
CB intrinsic · soma 92.9th · 729

**LHCENT12a**
CB intrinsic · soma 92.9th · 1,486

**SLP278**
CB intrinsic · soma 92.9th · 4,692

**IN03B063**
VNC intrinsic · soma 92.9th · 1,994

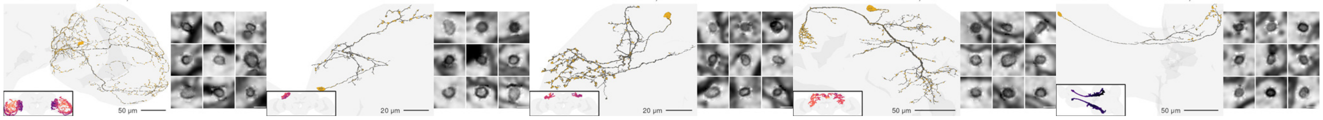

**CB3703**
CB intrinsic · soma 92.9th · 3,565

**v2LN42b**
CB intrinsic · soma 92.8th · 701

**IN02A035**
VNC intrinsic · soma 92.8th · 965

**CB2346**
CB intrinsic · soma 92.8th · 1,071

**SLP412**
CB intrinsic · soma 92.8th · 778

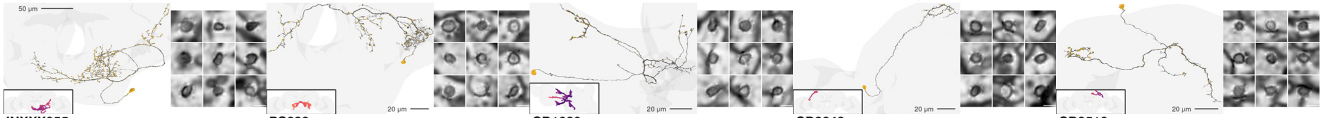


**INXXX955**
VNC intrinsic · soma 92.8th · 3,804

**PS238**
CB intrinsic · soma 92.8th · 1,628

**CB1939**
CB intrinsic · soma 92.8th · 536

**CB2343**
CB intrinsic · soma 92.8th · 898

**CB2516**
CB intrinsic · soma 92.8th · 1,431

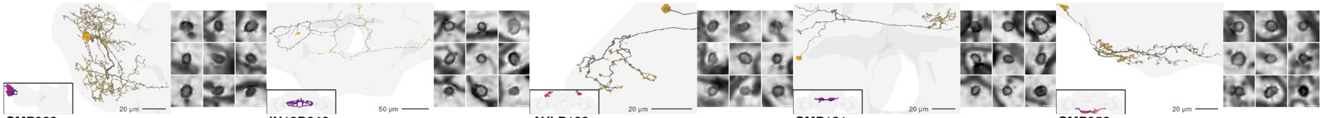


**SMP083**
CB intrinsic · soma 92.8th · 2,254

**IN18B040**
VNC intrinsic · soma 92.8th · 1,627

**AVLP108**
CB intrinsic · soma 92.7th · 1,276

**SMP181**
CB intrinsic · soma 92.7th · 2,713

**SMP056**
CB intrinsic · soma 92.7th · 2,670

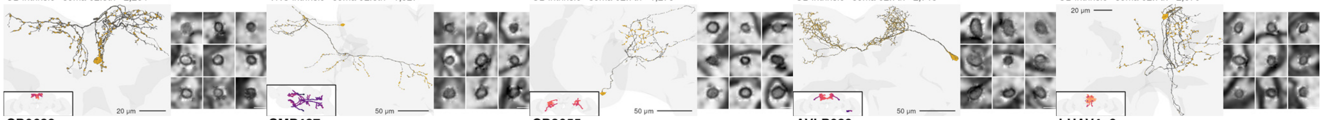


**CB0638**
CB intrinsic · soma 92.7th · 3,499

**SMP427**
CB intrinsic · soma 92.7th · 1,109

**CB3055**
CB intrinsic · soma 92.7th · 626

**AVLP089**
CB intrinsic · soma 92.7th · 1,275

**LHAV4a6**
CB intrinsic · soma 92.7th · 617

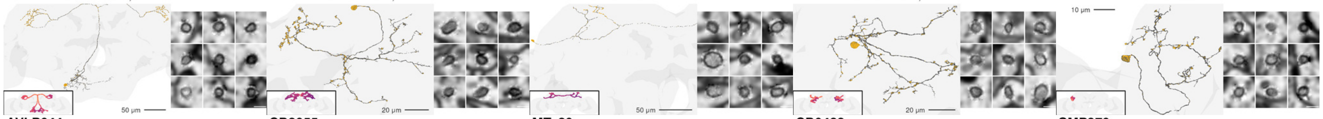


**AVLP044**
CB intrinsic · soma 92.7th · 1,461

**CB2955**
CB intrinsic · soma 92.7th · 1,111

**MTe20**
vis. proj. · soma 92.7th · 1,036

**CB0422**
CB intrinsic · soma 92.6th · 2,576

**SMP379**
CB intrinsic · soma 92.6th · 1,082

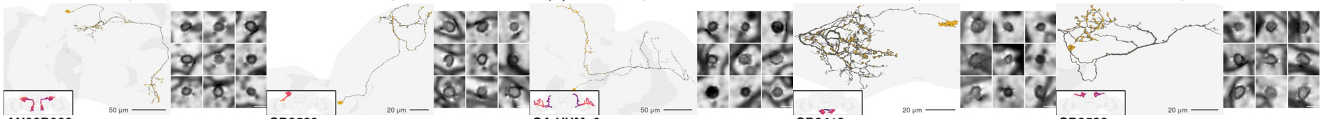


**AN08B066**
ascending · soma 92.6th · 1,294

**CB3529**
CB intrinsic · soma 92.6th · 984

**OA-VUMa6**
CB intrinsic · soma 92.6th · 21,128

**CB3413**
CB intrinsic · soma 92.6th · 1,382

**CB3536**
CB intrinsic · soma 92.6th · 1,094

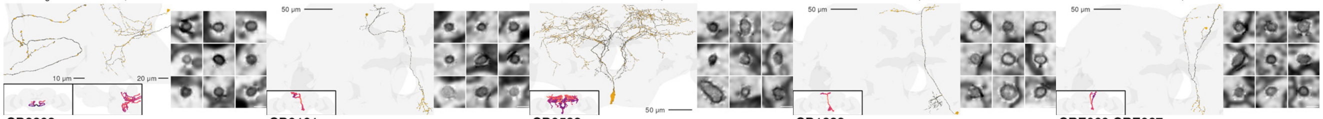


**CB2302**
CB intrinsic · soma 92.6th · 1,514

**CB0101**
CB intrinsic · soma 92.6th · 4,578

**CB0532**
CB intrinsic · soma 92.6th · 7,560

**CB1822**
CB intrinsic · soma 92.6th · 1,105

**CRE060,CRE067**
CB intrinsic · soma 92.5th · 1,211

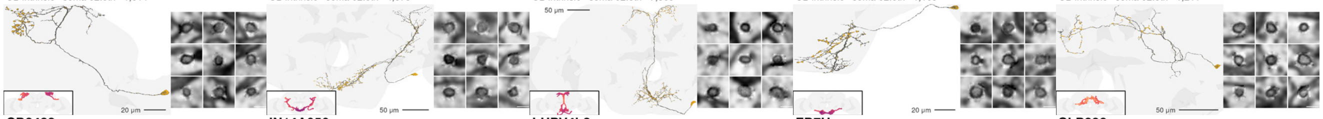


**CB2422**
CB intrinsic · soma 92.5th · 1,492

**IN14A050**
VNC intrinsic · soma 92.5th · 612

**LHPV4b2**
CB intrinsic · soma 92.5th · 517

**FB7H**
CB intrinsic · soma 92.5th · 1,781 · Proc

**SLP288a**
CB intrinsic · soma 92.5th · 790

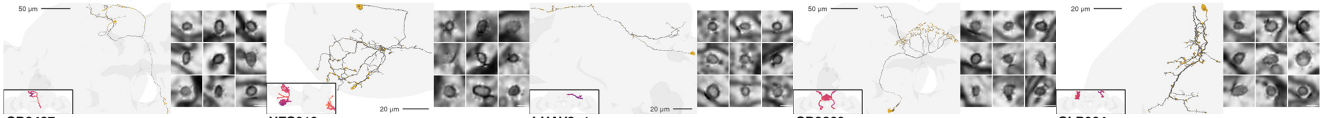


**CB2487**
CB intrinsic · soma 92.5th · 1,368

**VES010**
CB intrinsic · soma 92.5th · 2,695

**LHAV3a1**
CB intrinsic · soma 92.5th · 2,464

**CB3260**
CB intrinsic · soma 92.5th · 1,021

**SLP064**
CB intrinsic · soma 92.5th · 1,740

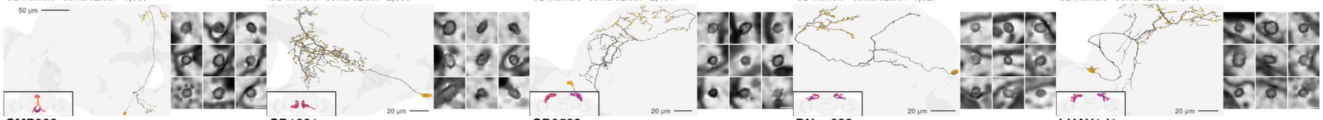


**SMP038**
CB intrinsic · soma 92.4th · 2,162

**CB1081**
CB intrinsic · soma 92.4th · 885

**CB0583**
CB intrinsic · soma 92.4th · 8,424

**DNpe038**
descending · soma 92.4th · 3,855

**LHAV1d1**
CB intrinsic · soma 92.4th · 1,044

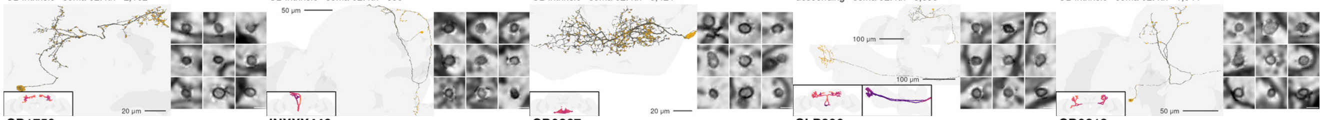


**CB1750**
CB intrinsic · soma 92.4th · 448

**INXXX449**
VNC intrinsic · soma 92.4th · 610

**CB0367**
CB intrinsic · soma 92.4th · 726

**SLP390**
CB intrinsic · soma 92.4th · 1,570

**CB0213**
CB intrinsic · soma 92.3rd · 3,234

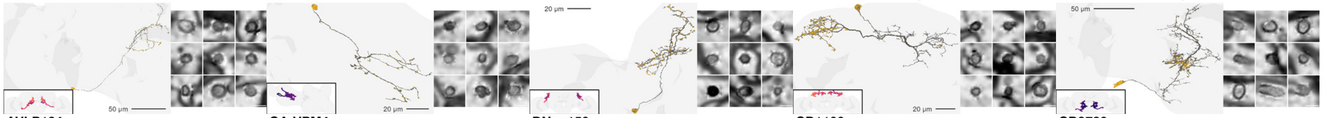


**AVLP184**
CB intrinsic · soma 92.3rd · 1,526

**OA-VPM4**
CB intrinsic · soma 92.3rd · 17,394

**DNge150**
descending · soma 92.3rd · 9,316

**CB1100**
CB intrinsic · soma 92.3rd · 1,021

**CB2739**
CB intrinsic · soma 92.3rd · 509

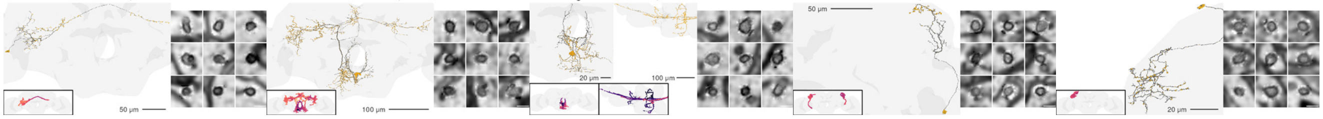

**CB2141**
CB intrinsic · soma 92.3rd · 766

**CB3252**
CB intrinsic · soma 92.3rd · 922

**CL135**
CB intrinsic · soma 92.3rd · 6,254

**LHPV4h3**
CB intrinsic · soma 92.3rd · 617

**CB3163**
CB intrinsic · soma 92.2nd · 919

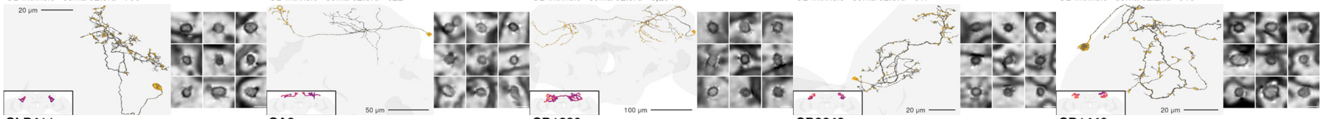


**SLP411**
CB intrinsic · soma 92.2nd · 2,438

**SA3**
CB intrinsic · soma 92.2nd · 876

**CB1230**
CB intrinsic · soma 92.2nd · 1,228

**CB2243**
CB intrinsic · soma 92.2nd · 366

**CB1440**
CB intrinsic · soma 92.2nd · 1,170

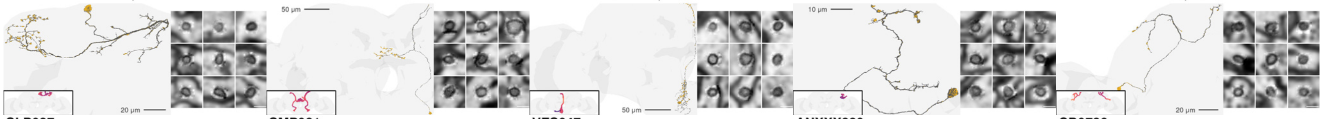


**SLP027**
CB intrinsic · soma 92.2nd · 914

**SMP081**
CB intrinsic · soma 92.2nd · 2,807

**VES047**
CB intrinsic · soma 92.2nd · 2,616

**ANXXX380**
ascending · soma 92.2nd · 1,908

**CB0736**
CB intrinsic · soma 92.1st · 3,595

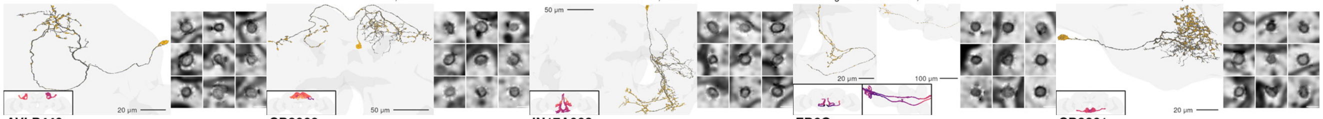


**AVLP449**
CB intrinsic · soma 92.1st · 6,883

**CB3966**
CB intrinsic · soma 92.1st · 974

**IN17A063**
VNC intrinsic · soma 92.1st · 1,512

**FB6O**
CB intrinsic · soma 92.1st · 1,904

**CB3361**
CB intrinsic · soma 92.1st · 546

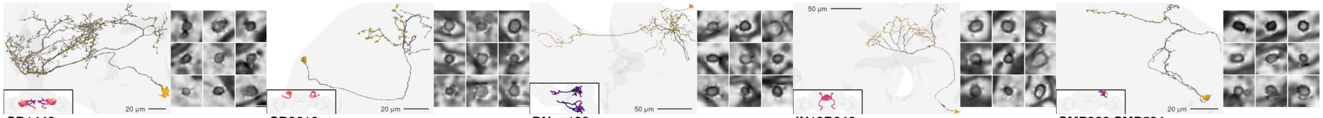


**CB1443**
CB intrinsic · soma 92.1st · 655

**CB2616**
CB intrinsic · soma 92.1st · 925

**DNge138**
descending · soma 92.1st · 7,788

**IN19B040**
VNC intrinsic · soma 92.1st · 1,834

**SMP338,SMP534**
CB intrinsic · soma 92nd · 2,436

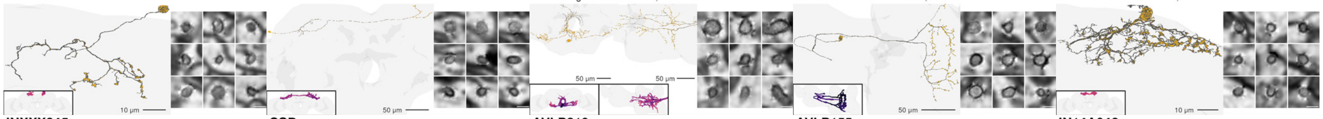


**INXXX245**
VNC intrinsic · soma 92nd · 2,696

**CSD**
CB intrinsic · soma 92nd · 10,938

**AVLP219c**
CB intrinsic · soma 92nd · 1,888

**AVLP155**
CB intrinsic · soma 92nd · 2,706

**IN14A048**
VNC intrinsic · soma 92nd · 700

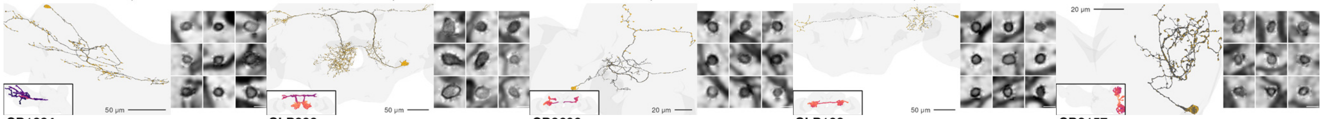


**CB1884**
CB intrinsic · soma 92nd · 388

**SLP383**
CB intrinsic · soma 92nd · 1,730

**CB3696**
CB intrinsic · soma 92nd · 2,602

**SLP162c**
CB intrinsic · soma 92nd · 986

**CB2157**
CB intrinsic · soma 92nd · 890

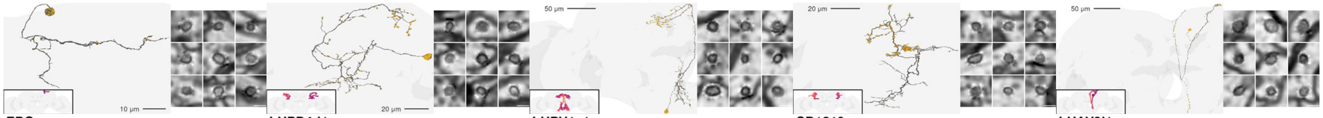


**EPG**
CB intrinsic · soma 91.9th · 1,284

**LHPD4d1**
CB intrinsic · soma 91.9th · 1,446

**LHPV1c1**
CB intrinsic · soma 91.9th · 1,403

**CB1219**
CB intrinsic · soma 91.9th · 538

**LHAV3i1**
CB intrinsic · soma 91.9th · 1,110

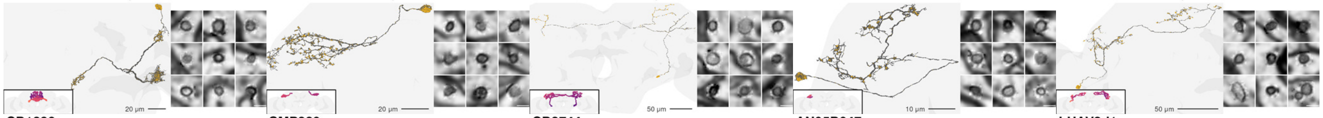


**CB1286**
CB intrinsic · soma 91.9th · 427

**SMP229**
CB intrinsic · soma 91.9th · 768

**CB2744**
CB intrinsic · soma 91.9th · 718

**AN05B047**
ascending · soma 91.9th · 1,200

**LHAV2d1**
CB intrinsic · soma 91.9th · 4,038

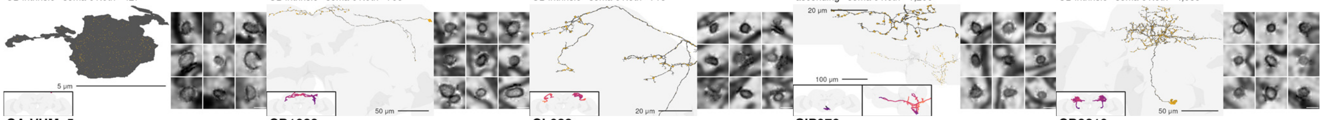


**OA-VUMa5**
CB intrinsic · soma 91.8th · 3,308

**CB1923**
CB intrinsic · soma 91.8th · 809

**CL028**
CB intrinsic · soma 91.8th · 3,237

**SIP076**
CB intrinsic · soma 91.8th · 1,065

**CB3210**
CB intrinsic · soma 91.8th · 1,573

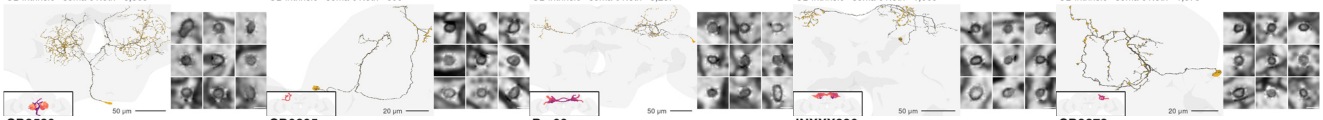


**CB3539**
CB intrinsic · soma 91.8th · 1,051

**CB0895**
CB intrinsic · soma 91.8th · 5,394

**Pm09**
OL intrinsic · soma 91.8th · 2,925 · AstA

**INXXX880**
VNC intrinsic · soma 91.8th · 2,219

**CB3272**
CB intrinsic · soma 91.8th · 795

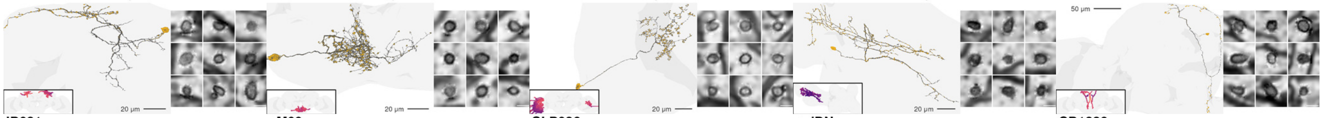


**IB031**
CB intrinsic · soma 91.7th · 1,244

**cM09**
vis. centrif. · soma 91.7th · 2,659 · CCHa1

**SLP026**
CB intrinsic · soma 91.7th · 1,538

**oviDNa**
descending · soma 91.7th · 3,312

**CB1326**
CB intrinsic · soma 91.7th · 1,279

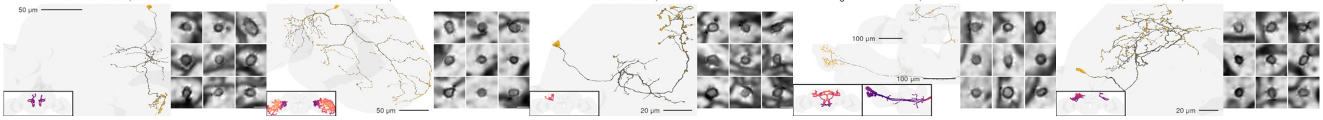

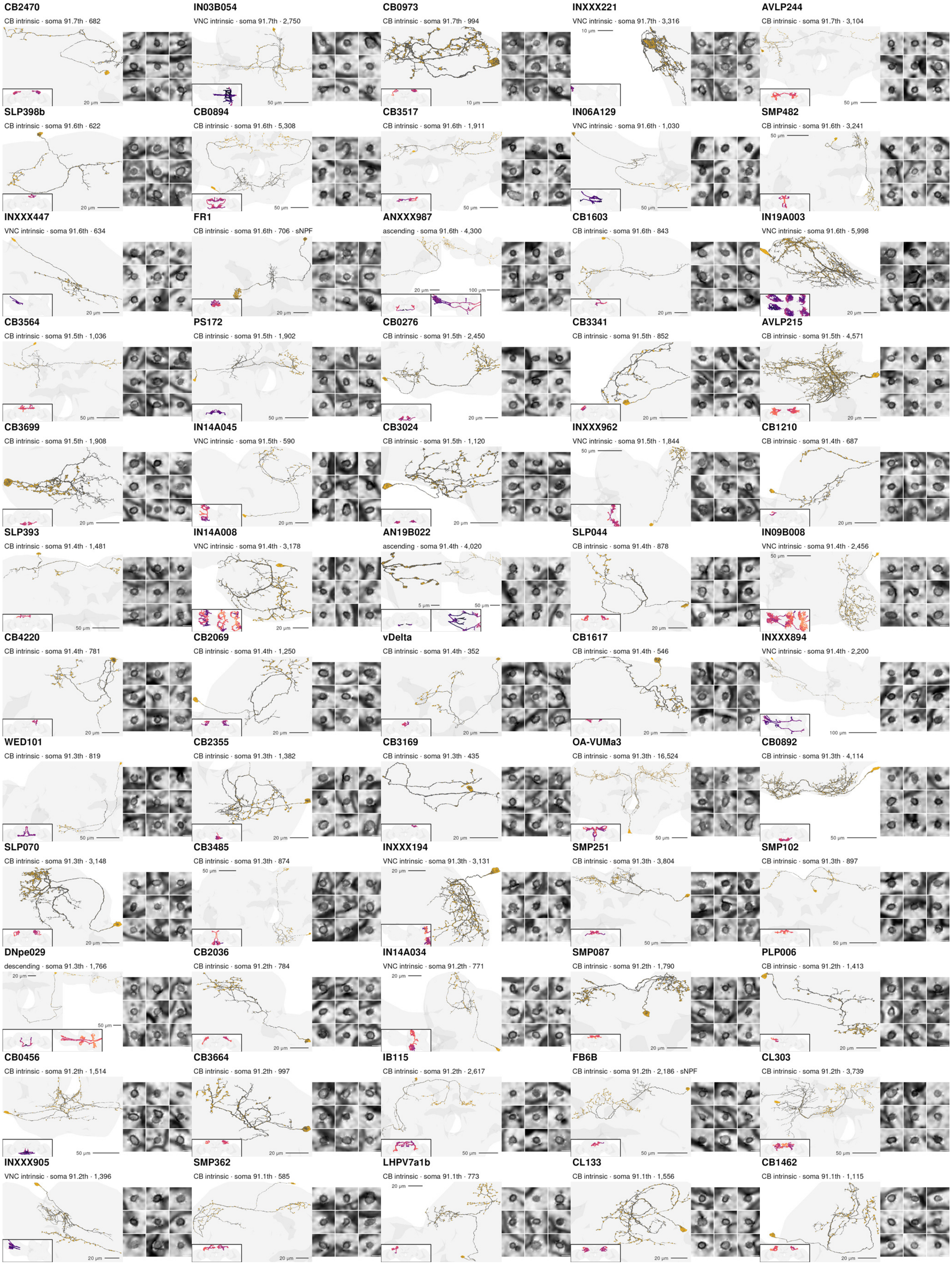

CB2470
CB intrinsic · soma 91.7th · 682
20 µm
IN03B054
VNC intrinsic · soma 91.7th · 2,750
50 µm
CB0973
CB intrinsic · soma 91.7th · 994
10 µm
INXXX221
VNC intrinsic · soma 91.7th · 3,316
10 µm
AVLP244
CB intrinsic · soma 91.7th · 3,104
50 µm
SLP398b
CB intrinsic · soma 91.6th · 622
20 µm
CB0894
CB intrinsic · soma 91.6th · 5,308
50 µm
CB3517
CB intrinsic · soma 91.6th · 1,911
50 µm
IN06A129
VNC intrinsic · soma 91.6th · 1,030
50 µm
SMP482
CB intrinsic · soma 91.6th · 3,241
50 µm
INXXX447
VNC intrinsic · soma 91.6th · 634
20 µm
FR1
CB intrinsic · soma 91.6th · 706 · sNPF
20 µm
ANXXX987
ascending · soma 91.6th · 4,300
20 µm
100 µm
CB1603
CB intrinsic · soma 91.6th · 843
20 µm
IN19A003
VNC intrinsic · soma 91.6th · 5,998
20 µm
CB3564
CB intrinsic · soma 91.5th · 1,036
50 µm
PS172
CB intrinsic · soma 91.5th · 1,902
50 µm
CB0276
CB intrinsic · soma 91.5th · 2,450
20 µm
CB3341
CB intrinsic · soma 91.5th · 852
20 µm
AVLP215
CB intrinsic · soma 91.5th · 4,571
20 µm
CB3699
CB intrinsic · soma 91.5th · 1,908
20 µm
IN14A045
VNC intrinsic · soma 91.5th · 590
20 µm
CB3024
CB intrinsic · soma 91.5th · 1,120
20 µm
INXXX962
VNC intrinsic · soma 91.5th · 1,844
50 µm
CB1210
CB intrinsic · soma 91.4th · 687
20 µm
SLP393
CB intrinsic · soma 91.4th · 1,481
50 µm
IN14A008
VNC intrinsic · soma 91.4th · 3,178
20 µm
AN19B022
ascending · soma 91.4th · 4,020
5 µm
50 µm
SLP044
CB intrinsic · soma 91.4th · 878
20 µm
IN09B008
VNC intrinsic · soma 91.4th · 2,456
50 µm
CB4220
CB intrinsic · soma 91.4th · 781
20 µm
CB2069
CB intrinsic · soma 91.4th · 1,250
20 µm
vDelta
CB intrinsic · soma 91.4th · 352
20 µm
CB1617
CB intrinsic · soma 91.4th · 546
20 µm
INXXX894
VNC intrinsic · soma 91.4th · 2,200
100 µm
WED101
CB intrinsic · soma 91.3th · 819
50 µm
CB2355
CB intrinsic · soma 91.3th · 1,382
20 µm
CB3169
CB intrinsic · soma 91.3th · 435
20 µm
OA-VUMa3
CB intrinsic · soma 91.3th · 16,524
50 µm
CB0892
CB intrinsic · soma 91.3th · 4,114
50 µm
SLP070
CB intrinsic · soma 91.3th · 3,148
20 µm
CB3485
CB intrinsic · soma 91.3th · 874
50 µm
INXXX194
VNC intrinsic · soma 91.3th · 3,131
20 µm
SMP251
CB intrinsic · soma 91.3th · 3,804
50 µm
SMP102
CB intrinsic · soma 91.3th · 897
50 µm
DNpe029
descending · soma 91.3th · 1,766
20 µm
50 µm
CB2036
CB intrinsic · soma 91.2th · 784
20 µm
IN14A034
VNC intrinsic · soma 91.2th · 771
20 µm
SMP087
CB intrinsic · soma 91.2th · 1,790
20 µm
PLP006
CB intrinsic · soma 91.2th · 1,413
20 µm
CB0456
CB intrinsic · soma 91.2th · 1,514
50 µm
CB3664
CB intrinsic · soma 91.2th · 997
20 µm
IB115
CB intrinsic · soma 91.2th · 2,617
50 µm
FB6B
CB intrinsic · soma 91.2th · 2,186 · sNPF
50 µm
CL303
CB intrinsic · soma 91.2th · 3,739
50 µm
INXXX905
VNC intrinsic · soma 91.2th · 1,396
20 µm
SMP362
CB intrinsic · soma 91.1th · 585
20 µm
LHPV7a1b
CB intrinsic · soma 91.1th · 773
20 µm
CL133
CB intrinsic · soma 91.1th · 1,556
20 µm
CB1462
CB intrinsic · soma 91.1th · 1,115
20 µm

**CB1159**
CB intrinsic · soma 91.1th · 863

**DNp25**
descending · soma 91.1th · 2,824

**CB1948**
CB intrinsic · soma 91.1th · 1,003

**CB3656**
CB intrinsic · soma 91.1th · 1,929

**IN19A113**
VNC intrinsic · soma 91.1th · 928

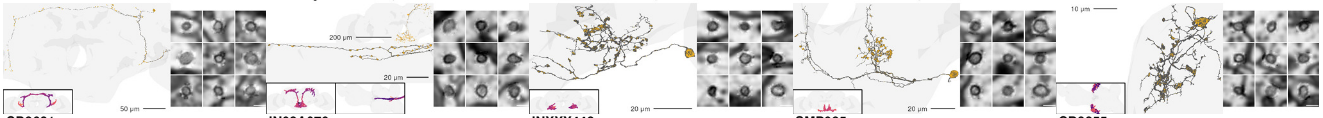


**CB3621**
CB intrinsic · soma 91.1th · 722

**IN03A079**
VNC intrinsic · soma 91st · 792

**INXXX443**
VNC intrinsic · soma 91st · 755

**SMP085**
CB intrinsic · soma 91st · 1,999

**CB3255**
CB intrinsic · soma 91st · 786

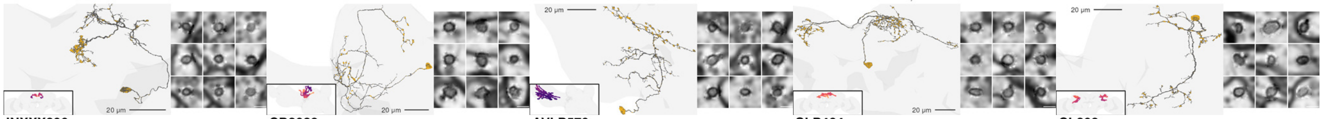


**INXXX899**
VNC intrinsic · soma 91st · 1,478

**CB2928**
CB intrinsic · soma 91st · 635

**AVLP570**
CB intrinsic · soma 91st · 1,496

**SLP464**
CB intrinsic · soma 91st · 857

**CL208**
CB intrinsic · soma 91st · 1,462

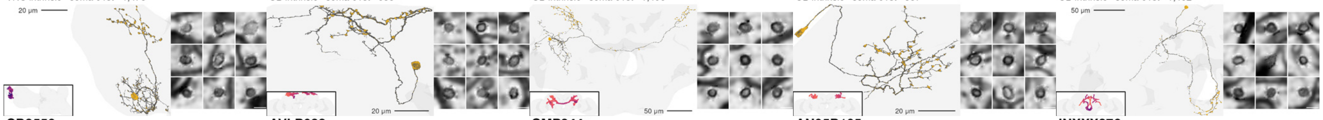


**CB3556**
CB intrinsic · soma 91st · 1,048

**AVLP032**
CB intrinsic · soma 90.9th · 1,602

**SMP344a**
CB intrinsic · soma 90.9th · 1,283

**AN05B105**
ascending · soma 90.9th · 4,008

**INXXX276**
VNC intrinsic · soma 90.9th · 1,816

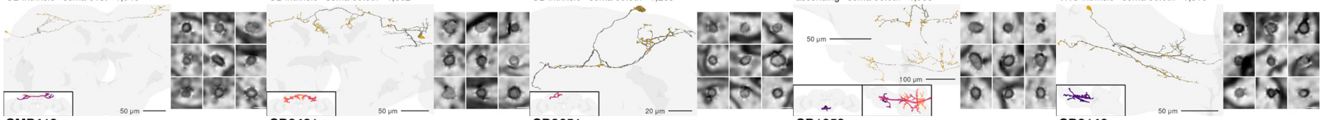


**SMP413**
CB intrinsic · soma 90.9th · 918

**CB2421**
CB intrinsic · soma 90.9th · 752

**CB3651**
CB intrinsic · soma 90.9th · 1,414

**CB1953**
CB intrinsic · soma 90.9th · 549

**CB2146**
CB intrinsic · soma 90.8th · 1,086

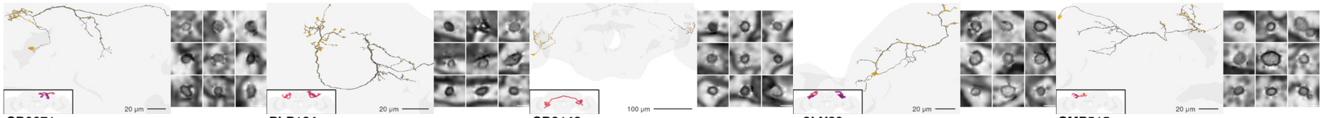


**CB0071**
CB intrinsic · soma 90.8th · 5,536

**PLP124**
CB intrinsic · soma 90.8th · 2,078

**CB2148**
CB intrinsic · soma 90.8th · 666

**v2LN39a**
CB intrinsic · soma 90.8th · 834

**SMP515**
CB intrinsic · soma 90.8th · 1,260

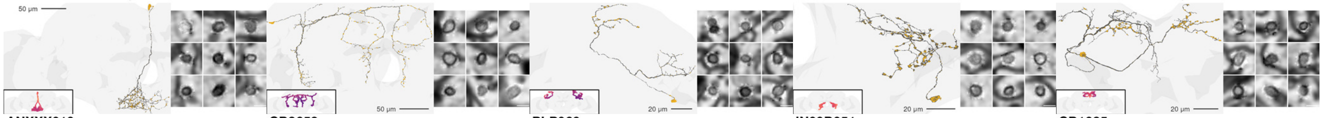


**ANXXX019**
ascending · soma 90.8th · 1,874

**CB3658**
CB intrinsic · soma 90.8th · 1,745

**PLP069**
CB intrinsic · soma 90.8th · 1,098

**IN09B051**
VNC intrinsic · soma 90.8th · 586

**CB1985**
CB intrinsic · soma 90.8th · 904

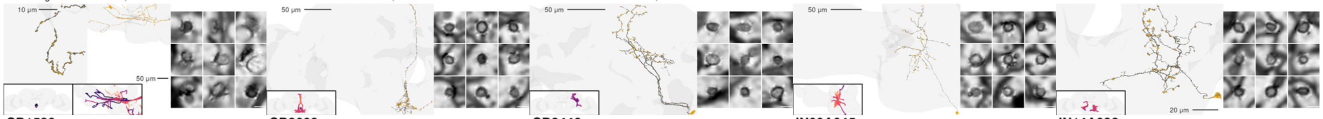


**CB1586**
CB intrinsic · soma 90.7th · 1,116

**CB3093**
CB intrinsic · soma 90.7th · 884

**CB2446**
CB intrinsic · soma 90.7th · 832

**IN00A045**
VNC intrinsic · soma 90.7th · 910

**IN14A032**
VNC intrinsic · soma 90.7th · 608

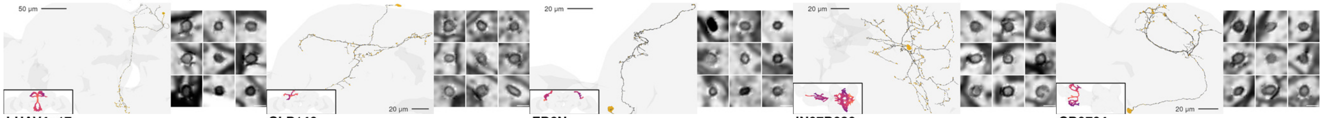


**LHAV4g17**
CB intrinsic · soma 90.7th · 1,155

**SLP149**
CB intrinsic · soma 90.7th · 1,592

**FB6N**
CB intrinsic · soma 90.7th · 2,037

**IN07B039**
VNC intrinsic · soma 90.7th · 2,370

**CB0704**
CB intrinsic · soma 90.7th · 1,307

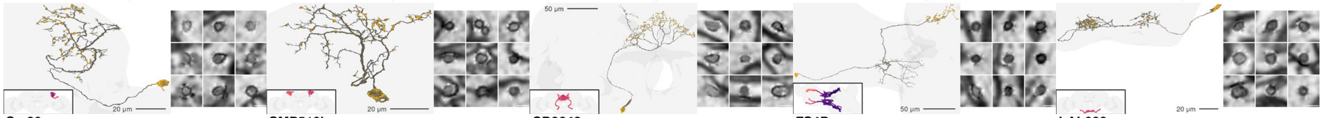


**Sm30**
OL intrinsic · soma 90.7th · 881

**SMP510b**
CB intrinsic · soma 90.6th · 1,114

**CB3342**
CB intrinsic · soma 90.6th · 544

**FS4B**
CB intrinsic · soma 90.6th · 305

**LAL082**
CB intrinsic · soma 90.6th · 19,987

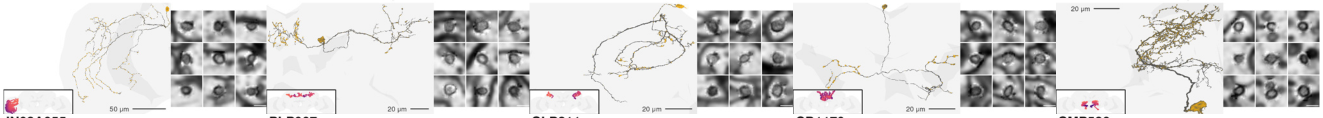


**IN02A055**
VNC intrinsic · soma 90.6th · 520

**PLP007**
CB intrinsic · soma 90.6th · 1,362

**SLP211**
CB intrinsic · soma 90.6th · 2,281

**CB1170**
CB intrinsic · soma 90.6th · 1,006

**SMP526**
CB intrinsic · soma 90.6th · 1,075

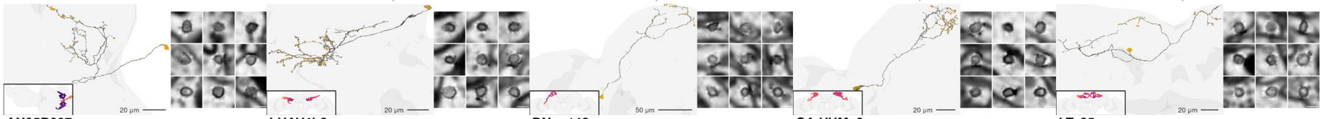


**AN05B097**
ascending · soma 90.6th · 5,543

**LHAV4b2**
CB intrinsic · soma 90.5th · 454

**DNge142**
descending · soma 90.5th · 5,510

**OA-VUMa8**
CB intrinsic · soma 90.5th · 37,212

**LTe35**
vis. proj. · soma 90.5th · 1,084

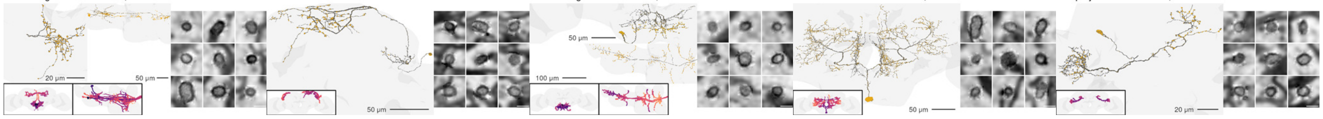

**FB4L**
CB intrinsic · soma 90.5th · 7,180 · AstC, Dh44, SIFa

**SIP073**
CB intrinsic · soma 90.5th · 1,404

**CB0539**
CB intrinsic · soma 90.5th · 1,986

**CB1928**
CB intrinsic · soma 90.5th · 935

**CB3380**
CB intrinsic · soma 90.5th · 1,442

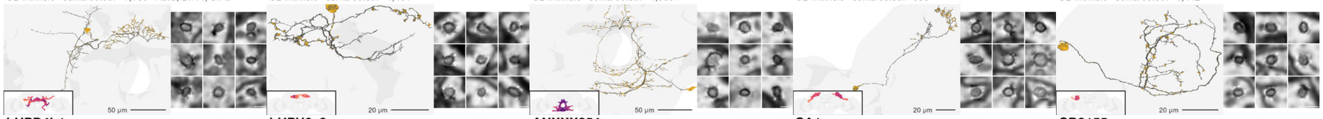


**LHPD4b1a**
CB intrinsic · soma 90.5th · 644

**LHPV6a3**
CB intrinsic · soma 90.4th · 664

**ANXXX254**
ascending · soma 90.4th · 2,042

**SA1**
CB intrinsic · soma 90.4th · 700

**CB3155**
CB intrinsic · soma 90.4th · 378

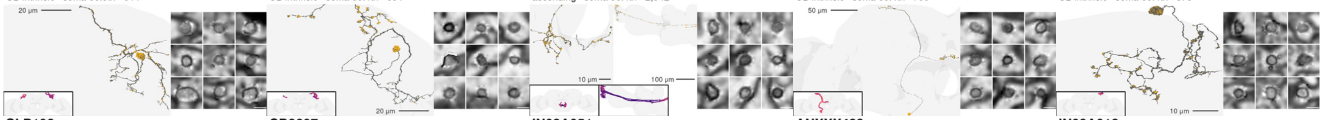


**SLP102**
CB intrinsic · soma 90.4th · 1,064

**CB3897**
CB intrinsic · soma 90.4th · 994

**IN02A051**
VNC intrinsic · soma 90.4th · 733

**ANXXX433**
ascending · soma 90.4th · 2,576

**IN08A012**
VNC intrinsic · soma 90.4th · 1,741

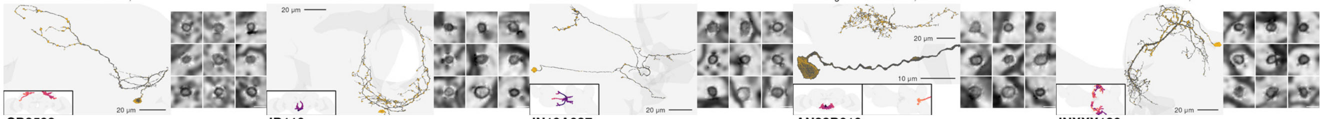


**CB3598**
CB intrinsic · soma 90.4th · 1,205

**IB110**
CB intrinsic · soma 90.3rd · 1,346

**IN19A027**
VNC intrinsic · soma 90.3rd · 2,286

**AN23B010**
ascending · soma 90.3rd · 4,140

**INXXX129**
VNC intrinsic · soma 90.3rd · 4,878

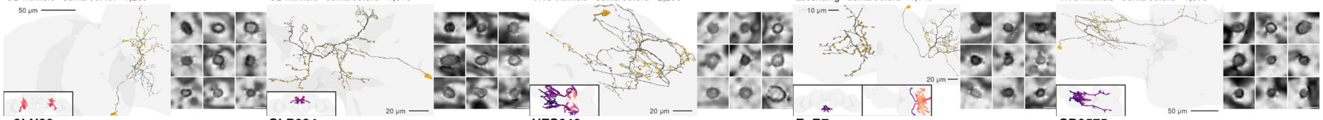


**v2LN30**
CB intrinsic · soma 90.3rd · 13,192

**SLP034**
CB intrinsic · soma 90.3rd · 2,218

**VES040**
CB intrinsic · soma 90.3rd · 1,546

**ExR7**
CB intrinsic · soma 90.3rd · 2,332

**CB0575**
CB intrinsic · soma 90.3rd · 3,241

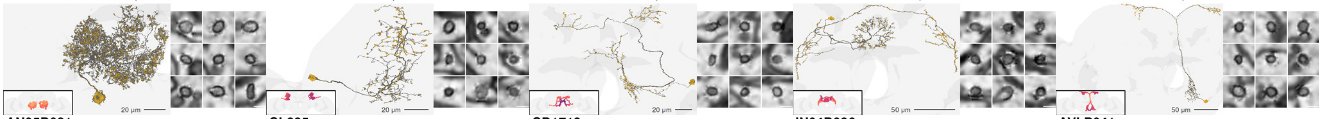


**AN05B021**
ascending · soma 90.2nd · 4,018

**CL235**
CB intrinsic · soma 90.2nd · 1,190

**CB1713**
CB intrinsic · soma 90.2nd · 1,298

**IN04B086**
VNC intrinsic · soma 90.2nd · 896

**AVLP041**
CB intrinsic · soma 90.2nd · 1,864

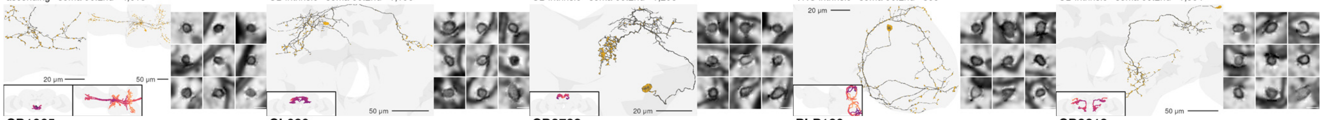


**CB1965**
CB intrinsic · soma 90.2nd · 1,184

**CL080**
CB intrinsic · soma 90.2nd · 1,422

**CB2782**
CB intrinsic · soma 90.2nd · 654

**PLP180**
CB intrinsic · soma 90.2nd · 772

**CB3813**
CB intrinsic · soma 90.2nd · 1,352

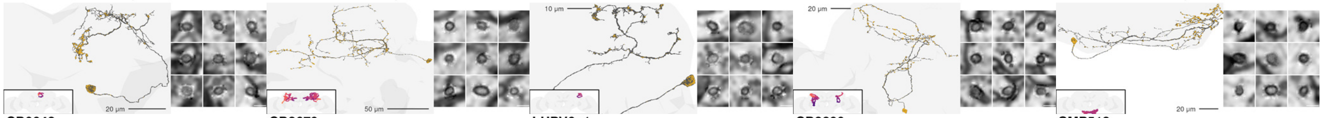


**CB0942**
CB intrinsic · soma 90.1st · 772

**CB2679**
CB intrinsic · soma 90.1st · 730

**LHPV6g1**
CB intrinsic · soma 90.1st · 2,035

**CB3890**
CB intrinsic · soma 90.1st · 552

**SMP512**
CB intrinsic · soma 90.1st · 1,416

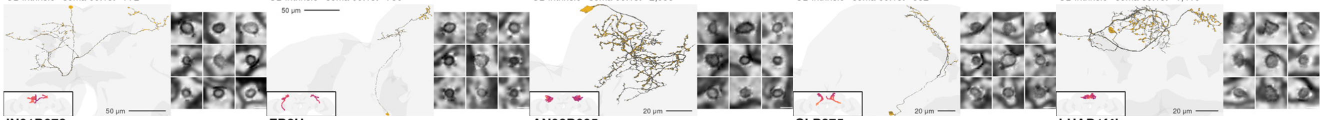


**IN01B073**
VNC intrinsic · soma 90.1st · 510

**FB8H**
CB intrinsic · soma 90.1st · 1,856

**AN03B095**
ascending · soma 90.1st · 3,125

**SLP275**
CB intrinsic · soma 90.1st · 695

**LHAD1f4b**
CB intrinsic · soma 90.1st · 1,175

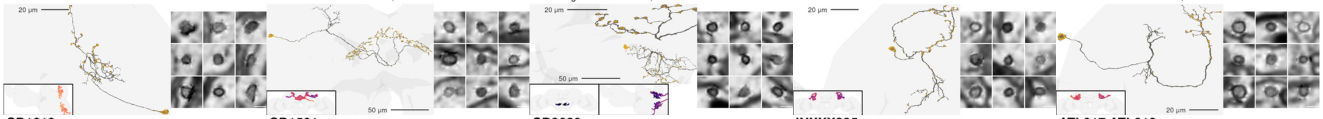


**CB1218**
CB intrinsic · soma 90th · 712

**CB1501**
CB intrinsic · soma 90th · 530

**CB3030**
CB intrinsic · soma 90th · 689

**INXXX385**
VNC intrinsic · soma 90th · 1,154

**ATL017,ATL018**
CB intrinsic · soma 90th · 1,996

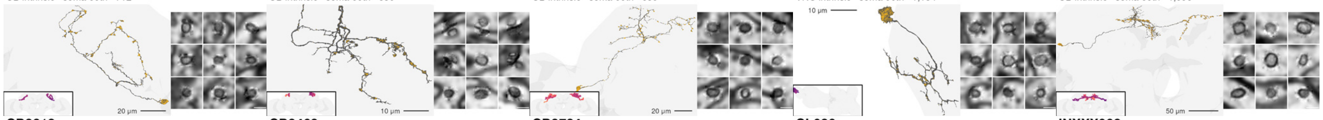


**CB3312**
CB intrinsic · soma 90th · 1,248

**CB3463**
CB intrinsic · soma 90th · 858

**CB3724**
CB intrinsic · soma 90th · 879

**CL026**
CB intrinsic · soma 90th · 2,386

**INXXX968**
VNC intrinsic · soma 90th · 4,342

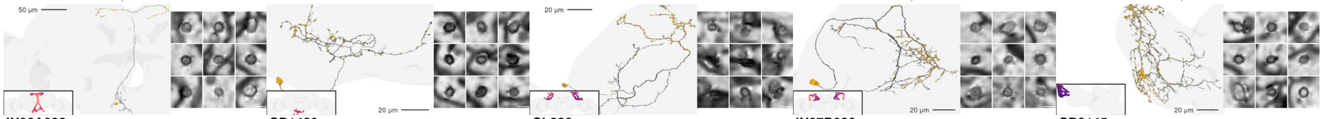


**IN06A033**
VNC intrinsic · soma 89.9th · 2,031

**CB1429**
CB intrinsic · soma 89.9th · 919

**CL326**
CB intrinsic · soma 89.9th · 3,801

**IN07B020**
VNC intrinsic · soma 89.9th · 4,742

**CB3145**
CB intrinsic · soma 89.9th · 791

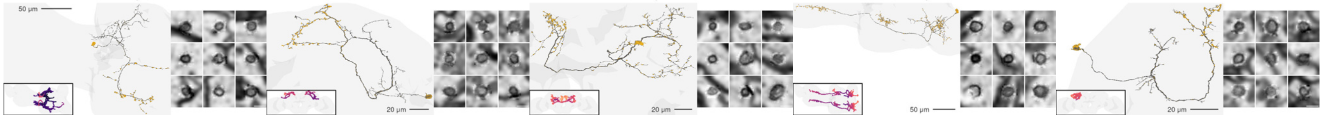

**SMP114**
CB intrinsic · soma 89.9th · 2,376

**CB3012**
CB intrinsic · soma 89.9th · 526

**CB2274**
CB intrinsic · soma 89.9th · 1,258

**CB1812**
CB intrinsic · soma 89.9th · 988

**IN00A027**
VNC intrinsic · soma 89.9th · 2,615

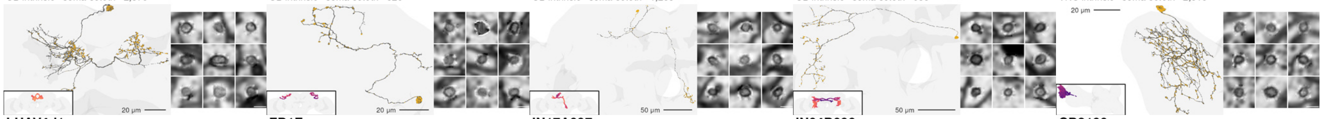


**LHAV4d1**
CB intrinsic · soma 89.8th · 692

**FB1E**
CB intrinsic · soma 89.8th · 1,496

**IN17A097**
VNC intrinsic · soma 89.8th · 1,582

**IN04B099**
VNC intrinsic · soma 89.8th · 980

**CB3190**
CB intrinsic · soma 89.8th · 666

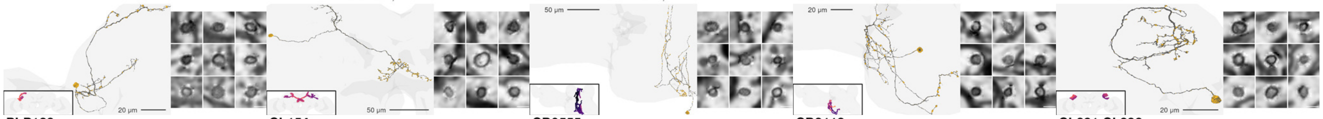


**PLP128**
CB intrinsic · soma 89.8th · 2,722

**CL154**
CB intrinsic · soma 89.8th · 892

**CB0555**
CB intrinsic · soma 89.8th · 3,736

**CB2112**
CB intrinsic · soma 89.8th · 663

**CL231,CL238**
CB intrinsic · soma 89.8th · 643

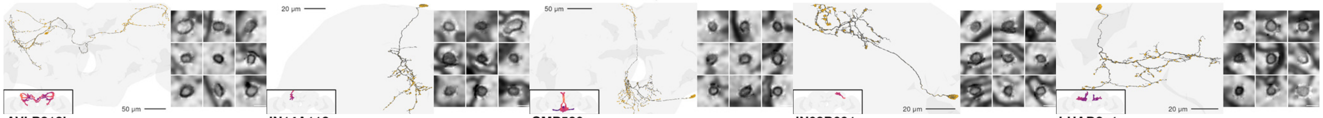


**AVLP218b**
CB intrinsic · soma 89.8th · 1,593

**IN14A113**
VNC intrinsic · soma 89.7th · 370

**SMP530**
CB intrinsic · soma 89.7th · 2,816

**IN03B091**
VNC intrinsic · soma 89.7th · 648

**LHAD2e1**
CB intrinsic · soma 89.7th · 1,194

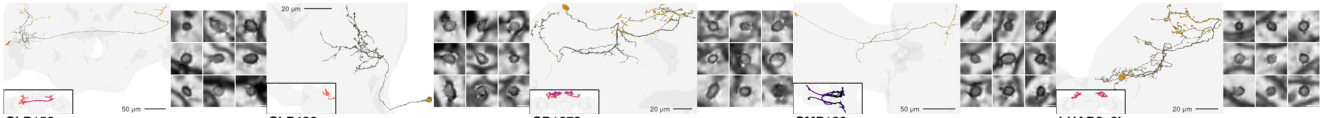


**SLP158**
CB intrinsic · soma 89.7th · 885

**SLP438**
CB intrinsic · soma 89.7th · 15,712 · Eh

**CB1273**
CB intrinsic · soma 89.7th · 2,287

**SMP183**
CB intrinsic · soma 89.7th · 3,004

**LHAD2c3b**
CB intrinsic · soma 89.7th · 1,128

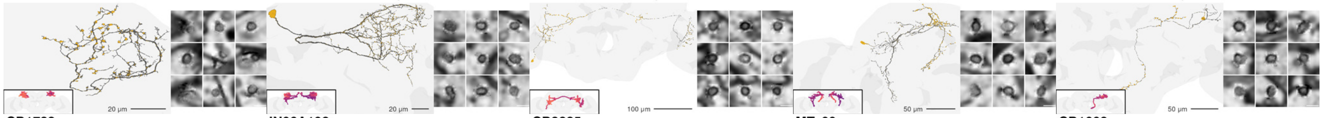


**CB1722**
CB intrinsic · soma 89.7th · 515

**IN06A108**
VNC intrinsic · soma 89.6th · 977

**CB3325**
CB intrinsic · soma 89.6th · 1,721

**MTe09**
vis. proj. · soma 89.6th · 712

**CB1008**
CB intrinsic · soma 89.6th · 1,470

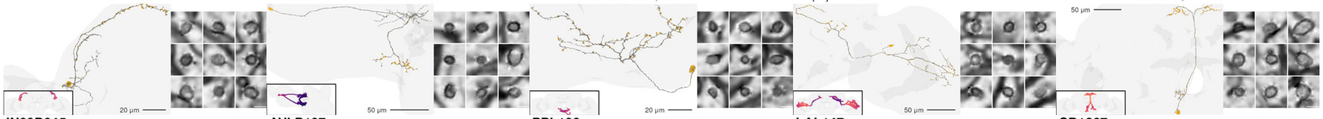


**IN09B045**
VNC intrinsic · soma 89.6th · 740

**AVLP107**
CB intrinsic · soma 89.6th · 1,544

**PPL106**
CB intrinsic · soma 89.6th · 2,200

**LAL147a**
CB intrinsic · soma 89.6th · 1,400

**CB1267**
CB intrinsic · soma 89.6th · 1,100

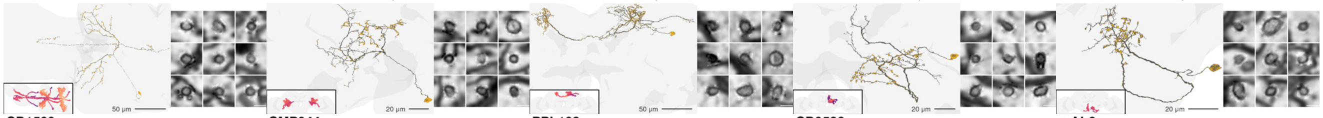


**CB1509**
CB intrinsic · soma 89.6th · 315

**SMP044**
CB intrinsic · soma 89.5th · 1,706

**PPL103**
CB intrinsic · soma 89.5th · 3,646

**CB0586**
CB intrinsic · soma 89.5th · 3,576

**mAL6**
CB intrinsic · soma 89.5th · 1,562

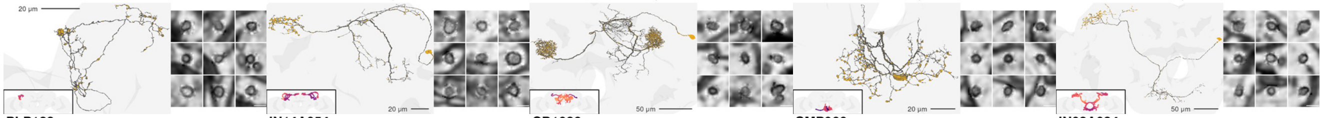


**PLP122**
CB intrinsic · soma 89.5th · 1,165

**IN14A054**
VNC intrinsic · soma 89.5th · 692

**CB1926**
CB intrinsic · soma 89.5th · 735

**SMP066**
CB intrinsic · soma 89.5th · 1,431

**IN02A034**
VNC intrinsic · soma 89.5th · 734

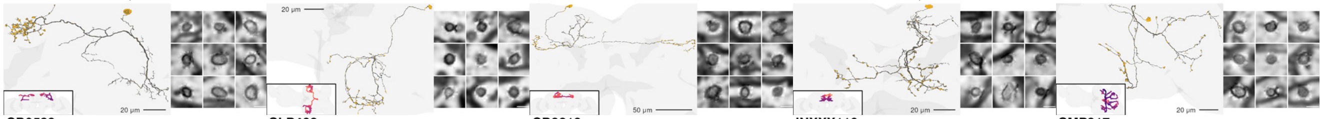


**CB0538**
CB intrinsic · soma 89.5th · 1,886

**SLP462**
CB intrinsic · soma 89.5th · 1,415

**CB3318**
CB intrinsic · soma 89.4th · 753

**INXXX119**
VNC intrinsic · soma 89.4th · 2,090

**SMP317c**
CB intrinsic · soma 89.4th · 533

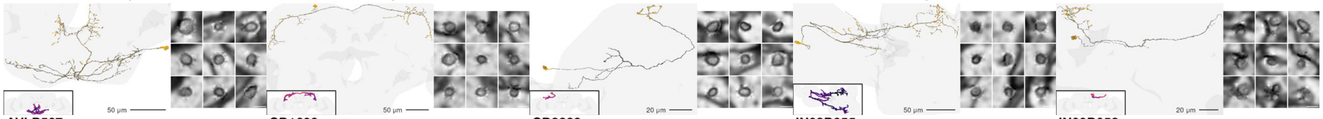


**AVLP567**
CB intrinsic · soma 89.4th · 4,883

**CB1698**
CB intrinsic · soma 89.4th · 1,605

**CB2383**
CB intrinsic · soma 89.4th · 1,738

**IN03B055**
VNC intrinsic · soma 89.4th · 1,008

**IN09B053**
VNC intrinsic · soma 89.4th · 422

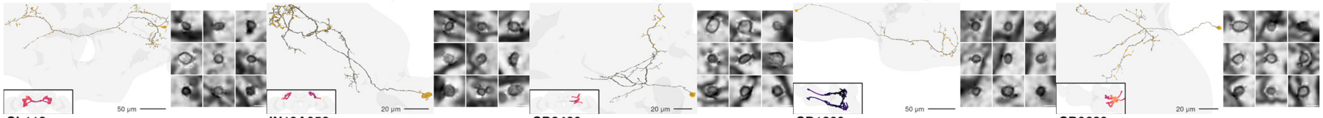


**CL112**
CB intrinsic · soma 89.4th · 3,070

**IN19A058**
VNC intrinsic · soma 89.4th · 1,780

**CB2480**
CB intrinsic · soma 89.4th · 518

**CB1309**
CB intrinsic · soma 89.3rd · 1,282

**CB0629**
CB intrinsic · soma 89.3rd · 4,017

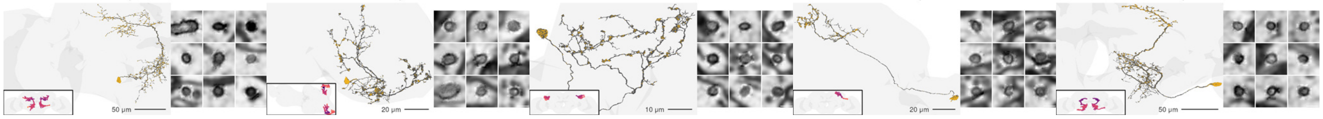

**IN19A063**
VNC intrinsic · soma 89.3rd · 1,542

**AN05B027**
ascending · soma 89.3rd · 3,462

**CB1850**
CB intrinsic · soma 89.3rd · 526

**DNge009**
descending · soma 89.3rd · 712

**LHPV6d1**
CB intrinsic · soma 89.3rd · 757

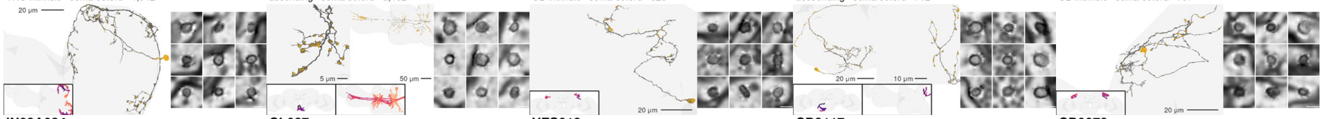


**IN03A024**
VNC intrinsic · soma 89.3rd · 3,554

**CL027**
CB intrinsic · soma 89.3rd · 3,908

**VES018**
CB intrinsic · soma 89.3rd · 3,536

**CB3117**
CB intrinsic · soma 89.2nd · 699

**CB0978**
CB intrinsic · soma 89.2nd · 1,087

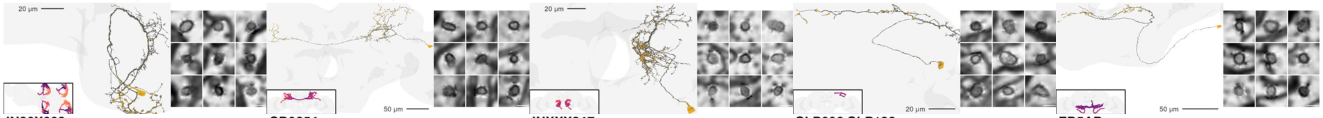


**IN26X003**
VNC intrinsic · soma 89.2nd · 3,406

**CB0254**
CB intrinsic · soma 89.2nd · 1,898

**INXXX347**
VNC intrinsic · soma 89.2nd · 1,441

**SLP098,SLP133**
CB intrinsic · soma 89.2nd · 1,214

**FB5AB**
CB intrinsic · soma 89.2nd · 2,503

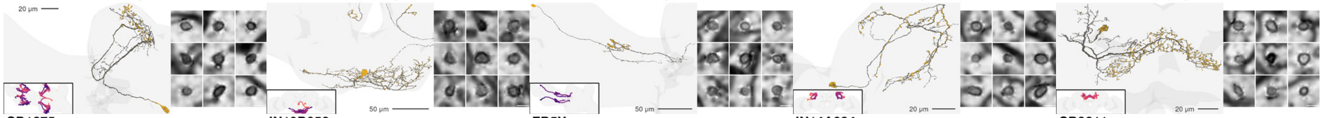


**CB1275**
CB intrinsic · soma 89.2nd · 682

**IN19B058**
VNC intrinsic · soma 89.2nd · 1,549

**FB5Y**
CB intrinsic · soma 89.1st · 2,119

**IN14A084**
VNC intrinsic · soma 89.1st · 434

**CB3811**
CB intrinsic · soma 89.1st · 1,633

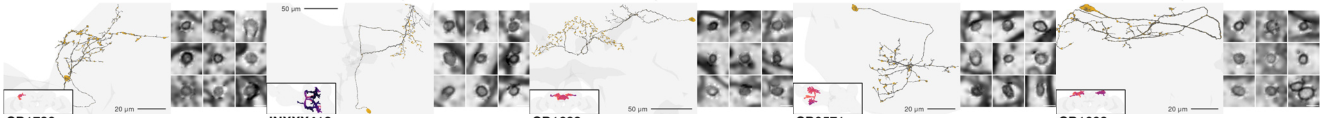


**CB1726**
CB intrinsic · soma 89.1st · 721

**INXXX412**
VNC intrinsic · soma 89.1st · 852

**CB1683**
CB intrinsic · soma 89.1st · 648

**CB0571**
CB intrinsic · soma 89.1st · 2,427

**CB1093**
CB intrinsic · soma 89.1st · 3,425

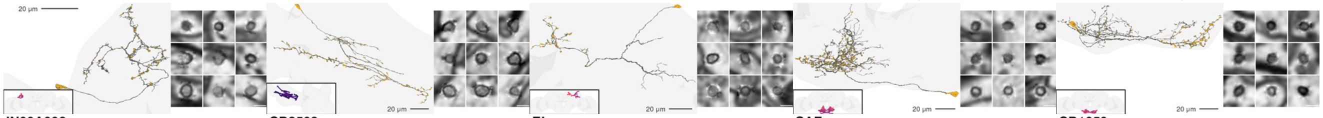


**IN00A008**
VNC intrinsic · soma 89.1st · 3,133

**CB2503**
CB intrinsic · soma 89.1st · 1,170

**EL**
CB intrinsic · soma 89th · 2,416 · SIFa

**SAF**
CB intrinsic · soma 89th · 1,462

**CB1059**
CB intrinsic · soma 89th · 1,086

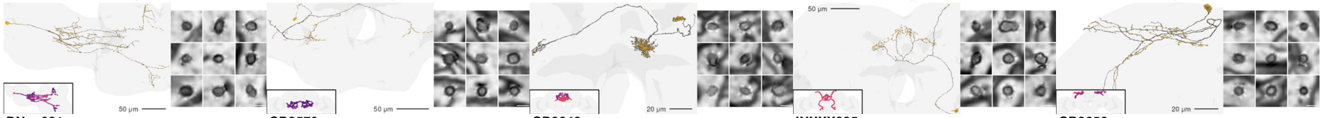


**DNge081**
descending · soma 89th · 3,803

**CB3570**
CB intrinsic · soma 89th · 876

**CB3343**
CB intrinsic · soma 89th · 868

**INXXX825**
VNC intrinsic · soma 89th · 2,120

**CB2656**
CB intrinsic · soma 89th · 886

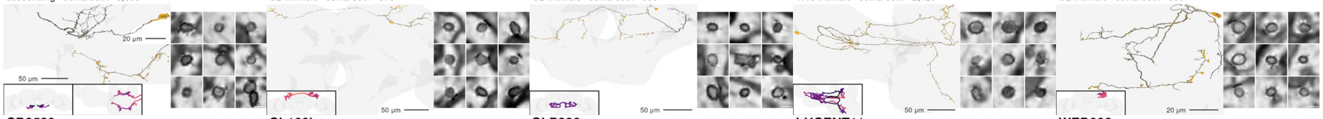


**CB3530**
CB intrinsic · soma 89th · 1,824

**CL160b**
CB intrinsic · soma 89th · 1,745

**SLP288c**
CB intrinsic · soma 88.9th · 466

**LHCENT11**
CB intrinsic · soma 88.9th · 4,492

**WED006**
CB intrinsic · soma 88.9th · 3,204

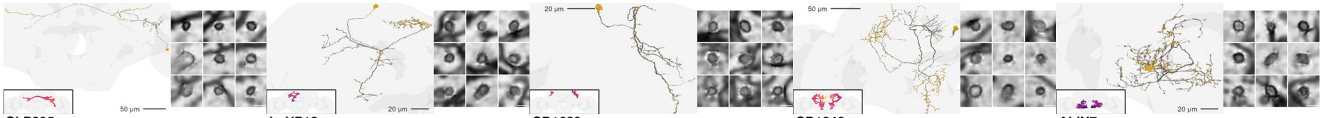


**SLP295a**
CB intrinsic · soma 88.9th · 300

**LoVP13**
vis. proj. · soma 88.9th · 367

**CB1629**
CB intrinsic · soma 88.9th · 594

**CB1846**
CB intrinsic · soma 88.9th · 408

**ALIN7**
CB intrinsic · soma 88.9th · 1,498

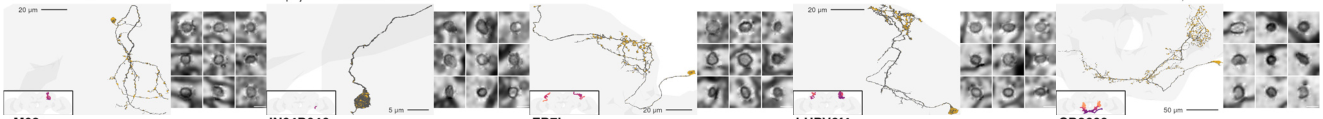


**cM08c**
vis. centrif. · soma 88.9th · 2,998

**IN04B046**
VNC intrinsic · soma 88.9th · 1,096

**FB7L**
CB intrinsic · soma 88.8th · 2,332

**LHPV6f4**
CB intrinsic · soma 88.8th · 1,185

**CB2666**
CB intrinsic · soma 88.8th · 777

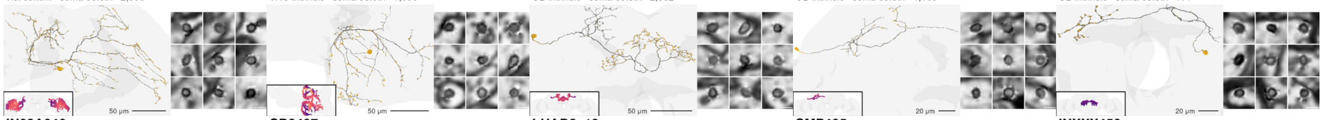


**IN03A040**
VNC intrinsic · soma 88.8th · 1,904

**CB3497**
CB intrinsic · soma 88.8th · 1,050

**LHAD3a10**
CB intrinsic · soma 88.8th · 726

**SMP495c**
CB intrinsic · soma 88.8th · 1,384

**INXXX450**
VNC intrinsic · soma 88.8th · 467

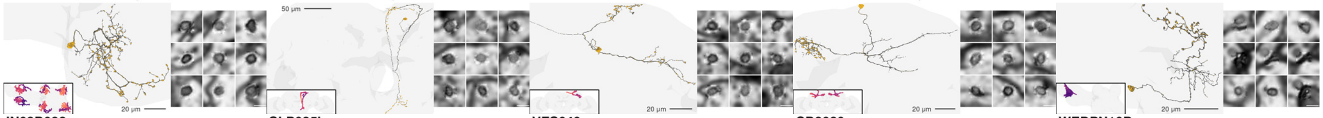


**IN03B082**
VNC intrinsic · soma 88.8th · 848

**SLP025b**
CB intrinsic · soma 88.8th · 763

**VES049**
CB intrinsic · soma 88.8th · 1,643

**CB2920**
CB intrinsic · soma 88.7th · 464

**WEDPN10B**
CB intrinsic · soma 88.7th · 802

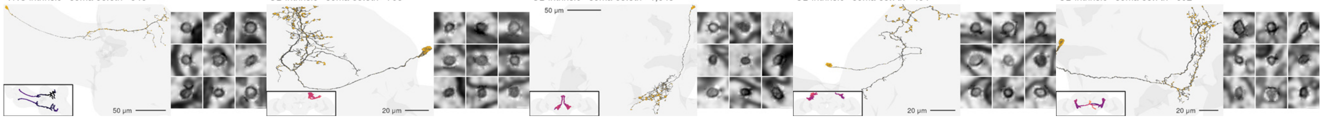

**CB2809** CB intrinsic · soma 88.7th · 744
**CB1104** CB intrinsic · soma 88.7th · 1,183
**SAD301f** CB intrinsic · soma 88.7th · 712
**CB2136** CB intrinsic · soma 88.7th · 521
**WED102** CB intrinsic · soma 88.7th · 632

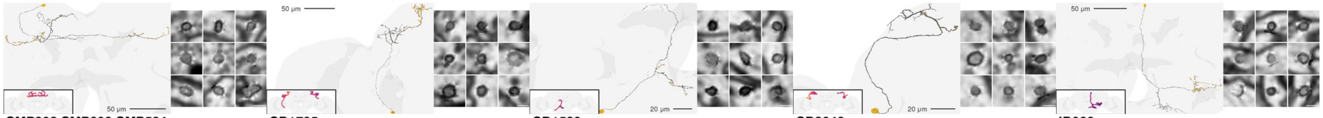


**SMP292,SMP293,SMP584** CB intrinsic · soma 88.7th · 1,436
**CB1795** CB intrinsic · soma 88.7th · 1,152
**CB1539** CB intrinsic · soma 88.7th · 719
**CB2948** CB intrinsic · soma 88.6th · 732
**IB066** CB intrinsic · soma 88.6th · 1,074

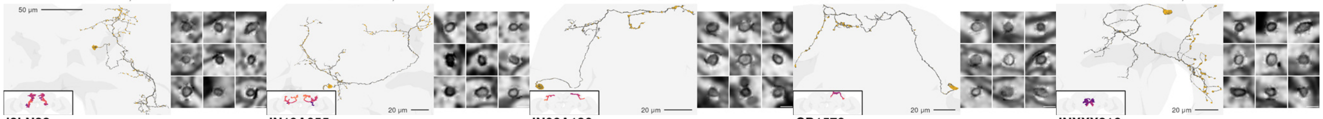


**l2LN22** CB intrinsic · soma 88.6th · 933
**IN19A055** VNC intrinsic · soma 88.6th · 1,556
**IN06A130** VNC intrinsic · soma 88.6th · 668
**CB1576** CB intrinsic · soma 88.6th · 836
**INXXX816** VNC intrinsic · soma 88.6th · 998

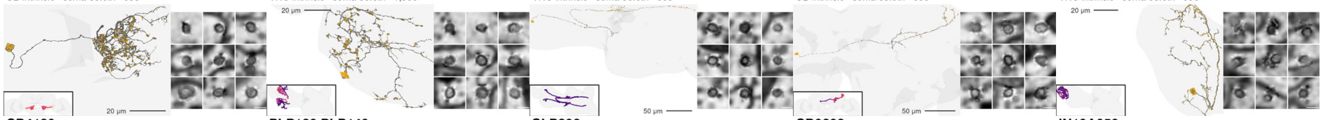


**CB4130** CB intrinsic · soma 88.6th · 586
**PLP139,PLP140** CB intrinsic · soma 88.6th · 791
**SLP208** CB intrinsic · soma 88.5th · 1,901
**CB0298** CB intrinsic · soma 88.5th · 2,250
**IN19A059** VNC intrinsic · soma 88.5th · 1,416

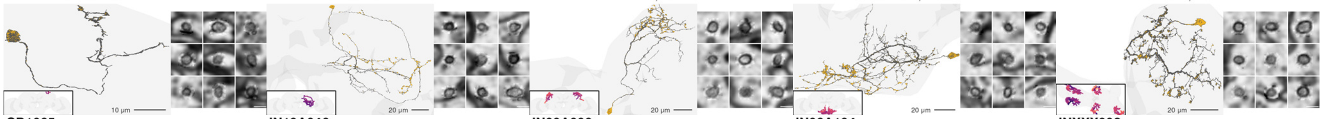


**CB1065** CB intrinsic · soma 88.5th · 1,234
**IN19A046** VNC intrinsic · soma 88.5th · 1,609
**IN00A009** VNC intrinsic · soma 88.5th · 3,114
**IN06A104** VNC intrinsic · soma 88.5th · 746
**INXXX902** VNC intrinsic · soma 88.5th · 770

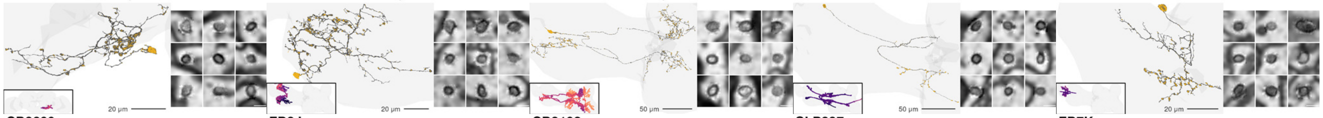


**CB3899** CB intrinsic · soma 88.5th · 932
**FB2J** CB intrinsic · soma 88.5th · 1,114
**CB3192** CB intrinsic · soma 88.5th · 681
**SLP337** CB intrinsic · soma 88.4th · 908
**FB7K** CB intrinsic · soma 88.4th · 1,432

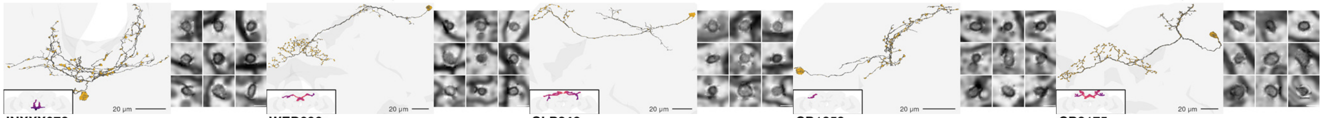


**INXXX078** VNC intrinsic · soma 88.4th · 5,275
**WED096c** CB intrinsic · soma 88.4th · 688
**SLP248** CB intrinsic · soma 88.4th · 1,023
**CB1353** CB intrinsic · soma 88.4th · 481
**CB3175** CB intrinsic · soma 88.4th · 1,032

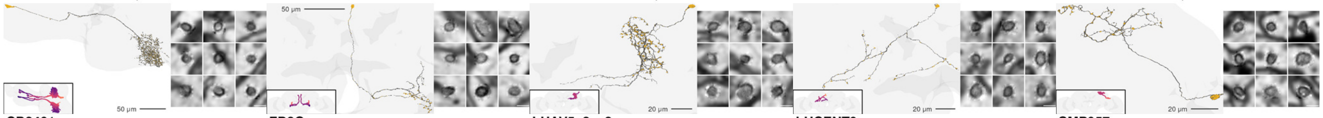


**CB2401** CB intrinsic · soma 88.4th · 1,051
**FB2G** CB intrinsic · soma 88.4th · 1,351
**LHAV5a2_a2** CB intrinsic · soma 88.4th · 665
**LHCENT9** CB intrinsic · soma 88.4th · 4,112
**SMP057** CB intrinsic · soma 88.3rd · 1,518

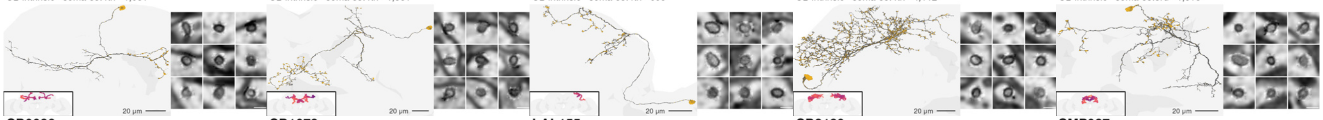


**CB0986** CB intrinsic · soma 88.3rd · 933
**CB1073** CB intrinsic · soma 88.3rd · 943
**LAL155** CB intrinsic · soma 88.3rd · 2,135
**CB2189** CB intrinsic · soma 88.3rd · 498
**SMP027** CB intrinsic · soma 88.3rd · 1,766

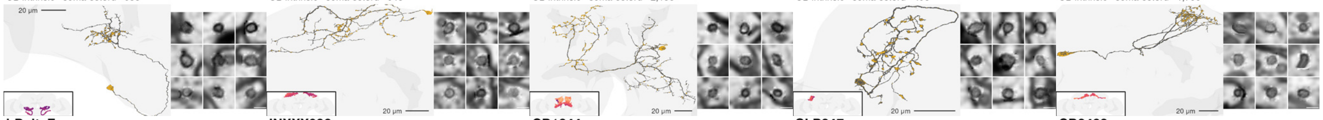


**hDeltaF** CB intrinsic · soma 88.3rd · 1,497
**INXXX938** VNC intrinsic · soma 88.3rd · 1,656
**CB1344** CB intrinsic · soma 88.3rd · 1,578
**SLP247** CB intrinsic · soma 88.3rd · 1,998
**CB2482** CB intrinsic · soma 88.2nd · 643

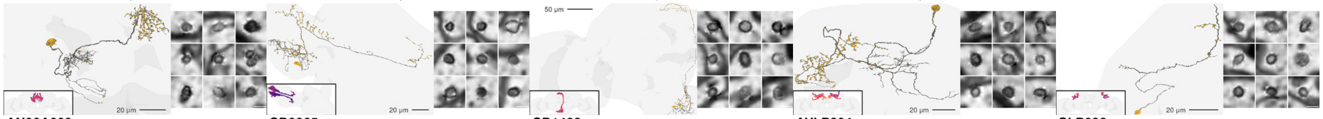


**AN00A009** ascending · soma 88.2nd · 2,345
**CB0965** CB intrinsic · soma 88.2nd · 705
**CB1402** CB intrinsic · soma 88.2nd · 501
**AVLP304** CB intrinsic · soma 88.2nd · 1,706
**SLP032** CB intrinsic · soma 88.2nd · 2,322

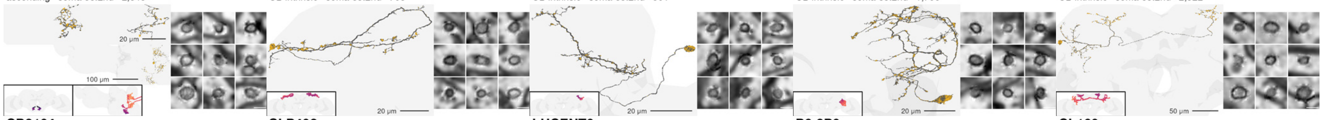


**CB3104** CB intrinsic · soma 88.2nd · 955
**SLP402** CB intrinsic · soma 88.2nd · 770
**LHCENT6** CB intrinsic · soma 88.2nd · 3,262
**P6-8P9** CB intrinsic · soma 88.2nd · 496
**CL160** CB intrinsic · soma 88.1st · 1,455

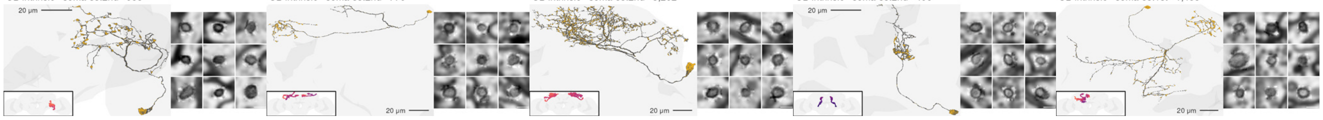

**CB3191**
CB intrinsic · soma 88.1st · 834

**AVLP048**
CB intrinsic · soma 88.1st · 1,452

**CB0797**
CB intrinsic · soma 88.1st · 2,584

**CB2938**
CB intrinsic · soma 88.1st · 936

**IN06A120**
VNC intrinsic · soma 88.1st · 908

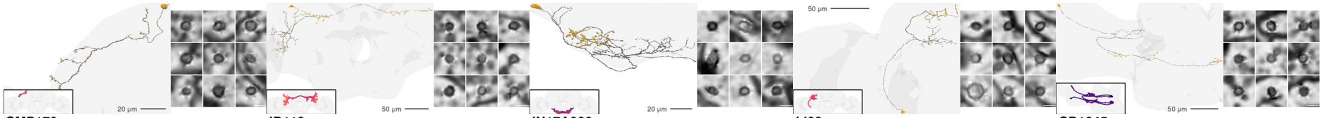


**SMP170**
CB intrinsic · soma 88.1st · 2,388

**IB118**
CB intrinsic · soma 88.1st · 2,309

**IN17A060**
VNC intrinsic · soma 88.1st · 1,356

**Li03**
OL intrinsic · soma 88.1st · 305

**CB1945**
CB intrinsic · soma 88.1st · 601

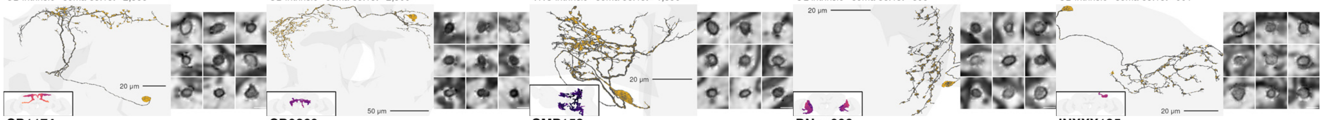


**CB1174**
CB intrinsic · soma 88th · 2,070

**CB0269**
CB intrinsic · soma 88th · 1,282

**SMP152**
CB intrinsic · soma 88th · 3,110

**DNpe006**
descending · soma 88th · 5,172

**INXXX135**
VNC intrinsic · soma 88th · 3,480

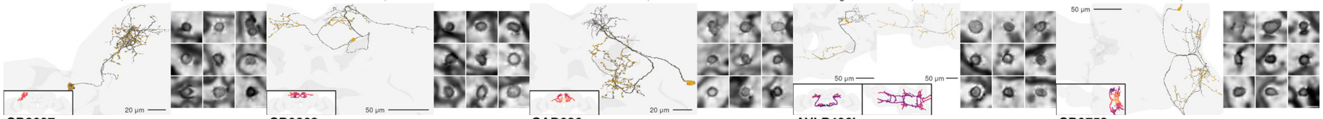


**CB2097**
CB intrinsic · soma 88th · 702

**CB0862**
CB intrinsic · soma 88th · 2,739

**SAD030**
CB intrinsic · soma 88th · 772

**AVLP496b**
CB intrinsic · soma 87.9th · 676

**CB0753**
CB intrinsic · soma 87.9th · 2,374

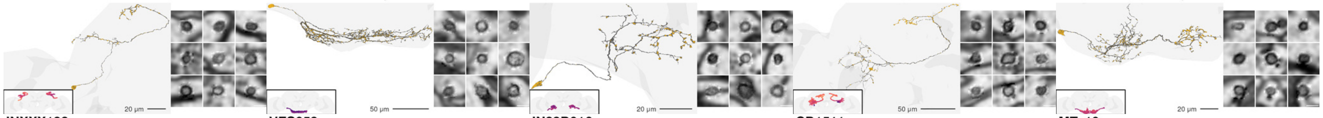


**INXXX183**
VNC intrinsic · soma 87.9th · 3,328

**VES058**
CB intrinsic · soma 87.9th · 1,976

**IN23B016**
VNC intrinsic · soma 87.9th · 1,898

**CB1511**
CB intrinsic · soma 87.9th · 652

**MTe10**
vis. proj. · soma 87.9th · 649

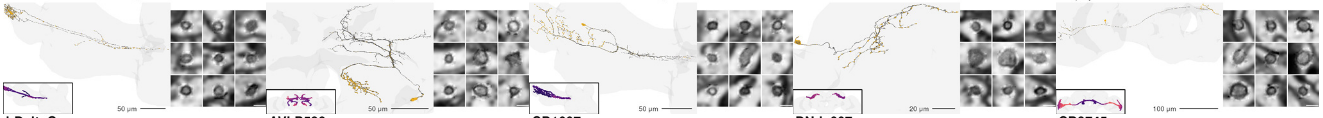


**hDeltaG**
CB intrinsic · soma 87.9th · 1,467

**AVLP586**
CB intrinsic · soma 87.9th · 731

**CB1097**
CB intrinsic · soma 87.9th · 1,006

**DNde007**
descending · soma 87.8th · 1,802

**CB3745**
CB intrinsic · soma 87.8th · 779

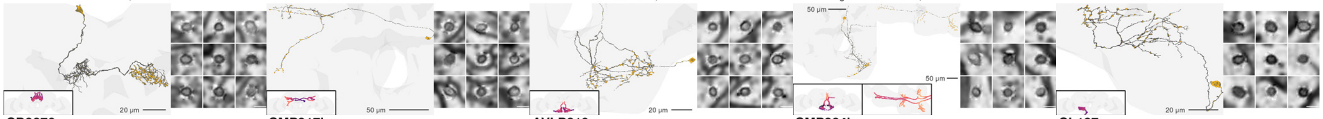


**CB3276**
CB intrinsic · soma 87.8th · 668

**SMP317b**
CB intrinsic · soma 87.8th · 919

**AVLP219**
CB intrinsic · soma 87.8th · 1,721

**SMP284b**
CB intrinsic · soma 87.8th · 951

**CL187**
CB intrinsic · soma 87.8th · 2,324

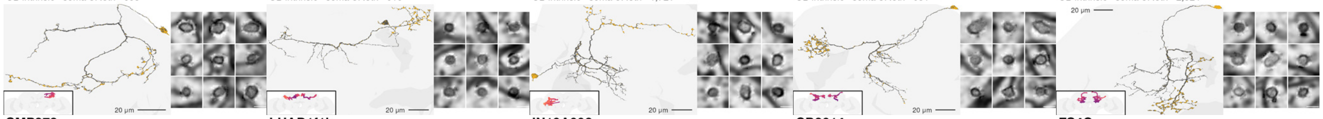


**SMP272**
CB intrinsic · soma 87.8th · 2,982

**LHAD1f1b**
CB intrinsic · soma 87.7th · 596

**IN19A008**
VNC intrinsic · soma 87.7th · 4,696

**CB2914**
CB intrinsic · soma 87.7th · 286

**FS4C**
CB intrinsic · soma 87.7th · 320

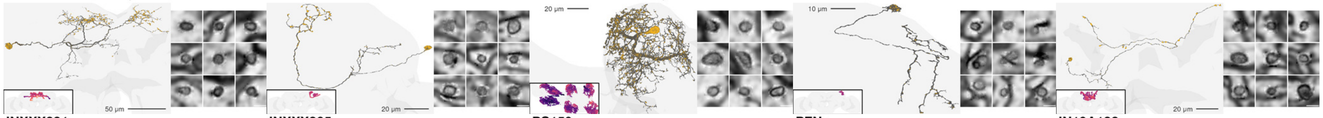


**INXXX331**
VNC intrinsic · soma 87.7th · 1,396

**INXXX265**
VNC intrinsic · soma 87.7th · 2,784

**PS150**
CB intrinsic · soma 87.7th · 456

**PFNa**
CB intrinsic · soma 87.7th · 609

**IN19A123**
VNC intrinsic · soma 87.7th · 1,528

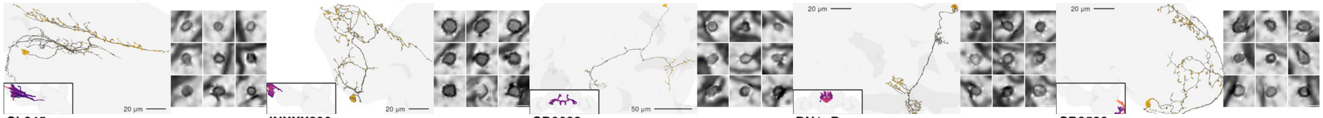


**CL345**
CB intrinsic · soma 87.7th · 2,035

**INXXX290**
VNC intrinsic · soma 87.7th · 1,340

**CB0032**
CB intrinsic · soma 87.6th · 3,876

**DN1pB**
CB intrinsic · soma 87.6th · 6,655 · CNMa, Dh31

**CB2526**
CB intrinsic · soma 87.6th · 685

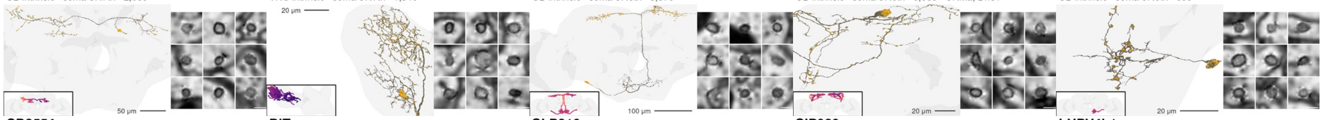


**CB2554**
CB intrinsic · soma 87.6th · 793

**BiT**
CB intrinsic · soma 87.6th · 4,981

**SLP319**
CB intrinsic · soma 87.6th · 801

**SIP089**
CB intrinsic · soma 87.6th · 867

**LHPV4b1**
CB intrinsic · soma 87.6th · 671

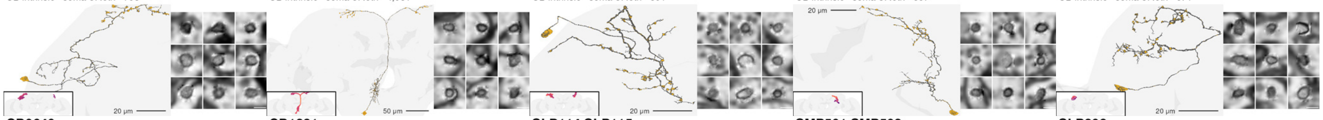


**CB0649**
CB intrinsic · soma 87.6th · 2,462

**CB1231**
CB intrinsic · soma 87.6th · 2,538

**SLP114,SLP115**
CB intrinsic · soma 87.5th · 1,228

**SMP501,SMP502**
CB intrinsic · soma 87.5th · 1,968

**SLP298**
CB intrinsic · soma 87.5th · 362

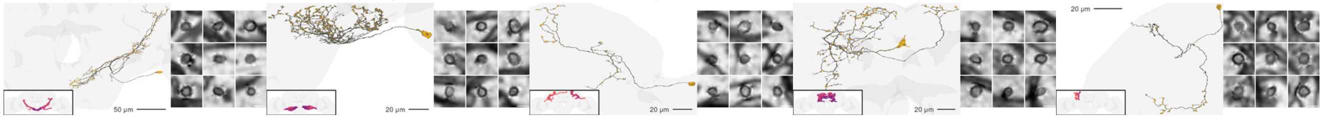

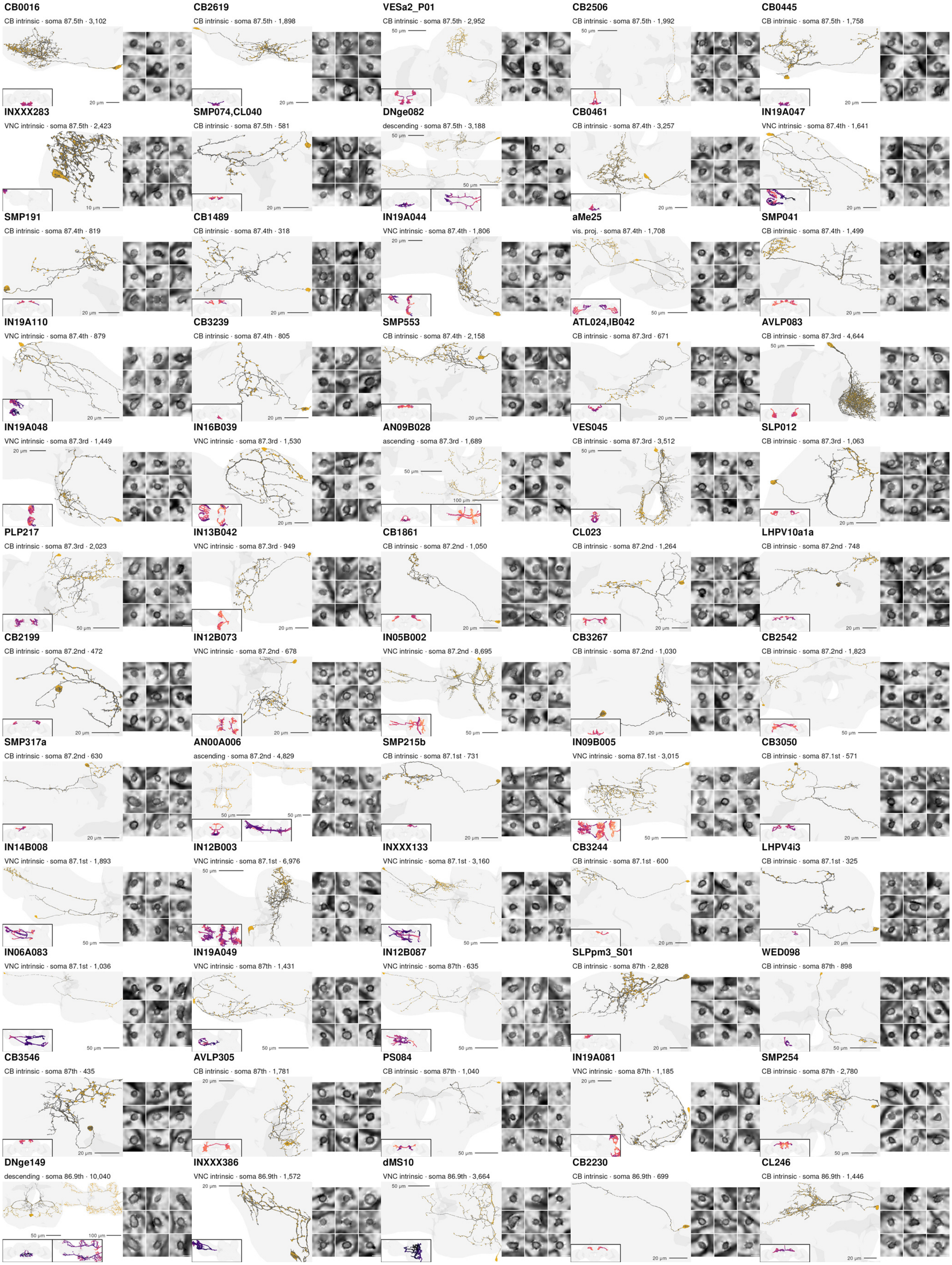

CB0016
CB intrinsic · soma 87.5th · 3,102
20 µm
CB2619
CB intrinsic · soma 87.5th · 1,898
20 µm
VESa2_P01
CB intrinsic · soma 87.5th · 2,952
50 µm
CB2506
CB intrinsic · soma 87.5th · 1,992
50 µm
CB0445
CB intrinsic · soma 87.5th · 1,758
20 µm
INXXX283
VNC intrinsic · soma 87.5th · 2,423
10 µm
SMP074,CL040
CB intrinsic · soma 87.5th · 581
20 µm
DNge082
descending · soma 87.5th · 3,188
50 µm
50 µm
CB0461
CB intrinsic · soma 87.4th · 3,257
20 µm
IN19A047
VNC intrinsic · soma 87.4th · 1,641
20 µm
SMP191
CB intrinsic · soma 87.4th · 819
20 µm
CB1489
CB intrinsic · soma 87.4th · 318
20 µm
IN19A044
VNC intrinsic · soma 87.4th · 1,806
20 µm
aMe25
vis. proj. · soma 87.4th · 1,708
50 µm
SMP041
CB intrinsic · soma 87.4th · 1,499
20 µm
IN19A110
VNC intrinsic · soma 87.4th · 879
20 µm
CB3239
CB intrinsic · soma 87.4th · 805
20 µm
SMP553
CB intrinsic · soma 87.4th · 2,158
20 µm
ATL024,IB042
CB intrinsic · soma 87.3rd · 671
20 µm
AVLP083
CB intrinsic · soma 87.3rd · 4,644
50 µm
IN19A048
VNC intrinsic · soma 87.3rd · 1,449
20 µm
IN16B039
VNC intrinsic · soma 87.3rd · 1,530
20 µm
AN09B028
ascending · soma 87.3rd · 1,689
50 µm
100 µm
VES045
CB intrinsic · soma 87.3rd · 3,512
50 µm
SLP012
CB intrinsic · soma 87.3rd · 1,063
20 µm
PLP217
CB intrinsic · soma 87.3rd · 2,023
50 µm
IN13B042
VNC intrinsic · soma 87.3rd · 949
20 µm
CB1861
CB intrinsic · soma 87.2nd · 1,050
20 µm
CL023
CB intrinsic · soma 87.2nd · 1,264
20 µm
LHPV10a1a
CB intrinsic · soma 87.2nd · 748
20 µm
CB2199
CB intrinsic · soma 87.2nd · 472
20 µm
IN12B073
VNC intrinsic · soma 87.2nd · 678
20 µm
IN05B002
VNC intrinsic · soma 87.2nd · 8,695
50 µm
CB3267
CB intrinsic · soma 87.2nd · 1,030
20 µm
CB2542
CB intrinsic · soma 87.2nd · 1,823
50 µm
SMP317a
CB intrinsic · soma 87.2nd · 630
20 µm
AN00A006
ascending · soma 87.2nd · 4,829
50 µm
50 µm
SMP215b
CB intrinsic · soma 87.1st · 731
20 µm
IN09B005
VNC intrinsic · soma 87.1st · 3,015
50 µm
CB3050
CB intrinsic · soma 87.1st · 571
20 µm
IN14B008
VNC intrinsic · soma 87.1st · 1,893
50 µm
IN12B003
VNC intrinsic · soma 87.1st · 6,976
50 µm
INXXX133
VNC intrinsic · soma 87.1st · 3,160
50 µm
CB3244
CB intrinsic · soma 87.1st · 600
20 µm
LHPV4i3
CB intrinsic · soma 87.1st · 325
20 µm
IN06A083
VNC intrinsic · soma 87.1st · 1,036
50 µm
IN19A049
VNC intrinsic · soma 87th · 1,431
50 µm
IN12B087
VNC intrinsic · soma 87th · 635
50 µm
SLPpm3_S01
CB intrinsic · soma 87th · 2,828
20 µm
WED098
CB intrinsic · soma 87th · 898
50 µm
CB3546
CB intrinsic · soma 87th · 435
20 µm
AVLP305
CB intrinsic · soma 87th · 1,781
20 µm
PS084
CB intrinsic · soma 87th · 1,040
50 µm
IN19A081
VNC intrinsic · soma 87th · 1,185
20 µm
SMP254
CB intrinsic · soma 87th · 2,780
50 µm
DNge149
descending · soma 86.9th · 10,040
50 µm
100 µm
INXXX386
VNC intrinsic · soma 86.9th · 1,572
20 µm
dMS10
VNC intrinsic · soma 86.9th · 3,664
50 µm
CB2230
CB intrinsic · soma 86.9th · 699
20 µm
CL246
CB intrinsic · soma 86.9th · 1,446
20 µm

**PLP142**
CB intrinsic · soma 86.9th · 1,110

**CB0980**
CB intrinsic · soma 86.9th · 1,393

**SMP569b**
CB intrinsic · soma 86.9th · 757

**SMP595**
CB intrinsic · soma 86.9th · 2,484

**INXXX341**
VNC intrinsic · soma 86.9th · 1,807

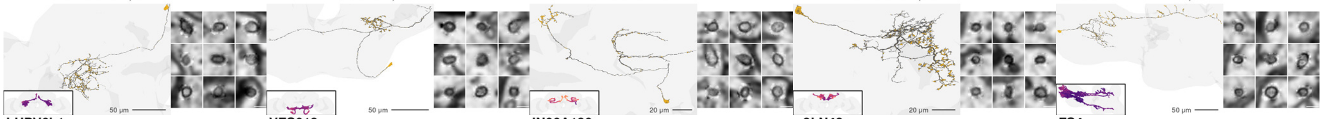


**LHPV6h1**
CB intrinsic · soma 86.8th · 640

**VES012**
CB intrinsic · soma 86.8th · 5,124

**IN06A139**
VNC intrinsic · soma 86.8th · 484

**v2LN42c**
CB intrinsic · soma 86.8th · 889

**FS4**
CB intrinsic · soma 86.8th · 256

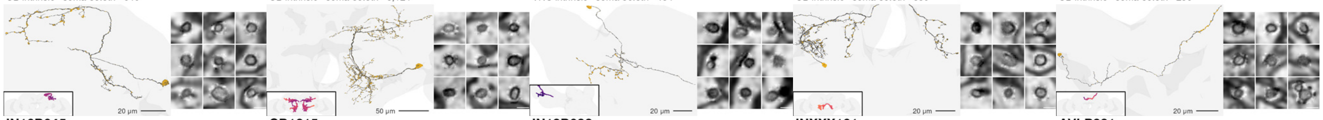


**IN16B045**
VNC intrinsic · soma 86.8th · 1,202

**CB1815**
CB intrinsic · soma 86.8th · 513

**IN12B022**
VNC intrinsic · soma 86.8th · 2,419

**INXXX161**
VNC intrinsic · soma 86.8th · 1,641

**AVLP381**
CB intrinsic · soma 86.8th · 730

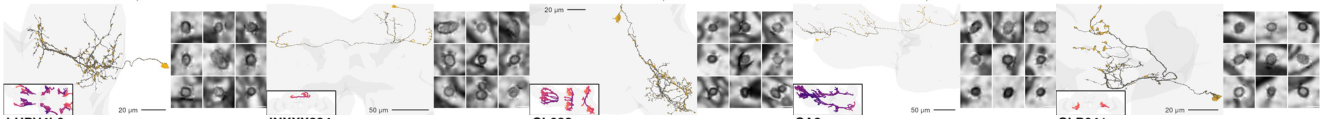


**LHPV4b9**
CB intrinsic · soma 86.8th · 549

**INXXX234**
VNC intrinsic · soma 86.7th · 1,503

**CL032**
CB intrinsic · soma 86.7th · 3,696

**SA2**
CB intrinsic · soma 86.7th · 553

**SLP041**
CB intrinsic · soma 86.7th · 844

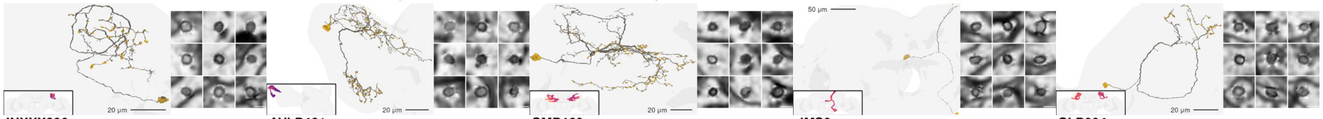


**INXXX390**
VNC intrinsic · soma 86.7th · 1,156

**AVLP461**
CB intrinsic · soma 86.7th · 1,551

**SMP469a**
CB intrinsic · soma 86.7th · 1,245

**dMS9**
ascending · soma 86.7th · 2,652

**SLP004**
CB intrinsic · soma 86.7th · 3,530

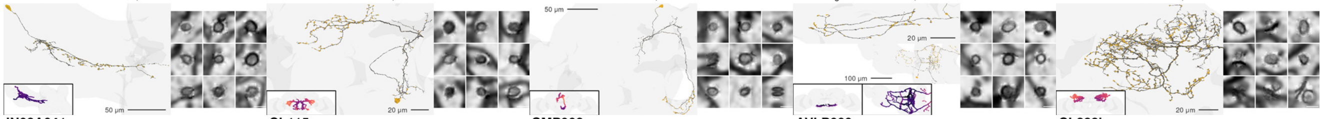


**IN08A041**
VNC intrinsic · soma 86.7th · 643

**CL115**
CB intrinsic · soma 86.7th · 1,948

**SMP098**
CB intrinsic · soma 86.6th · 428

**AVLP009**
CB intrinsic · soma 86.6th · 395

**CL283b**
CB intrinsic · soma 86.6th · 885

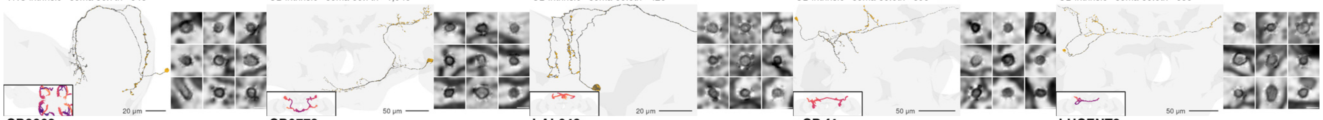


**CB3362**
CB intrinsic · soma 86.6th · 835

**CB0773**
CB intrinsic · soma 86.6th · 3,201

**LAL043a**
CB intrinsic · soma 86.6th · 657

**aSP-f4**
CB intrinsic · soma 86.6th · 680

**LHCENT2**
CB intrinsic · soma 86.6th · 3,596

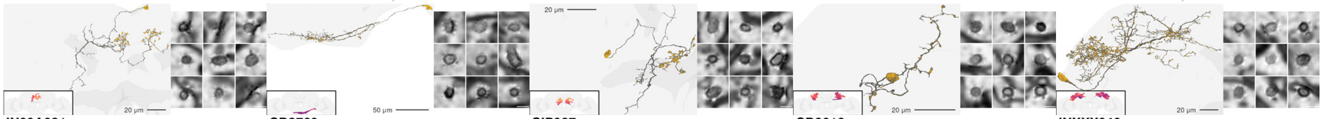


**IN09A081**
VNC intrinsic · soma 86.6th · 552

**CB2769**
CB intrinsic · soma 86.6th · 1,148

**SIP087**
CB intrinsic · soma 86.6th · 5,008

**CB2016**
CB intrinsic · soma 86.5th · 777

**INXXX949**
VNC intrinsic · soma 86.5th · 2,352

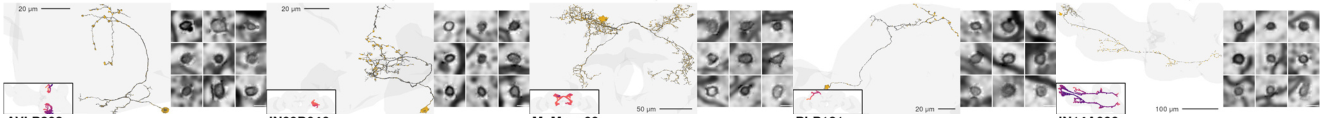


**AVLP302**
CB intrinsic · soma 86.5th · 1,532

**IN09B046**
VNC intrinsic · soma 86.5th · 746

**MeMe_e09**
OL intrinsic · soma 86.5th · 2,017

**PLP181**
CB intrinsic · soma 86.5th · 456

**IN14A009**
VNC intrinsic · soma 86.5th · 1,291

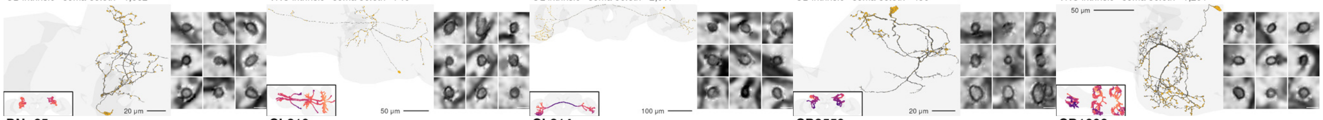


**DNp65**
descending · soma 86.5th · 2,420

**CL210**
CB intrinsic · soma 86.5th · 1,082

**CL214**
CB intrinsic · soma 86.5th · 1,991

**CB3559**
CB intrinsic · soma 86.5th · 1,121

**CB1006**
CB intrinsic · soma 86.4th · 422

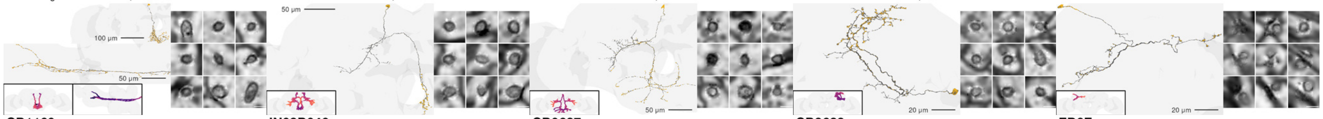


**CB1169**
CB intrinsic · soma 86.4th · 426

**IN03B049**
VNC intrinsic · soma 86.4th · 1,699

**CB0627**
CB intrinsic · soma 86.4th · 2,282

**CB3623**
CB intrinsic · soma 86.4th · 1,134

**FB6F**
CB intrinsic · soma 86.4th · 3,207

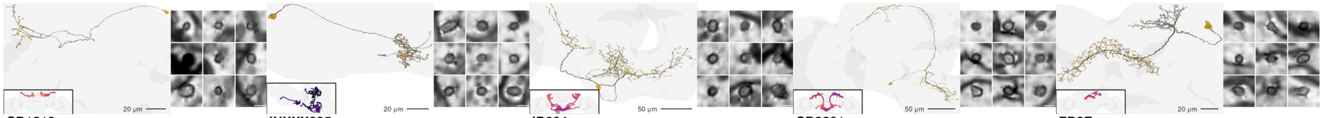


**CB1310**
CB intrinsic · soma 86.4th · 744

**INXXX835**
VNC intrinsic · soma 86.4th · 1,002

**IB094**
CB intrinsic · soma 86.4th · 2,162

**CB3221**
CB intrinsic · soma 86.4th · 722

**FB2E**
CB intrinsic · soma 86.4th · 1,208 · Mip, Tk

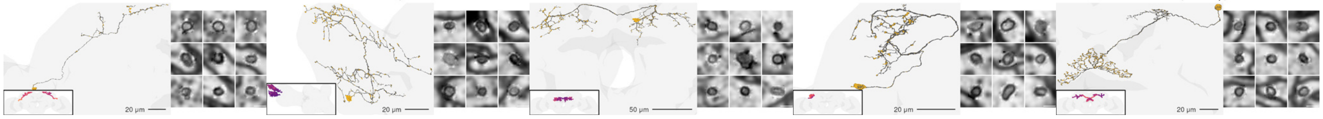

**CB3508**
CB intrinsic · soma 86.3rd · 956

**CB2671**
CB intrinsic · soma 86.3rd · 797

**SMP540**
CB intrinsic · soma 86.3rd · 1,498 · AstA

**Sm19**
OL intrinsic · soma 86.3rd · 592

**CB2165**
CB intrinsic · soma 86.3rd · 1,312

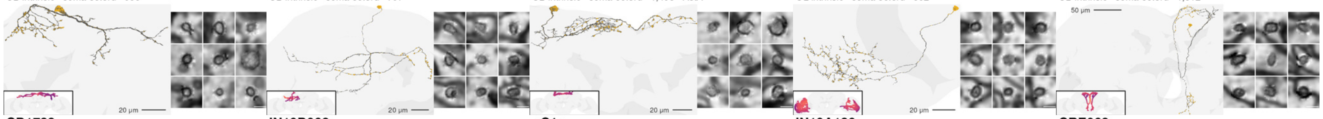


**CB1733**
CB intrinsic · soma 86.3rd · 812

**IN19B068**
VNC intrinsic · soma 86.3rd · 1,238

**pC1c**
CB intrinsic · soma 86.3rd · 2,085 · Dh44

**IN19A129**
VNC intrinsic · soma 86.3rd · 1,188

**CRE068**
CB intrinsic · soma 86.2nd · 883

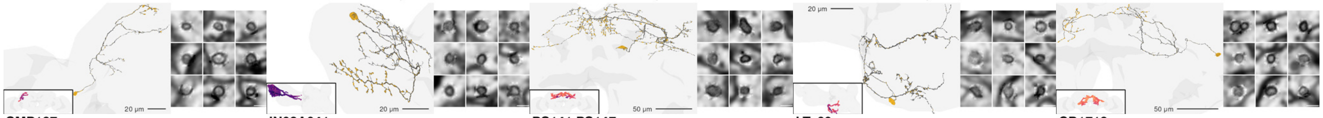


**SMP187**
CB intrinsic · soma 86.2nd · 978

**IN02A041**
VNC intrinsic · soma 86.2nd · 886

**PS141,PS147**
CB intrinsic · soma 86.2nd · 827

**LTe60**
vis. proj. · soma 86.2nd · 1,400

**CB1718**
CB intrinsic · soma 86.2nd · 890

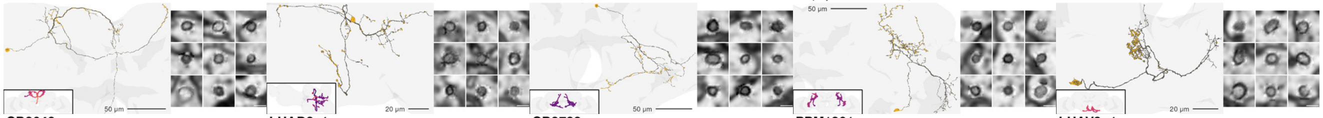


**CB2048**
CB intrinsic · soma 86.2nd · 600

**LHAD2c1**
CB intrinsic · soma 86.2nd · 1,400

**CB3738**
CB intrinsic · soma 86.2nd · 700

**PPM1201**
CB intrinsic · soma 86.1st · 2,576

**LHAV3p1**
CB intrinsic · soma 86.1st · 803

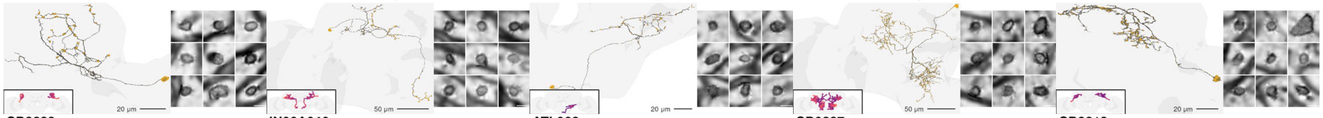


**CB2232**
CB intrinsic · soma 86.1st · 1,044

**IN06A040**
VNC intrinsic · soma 86.1st · 2,095

**ATL008**
CB intrinsic · soma 86.1st · 2,192

**CB0387**
CB intrinsic · soma 86.1st · 2,407

**CB2812**
CB intrinsic · soma 86.1st · 311

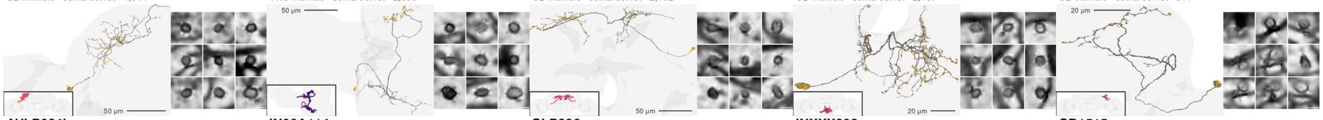


**AVLP024b**
CB intrinsic · soma 86.1st · 2,383

**IN06A114**
VNC intrinsic · soma 86.1st · 737

**SLP286**
CB intrinsic · soma 86.1st · 614

**INXXX808**
VNC intrinsic · soma 86.1st · 432

**CB1515**
CB intrinsic · soma 86th · 574

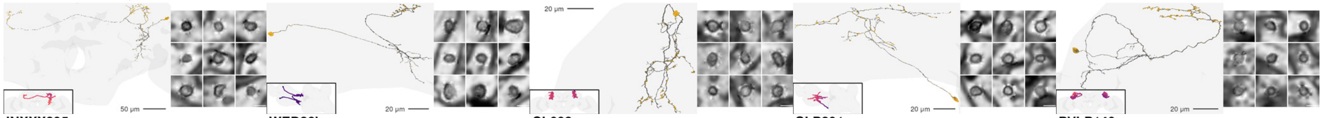


**INXXX295**
VNC intrinsic · soma 86th · 4,649

**WED26b**
CB intrinsic · soma 86th · 496

**CL093**
CB intrinsic · soma 86th · 2,503

**SLP291**
CB intrinsic · soma 86th · 568

**PVLP140**
CB intrinsic · soma 86th · 1,946

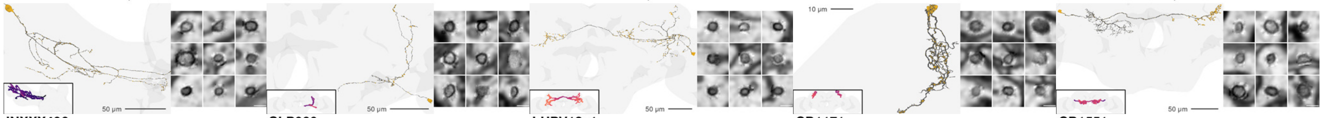


**INXXX406**
VNC intrinsic · soma 86th · 930

**SLP060**
CB intrinsic · soma 86th · 2,858

**LHPV12a1**
CB intrinsic · soma 86th · 3,745

**CB1171**
CB intrinsic · soma 86th · 710

**CB1551**
CB intrinsic · soma 86th · 875

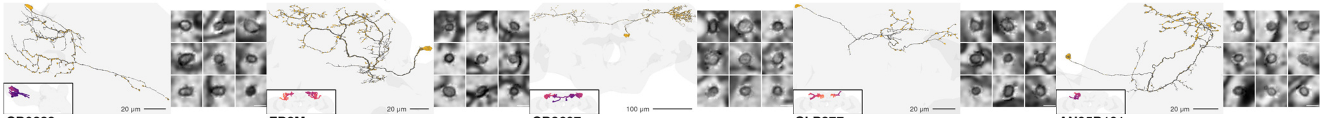


**CB0223**
CB intrinsic · soma 85.9th · 2,987

**FB2M**
CB intrinsic · soma 85.9th · 1,362

**CB3697**
CB intrinsic · soma 85.9th · 829

**SLP377**
CB intrinsic · soma 85.9th · 1,044

**AN05B101**
ascending · soma 85.9th · 11,426

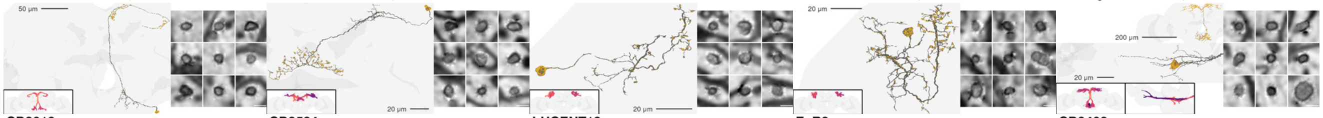


**CB2918**
CB intrinsic · soma 85.9th · 955

**CB3534**
CB intrinsic · soma 85.9th · 859

**LHCENT13**
CB intrinsic · soma 85.9th · 656

**ExR3**
CB intrinsic · soma 85.9th · 4,058

**CB3408**
CB intrinsic · soma 85.9th · 1,007

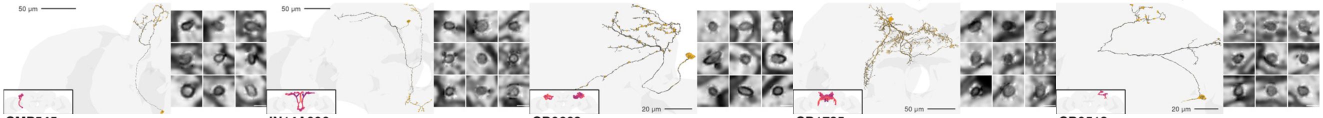


**SMP545**
CB intrinsic · soma 85.9th · 3,822

**IN14A006**
VNC intrinsic · soma 85.8th · 1,764

**CB0663**
CB intrinsic · soma 85.8th · 1,575

**CB1735**
CB intrinsic · soma 85.8th · 475

**CB0512**
CB intrinsic · soma 85.8th · 3,890

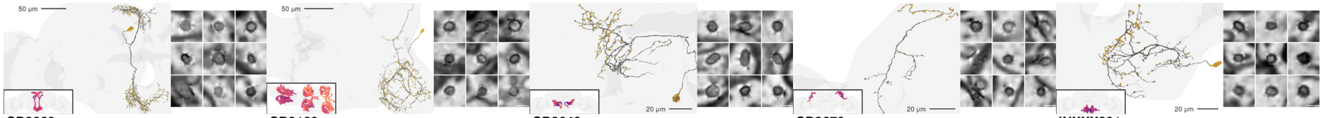


**CB3069**
CB intrinsic · soma 85.8th · 568

**CB3160**
CB intrinsic · soma 85.8th · 770

**CB3049**
CB intrinsic · soma 85.8th · 995

**CB3670**
CB intrinsic · soma 85.8th · 1,441

**INXXX301**
VNC intrinsic · soma 85.8th · 1,050

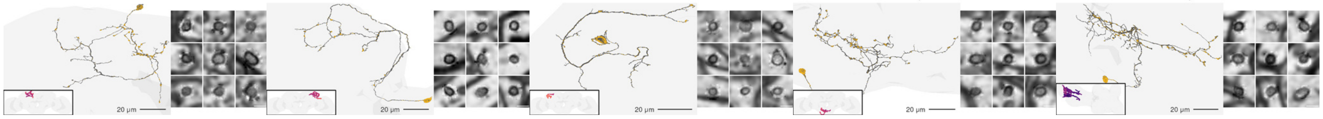

**INXXX326**
VNC intrinsic · soma 85.8th · 2,198

**DNg98**
descending · soma 85.7th · 8,914

**CB2060**
CB intrinsic · soma 85.7th · 544

**CB1155**
CB intrinsic · soma 85.7th · 964

**IN16B060**
VNC intrinsic · soma 85.7th · 936

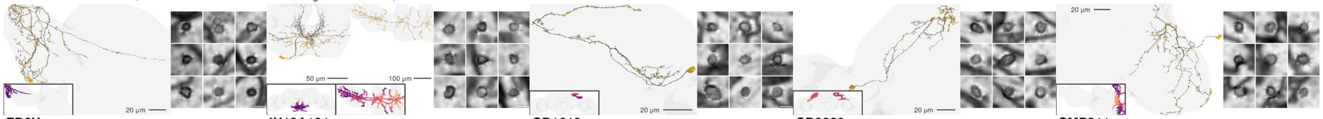


**FB6Y**
CB intrinsic · soma 85.7th · 1,336

**IN19A101**
VNC intrinsic · soma 85.7th · 1,020

**CB1619**
CB intrinsic · soma 85.7th · 524

**CB0029**
CB intrinsic · soma 85.7th · 1,631

**SMP311**
CB intrinsic · soma 85.7th · 1,416

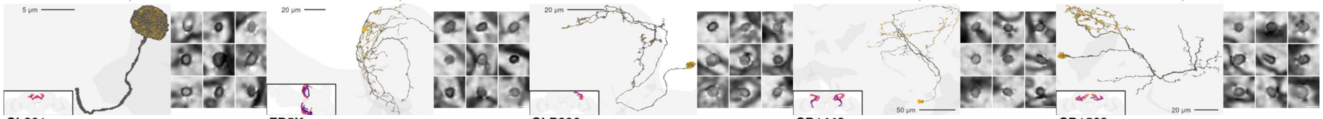


**CL201**
CB intrinsic · soma 85.7th · 2,049

**FB5K**
CB intrinsic · soma 85.7th · 1,606

**SLP290**
CB intrinsic · soma 85.6th · 528

**CB1442**
CB intrinsic · soma 85.6th · 672

**CB1568**
CB intrinsic · soma 85.6th · 613

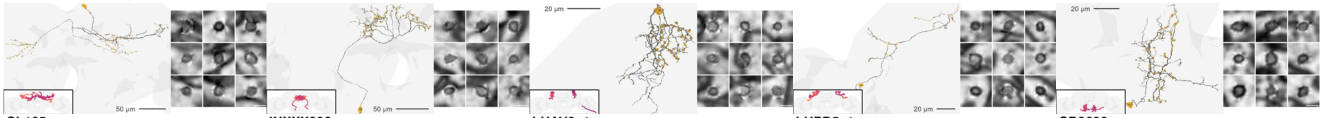


**CL165**
CB intrinsic · soma 85.6th · 758

**INXXX302**
VNC intrinsic · soma 85.6th · 2,686

**LHAV6e1**
CB intrinsic · soma 85.6th · 2,648

**LHPD5c1**
CB intrinsic · soma 85.6th · 1,466

**CB2636**
CB intrinsic · soma 85.6th · 2,584

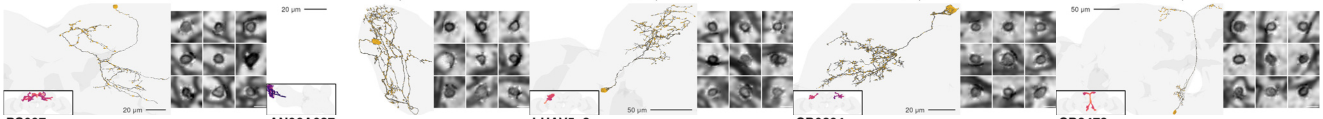


**PS097**
CB intrinsic · soma 85.6th · 798

**AN06A027**
ascending · soma 85.6th · 2,949

**LHAV5a2**
CB intrinsic · soma 85.5th · 336

**CB0294**
CB intrinsic · soma 85.5th · 3,136

**CB3473**
CB intrinsic · soma 85.5th · 1,454

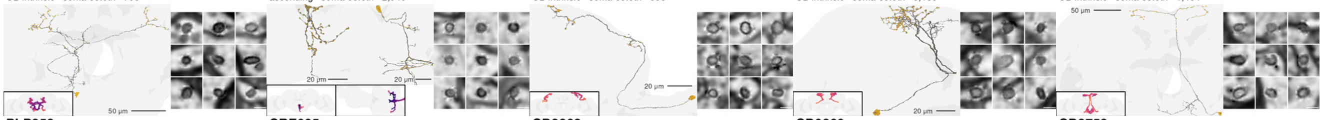


**PLP252**
CB intrinsic · soma 85.5th · 1,143

**CRE095**
CB intrinsic · soma 85.5th · 695

**CB2862**
CB intrinsic · soma 85.5th · 467

**CB0869**
CB intrinsic · soma 85.5th · 2,268

**CB2758**
CB intrinsic · soma 85.5th · 372

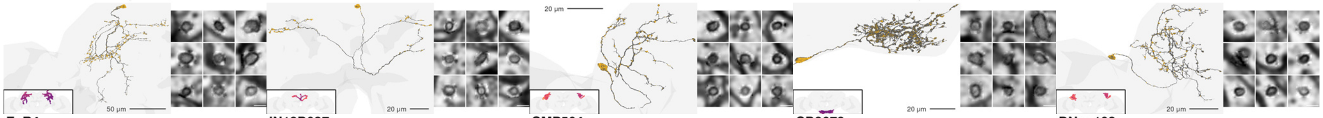


**ExR4**
CB intrinsic · soma 85.5th · 2,822

**IN18B037**
VNC intrinsic · soma 85.5th · 2,344

**SMP504**
CB intrinsic · soma 85.4th · 1,764

**CB3073**
CB intrinsic · soma 85.4th · 521

**DNge102**
descending · soma 85.4th · 3,198

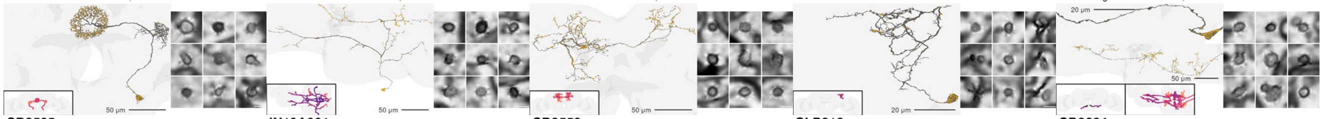


**CB2505**
CB intrinsic · soma 85.4th · 850

**IN19A061**
VNC intrinsic · soma 85.4th · 1,448

**CB3553**
CB intrinsic · soma 85.4th · 851

**SLP213**
CB intrinsic · soma 85.4th · 1,620

**CB2284**
CB intrinsic · soma 85.4th · 830

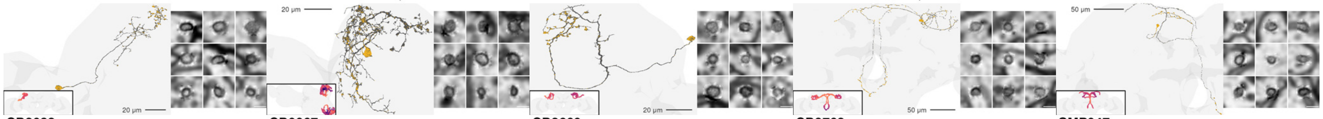


**CB2032**
CB intrinsic · soma 85.4th · 889

**CB0967**
CB intrinsic · soma 85.4th · 1,159

**CB2669**
CB intrinsic · soma 85.4th · 835

**CB3762**
CB intrinsic · soma 85.3rd · 708

**SMP047**
CB intrinsic · soma 85.3rd · 1,632

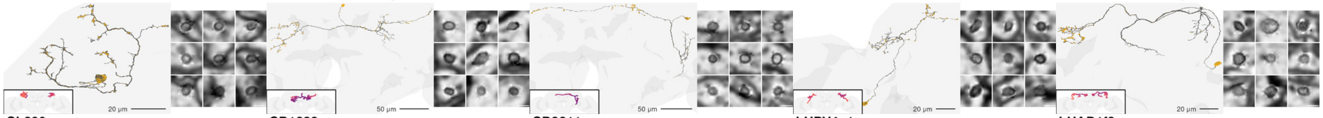


**CL290**
CB intrinsic · soma 85.3rd · 748

**CB1838**
CB intrinsic · soma 85.3rd · 729

**CB2211**
CB intrinsic · soma 85.3rd · 1,545

**LHPV4g1**
CB intrinsic · soma 85.3rd · 389

**LHAD1f3c**
CB intrinsic · soma 85.3rd · 694

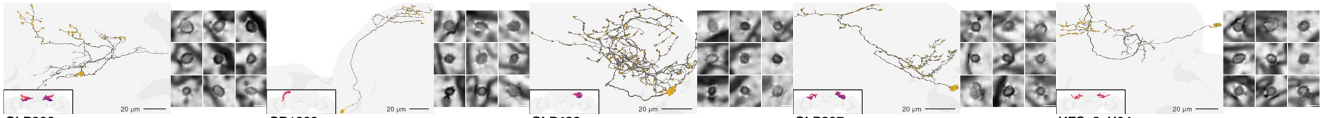


**SLP066**
CB intrinsic · soma 85.3rd · 4,189

**CB1909**
CB intrinsic · soma 85.3rd · 450

**SLP433**
CB intrinsic · soma 85.3rd · 598

**SLP307**
CB intrinsic · soma 85.2nd · 517

**VESa2_H04**
CB intrinsic · soma 85.2nd · 2,372

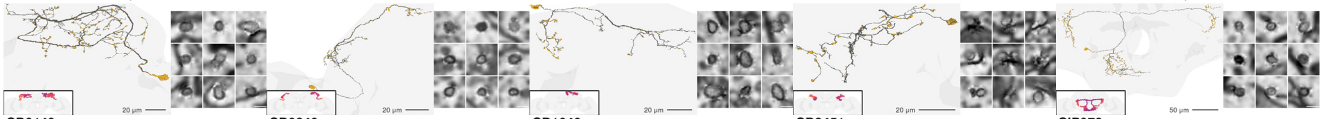


**CB0149**
CB intrinsic · soma 85.2nd · 1,189

**CB0340**
CB intrinsic · soma 85.2nd · 669

**CB1040**
CB intrinsic · soma 85.2nd · 616

**CB2451**
CB intrinsic · soma 85.2nd · 573

**SIP078**
CB intrinsic · soma 85.2nd · 962

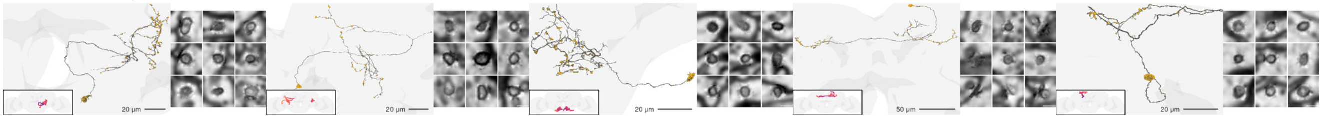

**CB1197**
CB intrinsic · soma 85.2nd · 606

**LAL013**
CB intrinsic · soma 85.2nd · 1,942

**CB2462**
CB intrinsic · soma 85.2nd · 521

**IN13B053**
VNC intrinsic · soma 85.1st · 1,070

**IN06B020**
VNC intrinsic · soma 85.1st · 2,246

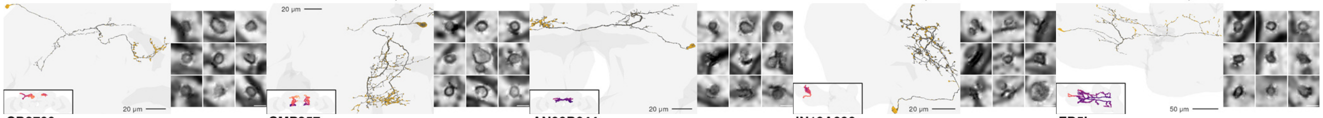


**CB2700**
CB intrinsic · soma 85.1st · 2,359

**SMP257**
CB intrinsic · soma 85.1st · 1,234

**AN09B044**
ascending · soma 85.1st · 850

**IN19A099**
VNC intrinsic · soma 85.1st · 688

**FB5I**
CB intrinsic · soma 85.1st · 2,424

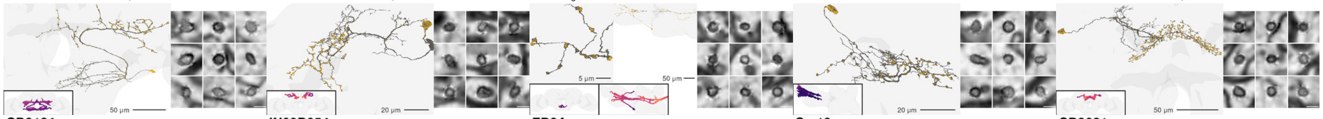


**CB3124**
CB intrinsic · soma 85.1st · 669

**IN09B054**
VNC intrinsic · soma 85.1st · 324

**FB3A**
CB intrinsic · soma 85.1st · 2,123

**Sm13**
OL intrinsic · soma 85th · 424

**CB3021**
CB intrinsic · soma 85th · 494

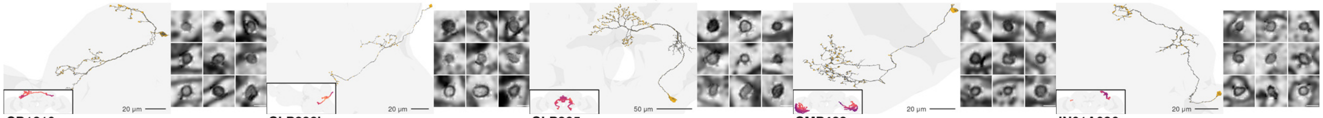


**CB1810**
CB intrinsic · soma 85th · 810

**SLP288b**
CB intrinsic · soma 85th · 593

**SLP365**
CB intrinsic · soma 85th · 1,345

**SMP422**
CB intrinsic · soma 85th · 994

**IN01A036**
VNC intrinsic · soma 85th · 2,088

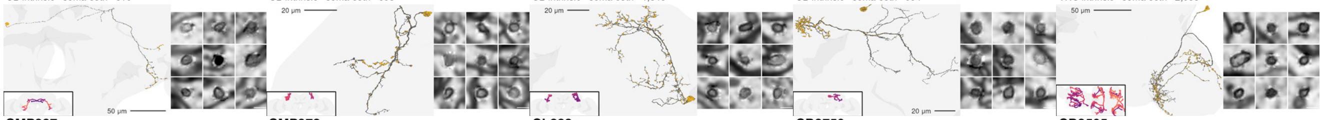


**SMP237**
CB intrinsic · soma 85th · 1,403

**SMP372**
CB intrinsic · soma 85th · 1,498

**CL283c**
CB intrinsic · soma 85th · 657

**CB2750**
CB intrinsic · soma 85th · 463

**CB3505**
CB intrinsic · soma 84.9th · 800

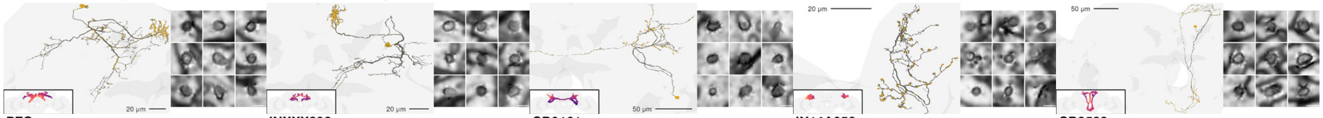


**PFGs**
CB intrinsic · soma 84.9th · 1,493 · Dh31, Mip

**INXXX292**
VNC intrinsic · soma 84.9th · 2,554

**CB0161**
CB intrinsic · soma 84.9th · 1,094

**IN14A058**
VNC intrinsic · soma 84.9th · 450

**CB3532**
CB intrinsic · soma 84.9th · 1,092

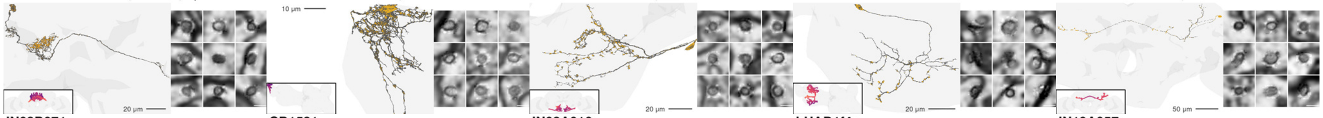


**IN03B071**
VNC intrinsic · soma 84.9th · 745

**CB1531**
CB intrinsic · soma 84.9th · 629

**IN08A010**
VNC intrinsic · soma 84.9th · 2,542

**LHAD1f4c**
CB intrinsic · soma 84.8th · 781

**IN19A057**
VNC intrinsic · soma 84.8th · 1,633

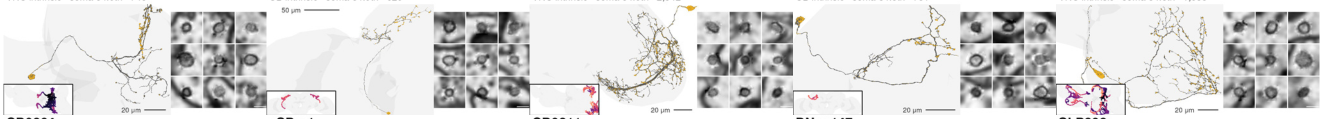


**CB0864**
CB intrinsic · soma 84.8th · 1,074

**aSP-g1**
CB intrinsic · soma 84.8th · 788

**CB0211**
CB intrinsic · soma 84.8th · 2,708

**DNge147**
descending · soma 84.8th · 1,778

**SLP398a**
CB intrinsic · soma 84.8th · 490

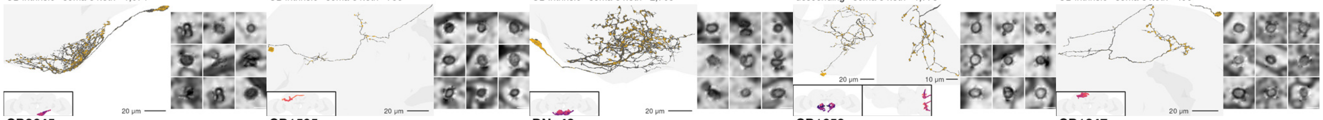


**CB2645**
CB intrinsic · soma 84.8th · 912

**CB1595**
CB intrinsic · soma 84.8th · 710

**DNp43**
descending · soma 84.8th · 5,679

**CB1658**
CB intrinsic · soma 84.7th · 703

**CB1247**
CB intrinsic · soma 84.7th · 896

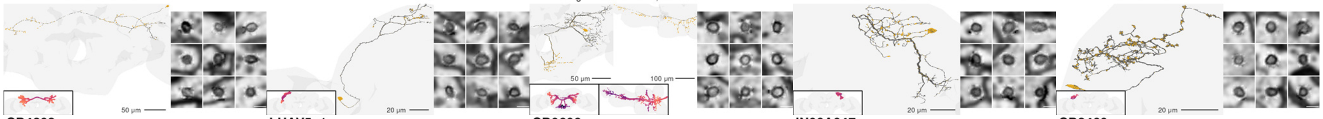


**CB4202**
CB intrinsic · soma 84.7th · 10,767

**LHAV5e1**
CB intrinsic · soma 84.7th · 938

**CB0606**
CB intrinsic · soma 84.7th · 2,669

**IN06A047**
VNC intrinsic · soma 84.7th · 1,262

**CB2460**
CB intrinsic · soma 84.7th · 306

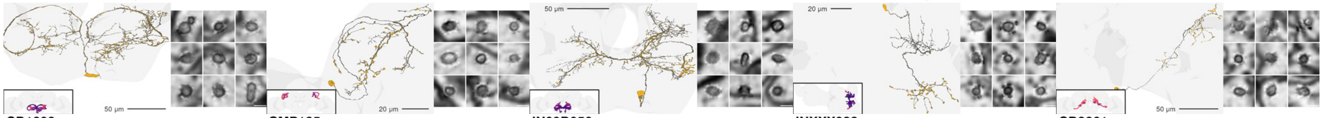


**CB1392**
CB intrinsic · soma 84.7th · 596

**SMP185**
CB intrinsic · soma 84.7th · 2,037

**IN09B050**
VNC intrinsic · soma 84.6th · 506

**INXXX923**
VNC intrinsic · soma 84.6th · 1,676

**CB2861**
CB intrinsic · soma 84.6th · 317

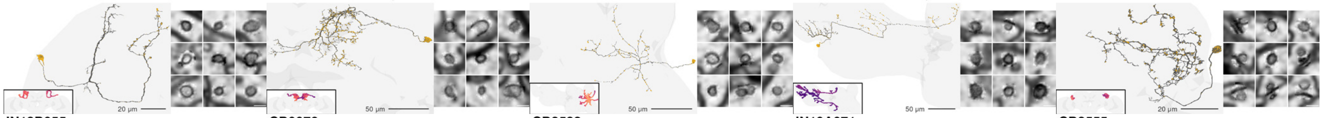


**IN13B055**
VNC intrinsic · soma 84.6th · 950

**CB0976**
CB intrinsic · soma 84.6th · 634

**CB2532**
CB intrinsic · soma 84.6th · 992

**IN19A071**
VNC intrinsic · soma 84.6th · 729

**CB2555**
CB intrinsic · soma 84.6th · 381

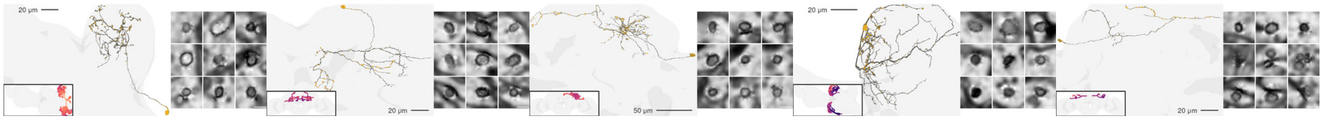

**IN27X005**
VNC intrinsic · soma 84.6th · 5,280

**AVLP079**
CB intrinsic · soma 84.6th · 8,812

**CB2989**
CB intrinsic · soma 84.6th · 471

**CB0094**
CB intrinsic · soma 84.5th · 871

**CL042**
CB intrinsic · soma 84.5th · 679

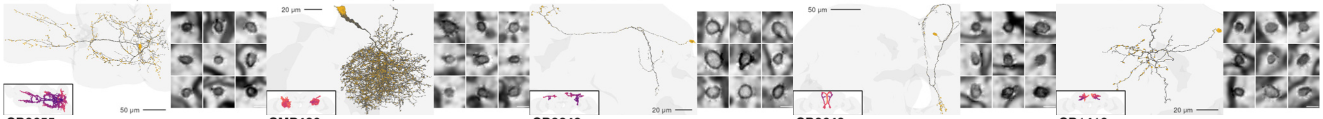


**CB3655**
CB intrinsic · soma 84.5th · 1,882

**SMP426**
CB intrinsic · soma 84.5th · 641

**CB3248**
CB intrinsic · soma 84.5th · 531

**CB2643**
CB intrinsic · soma 84.5th · 1,443

**CB1416**
CB intrinsic · soma 84.5th · 711

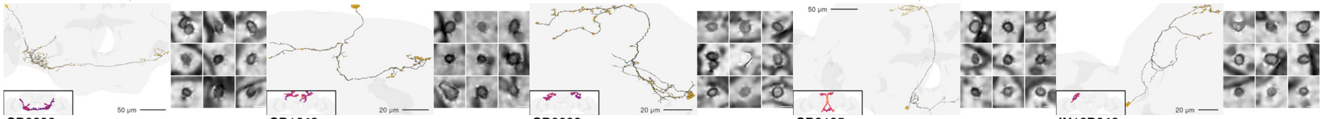


**CB0896**
CB intrinsic · soma 84.5th · 2,785

**CB1648**
CB intrinsic · soma 84.5th · 385

**CB0992**
CB intrinsic · soma 84.5th · 2,828

**CB2105**
CB intrinsic · soma 84.5th · 565

**IN16B040**
VNC intrinsic · soma 84.4th · 1,584

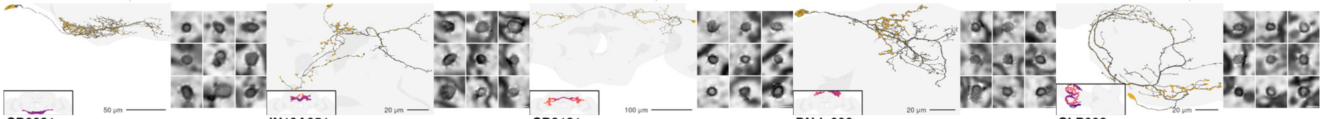


**CB0931**
CB intrinsic · soma 84.4th · 438

**IN19A051**
VNC intrinsic · soma 84.4th · 1,064

**CB3131**
CB intrinsic · soma 84.4th · 808

**DNde006**
descending · soma 84.4th · 4,185

**SLP003**
CB intrinsic · soma 84.4th · 5,650

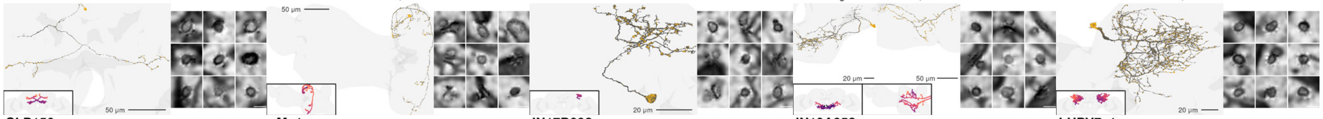


**SLP150**
CB intrinsic · soma 84.4th · 2,121

**aMe1**
vis. proj. · soma 84.4th · 906

**IN17B003**
VNC intrinsic · soma 84.4th · 5,153

**IN19A053**
VNC intrinsic · soma 84.4th · 1,368

**LHPV7a1a**
CB intrinsic · soma 84.3rd · 775

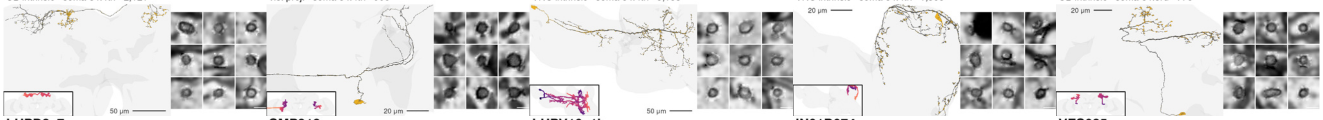


**LHPD2c7**
CB intrinsic · soma 84.3rd · 1,175

**SMP318**
CB intrinsic · soma 84.3rd · 716

**LHPV10a1b**
CB intrinsic · soma 84.3rd · 666

**IN01B074**
VNC intrinsic · soma 84.3rd · 432

**VES025**
CB intrinsic · soma 84.3rd · 2,148

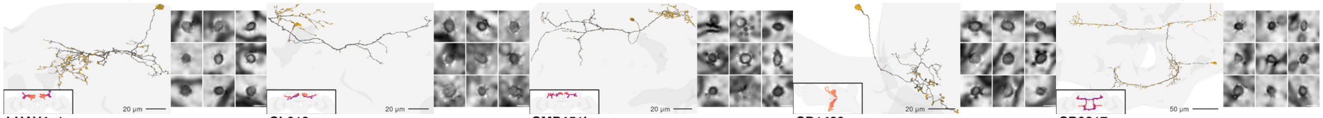


**LHAV4a1**
CB intrinsic · soma 84.3rd · 551

**CL013**
CB intrinsic · soma 84.3rd · 1,257

**SMP451b**
CB intrinsic · soma 84.3rd · 708

**CB1439**
CB intrinsic · soma 84.3rd · 985

**CB0317**
CB intrinsic · soma 84.3rd · 2,572

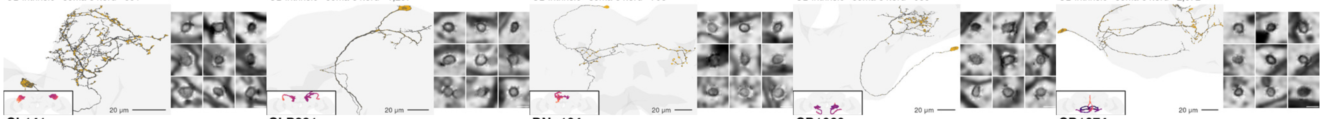


**CL141**
CB intrinsic · soma 84.2nd · 1,441

**SLP281**
CB intrinsic · soma 84.2nd · 928

**DNg104**
descending · soma 84.2nd · 6,688

**CB1060**
CB intrinsic · soma 84.2nd · 602

**CB1974**
CB intrinsic · soma 84.2nd · 1,183

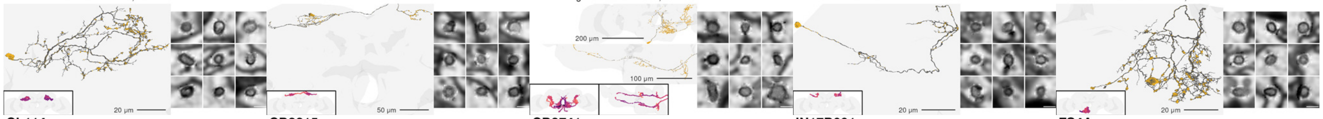


**CL114**
CB intrinsic · soma 84.2nd · 2,294

**CB2215**
CB intrinsic · soma 84.2nd · 898

**CB2741**
CB intrinsic · soma 84.2nd · 335

**IN17B001**
VNC intrinsic · soma 84.2nd · 6,916

**FS4A**
CB intrinsic · soma 84.1st · 320

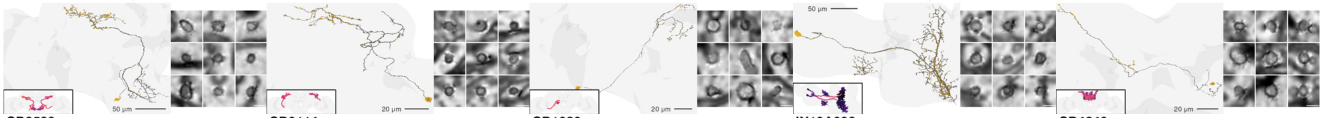


**CB2538**
CB intrinsic · soma 84.1st · 1,276

**CB0114**
CB intrinsic · soma 84.1st · 2,272

**CB1930**
CB intrinsic · soma 84.1st · 854

**IN19A093**
VNC intrinsic · soma 84.1st · 650

**CB4240**
CB intrinsic · soma 84.1st · 1,181

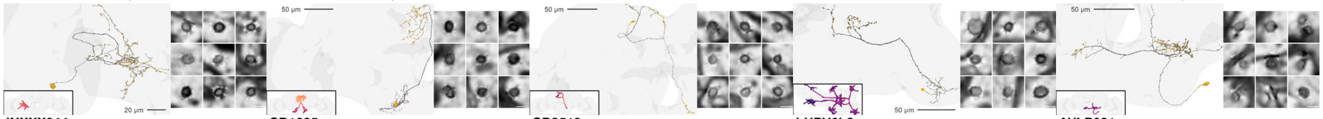


**INXXX944**
VNC intrinsic · soma 84.1st · 1,848

**CB1885**
CB intrinsic · soma 84.1st · 874

**CB3519**
CB intrinsic · soma 84.1st · 511

**LHPV6h2**
CB intrinsic · soma 84.1st · 467

**AVLP031**
CB intrinsic · soma 84th · 2,871

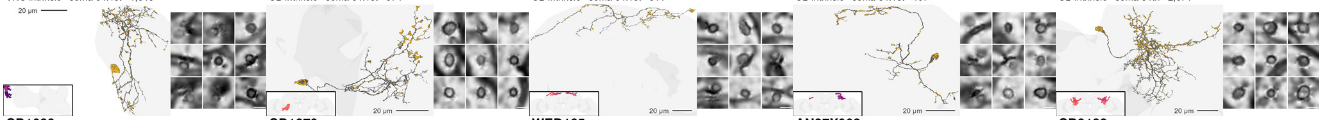


**CB1033**
CB intrinsic · soma 84th · 502

**CB1879**
CB intrinsic · soma 84th · 634

**WED165**
CB intrinsic · soma 84th · 1,749

**AN27X003**
ascending · soma 84th · 11,888

**CB3133**
CB intrinsic · soma 84th · 354

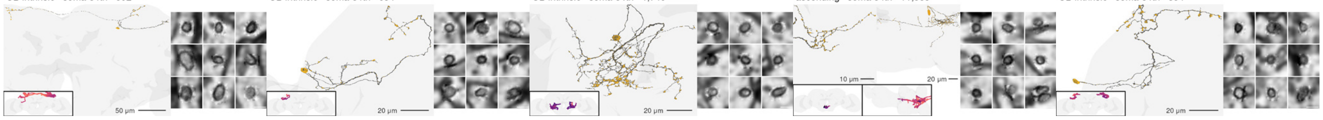

**CB2720** CB intrinsic · soma 84th · 457

**IN19A062** VNC intrinsic · soma 84th · 1,335

**PS160** CB intrinsic · soma 84th · 858

**INXXX963** VNC intrinsic · soma 84th · 1,657

**CL162** CB intrinsic · soma 83.9th · 633

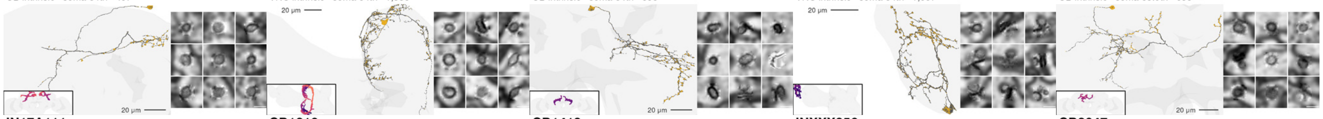


**IN17A111** VNC intrinsic · soma 83.9th · 1,090

**CB1816** CB intrinsic · soma 83.9th · 1,311

**CB1413** CB intrinsic · soma 83.9th · 538

**INXXX856** VNC intrinsic · soma 83.9th · 916

**CB2947** CB intrinsic · soma 83.9th · 460

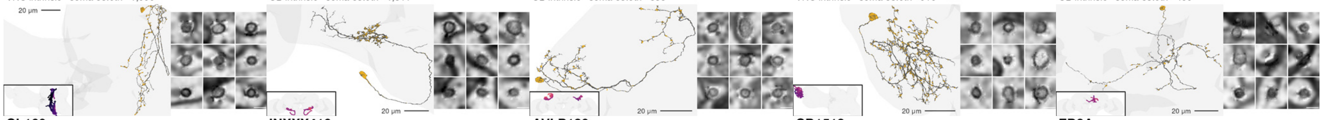


**CL160a** CB intrinsic · soma 83.9th · 794

**INXXX419** VNC intrinsic · soma 83.9th · 1,328

**AVLP180** CB intrinsic · soma 83.9th · 1,025

**CB1518** CB intrinsic · soma 83.9th · 875

**FB8A** CB intrinsic · soma 83.8th · 1,007

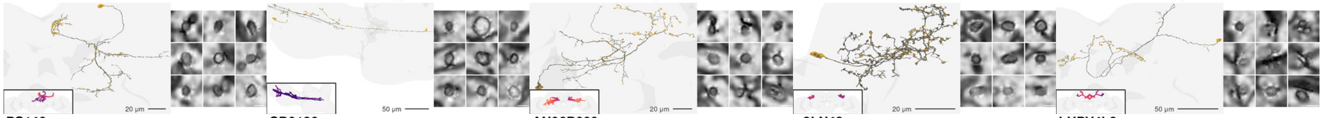


**PS146** CB intrinsic · soma 83.8th · 1,692

**CB0136** CB intrinsic · soma 83.8th · 1,663

**AN06B999** ascending · soma 83.8th · 1,238

**v2LN42a** CB intrinsic · soma 83.8th · 661

**LHPV4b3** CB intrinsic · soma 83.8th · 770

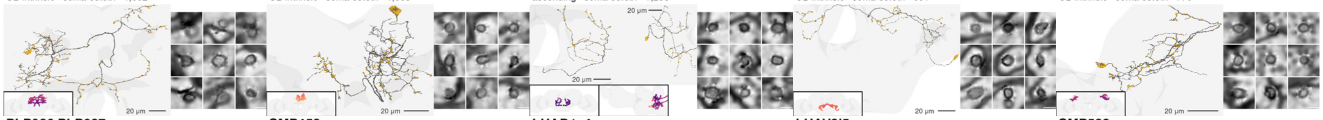


**PLP026,PLP027** CB intrinsic · soma 83.8th · 741

**SMP452** CB intrinsic · soma 83.8th · 560

**LHAD1a4c** CB intrinsic · soma 83.8th · 512

**LHAV2i5** CB intrinsic · soma 83.8th · 991

**SMP532a** CB intrinsic · soma 83.8th · 1,556

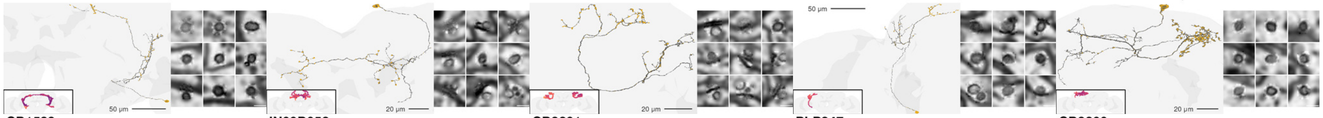


**CB1523** CB intrinsic · soma 83.7th · 665

**IN09B052** VNC intrinsic · soma 83.7th · 299

**CB3291** CB intrinsic · soma 83.7th · 515

**PLP247** CB intrinsic · soma 83.7th · 1,619

**CB3200** CB intrinsic · soma 83.7th · 735

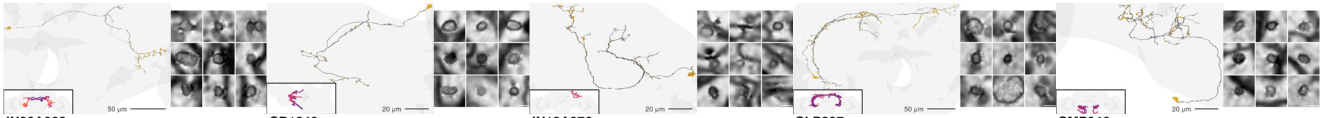


**IN06A063** VNC intrinsic · soma 83.7th · 971

**CB1949** CB intrinsic · soma 83.7th · 708

**IN19A076** VNC intrinsic · soma 83.7th · 1,422

**SLP207** CB intrinsic · soma 83.7th · 1,750

**SMP046** CB intrinsic · soma 83.7th · 1,189

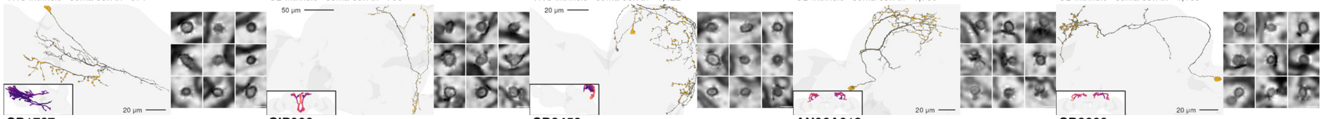


**CB1767** CB intrinsic · soma 83.7th · 786

**SIP006** CB intrinsic · soma 83.6th · 1,348

**CB3450** CB intrinsic · soma 83.6th · 1,068

**AN06A018** ascending · soma 83.6th · 1,117

**CB3900** CB intrinsic · soma 83.6th · 387

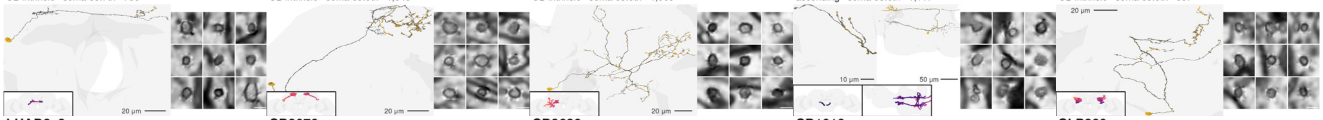


**LHAD2c3a** CB intrinsic · soma 83.6th · 998

**CB3076** CB intrinsic · soma 83.6th · 530

**CB3626** CB intrinsic · soma 83.6th · 908

**CB1016** CB intrinsic · soma 83.6th · 686

**SLP269** CB intrinsic · soma 83.6th · 1,454

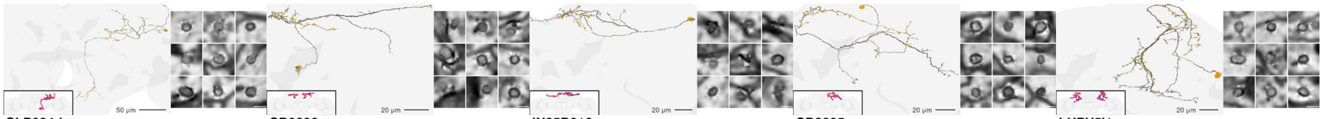


**SLP024d** CB intrinsic · soma 83.6th · 464

**CB0396** CB intrinsic · soma 83.6th · 806

**IN05B016** VNC intrinsic · soma 83.5th · 3,152

**CB2995** CB intrinsic · soma 83.5th · 652

**LHPV5l1** CB intrinsic · soma 83.5th · 2,248

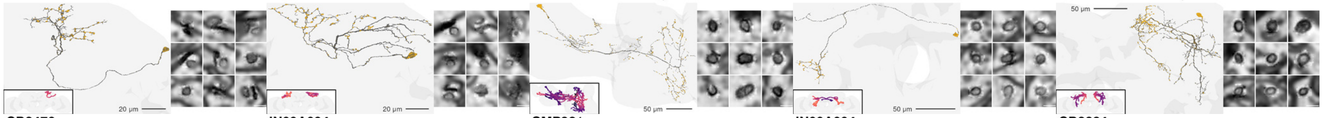


**CB2476** CB intrinsic · soma 83.5th · 543

**IN09A094** VNC intrinsic · soma 83.5th · 598

**SMP321** CB intrinsic · soma 83.5th · 805

**IN00A004** VNC intrinsic · soma 83.5th · 3,600

**CB2384** CB intrinsic · soma 83.5th · 715

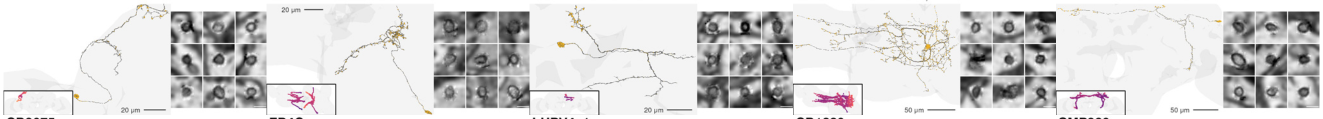


**CB3075** CB intrinsic · soma 83.5th · 378

**FB4C** CB intrinsic · soma 83.4th · 2,746

**LHPV4e1** CB intrinsic · soma 83.4th · 1,006

**CB1220** CB intrinsic · soma 83.4th · 732

**SMP339** CB intrinsic · soma 83.4th · 1,809

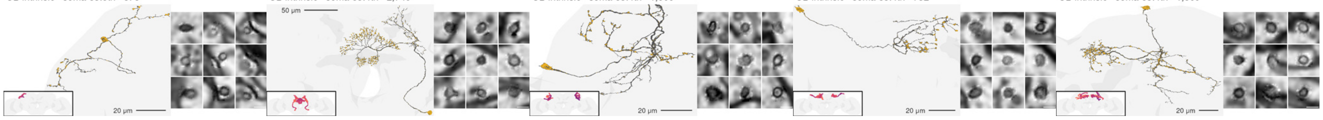

**PVLP011**
CB intrinsic · soma 83.4th · 5,720

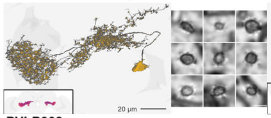


**IN13B052**
VNC intrinsic · soma 83.4th · 615

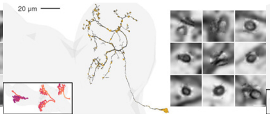


**CB0944**
CB intrinsic · soma 83.4th · 1,259

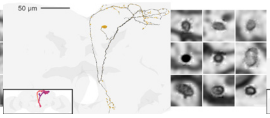


**CB2952**
CB intrinsic · soma 83.4th · 705

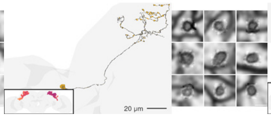


**AN09B040**
ascending · soma 83.4th · 773

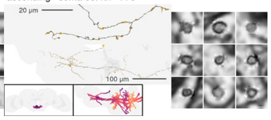


**PVLP003**
CB intrinsic · soma 83.4th · 851

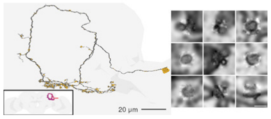

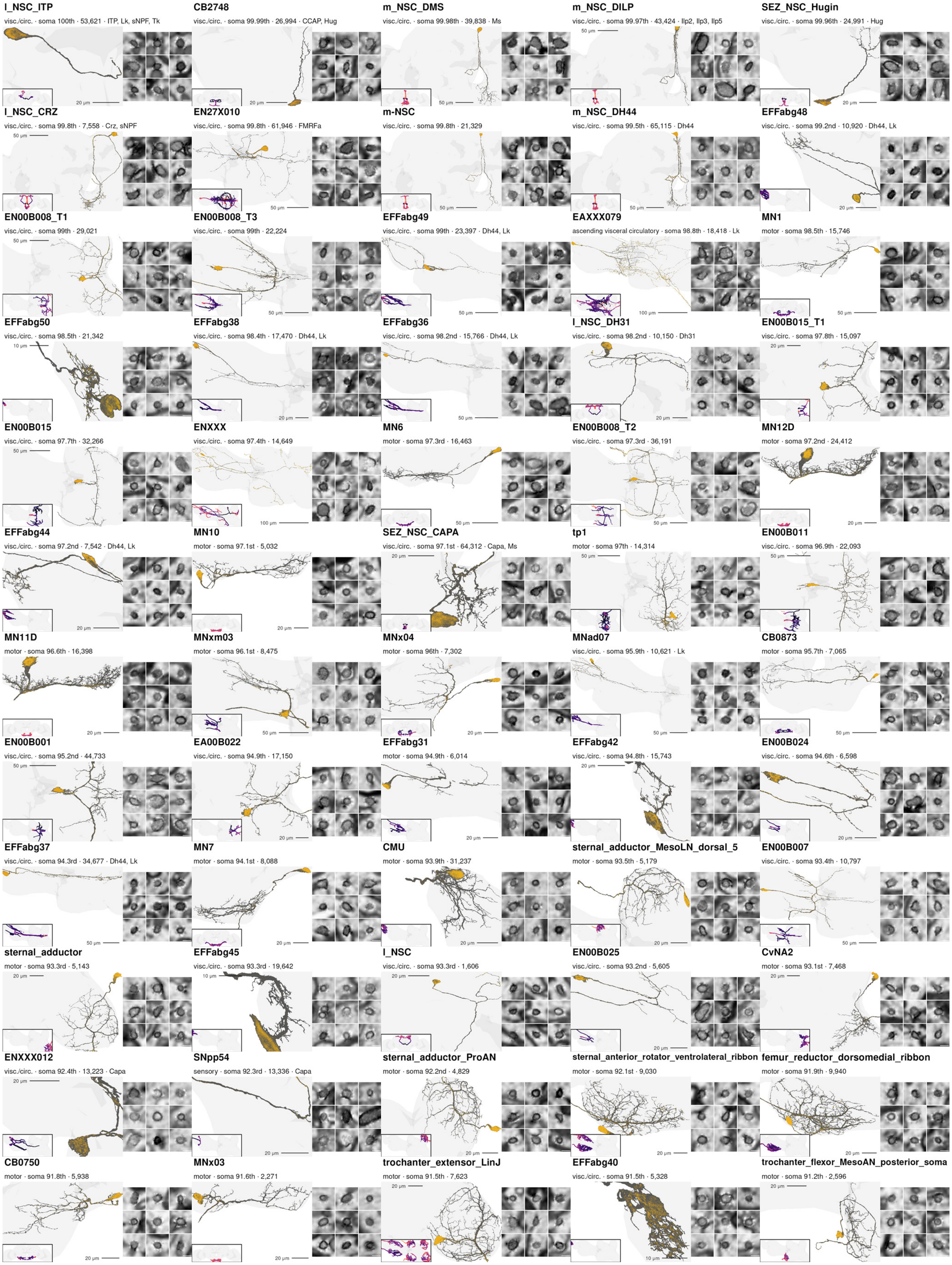

l_NSC_ITP
visc./circ. · soma 100th · 53,621 · ITP, Lk, sNPF, Tk
20 µm
CB2748
visc./circ. · soma 99.99th · 26,994 · CCAP, Hug
20 µm
m_NSC_DMS
visc./circ. · soma 99.98th · 39,838 · Ms
50 µm
m_NSC_DILP
visc./circ. · soma 99.97th · 43,424 · Ilp2, Ilp3, Ilp5
50 µm
SEZ_NSC_Hugin
visc./circ. · soma 99.96th · 24,991 · Hug
20 µm
l_NSC_CRZ
visc./circ. · soma 99.8th · 7,558 · Crz, sNPF
50 µm
EN27X010
visc./circ. · soma 99.8th · 61,946 · FMRFa
50 µm
m-NSC
visc./circ. · soma 99.8th · 21,329
50 µm
m_NSC_DH44
visc./circ. · soma 99.5th · 65,115 · Dh44
50 µm
EFFabg48
visc./circ. · soma 99.2nd · 10,920 · Dh44, Lk
20 µm
EN00B008_T1
visc./circ. · soma 99th · 29,021
50 µm
EN00B008_T3
visc./circ. · soma 99th · 22,224
50 µm
EFFabg49
visc./circ. · soma 99th · 23,397 · Dh44, Lk
50 µm
EAXXX079
ascending visceral circulatory · soma 98.8th · 18,418 · Lk
100 µm
MN1
motor · soma 98.5th · 15,746
50 µm
EFFabg50
visc./circ. · soma 98.5th · 21,342
10 µm
EFFabg38
visc./circ. · soma 98.4th · 17,470 · Dh44, Lk
20 µm
EFFabg36
visc./circ. · soma 98.2nd · 15,766 · Dh44, Lk
50 µm
l_NSC_DH31
visc./circ. · soma 98.2nd · 10,150 · Dh31
20 µm
EN00B015_T1
visc./circ. · soma 97.8th · 15,097
20 µm
EN00B015
visc./circ. · soma 97.7th · 32,266
50 µm
ENXXX
visc./circ. · soma 97.4th · 14,649
100 µm
MN6
motor · soma 97.3rd · 16,463
50 µm
EN00B008_T2
visc./circ. · soma 97.3rd · 36,191
50 µm
MN12D
motor · soma 97.2nd · 24,412
20 µm
EFFabg44
visc./circ. · soma 97.2nd · 7,542 · Dh44, Lk
20 µm
MN10
motor · soma 97.1st · 5,032
20 µm
SEZ_NSC_CAPA
visc./circ. · soma 97.1st · 64,312 · Capa, Ms
20 µm
tp1
motor · soma 97th · 14,314
50 µm
EN00B011
visc./circ. · soma 96.9th · 22,093
50 µm
MN11D
motor · soma 96.6th · 16,398
20 µm
MNxm03
motor · soma 96.1st · 8,475
50 µm
MNx04
motor · soma 96th · 7,302
20 µm
MNad07
visc./circ. · soma 95.9th · 10,621 · Lk
50 µm
CB0873
motor · soma 95.7th · 7,065
50 µm
EN00B001
visc./circ. · soma 95.2nd · 44,733
50 µm
EA00B022
visc./circ. · soma 94.9th · 17,150
20 µm
EFFabg31
motor · soma 94.9th · 6,014
20 µm
EFFabg42
visc./circ. · soma 94.8th · 15,743
20 µm
EN00B024
visc./circ. · soma 94.6th · 6,598
20 µm
EFFabg37
visc./circ. · soma 94.3rd · 34,677 · Dh44, Lk
50 µm
MN7
motor · soma 94.1st · 8,088
20 µm
CMU
motor · soma 93.9th · 31,237
20 µm
sternal_adductor_MesoLN_dorsal_5
motor · soma 93.5th · 5,179
20 µm
EN00B007
visc./circ. · soma 93.4th · 10,797
50 µm
sternal_adductor
motor · soma 93.3rd · 5,143
20 µm
EFFabg45
visc./circ. · soma 93.3rd · 19,642
10 µm
l_NSC
visc./circ. · soma 93.3rd · 1,606
20 µm
EN00B025
visc./circ. · soma 93.2nd · 5,605
20 µm
CvNA2
motor · soma 93.1st · 7,468
20 µm
ENXXX012
visc./circ. · soma 92.4th · 13,223 · Capa
20 µm
SNpp54
sensory · soma 92.3rd · 13,336 · Capa
20 µm
sternal_adductor_ProAN
motor · soma 92.2nd · 4,829
20 µm
sternal_anterior_rotator_ventrolateral_ribbon
motor · soma 92.1st · 9,030
20 µm
femur_reductor_dorsomedial_ribbon
motor · soma 91.9th · 9,940
20 µm
CB0750
motor · soma 91.8th · 5,938
20 µm
MNx03
motor · soma 91.6th · 2,271
20 µm
trochanter_extensor_LinJ
motor · soma 91.5th · 7,623
20 µm
EFFabg40
visc./circ. · soma 91.5th · 5,328
10 µm
trochanter_flexor_MesoAN_posterior_soma
motor · soma 91.2th · 2,596
20 µm

**EFFabg30**
motor · soma 91.1th · 3,842

**EFFabg39**
visc./circ. · soma 90.9th · 10,330

**EFFabg95f**
motor · soma 90.9th · 17,279

**DProN9**
motor · soma 90.9th · 10,636

**EN00B010**
visc./circ. · soma 90.6th · 41,925

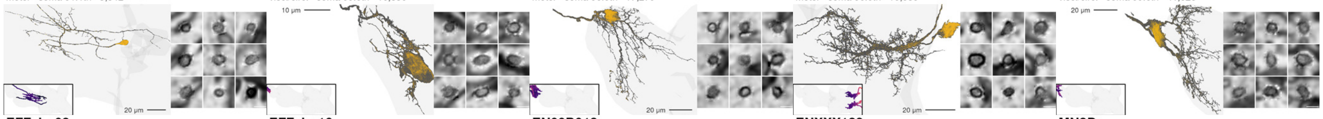


**EFFabg08**
motor · soma 90.5th · 5,380

**EFFabg16**
motor · soma 90.3rd · 4,388

**EN00B013**
visc./circ. · soma 90.3rd · 16,023

**ENXXX128**
visc./circ. · soma 90.2nd · 4,820

**MN2Da**
motor · soma 90.1st · 3,730

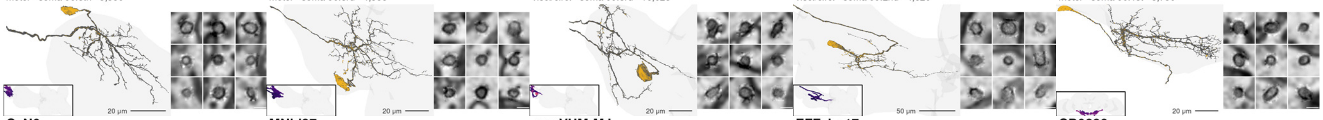


**CvN9**
motor · soma 90th · 7,274

**MNhl87**
motor · soma 89.9th · 2,022

**mesVUM-MJ**
visc./circ. · soma 89.6th · 18,300

**EFFabg17**
motor · soma 89.3rd · 2,775

**CB0886**
motor · soma 89.2nd · 4,666

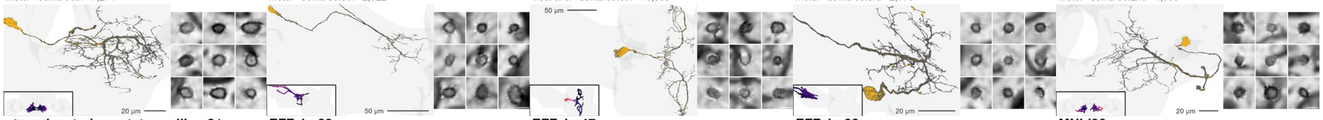


**sternal_anterior_rotator_miller_31**
motor · soma 89.2nd · 11,116

**EFFabg33**
motor · soma 89.1st · 2,413

**EFFabg47**
visc./circ. · soma 88.9th · 8,396 · Dh44, Lk

**EFFabg32**
motor · soma 88.7th · 4,250

**MNhl88**
motor · soma 88.6th · 1,744

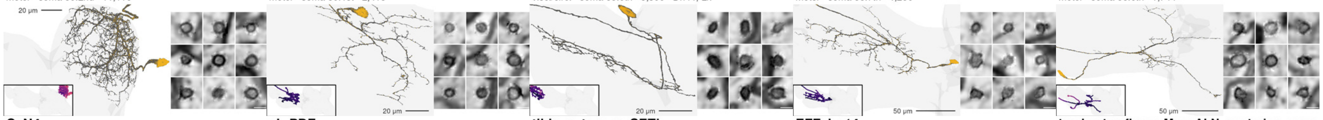


**CvN4**
motor · soma 88.6th · 8,650

**ab-PDF**
visc./circ. · soma 88.2nd · 20,392

**tibia_extensor_SETi**
motor · soma 88th · 13,331

**EFFabg14**
motor · soma 88th · 3,800

**trochanter_flexor_MesoALN_posterior_soma**
motor · soma 88th · 1,818

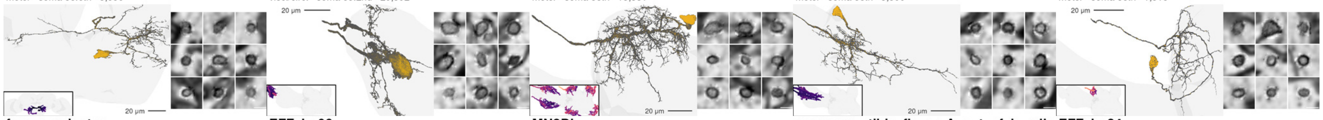


**femur_reductor**
motor · soma 87.9th · 6,456

**EFFabg06**
motor · soma 87.8th · 7,080

**MN2Db**
motor · soma 87.8th · 6,634

**accessory_tibia_flexor_A_out_of_bundle**
motor · soma 87.8th · 5,278

**EFFabg34**
motor · soma 87.4th · 2,554

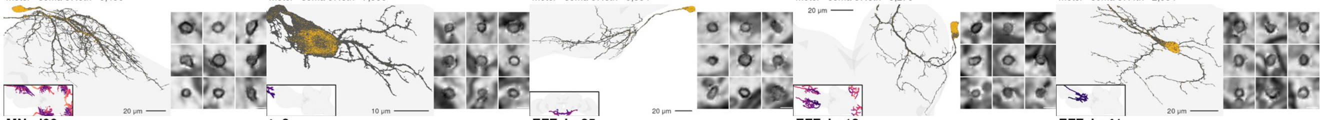


**MNad09**
visc./circ. · soma 87.3rd · 7,018

**tp2**
motor · soma 87.3rd · 12,496

**EFFabg25**
motor · soma 87.2nd · 2,231

**EFFabg12**
motor · soma 87.1st · 2,033

**EFFabg41**
visc./circ. · soma 87.1st · 30,797

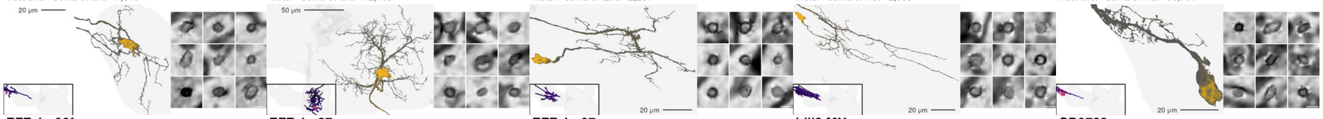


**EFFabg96f**
motor · soma 87th · 6,264

**EFFabg27**
motor · soma 87th · 3,707

**EFFabg07**
motor · soma 86.3rd · 3,568

**hiii2 MN**
motor · soma 86.2nd · 2,361

**CB0723**
motor · soma 86.2nd · 3,365

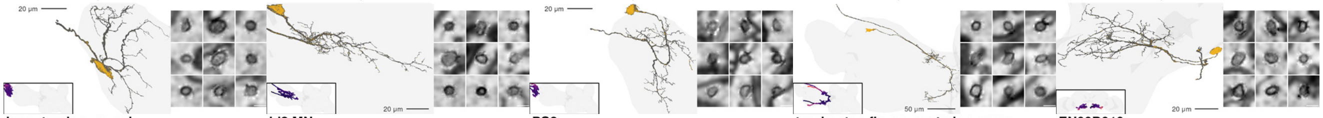


**long_tendon_muscle**
motor · soma 85.8th · 4,410

**hi2 MN**
motor · soma 85.5th · 1,953

**PS2**
motor · soma 85.3rd · 5,220

**trochanter_flexor_posterior_soma**
motor · soma 85.2nd · 1,732

**EN00B019**
visc./circ. · soma 85.1st · 58,010

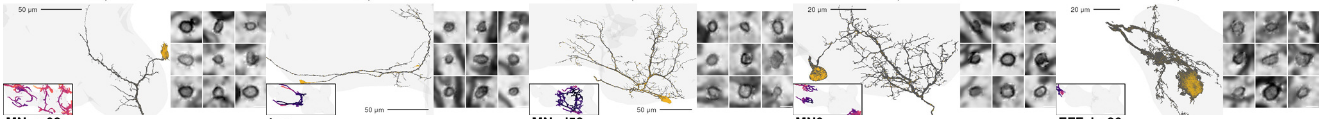


**MNxm02**
motor · soma 84.9th · 4,020

**tpn**
motor · soma 84.8th · 8,162

**MNad53**
motor · soma 84.7th · 11,974

**MN9**
motor · soma 84.7th · 16,209

**EFFabg26**
motor · soma 84.4th · 2,657

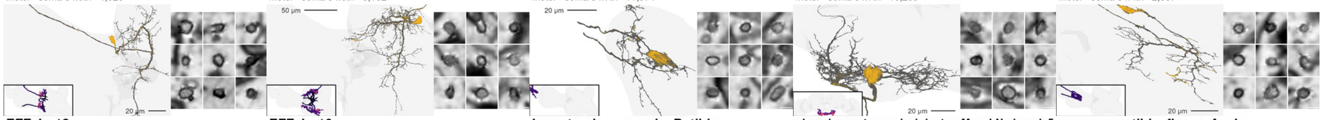


**EFFabg18**
motor · soma 84.2nd · 1,427

**EFFabg10**
motor · soma 84.1st · 4,010

**long_tendon_muscle_B_tibia**
motor · soma 84th · 9,337

**pleural_remotor_and_abductor_MesoLN_dorsal_5**
motor · soma 83.9th · 4,832

**accessory_tibia_flexor_A_slow**
motor · soma 83.5th · 2,779

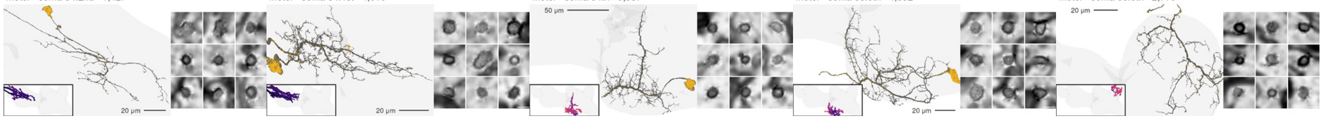

### Afferent neurons, by descending DCV density



**SAxx02**
sensory · axon 99.1st · 32,211
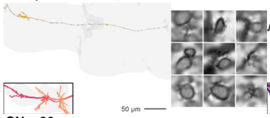


**SNabg11**
sensory · axon 98.8th · 15,390
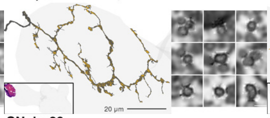


**SNxx25**
sensory · axon 98th · 16,410
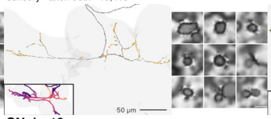


**CB4246**
sensory · axon 98th · 14,359
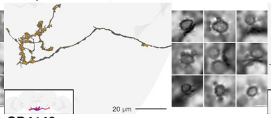


**SNcb01**
sensory · axon 97.8th · 8,079
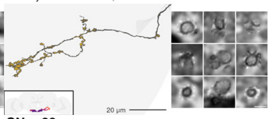


**SNxx29**
sensory · axon 97.1st · 7,924
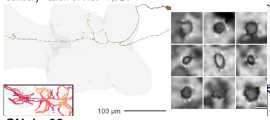


**SNabg23**
sensory · axon 96.4th · 11,122
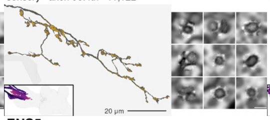


**SNabg12**
sensory · axon 96th · 7,335
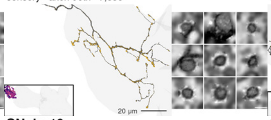


**CB4148**
sensory · axon 95.8th · 4,502
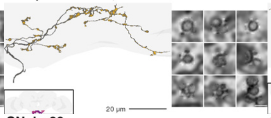


**SNpp23**
sensory · axon 95.3rd · 6,364
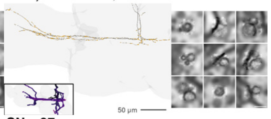


**SNabg02**
sensory · axon 95.3rd · 4,510
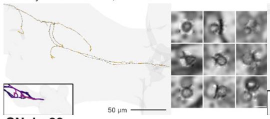


**ENS5**
sensory · axon 95th · 4,722
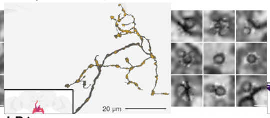


**SNabg19**
sensory · axon 94.4th · 8,270
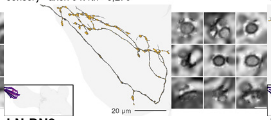


**SNabg28**
sensory · axon 94th · 5,686
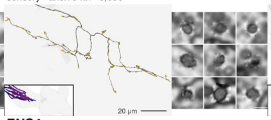


**SNxx27**
sensory · axon 93.9th · 13,283
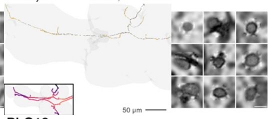


**SNabg32**
sensory · axon 93.7th · 4,486
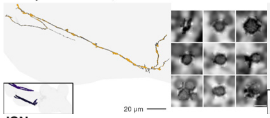


**LB1c**
sensory · axon 93.1st · 4,830
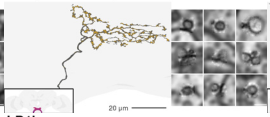


**LN-DN2**
sensory · axon 93rd · 15,785
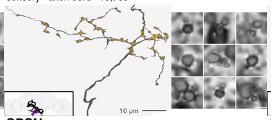


**ENS4**
sensory · axon 92.5th · 4,234
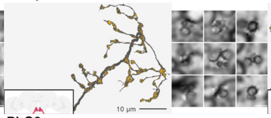


**PhG12**
sensory · axon 92.4th · 4,250
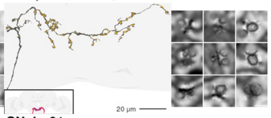


**ISN**
sensory · axon 92.1st · 8,484
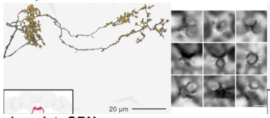


**LB1b**
sensory · axon 90th · 3,218
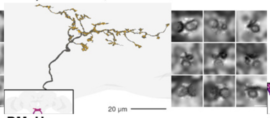


**SPSN**
sensory · axon 84.1st · 2,470
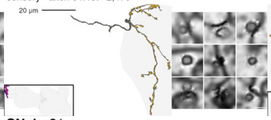


**PhG8**
sensory · axon 83.9th · 3,300
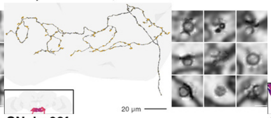


**SNabg01**
sensory · axon 83.9th · 4,158
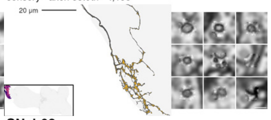


**dorsal_tpGRN**
sensory · axon 83.7th · 1,167
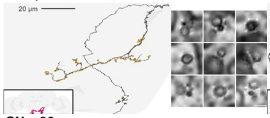


**BM_Hau**
sensory · axon 83.3rd · 808
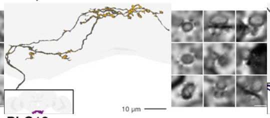


**SNabg21**
sensory · axon 81.7th · 2,380
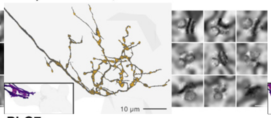


**SNabg98f**
sensory · axon 81.4th · 6,061
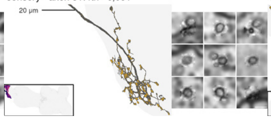


**SNcb02**
sensory · axon 81st · 3,103
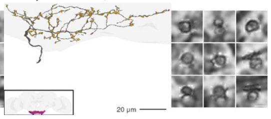


**SNxx32**
sensory · axon 80.7th · 8,392
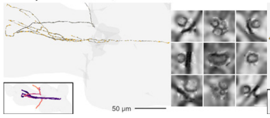


**PhG13**
sensory · axon 79.8th · 4,822
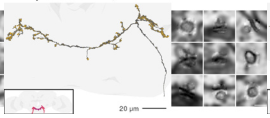


**PhG7**
sensory · axon 79.3rd · 1,720
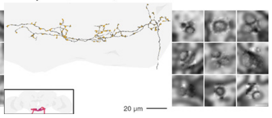
