## Supplementary material for "Dense core vesicles map neuropeptide signaling across the fly brain-and-cord": Methods S1

### Dense-core vesicle (DCV) annotation guide

#### Overview

This guide describes the criteria we used to manually annotate dense-core vesicles (DCVs) in the FAFB and BANC electron microscopy datasets. DCVs are normally spherical, rarely oblong, and are large enough to span multiple sections.

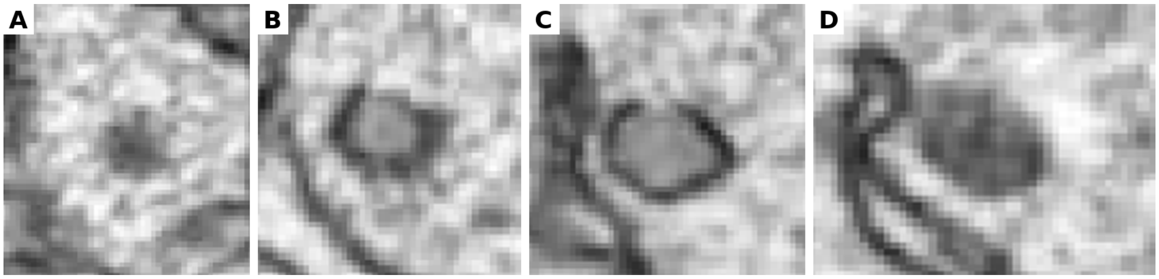


**Figure S1. A DCV across serial sections.** (A–D) Consecutive sections through one DCV. The first and last sections appear dark because they mainly capture the top and bottom membranes of the vesicle ("DCV caps").

##### Example annotation

Each annotation should cover the entire DCV, including its membrane, not only the dense interior.

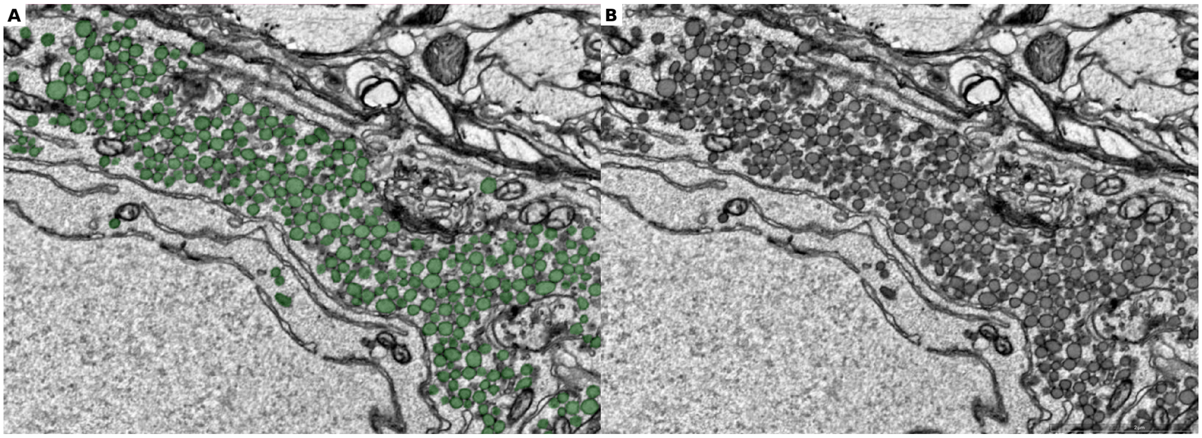


**Figure S2. Example DCV annotations.** (A, B) Annotated DCVs in the BANC dataset. DCV caps were also annotated in these examples; we no longer recommend this (see DCV caps below).

### Annotation rules

#### DCV caps

Do not annotate DCV caps, even though they are part of a DCV. Caps of dense and clear vesicles cannot be told apart, and caps are easily confused with other ultrastructures. Caps also add little information during analysis: they can skew measures such as mean DCV luminosity and make deduplication harder.

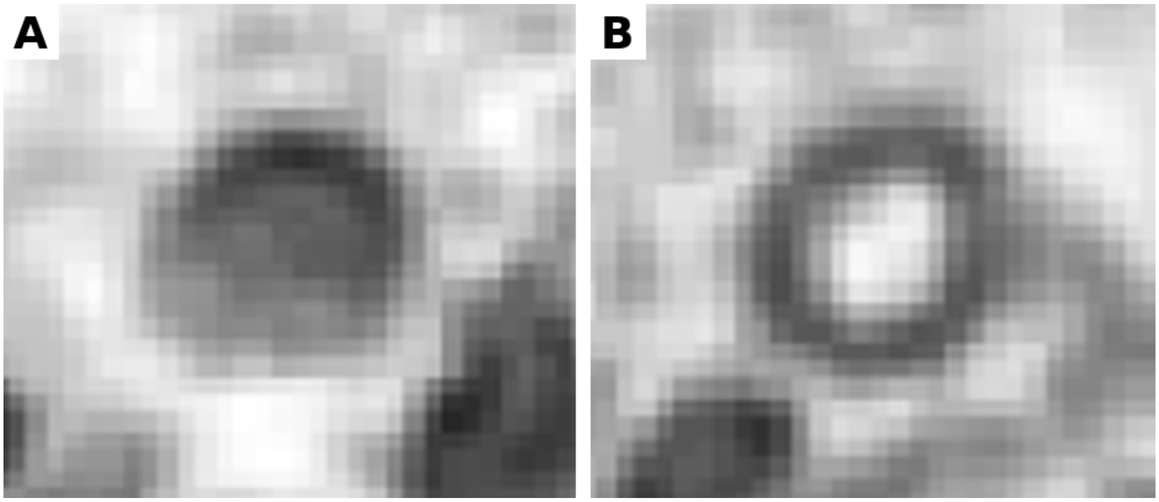


**Figure S3. DCV caps cannot be distinguished from clear vesicle caps.** (A, B) Two consecutive sections: (A) a vesicle cap; (B) the next section reveals a clear vesicle.

#### Size

We used a minimum diameter of approximately 50 nm. Because each section cuts a sphere at a different distance from its center, the apparent diameter varies between sections, and some profiles below 50 nm are likely DCVs. Size should therefore be judged together with the surrounding population.

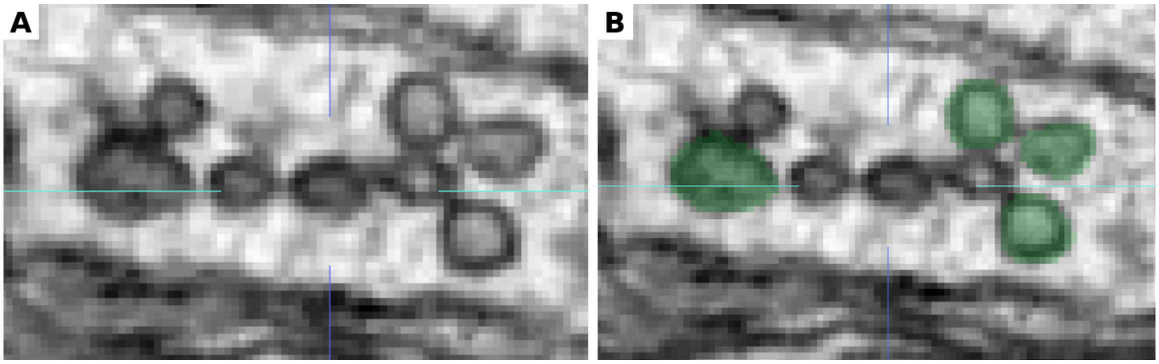


**Figure S4. DCV size.** (A, B) Some profiles appear to fall below the 50 nm threshold and others do not, but they all form a single population and are likely all DCVs.

#### DCVs at image edges

Do not annotate DCVs cut off by the edge of the field of view. A DCV may be annotated if about 90% of it is visible and the resulting annotation is round.

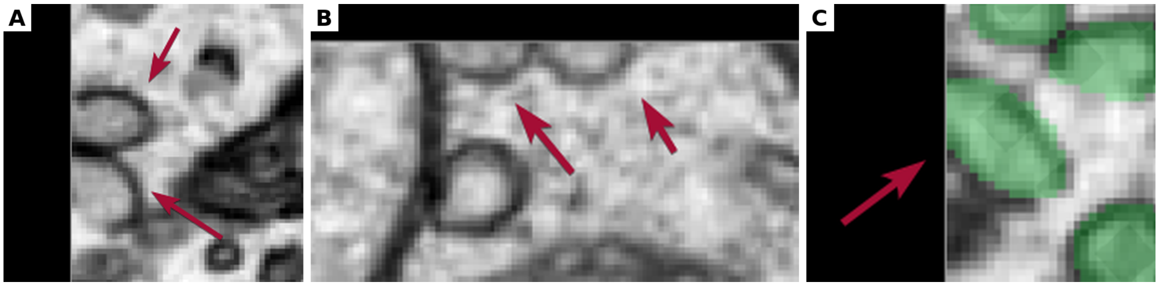


**Figure S5. DCVs at image edges.** (A, B) DCVs at the edge of the field of view that should not be annotated. (C) A DCV that is about 90% visible, which may be annotated.

#### Oblong DCVs

DCVs are occasionally oblong. We annotated these as DCVs.

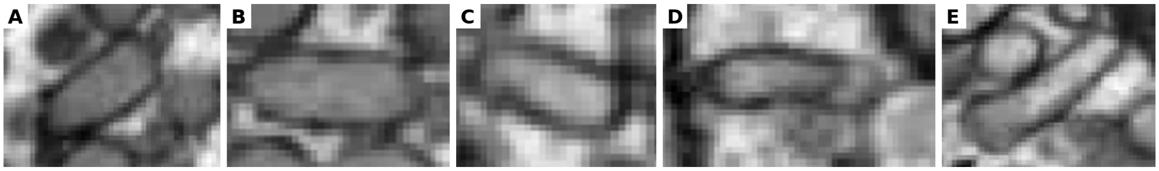


**Figure S6. Oblong DCVs.** (A–E) Examples of oblong DCVs; (E) is more ambiguous but was annotated as a DCV.

#### DCV darkness

Some DCVs are lighter than average and approach the darkness of the cytoplasm. These are annotated as long as their texture differs from the cytoplasm. Profiles lighter than the cytoplasm are clear vesicles and are not annotated.

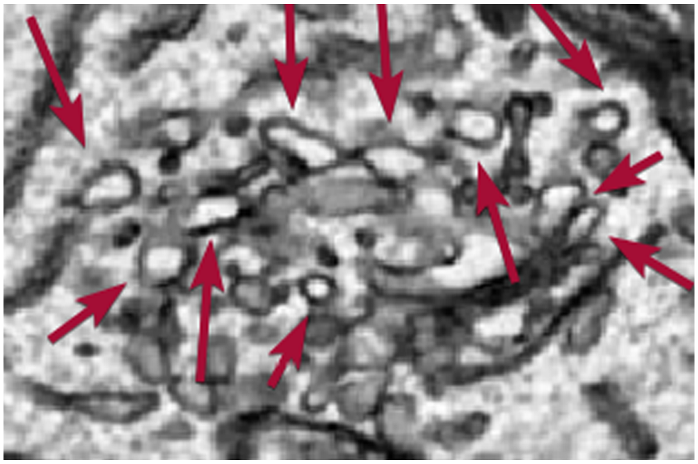

**Figure S7. Vesicles lighter than the cytoplasm.** Vesicles lighter than the surrounding cytoplasm (arrows) are clear vesicles and were not annotated as DCVs.

#### Non-DCV examples

Not all spherical structures are DCVs. Some organelles appear as DCVs in one section but appear as another organelle in the adjacent section. These were not annotated as DCVs.

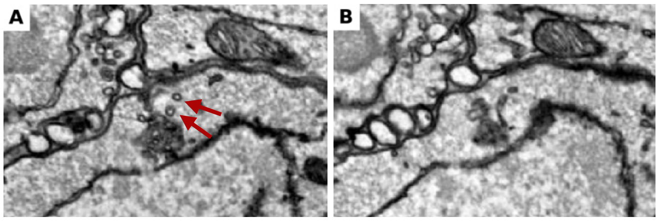


**Figure S8. Organelles that resemble DCVs in some sections.** (A, B) Two sections through the same region. Structures that resemble DCVs in one section can be revealed as parts of other organelles in another section; such structures were not annotated as DCVs.

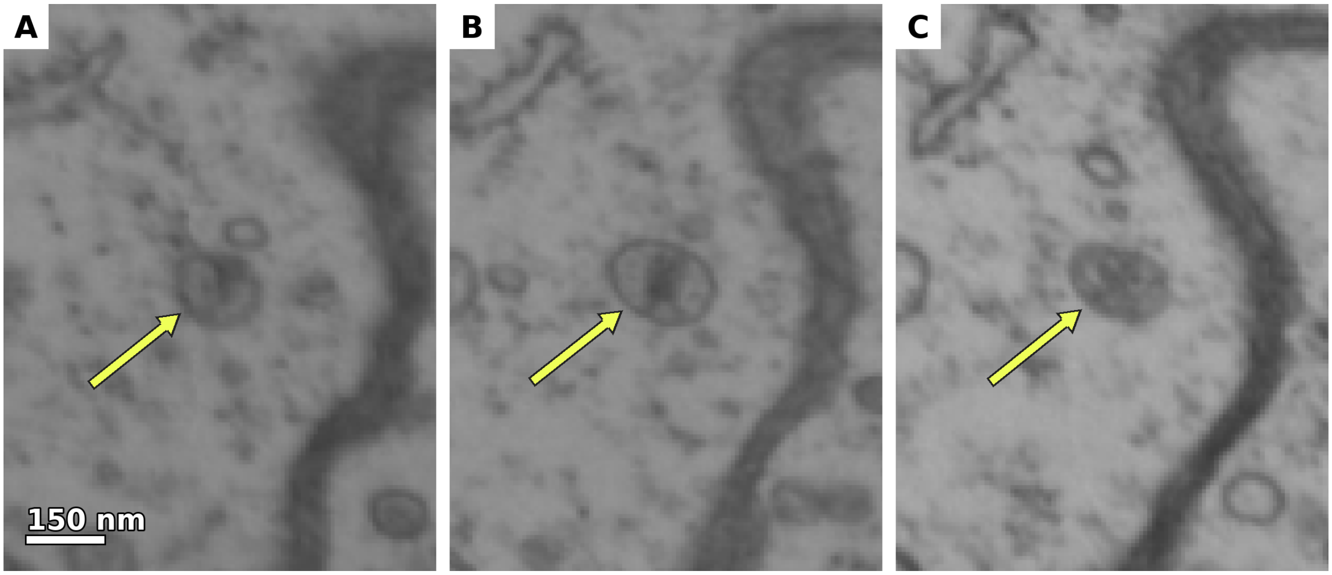


**Figure S9. A possible mitochondrial profile that resembles a DCV.** (A–C) Three sections through the same region. Arrows follow the same oval profile. In (B), a dark internal band is flanked by lighter regions. In (C), the profile appears as a compact, dark oval with possible cristae structure. Mitochondria (approximately 150nm diameter in the above example) are larger than most DCVs.
